# Long-branch attraction explains the conflicting placement of Lagriinae: loss and reversal of strand asymmetry in darkling beetle mitogenomes (Coleoptera: Tenebrionidae)

**DOI:** 10.64898/2026.12.06.771796

**Authors:** Seol Hui Ko, Bia Park, Joong-Ki Park, Ui Wook Hwang

## Abstract

Mitogenomic phylogenies of darkling beetles (Coleoptera: Tenebrionidae) disagree on whether Lagriinae or Pimeliinae diverged first. We sequenced five mitogenomes (*Ceropria sulcifrons*, *Gonocephalum coriaceum*, *Idisia ornata*, *Micropedinus pallidipennis* and *Pedinus strigosus*) and analysed them with 76 published ones, using first and second codon positions and amino acids. Twenty-four taxa, 19 of them Lagriinae, were root-to-tip outliers. With them included, the long-branch Lagriinae fell next to the outgroups or among other long-branch taxa. Removing them, retaining them under RY coding or a site-heterogeneous mixture, or using closer outgroups removed that placement: pimeliine lineages formed a basal grade and the remaining subfamilies a tenebrionoid clade, as in nuclear data. Earlier placements of Lagriinae as sister to all other tenebrionids are best explained by long-branch attraction. Topology tests, distances and COI comparisons indicate three GenBank mitogenomes are misidentified. The *Lagria*–*Cerogria* clade combined extreme AT and codon bias with a loss or reversal of strand asymmetry, without gene rearrangement, arising on the clade stem. The reversal reached the ribosomal RNA genes, whose composition shifted opposite to the protein genes by the same amount, indicating a change in mutational bias rather than selection on proteins. The ribosomal genes diverged more slowly, so the rate increase was confined to protein-coding genes. Selection was relaxed rather than positive: RELAX detected relaxation in six genes, and the single signal of episodic positive selection came from a segment where the compositional shift replaces conserved codons. We recommend screening for long-branch taxa, using heterogeneous models and verifying public sequences.

## Introduction

Tenebrionidae (darkling beetles) are one of the largest beetle families, with about 30,000 described species in a wide range of terrestrial habitats (Bouchard *et al*., 2005, 2021), including detritivores, fungivores and economically important pests of stored products and crops (Kergoat *et al*., 2014). Molecular studies have reshaped their classification: several traditional subfamilies, above all Tenebrioninae, are not monophyletic (Kergoat *et al*., 2014), and Blaptinae has been reinstated for a large group of tribes formerly placed in Tenebrioninae (Kamiński *et al*., 2021). Morphological classifications and nuclear phylogenies recognise three major lineages: an early-diverging pimelioid lineage, a lagrioid lineage and a tenebrionoid lineage that contains most of the remaining subfamilies (Watt, 1974; Doyen *et al*., 1989; Aalbu *et al*., 2002; Kergoat *et al*., 2014; Kamiński *et al*., 2021). Transcriptome-based phylogenomics likewise recovers Pimeliinae as sister to all other tenebrionids, with Lagriinae diverging next (Ragionieri *et al*., 2023). Relationships within the tenebrionoid lineage, and the positions of many tribes, remain poorly resolved.

Mitochondrial genomes (mitogenomes) are an attractive complement to nuclear data. They are easily obtained from genome-skimming data, their 13 protein-coding genes (PCGs) evolve in a well-understood way and have resolved relationships in many insect groups (Park & Hwang, 2026), and more than 70 tenebrionid mitogenomes are now available in GenBank. Yet mitogenomic phylogenies of the family disagree on its deepest split. Several placed Lagriinae as sister to all other tenebrionids (Wu *et al*., 2022; Wang *et al*., 2023), and one treated the lagriines as a separate family sister to Tenebrionidae (Hu *et al*., 2024), whereas another recovered Pimeliinae in that position (Wei & Shi, 2023), as nuclear data do. Such conflicts are a known hazard of insect mitogenomes. Lineages differ in substitution rate and base composition, and these differences can cause unrelated taxa with long branches or similar composition to group together, a phenomenon known as long-branch attraction (LBA) (Felsenstein, 1978; Hwang *et al*., 1998; Bergsten, 2005). Rate heterogeneity of this kind is not peculiar to mitochondrial data: the hypervariable regions of insect nuclear ribosomal RNA evolve at rates that differ widely among lineages and carry the same risk for inference (Hwang *et al*., 2000). In mitogenomes, compositional heterogeneity has misled beetle phylogenies at the family level (Song *et al*., 2010; Timmermans *et al*., 2016), and changes in the replication process that alter the usual strand asymmetry in base composition can produce similar artefacts (Hassanin *et al*., 2005; Wei *et al*., 2010).

Two further problems affect phylogenies built from public mitogenomes. First, sequences in GenBank are only as reliable as the identification of the voucher specimens, and misidentified sequences can be mistaken for evidence of unexpected relationships, a problem documented in other markers and taxa (Hwang, 2007). Second, when a few lineages evolve unusually fast, it is often unclear whether this reflects a change in mutational pressure, a relaxation of functional constraint or positive selection. A shift in mutational pressure or relaxed constraint matters mainly as a source of error in tree inference, whereas positive selection would be of biological interest in its own right.

Here we sequenced the complete mitogenomes of five tenebrionids from four subfamilies and analysed them with 76 published mitogenomes, using first and second codon positions as the primary data and amino acid sequences for comparison. We asked (i) whether long-branch taxa can be identified from tree and composition statistics and whether they explain the conflicting placements of Lagriinae; (ii) which higher-level relationships are robust to taxon removal and to heterogeneous models, and how they compare with nuclear evidence; (iii) whether unexpected placements of individual GenBank sequences reflect misidentification; and (iv) whether the long branches arise from shifts in mutational pressure, including changes in strand asymmetry and control-region organisation, from relaxed constraint or from positive selection.

## Material and methods

### Taxon sampling, specimens and identification

The ingroup comprised 81 mitogenomes of 80 species of Tenebrionidae from seven subfamilies: five newly sequenced and 76 available in GenBank (Table S1); two of the GenBank records proved to be near-identical and are treated here as one species (see Results). *Epicauta chinensis* (Laporte) (Meloidae) and *Stricticollis tobias* (Marseul) (Anthicidae) were used as outgroups. *Pedinus strigosus* Faldermann was collected in 2024 on the campus of Kyungpook National University, Daegu (35°53′12.45″N, 128°36′18.05″E), South Korea. *Gonocephalum coriaceum* Motschulsky was collected in 2025 on the campus of Kyungpook National University, Daegu (35°53′11.66″N, 128°36′26.45″E), South Korea, and *Idisia ornata* Pascoe in 2025 at Jangsa Beach, Jangsa-ri, Namjeong-myeon, Yeongdeok-gun, Gyeongsangbuk-do (36°16′55.40″N, 129°22′33.48″E), South Korea. *Ceropria sulcifrons* Harold was collected at Maeyeo-dong, Dong-gu, Daegu (35°54′51.25″N, 128°43′36.85″E), and *Micropedinus pallidipennis* Lewis at Sinduri, Wonbuk-myeon, Taean-gun, Chungcheongnam-do (36°50′23.07″N, 126°11′21.80″E), South Korea, both in 2026. None of the species collected is protected, and no collecting permits were required. Species were identified by S.H.K. from diagnostic morphological characters under a Leica M205 C stereomicroscope (Leica Microsystems, Germany), using Marseul (1876), Kim & Kim (2000), Kim & Jung (2004), Jung et al. (2009), Jung (2012a, 2012b, 2013), Liu & Ren (2013) and Kamiński & Iwan (2017); the identifications were checked further with partial *cox1* sequences amplified with the primers LCO1490 and HCO2198 (Folmer et al., 1994). Voucher specimens are deposited in the Institute for Phylogenomics and Evolution, Kyungpook National University, Daegu, South Korea. Dorsal habitus photographs of four of the voucher specimens and the male genitalia of *M. pallidipennis* are shown in Figure S1. Authorities with years for all taxa are given in Table S1.

### DNA extraction, sequencing, assembly and annotation

Genomic DNA was extracted from the whole body of each specimen with the DNeasy Blood & Tissue Kit (QIAGEN, Germany) and checked on a NanoDrop 2000 spectrophotometer (Thermo Fisher Scientific, USA). Paired-end libraries with an insert size of about 350 bp were prepared with the TruSeq DNA Nano kit (Illumina, USA) and sequenced on an Illumina NovaSeq 6000 (150-bp paired-end reads) by JS Link Inc. (Seoul, South Korea). Four mitogenomes were assembled with NOVOPlasty v4.3.5 (Dierckxsens *et al*., 2017). That of *P. strigosus* was obtained by long-range PCR: fragments of *cox1*, *rrnL* and *cox3* were amplified with primers taken or modified from Folmer *et al*. (1994) and Simon *et al*. (1994) (LCO1490/HCO2198, 16Sa/16Sb, C3-J-5014/C3-N-5460) and used as anchors for three overlapping long-range PCRs (HCO2198/16Sb, LCO1490/16Sa, 16Sa/C3-J-5014; annealing 43–58 °C), whose products were purified with the QIAquick PCR Purification Kit (QIAGEN) before sequencing (primers in Table S2). Genes were annotated with MITOS (Bernt *et al*., 2013); tRNA genes were checked with tRNAscan-SE v2.0 (Chan & Lowe, 2019) and ARWEN (Laslett & Canbäck, 2008), and rRNA genes and gene boundaries against homologous tenebrionid sequences in BioEdit v7.7.1 (Hall, 1999). Each PCG was translated with the invertebrate mitochondrial code to confirm its reading frame, and start and stop codons were assigned so that each gene ended in a complete or incomplete stop codon; the boundaries of four genes differ from the MITOS prediction (marked in Table S2). The new sequences were deposited in GenBank under accession numbers QB388044, QB388045 and QB407953–QB407955.

### Mitogenome characterisation

Nucleotide composition and strand skews (AT-skew = (A − T)/(A + T); GC-skew = (G − C)/(G + C); Perna & Kocher, 1995) were calculated for the whole genome (majority strand), the concatenated PCGs (each on its coding strand) and their third codon positions, the rRNA and tRNA genes, and the control region.

Secondary structures were inferred for all 22 tRNA genes of each species. The acceptor stem (7 bp) and anticodon stem (5 bp) with a 7-nt anticodon loop were placed from the annotated gene ends and anticodons. The dihydrouridine (DHU) and TψC stems were then identified as the best-scoring hairpins of 3–5 bp in their expected positions, allowing G–U pairs and at most one or two mismatches, and structures were drawn from naview layouts generated with ViennaRNA v2.8.0 (Lorenz *et al*., 2011).

The control regions were screened for tandem repeats by comparing each sequence with itself at every offset and retaining arrays of at least two copies with ≥ 80% identity over a full unit length. Poly-T (≥ 10 T) and (TA)n (n ≥ 5) stretches were located by pattern searches. Stem-loop structures were predicted with RNALfold in ViennaRNA using DNA parameters at 25 °C and a maximum base-pair span of 120 nt.

### Phylogenetic analyses

Each of the 13 PCGs was aligned with MUSCLE (Edgar, 2004) as implemented in MEGA11 (Tamura *et al*., 2021), with nucleotide alignments guided by the translated amino acid sequences. The AA alignments were obtained by translating the codon alignments, and ambiguously aligned regions were removed from both with Gblocks v0.91b (Castresana, 2000; Talavera & Castresana, 2007). Because the AA and nucleotide alignments were trimmed separately, the NT12 alignment is not exactly twice the length of the AA alignment. Two concatenated datasets were analysed: amino acid sequences (AA) and nucleotide sequences of the first and second codon positions (NT12). Maximum likelihood (ML) trees were inferred with IQ-TREE 2 (Minh *et al*., 2020). Each of the 13 PCGs was defined as an initial partition, and the best partitioning scheme and substitution models were selected with ModelFinder under the BIC, allowing partitions to be merged (MFP+MERGE; Kalyaanamoorthy *et al*., 2017). The final schemes contained seven partitions for each AA dataset (81 and 57 ingroup taxa), eight for the 81-taxon NT12 dataset and six for the 57-taxon NT12 dataset. Nodal support was assessed with 1000 ultrafast bootstrap replicates (UFBoot2; Hoang *et al*., 2018), referred to below as BS.

Preliminary analyses showed that some taxa had markedly longer branches than the rest. To test their effect, a second dataset was built without the 24 long-branch taxa identified below, giving four analyses in total: NT12 and AA for the 81-taxon (+Long) and 57-taxon (−Long) datasets. The NT12 trees are treated as the primary results and the AA trees as a complementary data type, because the two had similar overall support but the NT12 trees were more congruent with nuclear evidence for Blaptinae and the relationships within it (see Discussion), and because amino acid composition was the most strongly affected by the compositional shift of the long-branch Lagriinae.

### Long branches, compositional heterogeneity and saturation

Root-to-tip distances of each ingroup taxon were calculated from the +Long ML trees as the patristic distance to the outgroup node. Compositional homogeneity was assessed for each taxon with a χ^2^ test comparing its composition with the mean composition of the alignment, and alignment-wide heterogeneity was summarised with the relative composition frequency variability (RCFV; Zhong *et al*., 2011). Substitution saturation in the NT12 alignments was evaluated by plotting uncorrected pairwise transition and transversion distances against ML patristic distances. Saturation was also tested with the index of substitution saturation (Iss; Xia *et al*., 2003) in DAMBE v7.5.52 (Xia, 2018). The test was applied to all codon positions, to first and second positions, and to third positions of the concatenated PCG codon alignment, with codons containing gaps or ambiguities removed. It was run separately for all 81 ingroup taxa, the 57 retained taxa and the 24 long-branch taxa. The proportion of invariant sites was estimated in IQ-TREE under GTR+F+I+G4, and only fully resolved sites were analysed. Topological congruence between the NT12 and AA trees of each dataset was quantified as the number of conflicting bipartitions supported by BS ≥ 70 and by BS ≥ 95, the threshold recommended for ultrafast bootstrap (Hoang *et al*., 2018).

To test whether the position of the long-branch taxa depends on the substitution model rather than on taxon sampling, the +Long datasets were reanalysed with two approaches that reduce the effects of compositional heterogeneity, without removing any taxa. First, the NT12 alignments (81 and 57 ingroup taxa) were recoded into purines and pyrimidines (RY coding; Phillips *et al*., 2004) and analysed in IQ-TREE under GTR2+FO+R4. Second, the 81-taxon AA alignment was analysed under the posterior mean site frequency (PMSF) approximation (Wang *et al*., 2018) of the mtZOA+C40+F+G profile mixture model (Le *et al*., 2008), with site frequencies estimated on the ML tree from the partitioned analysis. The C40 mixture was used instead of C60 to keep the analysis computationally tractable. Branch support for both analyses was assessed with 1000 ultrafast bootstrap replicates (UFBoot2; Hoang *et al*., 2018). Gene order was compared across all 81 mitogenomes, with particular attention to the *Lagria*–*Cerogria* clade, using the GenBank annotations re-checked against the homology-based annotation described below. Because attraction of long branches towards the root depends on which outgroup is used (Zou *et al*., 2020), the placement of the long-branch Lagriinae was also tested against four outgroup sets: (i) *Epicauta chinensis* and *Stricticollis tobias*, as above; (ii) *Usechus lacerta* (Zopheridae, KX035136) and *Vincenzellus ruficollis* (Salpingidae, KX035146), from families usually recovered close to Tenebrionidae; (iii) those four together with *Mordella atrata* (FJ859904) and *Tomoxia bucephala* (KX087355) (Mordellidae), *Nacerdes carniolica* (Oedemeridae, KX087319), *Pelecotoma fennica* (Ripiphoridae, KX035153), *Pyrochroa* sp. (Pyrochroidae, MT554394) and *Osphya* sp. (Melandryidae, MW556727), ten taxa spanning Tenebrionoidea; and (iv) *Chrysomela populi* (Chrysomelidae, MK049852) and *Sitophilus oryzae* (Curculionidae, KX373615), from outside Tenebrionoidea. For this test the 13 PCGs of the 81 ingroup taxa and of the 12 outgroup taxa were aligned afresh, each gene as amino acids with MUSCLE v5.3 (Edgar, 2022) and back-translated to codons (11,556 nt), and ML trees were inferred from first and second codon positions (GTR+F+I+R5) and from amino acids (mtZOA+F+G4) with 1000 ultrafast bootstrap replicates. Everything except the outgroup was held constant, and the first set serves as a control on the alignment pipeline.

### Topology tests and genetic distances

Alternative hypotheses were evaluated with the approximately unbiased (AU) test (Shimodaira, 2002) in IQ-TREE v2.3.6 with 10,000 RELL replicates, together with the KH and SH tests (Kishino & Hasegawa, 1989; Shimodaira & Hasegawa, 1999). Constrained ML trees were inferred from the NT12 alignments under GTR+F+I+R5, the best-fit model selected by the Bayesian information criterion (BIC), for the following hypotheses: (H1) monophyly of Blaptinae (*Blaps*, *Pedinus* and Opatrini including *Anatolica potanini* Reitter); (H2) monophyly of *Heterotarsus*; (H3) placement of *A. potanini* in Pimeliinae; (H4) placement of *Myladina unguiculina* Reitter in Blaptinae; (H5) monophyly of Diaperinae; (H6) monophyly of Tenebrioninae; (H7) monophyly of Pimeliinae; and, for the +Long dataset only, (H8) monophyly of Lagriinae. Each set of candidate trees, together with the AA and NT12 ML trees, was tested on the NT12 alignment under GTR+F+I+R5 and on the AA alignment under mtZOA+F+R8 (Rota-Stabelli *et al*., 2009), the best-fit mitochondrial amino acid model by BIC. Because the constrained topologies were optimised on NT12 data, they may be suboptimal for the AA data, which biases the AA tests towards rejection; rejections by the AA data alone are therefore interpreted cautiously.

Uncorrected pairwise *p*-distances were calculated from the NT12 −Long alignment to compare the three taxa with conflicting placements with their closest relatives and with all congeneric pairs in the dataset. The *cox1* genes of these three sequences were also compared, by local pairwise alignment, with all COI sequences in GenBank of *Anatolica*, *Melanesthes*, *Myladina*, *Heterotarsus*, *Stenosis*, *Strongylium* and *Asbolus*, retrieved with NCBI E-utilities.

### Codon usage, strand asymmetry, rates and selection

The 13 PCGs of all 81 ingroup taxa were taken from the GenBank annotations and from the new genomes. Twenty-four GenBank records lacked gene annotations and were annotated by protein similarity searches against annotated tenebrionid references. Relative synonymous codon usage (RSCU), the effective number of codons (ENC; Wright, 1990) and GC content at third codon positions (GC3) were calculated from the concatenated PCGs. AT- and GC-skews were calculated separately for third codon positions of genes encoded on the majority (J) and minority (N) strands, so that the measures do not depend on the orientation of the GenBank records. Genes were assigned to the J or N strand according to the ancestral insect arrangement; in *Latheticus oryzae* Waterhouse, whose *nd2* lies on the N strand (see Results), *nd2* was kept with the J-strand genes, and treating it as an N-strand gene changes the third-position GC-skew of its N-strand genes from 0.81 to 0.44 without affecting any comparison involving long-branch taxa. Groups were compared with Mann–Whitney *U* tests, with Benjamini–Hochberg correction (Benjamini & Hochberg, 1995) for the 62 RSCU values. Variation in RSCU among species was summarised by principal component analysis (PCA) of the centred RSCU matrix.

The ribosomal RNA genes were examined in the same way. *rrnL* and *rrnS* were taken from the GenBank annotations where present and otherwise located by discontiguous megablast against the annotated sequences of the same set (BLAST+ 2.12.0; Camacho et al., 2009); sequences shorter than 900 nt (*rrnL*) or 600 nt (*rrnS*) were discarded, leaving 79 of each. The orientation of every sequence was checked against a conserved motif, and two *rrnL* records (*Melanesthes exilidentata* Ren and *Oochrotus unicolor* Lucas) deposited in the reverse-complement orientation were reoriented. In *Nalassus laevioctostriatus* (Goeze) (KT876905) the *rrnL* and *rrnS* gene qualifiers are interchanged, so the product names were followed. They were aligned with cmalign (Infernal 1.1.5; Nawrocki & Eddy, 2013), in its default mode, which allows an alignment to be truncated at either end because several records are partial, to covariance models built from the mitochondrial comparative structures of *Drosophila melanogaster* (*rrnL*) and *D. yakuba* (*rrnS*) taken from the Comparative RNA Web site (Cannone et al., 2002), which give 315 and 209 base pairs after crossing pairs are removed. Every sequence placed at least 91% of its bases in the consensus columns of its model. Skews were computed separately for the positions that the reference structure pairs and those it leaves unpaired, on the strand each gene is transcribed from. As a check that the rate comparison of the ribosomal genes does not depend on the three reference species, it was repeated with all of the retained taxa as the reference and, separately, against root-to-tip distance on the 81-taxon amino acid tree.

For rate and selection analyses, each gene was aligned at the amino acid level with MUSCLE v5.3 (Edgar, 2022) and back-translated to a codon alignment, and the 13 genes were concatenated (3817 codons). Pairwise nonsynonymous (*d*_N_) and synonymous (*d*_S_) distances of each non-pimeliine taxon to three pimeliine references (*Stenomorpha obovata* LeConte, *Pimelia laevigata* Brullé and *I. ornata*) were estimated with yn00 (Yang & Nielsen, 2000) as a relative-rate measure.

Branch and branch-site models were fitted with codeml in PAML v4.10 (Yang, 2007) to a subset of 42 taxa, comprising all 24 long-branch taxa and 18 representatives of all subfamilies, on the AA ML topology. To test sensitivity to topology, the branch models were also fitted on the RY-coded NT12 tree pruned to the same 42 taxa, with branch lengths estimated in the same way. Branch lengths were estimated by codeml, starting from estimates obtained under the GY+F3X4 model (Goldman & Yang, 1994) in IQ-TREE. Three branch models were compared by likelihood-ratio tests (Yang, 1998): a one-ratio model (M0); a two-ratio model with all branches within long-branch lineages as foreground; and a three-ratio model separating the *Lagria*–*Cerogria* clade from the other long-branch lineages. The three-ratio and one-ratio models were also compared for each gene separately, with branch lengths fixed to per-gene GY+F3X4 estimates. Episodic positive selection on each foreground group was tested with branch-site model A against its null model with *ω*_2_ fixed at 1 (Zhang *et al*., 2005). To assess the effect of taxon sampling, the one-, two- and three-ratio models were also fitted to all 81 ingroup taxa, with branch lengths estimated from scratch. Finally, to locate where on the tree nonsynonymous and synonymous change was concentrated, the free-ratio model (a separate *ω* for every branch) was fitted to the 42-taxon alignment with branch lengths estimated from the GY+F3X4 starting values; because free-ratio estimates are unstable for short branches, this model was used descriptively and only terminal branches and long internal branches were interpreted.

Relaxation of selection and gene-wide episodic positive selection in the *Lagria*–*Cerogria* clade were also tested for each gene with RELAX (Wertheim *et al*., 2015) and BUSTED (Murrell *et al*., 2015) in HyPhy v2.5.59 (Kosakovsky Pond *et al*., 2020) under the invertebrate mitochondrial code. Because each test was applied to all 13 genes, significance was assessed against a Bonferroni-corrected threshold of 0.05/13 = 0.0038. To keep computation feasible, these analyses used 27 of the 42 taxa on the 42-taxon topology pruned accordingly: nine species of the clade (the duplicate record OL944018.1 excluded; see Results) with the stem and internal branches of the clade as test branches, and 18 reference taxa (the other Lagriinae and eight other Tenebrionidae).

### Comparison of control regions among subfamilies

The control regions of all ingroup GenBank records were delimited from the 3′ end of *rrnS* to the 5′ end of *trnI* by local alignment to the flanking genes of annotated genomes, and all were oriented to the majority strand defined by these flanking genes. Records that were partial genomes, or whose boundaries could not be located reliably, were excluded. For each control region we scored its length, A+T content, the longest poly-T stretch and whether a stable stem-loop (ΔG ≤ −8 kcal/mol) lay within 60 nt downstream of it (because this element can lie on either strand, a poly-A stretch of ≥ 10 nt on the majority strand was scored as a poly-T on the opposite strand), the number of (TA)n stretches, tandem repeats and the number of non-overlapping stem-loops with ΔG ≤ −10 kcal/mol per kb. Folding propensity was expressed as a *z*-score of the minimum free energy (maximum span 200 nt) relative to 10 mononucleotide-shuffled sequences. Subfamilies were compared with Kruskal–Wallis tests, with the three probably misidentified sequences assigned to the subfamilies of their phylogenetic placement. Custom scripts were written in Python using DendroPy (Sukumaran & Holder, 2010), Biopython (Cock *et al*., 2009) and SciPy (Virtanen *et al*., 2020).

## Results

### Organisation of the new mitogenomes

The complete mitogenomes of the five new species ranged from 15,650 bp (*I. ornata*) to 16,695 bp (*P. strigosus*) (Table S3; Figure S2). Each contained the 37 genes typical of insect mitogenomes (13 PCGs, 22 tRNA genes and two rRNA genes) and an A+T-rich control region in the gene order of the arthropod ground pattern (Park *et al*., 2007), with 23 genes on the majority strand and 14 on the minority strand. Differences in genome size were mainly due to the control region, which ranged from 1013 bp (*I. ornata*) to 2081 bp (*P. strigosus*). All five were strongly AT-biased (73.9–77.3%), with a positive AT-skew (0.069– 0.143) and a negative GC-skew (−0.255 to −0.216) on the majority strand; AT content was highest at third codon positions (84.2–89.0%). Start and stop codons, the *atp8*–*atp6* and *nd4*–*nd4l* overlaps and the *trnS2*–*nd1* spacer followed the usual tenebrionid pattern (Table S2), and all tRNAs except *trnS1* (AGN), which lacked the DHU arm, folded into the typical cloverleaf (Figure S3).

The control regions differed mainly in tandem repeats (Figure S4). In *P. strigosus*, an 82-bp unit repeated about 12 times occupied 1003 bp near the *rrnS* end, which accounts for both the length (2081 bp) and the lower AT content (70.6%) of this control region; without the array it would be about 1080 bp, similar to the others. *Micropedinus pallidipennis* contained a shorter array (57-bp unit, about 6.5 copies, 370 bp) and the remaining three species none. All five contained a poly-T stretch of 14–19 nt, one to four (TA)n stretches and several predicted stem-loops (ΔG −14.5 to −23.8 kcal/mol), including one within about 50 nt downstream of the poly-T in every species (Figure S5).

### Datasets, long branches and compositional heterogeneity

The properties of the four alignments are summarised in Table 1. Root-to-tip distances identified a consistent set of long-branch taxa in the two +Long trees (Figure S6). In the NT12 tree, 21 taxa occupied the highest ranks (0.312–0.552 substitutions/site, versus at most 0.301 for all other taxa). In the AA tree, these 21 and three further Lagriinae (*Chlorophila semenowi* (Fairmaire), *C. portschinski* and *Luprops yunnanus* Fairmaire), which ranked 24th–30th in the NT12 tree (0.275–0.282), formed a discrete group of 24 outliers separated from the remaining taxa by a clear gap (0.501–0.879 versus 0.218–0.454). These 24 taxa were 19 Lagriinae of the tribes Lagriini (*Aulonogria*, *Cerogria*, *Lagria*, *Taiwanolagria*, *Exostira*, *Anisostira*, *Chlorophila* and *Casnonidea*), Lupropini (*Luprops*) and Goniaderini (two species of *Anaedus*, one of them *A. cribricollis* (Schawaller), recorded in GenBank under *Spinolyprops*, now a synonym of *Anaedus*; Aalbu *et al*., 2023); *Crypsis chinensis* Kaszab and *Scaphidema metallicum* (Fabricius) (Diaperinae); *Eledona agricola* (Herbst) (Tenebrioninae); and two species of *Morphostenophanes* (Stenochiinae). They were removed to form the −Long dataset.

**Table 1.** Properties and compositional heterogeneity of the four alignments. RCFV, relative composition frequency variability; deviating taxa are those whose composition differed from the alignment mean (χ^2^ test, *P* < 0.05).

| Dataset | Terminals | Sites | Variable sites | Parsimony-informative sites | RCFV | Deviating taxa |
|---|---|---|---|---|---|---|
| NT12, +Long | 83 | 6781 | 3435 | 3008 | 0.033 | 26 |
| AA, +Long | 83 | 3261 | 1930 | 1727 | 0.044 | 13 |
| NT12, −Long | 59 | 7145 | 3052 | 2568 | 0.018 | 7 |
| AA, −Long | 59 | 3472 | 1765 | 1492 | 0.029 | 1 |

Long branches were associated with compositional heterogeneity (Fig. 1a,b). In the AA +Long alignment, 12 of the 13 taxa that deviated significantly from the mean composition were long-branch taxa; the only other was *Cnemeplatia atropos* Costa. In the NT12 +Long alignment, 17 of the 26 deviating taxa were long-branch taxa. Removing the long-branch taxa reduced RCFV by 34% (AA) and 46% (NT12), and reduced the number of deviating taxa to one (*C. atropos*) and seven, respectively (Table 1). *Cnemeplatia atropos* was the only taxon that deviated in all four alignments. The NT12 +Long alignment was clearly saturated (Fig. 1c; Figure S7): transition distances reached a plateau of about 0.08–0.10 at patristic distances above about 0.4, whereas patristic distances continued to increase to 0.96. All 968 taxon pairs with patristic distances above 0.5 involved at least one long-branch taxon. In the NT12 −Long alignment, the maximum patristic distance fell to 0.58 and the transition curve flattened much less. Xia’s test gave the same picture (Table S4). For all positions combined (Iss 0.50–0.57) and for first and second positions (0.37–0.46), Iss was significantly below the critical values in all three taxon sets, but it was highest in the 24 long-branch taxa (0.57 and 0.46, versus 0.50 and 0.37–0.38 in the 57 retained taxa). Third positions were saturated: their Iss (0.64–0.73) significantly exceeded the critical value for asymmetrical topologies (0.55–0.61, for the 32-taxon subsamples and for all 24 long-branch taxa) in all three taxon sets (*P* < 0.001), and was again highest in the long-branch taxa (0.73).

**Fig. 1.**
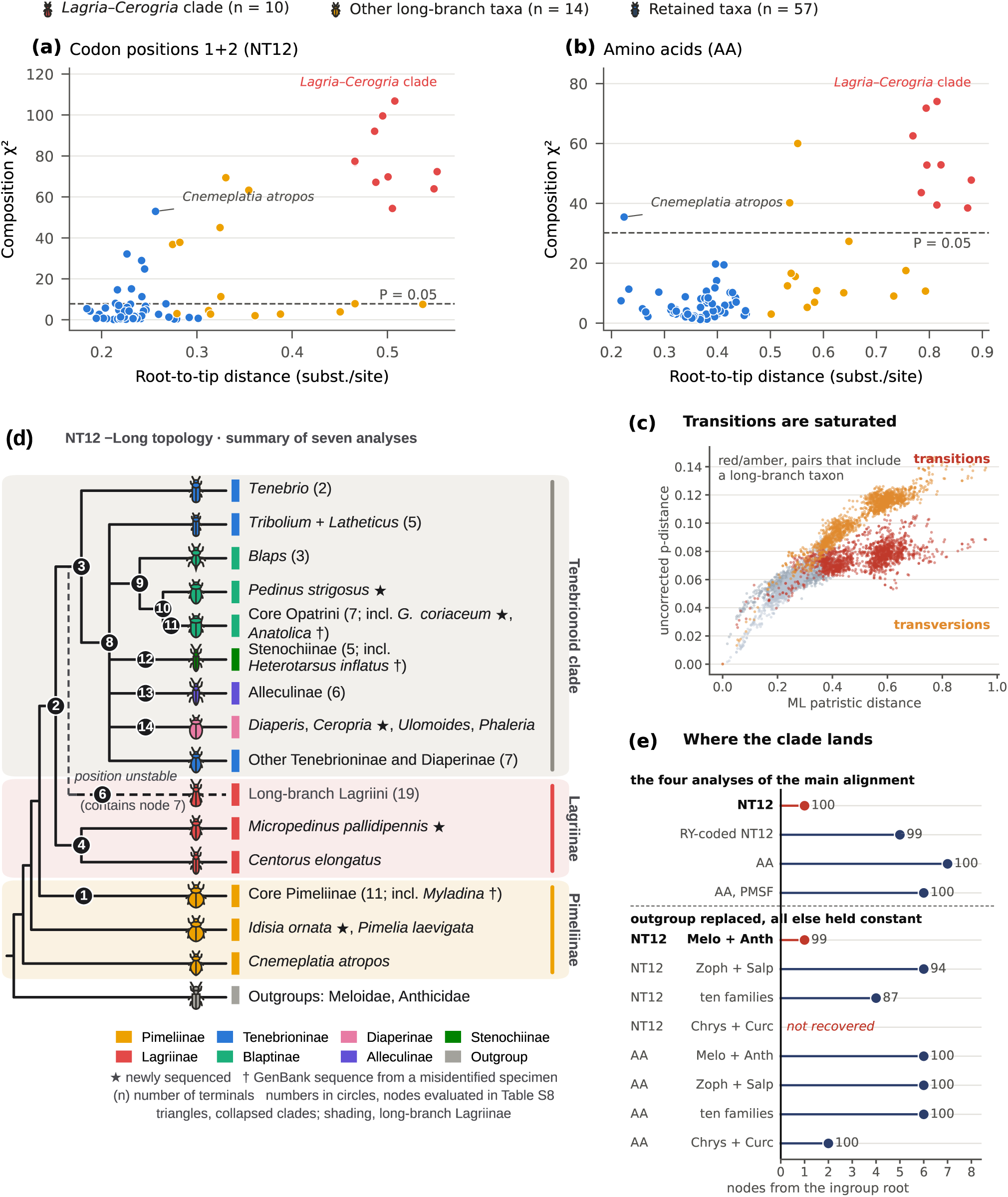
Long branches, compositional heterogeneity and the instability of the long-branch Lagriinae. (a, b) Root-to-tip distance plotted against compositional deviation (χ^2^ against the alignment mean) for each of the 81 ingroup taxa in the (a) NT12 and (b) AA +Long alignments; the dashed line marks *P* = 0.05, and *Cnemeplatia atropos*, the only retained taxon that deviated in all four alignments, is labelled. Red, *Lagria*–*Cerogria* clade; amber, other long-branch taxa; blue, retained taxa. The 24 long-branch taxa (red and amber) were removed to form the −Long dataset. (c) Uncorrected pairwise distances in the NT12 +Long alignment plotted against ML patristic distance; transitions lie above transversions, and pairs that include one of the 24 long-branch taxa are coloured. (d) Summary of the relationships recovered by seven analyses, drawn on the NT12 −Long topology with clades collapsed (numbers of terminals in parentheses); circled numbers mark the nodes evaluated in Table S8; node 7 lies within the collapsed long-branch Lagriini (node 6), and node 5 was not recovered in any analysis. Relationships within the tenebrionoid clade (node 8) are drawn as a polytomy because they were poorly supported and differed among analyses. The long-branch Lagriini (dashed) are shown in their PMSF position. Coloured bars and beetle silhouettes indicate subfamily as recorded in GenBank; the silhouettes are schematic illustrations of body form and are not drawn to scale. (e) Number of nodes between the ingroup root and the long-branch Lagriini in twelve analyses, with ultrafast bootstrap support for the clade beside each point. Above the dashed line, the four analyses of the main alignment; below it, the outgroup test, in which the 81 ingroup taxa, the alignment, the model and the search were held constant and only the outgroup was replaced (Melo + Anth, Meloidae + Anthicidae; Zoph + Salp, Zopheridae + Salpingidae; ten families, ten Tenebrionoidea; Chrys + Curc, Chrysomelidae + Curculionidae; Figure S9). Red marks the two analyses that place the clade next to the ingroup root; under the distant outgroup the 19 taxa were not recovered as a clade from the nucleotides. The full trees are shown in Figure S8 and the support for each node in all seven analyses in Table S8.

### Phylogenetic relationships

Several clades were recovered with high support in all four analyses (Fig. 1d; Figure S8). Alleculinae (six species) was monophyletic (BS 97–100). *C. sulcifrons* was sister to *Diaperis boleti* (Linnaeus) (BS 87–100), and in three of the four analyses these two formed a clade with *Ulomoides dermestoides* (Chevrolat) and *Phaleria cadaverina* (Fabricius) (BS 73–95; not recovered in the AA +Long tree). *Opatrum*, *Gonocephalum*, *Melanesthes* and *Heterotarsus carinula* Marseul formed a core Opatrini clade (BS 100) that included *G. coriaceum*, although neither *Gonocephalum* nor *Opatrum* was monophyletic. *Micropedinus pallidipennis* was sister to *Centorus elongatus* (Herbst) (BS 92–99; 78 in the AA +Long tree). *Stenomorpha*, *Pelecyphorus*, *Philolithus*, *Machla* and *Asbolus* formed a core Pimeliinae clade (BS 100), and *Oochrotus unicolor* Lucas (Diaperinae) was sister to *Alphitobius diaperinus* (Panzer) (Tenebrioninae) (BS 99–100 except in the NT12 +Long tree). Three species were consistently placed outside their recorded subfamilies. *Anatolica potanini* (Pimeliinae) was sister to *Melanesthes exilidentata* Ren within Opatrini (BS 100). *Myladina unguiculina* (Blaptinae) was placed within or next to the core Pimeliinae clade, mostly as sister to *Asbolus verrucosus* LeConte (BS 75–96). *Heterotarsus inflatus* Lacordaire (Blaptinae) was nested within Stenochiinae with *Strongylium* and *Promethis valgipes* (Marseul) (BS 99–100).

In the +Long trees (Fig. 1d,e; Figure S8a,b), the 19 long-branch Lagriinae formed a clade (BS 100) whose position differed between data types. In the NT12 tree, this clade was the first lineage to diverge within the ingroup, next to the outgroups, but this placement was weakly supported (BS 41 for the remaining ingroup taxa). In the AA tree, it grouped with *Crypsis* + *Scaphidema* + *Eledona* (BS 65; *Crypsis* + *Scaphidema* 100, with *Eledona* 86), and this group was sister to the clade containing most of Tenebrioninae, Alleculinae, Diaperinae, Stenochiinae and Blaptinae (BS 99). Lagriinae was therefore not monophyletic in either +Long tree. *Crypsis* + *Scaphidema* grouped with *Tenebrio* in the NT12 tree (BS 59) but with the long-branch Lagriinae in the AA tree, and *Eledona* grouped with *Tribolium* in the NT12 tree (BS 83) but with *Crypsis* + *Scaphidema* in the AA tree. Backbone support was generally low (NT12 41–83; AA 65–99).

After the long-branch taxa were removed (Fig. 1d; Figure S8c,d), the NT12 and AA trees converged at the subfamily level. Both recovered (1) a Pimeliinae + *Myladina* clade (NT12 99, AA 97), (2) Lagriinae, represented here only by *Micropedinus* + *Centorus* (NT12 92, AA 98), and (3) a tenebrionoid clade of Tenebrioninae, Alleculinae, Diaperinae, Stenochiinae and Blaptinae (BS 100), with Lagriinae sister to clade (3) (NT12 80, AA 90) and *Tenebrio* diverging first within clade (3) (NT12 98, AA 91). The number of conflicting bipartitions with BS ≥ 70 between the NT12 and AA trees fell from 14 in the +Long dataset to 7 in the −Long dataset. At BS ≥ 95, the threshold recommended for ultrafast bootstrap, only one conflict remained in the +Long dataset (the position of *Heterotarsus inflatus* within Stenochiinae) and none in the −Long dataset. The remaining conflicts at BS ≥ 70 involved relationships among genera within Alleculinae, Pimeliinae and Stenochiinae. Relationships within clade (3) remained poorly supported (NT12 45–59; AA 19–54). In the NT12 tree, *Blaps*, *P. strigosus* and Opatrini formed a Blaptinae clade (BS 87), with *P. strigosus* sister to the core Opatrini (BS 96); in the AA tree, *Blaps* grouped with *Nalassus laevioctostriatus* (Goeze) (Tenebrioninae: Helopini) (BS 61) and *P. strigosus* formed an isolated lineage. Within Pimeliinae, *I. ornata* was sister to *Pimelia laevigata* in the NT12 tree (BS 74) but part of a basal grade in the AA tree, and *C. atropos* was placed near the root with the outgroups in three of the four trees.

### Topology tests and genetic distances

The NT12 data rejected the AA ML topology for both datasets, and the AA data rejected the NT12 ML topology for the −Long but not the +Long dataset (Table 2). Monophyly of Blaptinae (H1) was not rejected by the NT12 data or the AA −Long data, and was only marginally rejected by the AA +Long data. Monophyly of *Heterotarsus* (H2), placement of *A. potanini* in Pimeliinae (H3) and placement of *M. unguiculina* in Blaptinae (H4) incurred very large likelihood costs (ΔlnL 261–397 for H2 and H4; 885–1005 for H3). They were rejected by all four datasets, except that the AU test did not reject H2 on the NT12 −Long data despite rejection by the KH and SH tests. Monophyly of Diaperinae (H5), Tenebrioninae (H6) and Pimeliinae (H7) was rejected by all datasets. Monophyly of Lagriinae (H8) was not rejected by the NT12 +Long data (*P* = 0.100) but was rejected by the AA +Long data (*P* = 0.012).

**Table 2.** ***P* values of approximately unbiased (AU) tests for alternative topologies. Values in bold indicate rejection (*P* < 0.05); —, not tested.**

| Hypothesis | NT12, −Long | NT12, +Long | AA, −Long | AA, +Long |
|---|---|---|---|---|
| AA ML tree | **< 0.001** | **0.005** | best | best |
| NT12 ML tree | best | best | **0.019** | 0.098 |
| H1 Blaptinae monophyletic | 0.595 | 0.618 | 0.076 | **0.039** |
| H2 *Heterotarsus* monophyletic | 0.169† | **< 0.001** | **0.001** | **< 0.001** |
| H3 *Anatolica potanini* in Pimeliinae | **< 0.001** | **< 0.001** | **< 0.001** | **< 0.001** |
| H4 *Myladina unguiculina* in Blaptinae | **< 0.001** | **< 0.001** | **< 0.001** | **< 0.001** |
| H5 Diaperinae monophyletic | **< 0.001** | **0.002** | **< 0.001** | **< 0.001** |
| H6 Tenebrioninae monophyletic | **< 0.001** | **< 0.001** | **< 0.001** | **< 0.001** |
| H7 Pimeliinae monophyletic | **0.007** | **< 0.001** | **0.005** | **< 0.001** |
| H8 Lagriinae monophyletic | — | 0.100 | — | **0.012** |

† ΔlnL = 356.3; rejected by the KH and SH tests (*P* < 0.001).

The uncorrected NT12 *p*-distance between *A. potanini* and *M. exilidentata* was 2.3% (AA 4.8%), lower than that of any of the 24 congeneric pairs in the dataset (excluding the *Heterotarsus* pair) (2.7–12.1%, median 7.3%; Fig. 2a). The closest taxon to *M. unguiculina* was *Stenosis austini* Lemaire & Soldati (Pimeliinae; 9.4%), and the closest to *H. inflatus* was *Strongylium nakanei* Masumoto (Stenochiinae; 9.6%). The distance between *H. inflatus* and *H. carinula* (12.6%) exceeded every congeneric distance in the dataset.

**Fig. 2.**
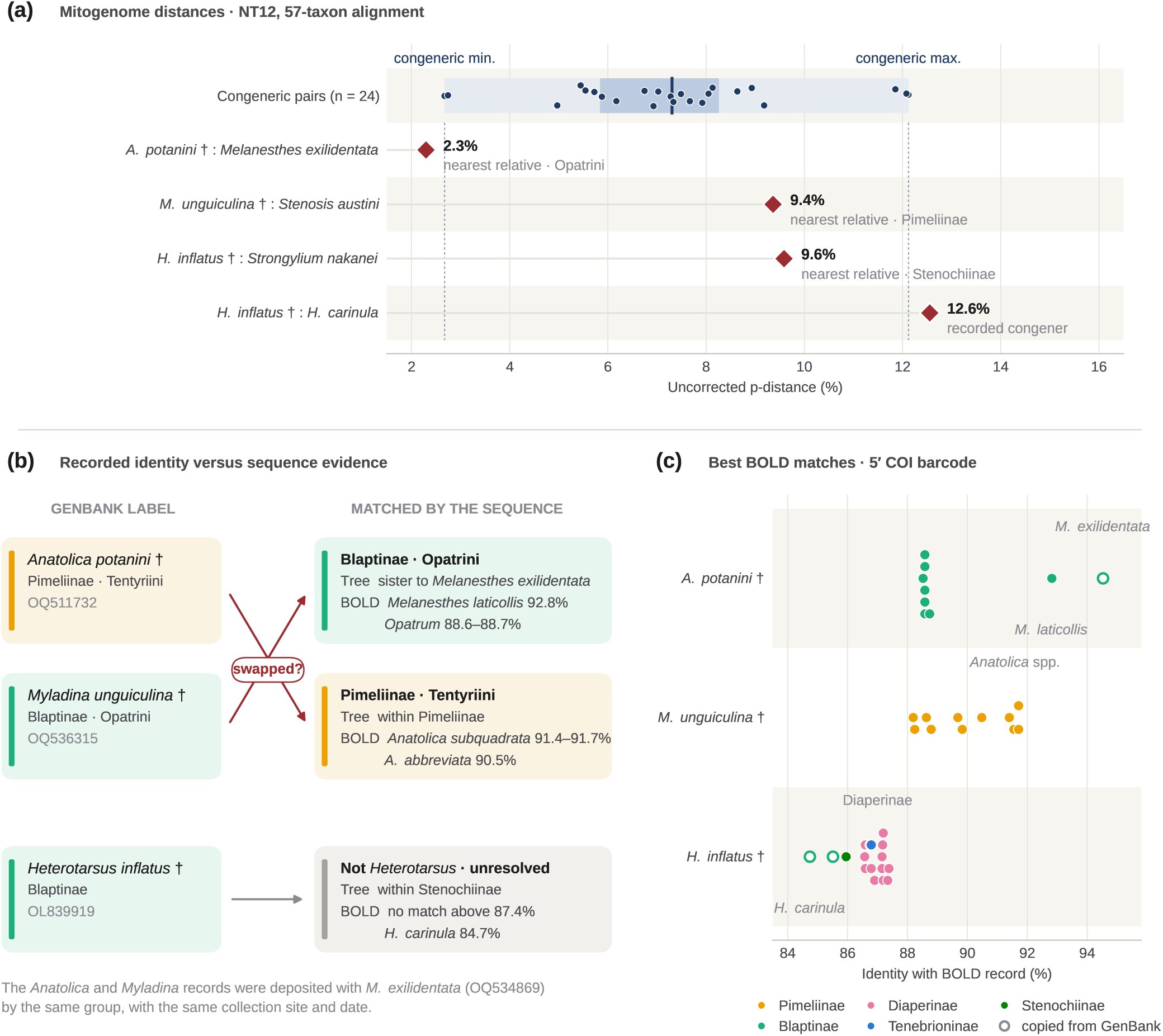
Evidence that three GenBank mitogenomes derive from misidentified or mislabelled specimens. (a) Uncorrected *p*-distances (NT12, −Long alignment) of the three sequences (red diamonds) to their nearest relatives and, for *Heterotarsus inflatus*, to its recorded congener, compared with all 24 congeneric pairs in the dataset, excluding the *Heterotarsus* pair (blue; light band, range; dark band, interquartile range; line, median; dashed lines, congeneric minimum and maximum). (b) Recorded identity of each sequence and the taxon indicated by the mitogenome trees and by the BOLD comparison; the records attributed to *Anatolica potanini* and *Myladina unguiculina* each match the recorded genus of the other. (c) Identity of the 5′ COI barcode region (File S1) with the best matches in the public non-redundant COI library of the BOLD Identification Engine (accessed 22 November 2026), coloured by subfamily; open circles are records copied from GenBank, and records identical to the query sequences themselves are omitted.

### Reanalyses with all long-branch taxa retained

Both model-based reanalyses of the +Long data removed the placement of the long-branch Lagriinae as sister to all other ingroup taxa that was recovered from the NT12 data under standard models (Fig. 1e). In the RY-coded NT12 tree of 81 ingroup taxa, the 19 long-branch Lagriinae formed a clade (UFBoot 99) that was sister to *Micropedinus pallidipennis* (56), with *Centorus elongatus* sister to the tenebrionoid clade (54), so that Lagriinae were paraphyletic, albeit with weak support. The Lagriinae + tenebrionoid clade received 83, the tenebrionoid clade 98, Blaptinae 96 and Alleculinae 99. *Crypsis* + *Scaphidema* + *Eledona* (81) grouped near *Tenebrio*, *Morphostenophanes* was nested within Stenochiinae (96), and Pimeliinae formed a basal grade with *Cnemeplatia atropos* diverging first. The RY-coded 57-taxon tree gave the same arrangement, with *Micropedinus* and *Centorus* as successive sisters to the tenebrionoid clade (96 and 96) and Blaptinae recovered (83).

In the PMSF tree of the 81-taxon AA data, the long-branch Lagriinae (100) were sister to the whole tenebrionoid clade (100 for the combined clade), and *Micropedinus* + *Centorus* (98) were sister to both (67), so that Lagriinae were not monophyletic; this is the position in which the long-branch Lagriini are drawn in Fig. 1d. In the original AA tree the long-branch Lagriinae were nested within the tenebrionoid clade as sister to *Crypsis* + *Scaphidema* + *Eledona* (65). Under PMSF this group returned to the tenebrionoid clade (79), which was monophyletic (84), and Alleculinae (99) and Stenochiinae including *Morphostenophanes* (97) were recovered. Pimeliinae again formed a basal grade, with *C. atropos* and *Pimelia laevigata* diverging first. Under both approaches, the three probably misidentified sequences kept the positions they had in all other analyses.

The placement of the long-branch Lagriinae also depended on the outgroup (Figure S9). With the outgroups used throughout, the nucleotide tree placed the 19 long-branch Lagriinae one node from the ingroup root, as the sister group of the remaining 62 ingroup taxa, with the same weak support for that split as in the main analysis (BS 43, against 41 above), so the independently built alignment reproduced the published placement. With *Usechus lacerta* and *Vincenzellus ruficollis* as outgroups the same 19 taxa remained monophyletic (BS 94) but lay six nodes from the ingroup root, as the sister group of a 46-taxon clade of Tenebrioninae, Alleculinae, Blaptinae, Stenochiinae and Diaperinae; with ten tenebrionoid outgroups they lay four nodes from the root in the same position (BS 87). In both, *C. atropos* took their place as the first-diverging ingroup lineage. With outgroups from outside Tenebrionoidea the clade was not recovered at all, the 19 taxa falling into groups of 10 and 9. The amino acid trees were far less sensitive, placing the clade six nodes from the ingroup root under all three tenebrionoid outgroup sets (BS 100) and two nodes from it under the distant outgroups. A position that moves between the base of the tree and its interior when nothing but the outgroup changes is what is expected of an attracted branch rather than of a genuinely early-diverging lineage.

### Codon usage, strand asymmetry, rates and selection

The 24 long-branch taxa fell into two compositional groups (Fig. 3a,b; Figure S10; Table S4). The *Lagria*–*Cerogria* clade (*Lagria*, *Cerogria* and *Aulonogria*; nine species analysed, see below) had extremely AT-rich third codon positions (90.3–95.2%, versus 68.2–92.0% in the retained taxa) and the strongest codon usage bias (ENC 30.4–34.6, versus 33.1–49.3; both *P* < 10^−5^). Their proteins were enriched in amino acids encoded by AT-rich codons (F, Y, M, I, N, K: median 42.7% versus 38.6%) and depleted in those encoded by GC-rich codons (G, A, R, P: 12.6% versus 15.0%; both *P* < 10^−5^). *Casnonidea*, *Chlorophila* and *Morphostenophanes* showed the opposite tendency, with the lowest AT content at third positions in the dataset (56.2–67.9%) and the weakest codon bias (ENC 51.6–55.9). Eight of the 62 RSCU values differed significantly between long-branch and retained taxa (FDR < 0.05). All taxa lay just below the ENC curve expected under mutational bias alone, indicating that codon usage is shaped mainly by nucleotide composition. The PCA of RSCU values was dominated by the contrast between A/T- and G/C-ending codons (PC1, 64.4% of the variance), and UUA (Leu) loaded most strongly on PC1. The leucine codons illustrate the shift. In the *Lagria*–*Cerogria* clade, UUA was strongly over-used (median RSCU 4.68 versus 2.89 in the retained taxa) and CUA was nearly absent (0.24 versus 1.13), whereas the other long-branch taxa did not differ from the retained taxa (2.64 and 1.07).

**Fig. 3.**
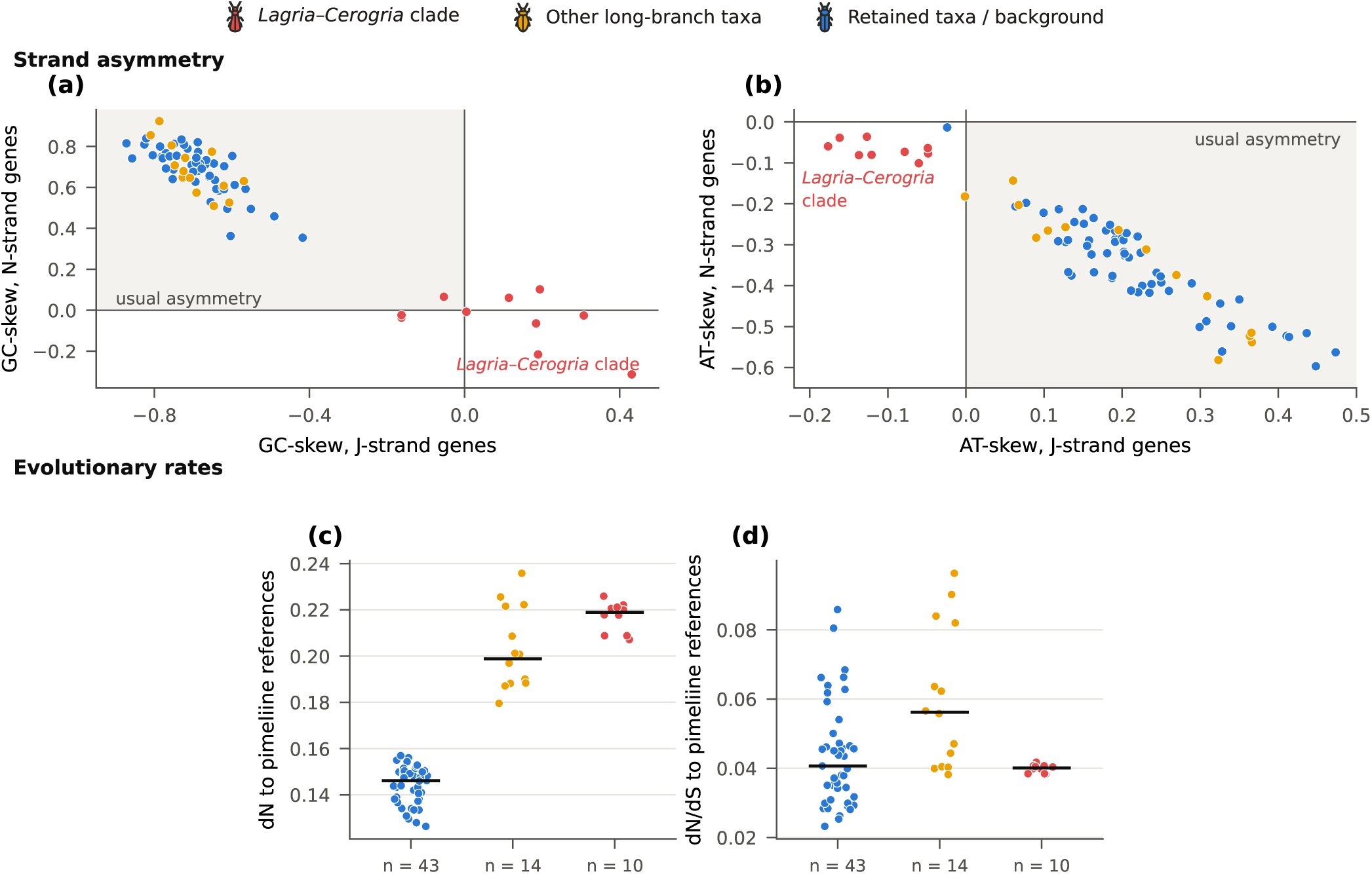
Strand asymmetry and evolutionary rates of the 13 protein-coding genes. (a) GC-skew and (b) AT-skew at third codon positions of genes on the J strand plotted against those on the N strand; shading marks the usual asymmetry (negative J-strand and positive N-strand GC-skew in (a); positive J-strand and negative N-strand AT-skew in (b)). (c) Nonsynonymous distance (*d*_N_) and (d) *d*_N_/*d*_S_ of each non-pimeliine taxon to three pimeliine reference species; bars show medians and n is the number of taxa. Red, *Lagria*–*Cerogria* clade; amber, other long-branch taxa; blue, retained taxa and background branches.

The records deposited as *Lagria ophthalmica* (OL944018.1) and *Xenocerogria ruficollis* (OM048757.1), both flagged as unverified in GenBank, are 99.6–100% identical and probably derive from the same specimen or species. They form a terminal pair that is sister to the other *Lagria* species in all trees, and their COI barcode region was closer to *Lagria* (at most 93.5% identity, to unidentified specimens from Taiwan) than to *Cerogria* (at most 85.1%) among the public BOLD records of the two genera (accessed 24 November 2026); BOLD holds no record under either name. We therefore treat the two records as two individuals of one unidentified species, which we call *Lagria* sp. (OL944018/OM048757), so that the clade comprises nine species represented by ten sequences. The pair does not affect other relationships, and where a value is given per species it was taken from OM048757.1 alone. *Cerogria* was not monophyletic in any tree, because *C. kikuchii* and *C. pachycera* grouped with *Aulonogria* rather than with *C. janthinipennis* and *C. popularis* (Fig. 4a).

**Fig. 4.**
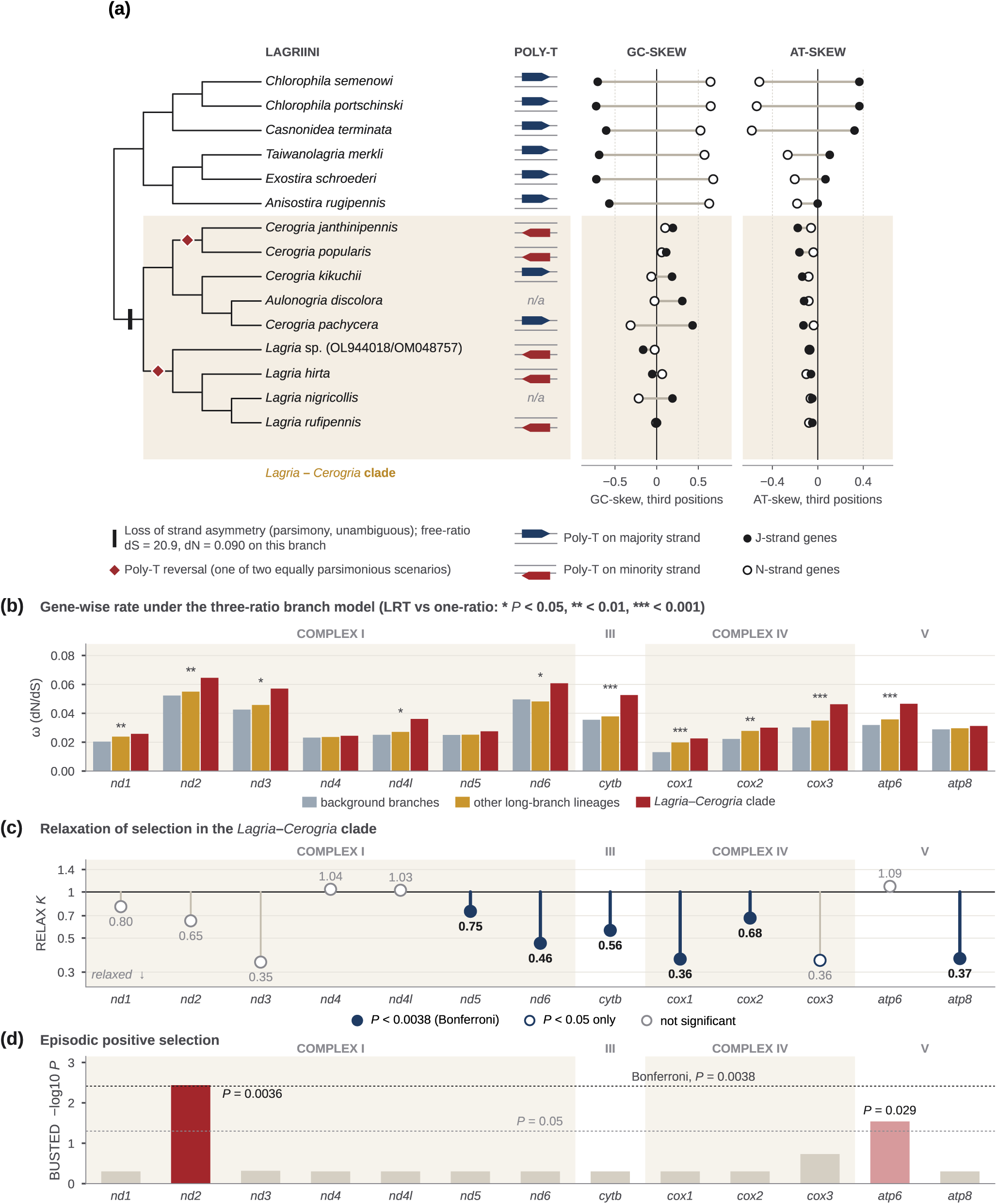
Strand asymmetry, poly-T orientation and relaxed selection in the *Lagria*–*Cerogria* clade. (a) Relationships of the *Lagria*–*Cerogria* clade (shaded) and other Lagriini (topology from the RY and PMSF trees), with the strand carrying the poly-T (paired lines: upper, majority strand; lower, minority strand; the block marks the poly-T, blue on the majority strand and red on the minority strand; n/a, control region incomplete) and the GC-skew and AT-skew at third codon positions of genes on the J strand (filled circles) and the N strand (open circles). The black bar marks the loss of strand asymmetry, reconstructed unambiguously by parsimony on the stem of the clade, where the free-ratio codon model also places most of the synonymous change (*d*_S_ and *d*_N_ of this branch are given), and red diamonds mark poly-T reversals under one of two equally parsimonious scenarios (the other is a single reversal on the stem of the clade followed by a return to the usual orientation in the *C. kikuchii*–*C. pachycera* lineage). (b) Gene-wise *ω* (*d*_N_/*d*_S_) of background branches, other long-branch lineages and the *Lagria*–*Cerogria* clade under the three-ratio branch model (42 taxa), with the genes grouped by complex as in (c) and (d); asterisks mark significant likelihood-ratio tests against the one-ratio model (*, *P* < 0.05; **, *P* < 0.01; ***, *P* < 0.001). (c) Relaxation or intensification parameter *K* from RELAX for each gene (log scale; 27 taxa, with the nine species of the clade and its stem and internal branches as test branches); *K* < 1 indicates relaxed selection relative to the reference branches. Filled circles, significant after Bonferroni correction for 13 tests (*P* < 0.0038); open blue circle, *P* < 0.05 only; open grey circles, not significant. (d) BUSTED test of gene-wide episodic positive selection on the same branches, shown as −log_10_ P; dashed lines mark *P* = 0.05 and the Bonferroni threshold. The signal in *nd2* derives from an indel-rich segment in which conserved CCC (Pro) codons are replaced by TTT or TAT (see text).

The *Lagria*–*Cerogria* clade also differed in strand asymmetry (Fig. 3a,b). In almost all other taxa, third positions of J-strand genes had a negative GC-skew and a positive AT-skew, and N-strand genes the reverse (median GC-skew −0.69 and +0.70; AT-skew +0.20 and −0.32); the only exceptions were J-strand AT-skews near zero in *Anisostira rugipennis* (Lewis) (−0.001) and *Cnemeplatia atropos* (−0.024). In the *Lagria*–*Cerogria* clade, these skews were lost or reversed (GC-skew +0.18 and −0.02; AT-skew −0.12 and −0.07; all *P* < 10^−5^). The other long-branch taxa had normal strand asymmetry (*P* > 0.5). Because species are not phylogenetically independent, these species-level tests are descriptive.

The reversal is not confined to the protein-coding genes. The two ribosomal RNA genes lie on the N strand, code for no protein and are constrained by the secondary structure of the transcript rather than by the genetic code, so they provide a test of the asymmetry that is independent of codon usage and amino acid composition. Aligning *rrnL* and *rrnS* of 79 of the present genomes to the comparative structures of *Drosophila* (Cannone et al., 2002) and scoring the unpaired positions separately from the helices gave the same contrast. AT-skew of the *rrnL* loops rose from −0.183 in the other taxa to −0.061 in the long-branch taxa and that of the *rrnS* loops from −0.081 to +0.033 (*P* = 1.5 × 10⁻⁴ and 4 × 10⁻⁷), while AT-skew at fourfold sites of the J-strand protein genes fell from +0.130 to +0.022 (*P* = 7 × 10⁻⁴). The two strands shifted in opposite directions and by almost the same amount, 0.12 against 0.11, which is what an exchange of strand-specific mutational bias produces and what selection on the proteins alone would not (Fig. 5a,b). Drawn on the secondary structures, the positions that shift are spread over both molecules rather than confined to one domain (Figure S11). Paired positions of the two genes shifted in the same direction as the loops but by less (+0.071 and +0.072), as expected where base pairing constrains which substitutions are tolerated. The acceleration was also specific to the protein-coding genes. Uncorrected distances to the three pimeliine references rose by 45% in the protein-coding genes of the *Lagria*–*Cerogria* clade (median 0.222 to 0.323) but by only 20% in *rrnL* + *rrnS* (0.232 to 0.278), so the ratio of ribosomal to protein divergence fell from 1.05 in the retained taxa to 0.88 in the clade and 0.92 in the other long-branch taxa (both P < 10⁻⁵; Fig. 5c). The three reference species are not responsible for this. Measuring the same distances to all of the retained taxa instead returns almost the same values, 1.05, 0.88 and 0.91 (*P* = 2 × 10⁻⁶ and 3 × 10⁻⁶), and measuring rate on the tree rather than between taxa gives 0.61 and 0.75 of the retained value (Figure S12). The ribosomal genes therefore did not keep pace with the proteins, although their composition shifted as much.

**Fig. 5.**
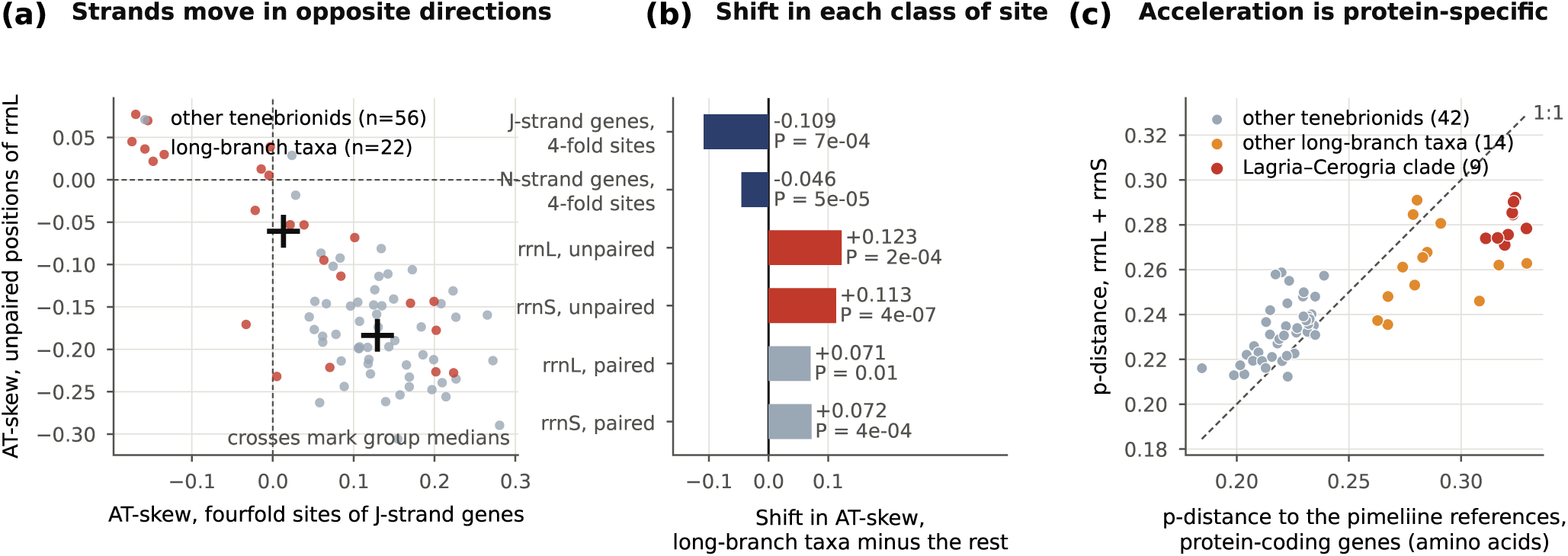
Strand asymmetry in the ribosomal RNA genes. *rrnL* and *rrnS* lie on the N strand, code for no protein and are constrained by the secondary structure of the transcript, so they test the asymmetry independently of codon usage and amino acid composition. **(a)** AT-skew at the unpaired positions of *rrnL* against AT-skew at fourfold sites of the J-strand protein-coding genes, one point per species; crosses mark the group medians and the dashed lines zero skew. **(b)** Difference between the long-branch taxa and the rest in each class of site, with two-sided Mann–Whitney *P* values. **(c)** Uncorrected p-distance of each non-pimeliine taxon to the three pimeliine references, for *rrnL* + *rrnS* plotted against the protein-coding genes (amino acids); the dashed line is 1:1. The same shift drawn at each position of the two molecules is shown in Figure S11.

Within the *Lagria*–*Cerogria* clade, the order and coding strand of all protein-coding and rRNA genes and the position of the control region were conserved; the only departure was the absence of *trnP* from *Aulonogria discolora* Chen. The *nd4l*–*nd6* junction of this record is 76 bp long, against 128–134 bp in six other Lagriini; it aligns closely with *trnT* of its sister species *Cerogria pachycera* (Fairmaire) but lacks the c. 55 bp that encode *trnP* in that species, and *nd6* follows *trnT* directly. No *trnP* was detected elsewhere in the record by ARWEN (Laslett & Canbäck, 2008), tRNAscan-SE (Chan & Lowe, 2019) or BLAST searches with the *trnP* of five related Lagriini. Because the record is flagged as unverified in GenBank, a genuine loss cannot be distinguished from an assembly error that removed this segment. Two genuine rearrangements were found elsewhere (Table S5): *trnW* and *trnC* were transposed in *Anisostira rugipennis* (Lagriini), and in *Latheticus oryzae* (Tenebrioninae) the *trnI*–*trnQ*–*trnM*–*nd2*–*trnW* block was inverted, with a change of coding strand, so that the control region lay between *trnI* and *trnC*. The records of *Scaphidema metallicum* and *Strongylium suspicax* (Kolbe) are incomplete and lack part of the region between *nd1* and *nd2* (the control region, *rrnS* and several tRNA genes). All other mitogenomes had the ancestral insect gene order; where GenBank annotations departed from it, the differences reflected reverse-complement deposition or annotation errors.

All long-branch taxa showed accelerated nonsynonymous evolution (Fig. 3c). The *d*_N_ to the pimeliine references was 0.207–0.226 in the *Lagria*–*Cerogria* clade and 0.180–0.236 in the other long-branch taxa, compared with 0.126–0.157 in the retained taxa (both *P* < 10^−5^). Synonymous distances were saturated (*d*_S_ > 1.7), so *d*_S_ was not compared directly and *d*_N_/*d*_S_ values are interpreted with caution (see Discussion). The *d*_N_/*d*_S_ to the references was elevated in the other long-branch taxa (median 0.056 versus 0.041; *P* = 0.006) but not in the *Lagria*–*Cerogria* clade (0.040; *P* = 0.89) (Fig. 3d).

The codeml branch models showed the same contrast (Table S4). In the 42-taxon dataset, the two-ratio model fitted better than the one-ratio model (*ω* = 0.059 versus 0.051; 2ΔlnL = 47.0, *P* < 10^−11^), and the three-ratio model fitted better still (2ΔlnL = 128.8, *P* < 10^−29^), with *ω* elevated in the other long-branch lineages (0.068) and slightly reduced in the *Lagria*–*Cerogria* clade (0.047) relative to the background (0.051). The same pattern was obtained on the RY-coded NT12 topology (other long-branch lineages 0.066, *Lagria*–*Cerogria* clade 0.047, background 0.051; two-ratio versus one-ratio, 2ΔlnL = 32.4, *P* < 10^−7^; three-ratio versus two-ratio, 2ΔlnL = 102.9, *P* < 10^−23^; Table S4), so this result does not depend on the AA topology. With all 81 ingroup taxa, the two-ratio model fitted much better than the one-ratio model (one-ratio *ω* = 0.050; 2ΔlnL = 412.8, *P* < 10^−90^), and the three-ratio model again fitted better than the two-ratio model (2ΔlnL = 122.9, *P* < 10^−27^) and *ω* was again highest in the other long-branch lineages (0.073), but *ω* of the *Lagria*–*Cerogria* clade (0.051) slightly exceeded the background (0.045). In gene-wise analyses, *ω* of the *Lagria*–*Cerogria* clade exceeded the background in all 13 genes, and the three-ratio model was significant for 10 genes, most strongly for *cox1*, *cytb*, *cox3* and *atp6* (Fig. 4b). All *ω* estimates from the branch models were low (0.013–0.073). Among genes, background *ω* was lowest in *cox1* (0.013), *nd1* (0.020) and *cox2* (0.022) and highest in *nd2* (0.052) and *nd6* (0.050), in line with the strong functional constraint on the cytochrome c oxidase subunits.

Branch-site model A detected no positive selection in either the *Lagria*–*Cerogria* clade or the other long-branch lineages: *ω*_2_ was estimated at 1 and 2ΔlnL = 0 in both tests, and 7–9% of codons fell into the foreground class with *ω* = 1. The power of these tests is limited, because synonymous sites are saturated and composition is non-stationary. RELAX indicated relaxed selection in the *Lagria*–*Cerogria* clade for seven genes (*K* = 0.36–0.75), six of which remained significant after Bonferroni correction (*atp8*, *cox1*, *cox2*, *cytb*, *nd5* and *nd6*; *P* ≤ 0.0016; Table S4; Fig. 4c). BUSTED found no gene-wide evidence of episodic positive selection in 11 genes (*P* ≥ 0.18), including *cox1*, *cox3* and *cytb*; the signal was nominally significant for *atp6* (*P* = 0.029) and borderline after correction for *nd2* (*P* = 0.0036) (Fig. 4d). The *nd2* signal came from a short, indel-rich segment (alignment codons 79–92) in which two conserved proline codons (CCC) are replaced by TTT or TAT in *A. discolora* and *C. pachycera*, a change in the direction of the compositional shift, so we do not interpret it as adaptive.

### Control regions across subfamilies

Control regions of 75 species (70 from GenBank and the five new genomes) were compared across seven subfamilies; six records were excluded (Figure S13; Table S6). Length (734–2705 bp) and the density of stable stem-loops did not differ among subfamilies (Kruskal–Wallis, *P* = 0.089 and 0.382), whereas A+T content did (*P* < 0.001), being highest in Alleculinae (median 83.8%) and lowest in Blaptinae (77.7%), as did the number of (TA)n stretches (*P* = 0.014), which was highest in Stenochiinae (median 4). A poly-T stretch was present in all 75 control regions (Figure S13c). In 69 species it lay on the majority strand (12–21 nt), whereas in five Lagriini (*Cerogria janthinipennis* (Fairmaire), *C. popularis*, *Lagria hirta* (Linnaeus), *L. rufipennis* and *Lagria* sp.) and in *E. agricola* the majority strand instead carried a poly-A stretch of 11–19 nt, i.e. the poly-T lay on the opposite strand. Taking orientation into account, the poly-T was longest in Lagriinae (median 18.5 nt versus 13–16 nt in the other subfamilies; *P* < 0.001). In 59 of the 69 species with a majority-strand poly-T, a stable stem-loop (ΔG ≤ −8 kcal/mol) was predicted within 60 nt downstream, typically a long A–T-rich hairpin (Figure S14). Tandem repeats of 50 bp or longer occurred in 17 species from five subfamilies, without a consistent pattern.

In 61 of the 75 species the control region folded more stably than shuffled sequences of the same composition (*z* < −2). The *z*-score was unrelated to A+T content (Spearman ρ = −0.06) but became more negative with the span of tandem repeats (ρ = −0.31, *P* = 0.006) and differed among subfamilies (*P* = 0.043), being most negative in Pimeliinae (median −5.8) and Lagriinae (−5.4). Combined, the pimelioid and lagrioid lineages folded more stably than the tenebrionoid lineage (median *z* −5.8 versus −3.4; *P* < 0.001), and the long-branch Lagriini most stably of all (−6.5 versus −3.8; *P* = 0.033).

Within the *Lagria*–*Cerogria* clade, the poly-T lay on the majority strand only in *Cerogria kikuchii* (Kôno) and *C. pachycera* (18 nt each). Third-position J-strand GC-skews in the clade ranged from +0.43 (*C. pachycera*; N-strand −0.31) to −0.16 (*Lagria* sp.), with *Aulonogria discolora* Chen (+0.31) and *Lagria nigricollis* Hope (+0.19) also strongly reversed. Skews were on average weaker in the five species with a reversed poly-T (−0.16 to +0.19) than in *C. kikuchii* (+0.18) and *C. pachycera*, but the ranges overlapped (Fig. 4a). When the minority strand of these five species was read in the same way as the majority strand of other taxa, the poly-T was followed by a stable stem-loop (ΔG −8.2 to −12.5 kcal/mol) 8–56 nt downstream in four species, and 72 nt downstream in *C. popularis* (−21.0 kcal/mol). This is the same arrangement as in *C. kikuchii*, *C. pachycera*, other Lagriini and *Tenebrio molitor* Linnaeus (Figures S15 and S16). In four of the five species, a short motif (CTAACNTAAA) lay 15–18 nt downstream of the poly-T. In all five, the reversed poly-T lay 83–136 nt from the *trnI* end of the control region, whereas in the other Lagriini the poly-T lay 300–540 nt from the *rrnS* end.

Parsimony reconstruction on the tree of Lagriini (Fig. 4a) placed the loss of strand asymmetry unambiguously on the stem of the *Lagria*–*Cerogria* clade, because all species of the clade share it and none of the six other Lagriini do (J-strand GC-skew −0.16 to +0.43 versus −0.73 to −0.57). Reversal of the poly-T, by contrast, required two steps under either of two equally parsimonious scenarios: a single reversal on the stem of the clade followed by a return to the usual orientation in the *C. kikuchii*–*C. pachycera* lineage, or two independent reversals, in *C. janthinipennis* + *C. popularis* and in *Lagria*.

## Discussion

### Long-branch attraction explains conflicting mitogenomic trees

Our results explain why mitogenomic studies of Tenebrionidae have disagreed on the deepest split in the family. All lagriine mitogenomes sequenced by Wu *et al*. (2022) and Hu *et al*. (2024), which placed Lagriinae as sister to all other tenebrionids or outside the family, belong to the set of long-branch taxa identified here, and under standard models our NT12 tree likewise drew them to the base of the ingroup. Mitogenomic trees recover subfamily-level non-monophyly elsewhere in the beetles too, as in Scarabaeinae (Choi *et al*., in revision), so the screening applied here is not specific to Tenebrionidae. When these taxa were removed, or retained under RY coding or a profile mixture model, pimeliine lineages diverged first, as in nuclear and transcriptomic phylogenies (Kergoat *et al*., 2014; Ragionieri *et al*., 2023). The position of Lagriinae in mitogenomic trees therefore depends on which lagriines are sampled and how their heterogeneity is modelled, and should not be taken as evidence against the nuclear topology.

Accelerated substitution, compositional bias and saturation are the classic conditions for LBA (Felsenstein, 1978; Bergsten, 2005), and the long-branch taxa met all three. Consistent with this, they changed position between data types: the long-branch Lagriinae were drawn to the base of the ingroup in the NT12 tree, although with weak support (BS 41), and to other long-branch taxa in the AA tree. That *Crypsis* + *Scaphidema* and *Eledona* attached to different long-branch taxa in each analysis likewise suggests that their positions were determined by branch length rather than by phylogenetic signal. The topology tests agree: the non-monophyly of Lagriinae in the NT12 +Long tree was not significant, and its rejection by the AA +Long data is best attributed to the same attraction, because that tree placed the long-branch Lagriinae with other long branches. The strength of such attraction depends on the number and length of the long branches sampled and on the outgroup (Zou *et al*., 2020), although in isopods denser sampling alone did not remove the skew-driven artefact. Wei & Shi (2023), who analysed 39 species including fewer long-branch lagriines, recovered Lagriinae as monophyletic (posterior probability 0.87) with the long-branch Lagriini included, which supports our interpretation that their separation here is an artefact of sampling.

Removing the long-branch taxa reduced compositional heterogeneity and saturation, removed all deep supported conflicts between the AA and NT12 trees, and led both data types to the same subfamily-level structure. The outgroup test makes the same point from the other direction. The clade sits at the base of the nucleotide tree only with the outgroup used throughout; with the families that lie closest to Tenebrionidae it moves into the interior of the tree, and with outgroups from outside Tenebrionoidea it is not recovered at all (Figure S9). Its basal position is therefore a property of the outgroup rather than of the data, the behaviour Zou *et al*. (2020) described for isopod mitogenomes. Similar effects of compositional heterogeneity on beetle mitogenomic phylogenies have been reported at the family level (Song *et al*., 2010; Timmermans *et al*., 2016). Taxon removal is a blunt remedy, however, because the positions of the removed taxa can no longer be assessed. Recoding and models that accommodate site-heterogeneous substitution, such as profile mixture models (Lartillot & Philippe, 2004; Le *et al*., 2008), or non-stationary composition (Foster, 2004) are therefore preferable (Bergsten, 2005; Philippe *et al*., 2011).

Our reanalyses support this interpretation. With every long-branch taxon retained, RY coding of the nucleotides and a site-heterogeneous profile mixture for the amino acids both moved the long-branch Lagriinae away from the base of the ingroup and placed them with the lagrioid and tenebrionoid lineages, compatible with the −Long trees and with nuclear evidence placing Lagriinae in the lagrioid lineage close to the tenebrionoid one (Kergoat *et al*., 2014; Kamiński *et al*., 2021). Neither analysis, however, recovered Lagriinae as monophyletic. The high support in the PMSF tree should be treated with caution, because ultrafast bootstrap values can be inflated under model misspecification and the profiles were estimated on a guide tree that itself contained the artefact; that the PMSF tree nonetheless departed from its guide tree shows the change was driven by the model rather than the starting topology. The main conclusions drawn from the −Long datasets, the early divergence of pimeliine lineages and the monophyly of the tenebrionoid clade, therefore do not depend on taxon removal, whereas the monophyly and internal relationships of Lagriinae cannot be resolved with mitogenomes and the present sampling.

### Higher-level relationships and congruence with nuclear data

The −Long trees recovered Pimeliinae and Lagriinae (represented here only by *Micropedinus* and *Centorus*) as successive early-diverging lineages and Tenebrioninae, Alleculinae, Diaperinae, Stenochiinae and Blaptinae as a tenebrionoid clade. This agrees with the pimelioid, lagrioid and tenebrionoid lineages recognised in recent phylogenies based on nuclear genes (Kergoat *et al*., 2014; Kamiński *et al*., 2021) and with transcriptome-based phylogenomics, in which Pimeliinae are sister to all other tenebrionids and Lagriinae are the next lineage to diverge (Ragionieri *et al*., 2023; Table S7). The transcriptomic analysis also recovered Lagriinae, including *Lagria*, as monophyletic with maximal support, which supports our interpretation that the separation of the long-branch Lagriinae from *Micropedinus* and *Centorus* is an artefact rather than genuine non-monophyly. Of ten higher-level relationships compared, three (Alleculinae, Stenochiinae and the non-monophyly of Diaperinae and Tenebrioninae) were congruent with nuclear evidence in every analysis, six were congruent in some analyses but not in others, mostly those that included the long-branch taxa or used site-homogeneous models, and only the monophyly of Lagriinae including Lagriini was recovered in none (Table S7; Table S8). Alleculinae was strongly supported as monophyletic in every analysis, consistent with its current treatment as a subfamily of Tenebrionidae (Bouchard *et al*., 2021). Tenebrioninae was polyphyletic in every analysis and its monophyly was rejected by all datasets, in line with its status as an assemblage of heterogeneous tribes (Kergoat *et al*., 2014; Kamiński *et al*., 2021). Diaperinae was likewise not monophyletic. The stable sister relationship between *Oochrotus unicolor* and *Alphitobius diaperinus* suggests that the subfamily placement of Crypticini and Alphitobiini should be re-examined with nuclear data. Mitochondrial and nuclear data also conflict within tenebrionid genera, where the cause is different: in Aegean *Dailognatha*, mitogenomes disagree with 1610 nuclear loci through incomplete lineage sorting and mitochondrial introgression (Ntatsopoulos *et al*., 2026). Those processes act between closely related species and cannot explain conflict at the base of a family, where the long branches and compositional shifts described here are the simpler account.

Blaptinae, including *Blaps*, *Pedinus* and Opatrini, was recovered by the NT12 and RY-coded analyses (BS 83–96), and its monophyly was not rejected by the NT12 data, consistent with the concept of the subfamily proposed by Kamiński *et al*. (2021). The newly sequenced *P. strigosus* (Pedinini) and *G. coriaceum* (Opatrini) fell within this clade, and *P. strigosus* was sister to the core Opatrini in six of the seven analyses (BS 82–100), as expected from the opatrinoid clade of Kamiński *et al*. (2021). Within Opatrini, *Gonocephalum* and *Opatrum* were each non-monophyletic, and the boundary between these genera needs re-examination. Relationships among the tenebrionoid subfamilies remained poorly supported, and the NT12 and AA −Long trees still rejected each other, so mitogenomes alone are insufficient to resolve these deep divergences.

The early-diverging position of *Cnemeplatia atropos* near the outgroups, and the consequent rejection of Pimeliinae monophyly, are most likely artefacts. This sequence was the only one to deviate in composition in all four alignments, and its unstable placement is best attributed to compositional bias rather than to a genuine non-monophyly of Pimeliinae.

### Probable misidentifications in GenBank

Three GenBank sequences (Fig. 2) were consistently placed in subfamilies other than those of the species to which they are attributed, with high support in all analyses and very large likelihood costs for their recorded placements. Their genetic distances were also consistent with their phylogenetic positions rather than their names. The sequence attributed to *Anatolica potanini* (Pimeliinae: Tentyriini; OQ511732.1) was sister to *Melanesthes exilidentata* (Opatrini) at a distance lower than that of any congeneric pair in the dataset, suggesting that it derives from *Melanesthes* or a closely related opatrine species. The sequence attributed to *Myladina unguiculina* (Blaptinae; OQ536315.1) was nested within Pimeliinae and was closest to *Stenosis austini*, suggesting a misidentified pimeliine. The sequence attributed to *Heterotarsus inflatus* (Blaptinae; OL839919.1) was nested within Stenochiinae, far from its congener *H. carinula*, and was closest to *Strongylium nakanei*, suggesting a misidentified stenochiine. The records of *A. potanini*, *M. unguiculina* and *M. exilidentata* (OQ511732, OQ536315 and OQ534869) were submitted by the same group, with the same collection coordinates and dates, and their placements are what would be expected if the labels of the first two had been exchanged; the barcode comparisons below support such a mix-up within one batch. We treat these three sequences as probably misidentified or mislabelled. Such errors are easily mistaken for evidence of unexpected relationships, and comparison of COI barcodes with reference libraries (Hebert *et al*., 2003) before analysis would detect many of them.

Comparison with published COI sequences agreed with these conclusions. The *cox1* gene of the sequence attributed to *H. inflatus* was 79–83% identical to six published *Strongylium* barcodes but only 65% identical to the only published *H. carinula* barcode (MT129205.1). The *H. carinula* mitogenome was equally distant from that barcode (65%), so either the barcode or the *H. carinula* mitogenome is itself questionable. The *cox1* of *A. potanini* was 93.7% identical to that of *M. exilidentata* over 1531 bp. We also compared the 5′ COI barcode regions of the three sequences (File S1) with the public non-redundant COI library of the BOLD Identification Engine (Ratnasingham & Hebert, 2007; accessed 22 November 2026), ignoring records copied from the same GenBank sequences. The barcode attributed to *A. potanini* was closest to *Melanesthes laticollis* (92.8%) and other Opatrini (*Opatrum*, 88.6–88.7%), and none of its hits above 80% belonged to Tentyriini. Conversely, the barcode attributed to *M. unguiculina* was closest to *Anatolica subquadrata* (91.4–91.7%), *A. abbreviata* (90.5%) and other *Anatolica* (88.6– 89.8%). The two sequences therefore match each other’s recorded genera, as expected if their labels were exchanged (Fig. 2b,c). The barcode attributed to *H. inflatus* had no close match (at most 87.4%, to Diaperinae) and was only 84.7% identical to a record of *H. carinula*, so it could be assigned only to Tenebrionidae.

### Causes of the long branches

The long branches have two different causes. In the *Lagria*–*Cerogria* clade, accelerated evolution coincides with an extreme AT bias, the strongest codon bias in the dataset and a loss or reversal of the normal strand asymmetry. In insect mitogenomes the J strand normally shows a positive AT-skew and a negative GC-skew, and reversals have been linked to inversions of the control region, which contains the origin of replication, or to other changes in replication (Hassanin *et al*., 2005; Wei *et al*., 2010). Our data place a change in strand asymmetry at the origin of the clade but do not identify its cause. The free-ratio analysis is consistent with, but not independent of, this result: synonymous change, the component most sensitive to mutational bias, was concentrated on the stem, where parsimony also places the loss of asymmetry. Its magnitude should not be taken literally, because synonymous sites are saturated and the model assumes stationary codon frequencies, but its location is consistent with a single shift in mutational pressure at the origin of the clade.

Apart from the uncertain absence of *trnP* in *A. discolora*, gene order was unchanged throughout the clade, so the shift is not caused by relocated protein-coding genes. The reversed poly-T element kept its usual downstream stem-loop and a short shared motif, which indicates that it is homologous and reversed rather than lost; but poly-T orientation does not track strand asymmetry. The loss of asymmetry is shared by the whole clade and reconstructed on its stem, whereas reversal of the poly-T requires at least two changes within it, and the skews are reversed at least as strongly in *C. kikuchii* and *C. pachycera*, which keep the usual orientation, as in the species with a reversed poly-T (Fig. 4a); the poly-T was also reversed in *E. agricola* despite its normal skews. The reversals are therefore better read as secondary rearrangements in a lineage whose asymmetry had already changed than as the cause of that change. Whether the shift reflects an inversion of the replication origin that left no trace in the poly-T, or another change in replication, needs testing with complete control regions of more Lagriini, ideally from long-read sequencing.

Because *d*_N_/*d*_S_ of the clade was at most marginally elevated and depended on gene and taxon sampling, its long branches are best explained by a raised substitution rate combined with compositional convergence. RELAX detected relaxed selection in six genes, but that test also assumes stationary codon frequencies, and a mutational shift towards A and T that changes amino acids (Fig. 3b) would produce the same signal, so relaxation and compositional change cannot be separated with these data. There was no reliable evidence of positive selection. In this the clade differs from parasitic barnacles (Rhizocephala), whose mitogenomes also show long branches, a compositional shift, a reversed GC-skew and relaxed selection, but in addition positive selection at functional sites of *cox1*, *cox3* and *cytb*, interpreted as adaptation to hypoxia within the host (Jung *et al*., 2025); comparable tests on cerithioid gastropod mitogenomes likewise separate adaptive from compositional signal (Shin *et al*., 2025). In the *Lagria*–*Cerogria* clade the metal-binding residues of these proteins and Asp51 of the H channel of Cox1, replaced by glycine in Rhizocephala, are unchanged.

Reversals of strand asymmetry through inversion of the control region have been documented repeatedly in animals. Among insects, the GC-skew of the whole genome is reversed in all sequenced Philopteridae, Aleyrodidae and Braconidae, whose A+T-rich regions carry inverted replication-related elements (Wei *et al*., 2010), and reversed skews have been attributed to inverted replication origins in isopods (Kilpert & Podsiadlowski, 2006), in other arthropods and phyla (Hassanin *et al*., 2005) and in a few fishes (Fonseca *et al*., 2014; Gomes-dos-Santos *et al*., 2023). Two features of these cases parallel ours. In isopods, the reversed skews cause long-branch attraction that persists however many mitochondrial genes are analysed (Zou *et al*., 2020), as in the *Lagria*–*Cerogria* clade here; and in Antarctic notothenioid fishes an inversion of the control region has disrupted the usual asymmetry without yet reversing it, interpreted as a transitional state (Gomes-dos-Santos *et al*., 2023), which the near-zero skews of the *Lagria*–*Cerogria* species may also represent. One feature differs: in insects, reversed asymmetry has mostly been found together with extensive gene rearrangement (Wei *et al*., 2010), whereas these mitogenomes retain the ancestral gene order. A negative whole-genome AT-skew has already been recorded in *C. janthinipennis* (Wei & Shi, 2023); our denser sampling shows that the loss or reversal is shared by the whole clade, and to our knowledge such a lineage-wide change without gene rearrangement has not been reported previously in Coleoptera.

In the other long-branch lineages (*Crypsis*, *Scaphidema*, *Eledona*, *Morphostenophanes* and several Lagriini, Lupropini and Goniaderini), strand asymmetry was normal but *d*_N_/*d*_S_ was modestly elevated, consistent with relaxed purifying selection, although compositional deviation could produce a similar signal. Several were also unusually GC-rich at third positions, so compositional deviation in either direction was associated with long branches. Branch-site tests detected no positive selection in any long-branch lineage, and all *ω* values remained low. The long branches are therefore best regarded as a methodological problem for phylogenetic inference rather than a signature of adaptation. Two limitations apply. Synonymous sites were saturated, so *d*_S_ on long branches is probably underestimated and *d*_N_/*d*_S_ correspondingly inflated, and the modest elevation elsewhere may partly reflect saturation rather than relaxed constraint. The codon models also assume stationary codon frequencies, an assumption violated by the compositional shift in the *Lagria*–*Cerogria* clade, which may explain why its *ω* estimates depend on gene and taxon sampling: slightly below the background in the concatenated 42-taxon analysis, but above it gene-wise and with all 81 taxa.

### Mitogenome organisation and control regions

The five new mitogenomes share the gene content, ancestral gene order, strong AT bias and strand asymmetry typical of Tenebrionidae and of beetles in general (Cameron, 2014), and the two rearrangements found among the other taxa are each confined to a single species, so mitogenome organisation provides no rearrangement characters for the relationships discussed above. The use of TTG as the start codon of *nd1*, incomplete stop codons completed by post-transcriptional polyadenylation (Ojala *et al*., 1981) and the *atp8*–*atp6* and *nd4*–*nd4l* overlaps are widespread in insects (Cameron, 2014).

Across the family, the basic elements of the control region, a poly-T stretch followed by an A–T-rich stem-loop and scattered (TA)n stretches, were shared by all species examined. These elements are conserved across insects and have been implicated in the initiation of replication (Zhang & Hewitt, 1997). Differences among subfamilies were quantitative rather than qualitative and, because several subfamilies were represented by few species and folding scores were influenced by tandem repeats, carry little phylogenetic information. The long-branch Lagriini also had the longest poly-T elements and the most strongly folded control regions, so their unusual evolution extends beyond the protein-coding genes to the control region.

## Conclusions

Mitogenomic phylogenies of Tenebrionidae are sensitive to a small number of fast-evolving, compositionally deviant lineages. First, 24 such taxa, identified as root-to-tip outliers by explicit criteria, account for the conflicting placements of Lagriinae in earlier mitogenomic studies: removing them, or retaining them under RY coding or a site-heterogeneous profile mixture, recovered early-diverging pimeliine lineages and a monophyletic tenebrionoid clade, in agreement with nuclear phylogenomic evidence. Lagriinae, however, were not recovered as monophyletic when the long-branch Lagriini were included. Second, the long branches have two sources: in the *Lagria*–*Cerogria* clade, a shift in mutational pressure associated with a clade-wide loss or reversal of strand asymmetry without detectable gene rearrangement, which control-region poly-T orientation does not track; in the other lineages, relaxed purifying selection or compositional deviation. No lineage showed convincing evidence of positive selection; the one gene-wide signal that survived correction is attributable to the compositional shift itself. Third, three GenBank sequences probably derive from misidentified or mislabelled specimens, and two others are near-identical. We recommend that mitogenomic studies of Tenebrionidae screen for long-branch and compositionally deviant taxa, verify public sequences against barcode libraries and one another and apply heterogeneous models, and that the deep relationships within the tenebrionoid lineage be addressed with slowly evolving representatives of the long-branch lineages and with nuclear data.

## Data availability statement

The five new mitogenome sequences are available in GenBank under accession numbers QB388044, QB388045 and QB407953–QB407955. Accession numbers of all published sequences analysed are listed in Table S1. Alignments, partition files, tree files, codeml input and output files, analysis scripts, command lines, random seeds and log files are deposited in Zenodo (Ko et al., 2026; https://doi.org/10.5281/zenodo.24913578) and will be made publicly available upon acceptance of the manuscript; until then they are available from the corresponding authors on request.

## Acknowledgements

The AI assistants Claude Opus 5.5 and Claude Fable 5.2 (Anthropic, accessed November 2026) were used as tools, under the authors’ direction, to write and debug the analysis scripts that accompany the data and to run them on the authors’ data, to write the code that draws the figures, and to draft and edit the text. Every plotted figure in this paper is drawn by one of those scripts from the alignments, trees, structures and tables cited in its legend, and the photographs of voucher specimens in Figure S1 are unaltered originals. No image was generated or altered by a generative AI tool, and no AI tool was used to manipulate or enhance any figure or photograph. The authors designed the study, checked every script, output and figure, made all scientific interpretations and take full responsibility for the content. This work was supported by a grant to U.W. Hwang from the National Research Foundation of Korea (NRF) funded by the Ministry of Science and ICT (MSIT), Republic of Korea (RS-2025-00561309).

## Author contributions

Conceptualization: U.W.H. and S.H.K. Methodology: S.H.K. and U.W.H. Investigation: S.H.K. and B.P. Resources (specimens): B.P. Formal analysis: S.H.K. (initial analyses) and U.W.H. Validation (advice on analyses and interpretation): J.-K.P. Writing – original draft: S.H.K. and U.W.H. Writing – review and editing: U.W.H. and J.-K.P. Funding acquisition, supervision and project administration: U.W.H. All authors approved the final manuscript.

## Conflict of interest statement

The authors declare no conflicts of interest. None of the authors has a financial or non-financial interest, affiliation or relationship that could be perceived to have influenced the work reported here.

## Supporting information

**Figure S1.**
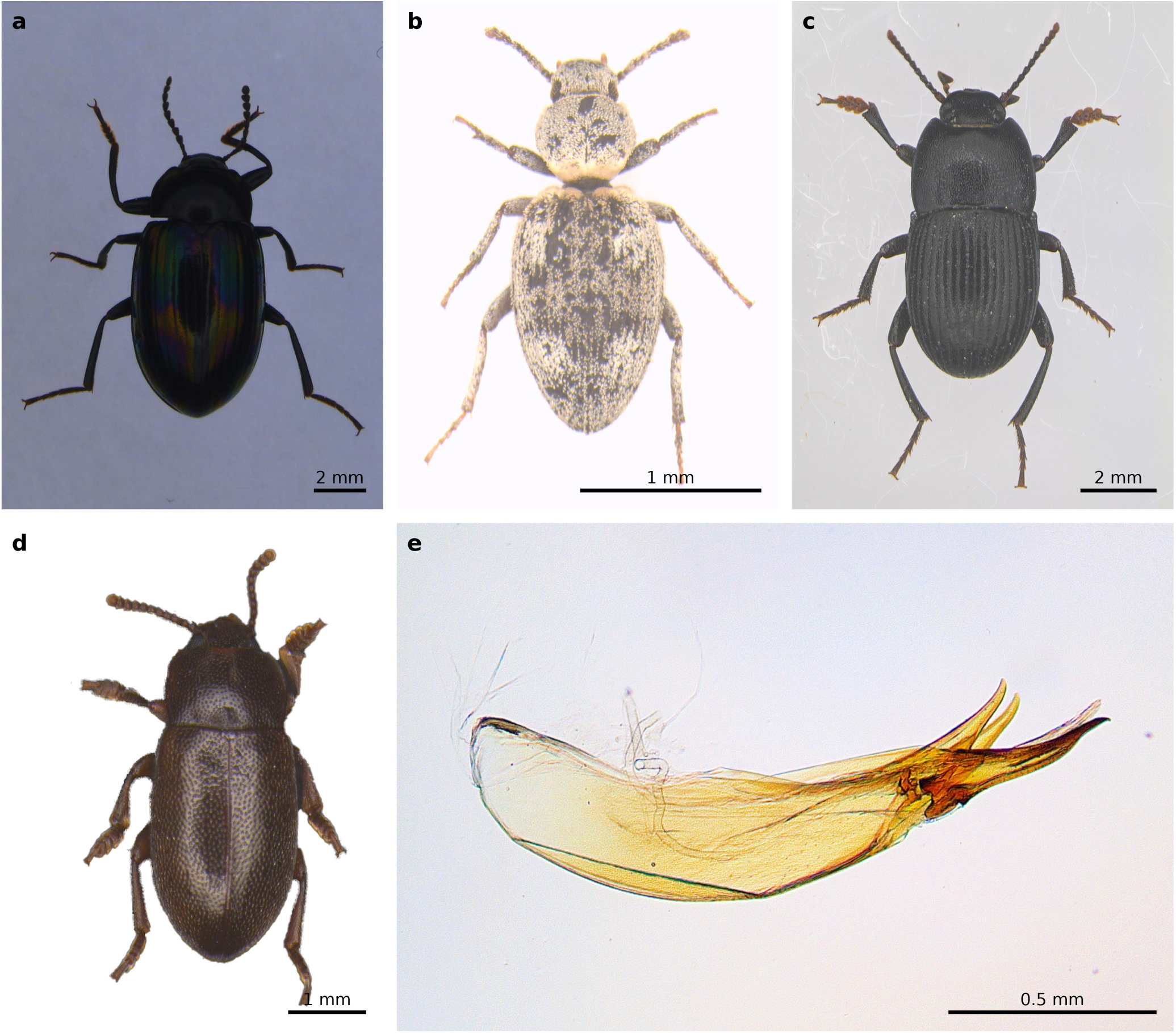
Specimens of the newly sequenced species. Dorsal habitus of (a) *Ceropria sulcifrons*, (b) *Idisia ornata*, (c) *Pedinus strigosus* and (d) *Micropedinus pallidipennis*; (e) aedeagus of *M. pallidipennis* in lateral view, mounted on a glass slide. No photograph of *Gonocephalum coriaceum* was available. Photographs (a–d) were taken with a Leica MC190 HD camera on a Leica M205 C stereomicroscope, and (e) with an E3ISPM06300KPB digital camera (ToupTek Photonics, Hangzhou, China) on an Olympus BX51 compound microscope (Olympus, Tokyo, Japan). Scale bars: (a, c) 2 mm; (b, d) 1 mm; (e) 0.5 mm.

**Figure S2.**
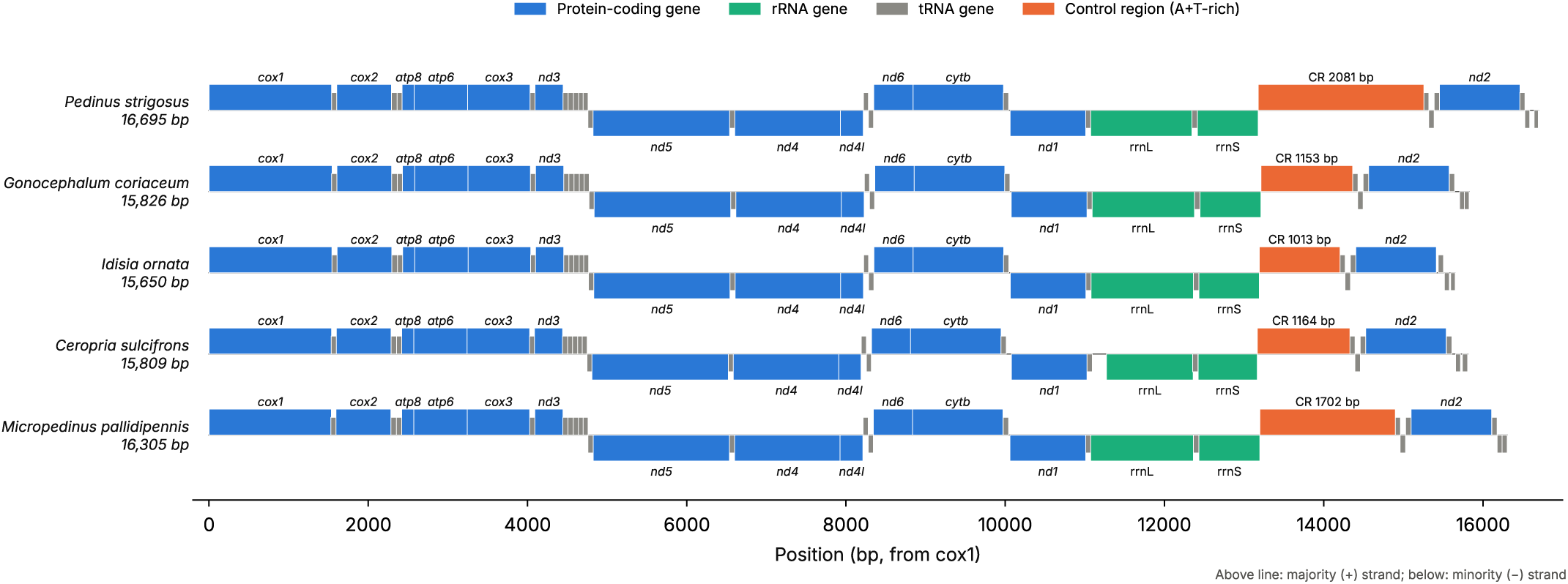
Linear maps of the five new mitogenomes, starting from *cox1*. Genes above the line are on the majority strand and those below it on the minority strand.

**Figure S3.**
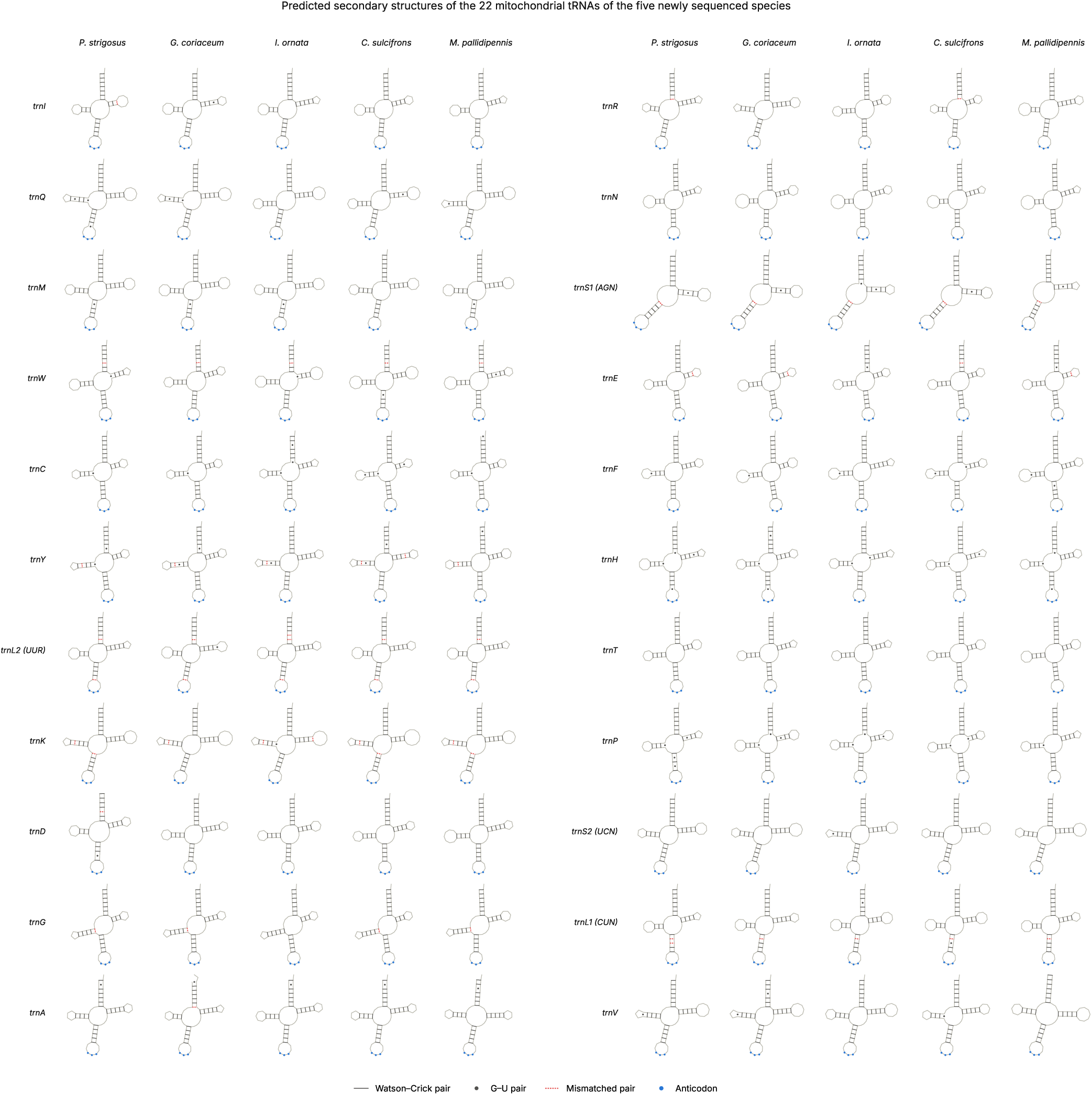
Predicted secondary structures of the 22 mitochondrial tRNAs of the five newly sequenced species. Rows, tRNA genes in the order in which they occur in the genome; columns, species. Grey lines trace the backbone; dark lines mark Watson–Crick pairs, dots G–U pairs and red dashes mismatched pairs; blue dots mark the anticodon. Every tRNA folds into the usual cloverleaf except *trnS1* (AGN), which lacks the DHU arm in all five species.

**Figure S4.**
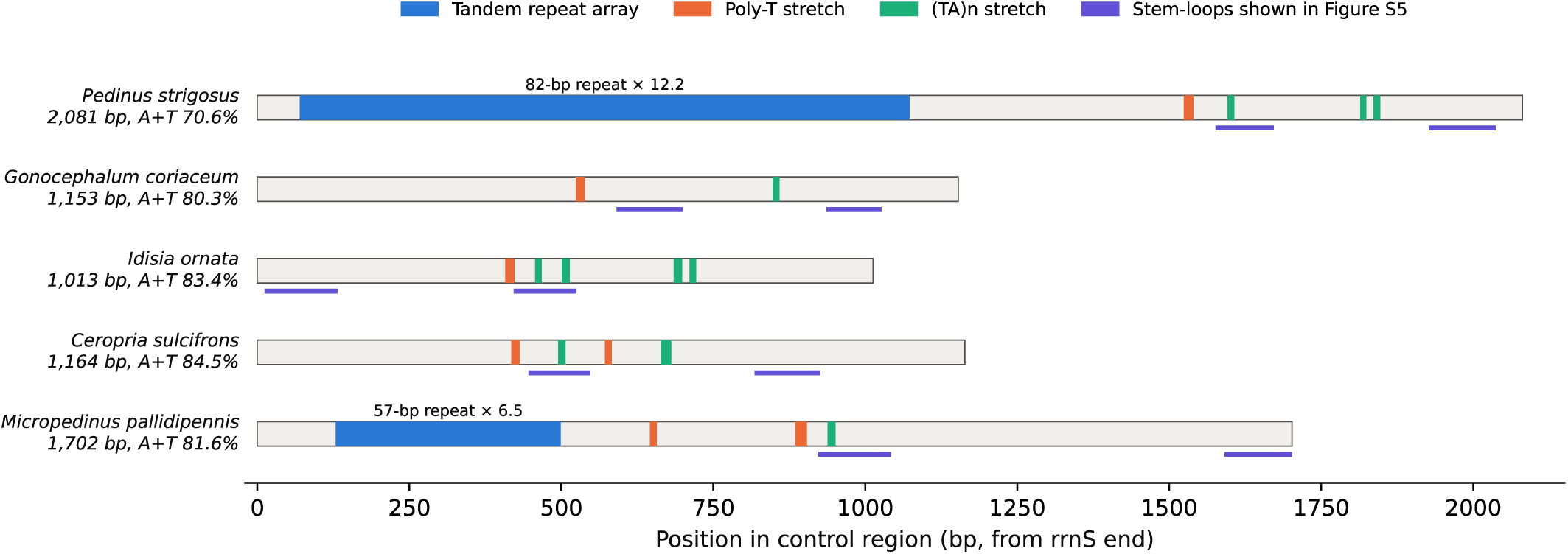
Organisation of the control regions of the five new mitogenomes, showing tandem repeat arrays, poly-T and (TA)n stretches.

**Figure S5.**
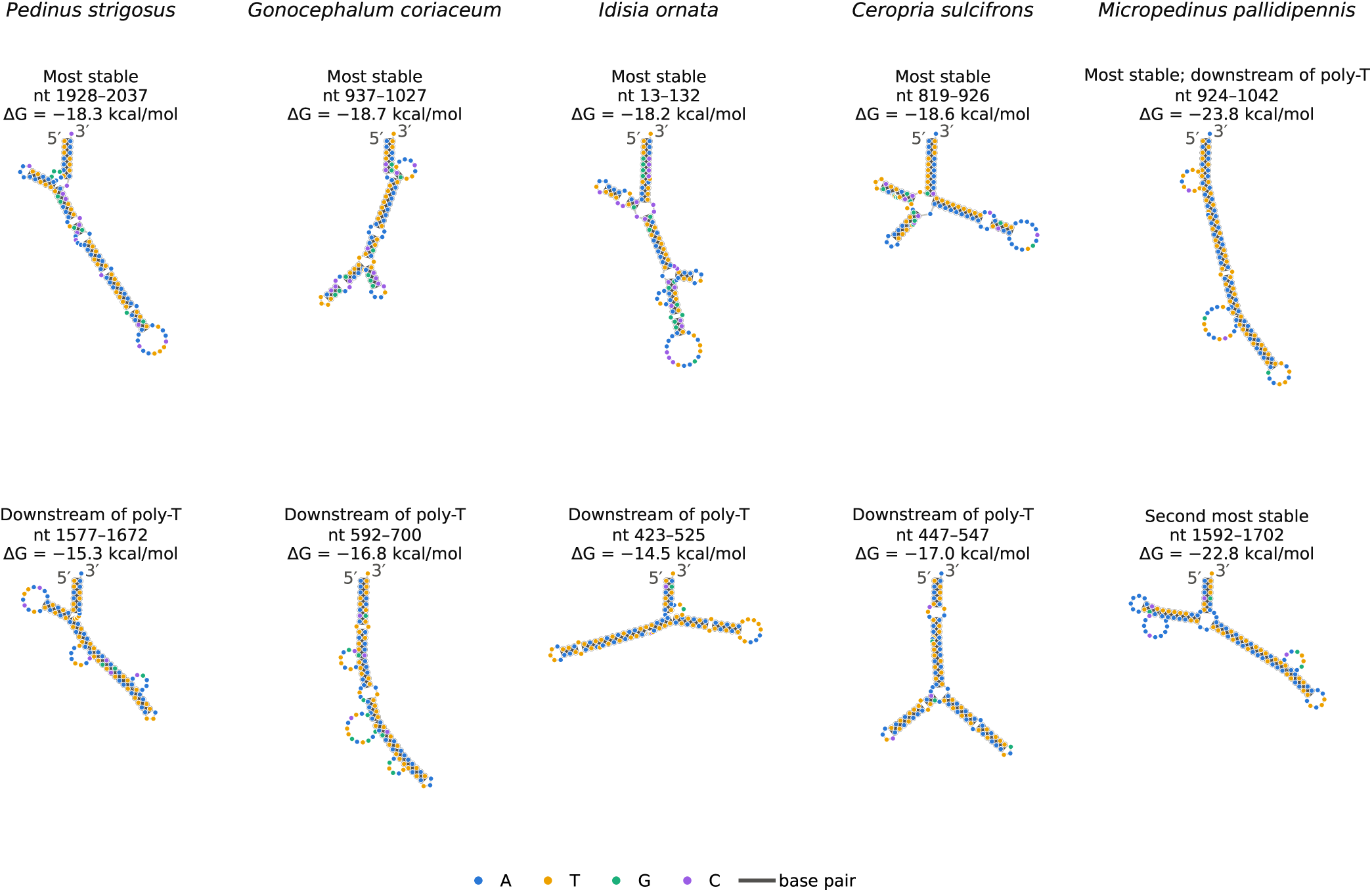
Predicted stem-loop structures in the control regions of the five new mitogenomes: the most stable structure (top) and the structure downstream of the poly-T stretch or the second most stable one (bottom). Nucleotides are coloured by base and grey lines join paired bases; all structures are drawn to the same scale.

**Figure S6.**
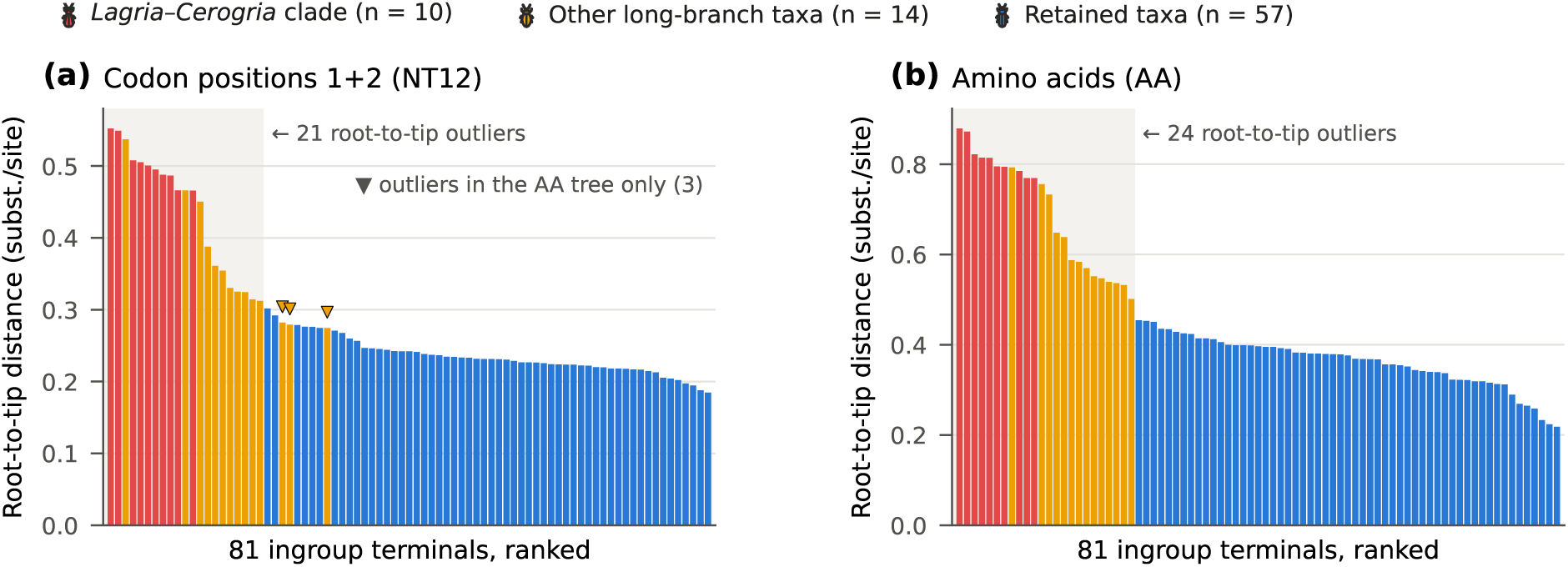
Root-to-tip distances in the maximum likelihood trees of the 81-taxon (+Long) dataset, inferred from (a) first and second codon positions (NT12) and (b) amino acid (AA) sequences, ranked from longest to shortest. Shading marks the root-to-tip outliers (21 in the NT12 tree and 24 in the AA tree), and triangles in (a) mark the three taxa that were outliers only in the AA tree. Red, *Lagria*– *Cerogria* clade; amber, other long-branch taxa; blue, retained taxa.

**Figure S7.**
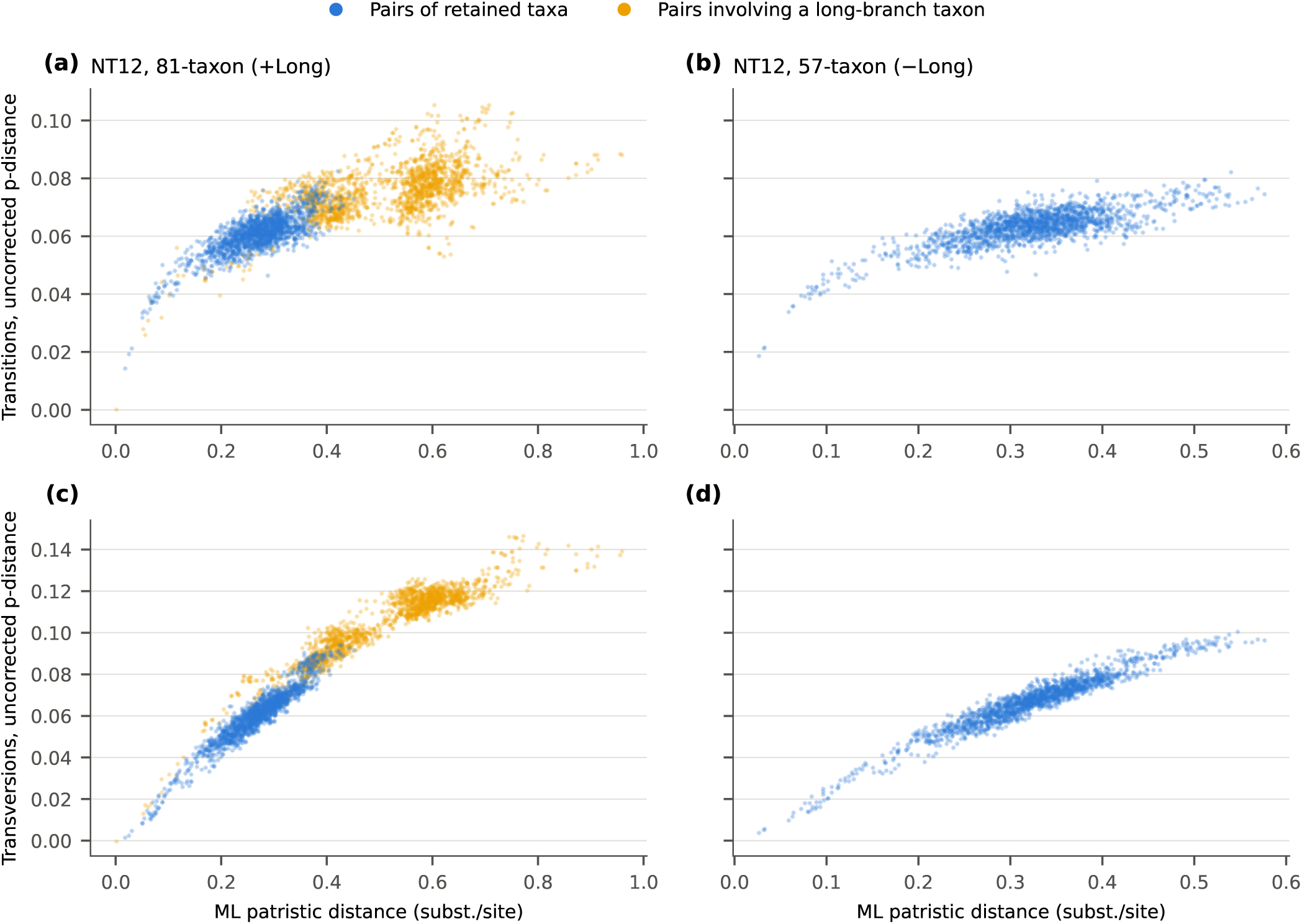
Saturation plots for the NT12 alignments of the (a, c) 81-taxon (+Long) and (b, d) 57-taxon (−Long) datasets: uncorrected (a, b) transition and (c, d) transversion distances plotted against ML patristic distances. Amber points are pairs that include at least one long-branch taxon; blue points are pairs of retained taxa.

**Figure S8.**
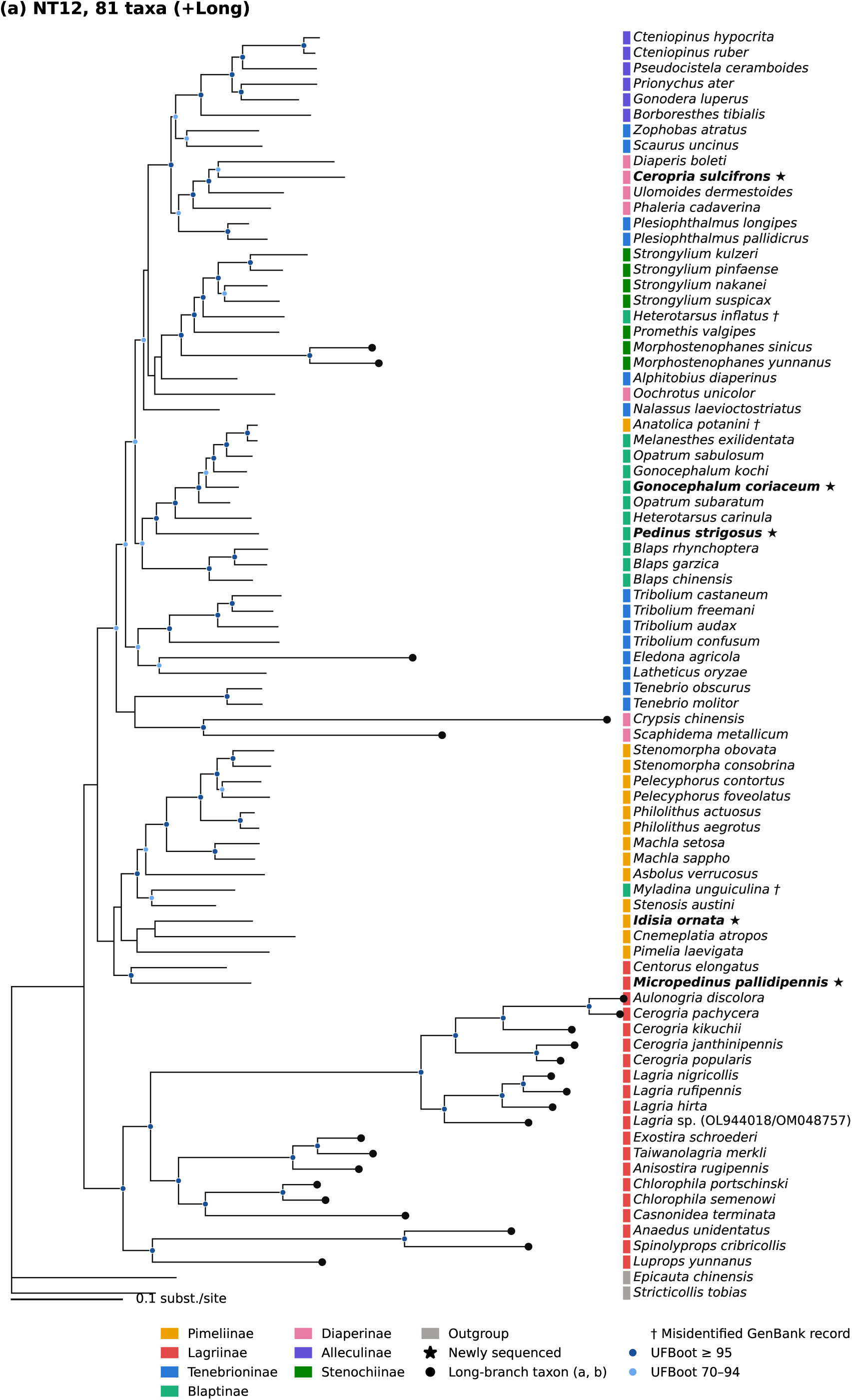
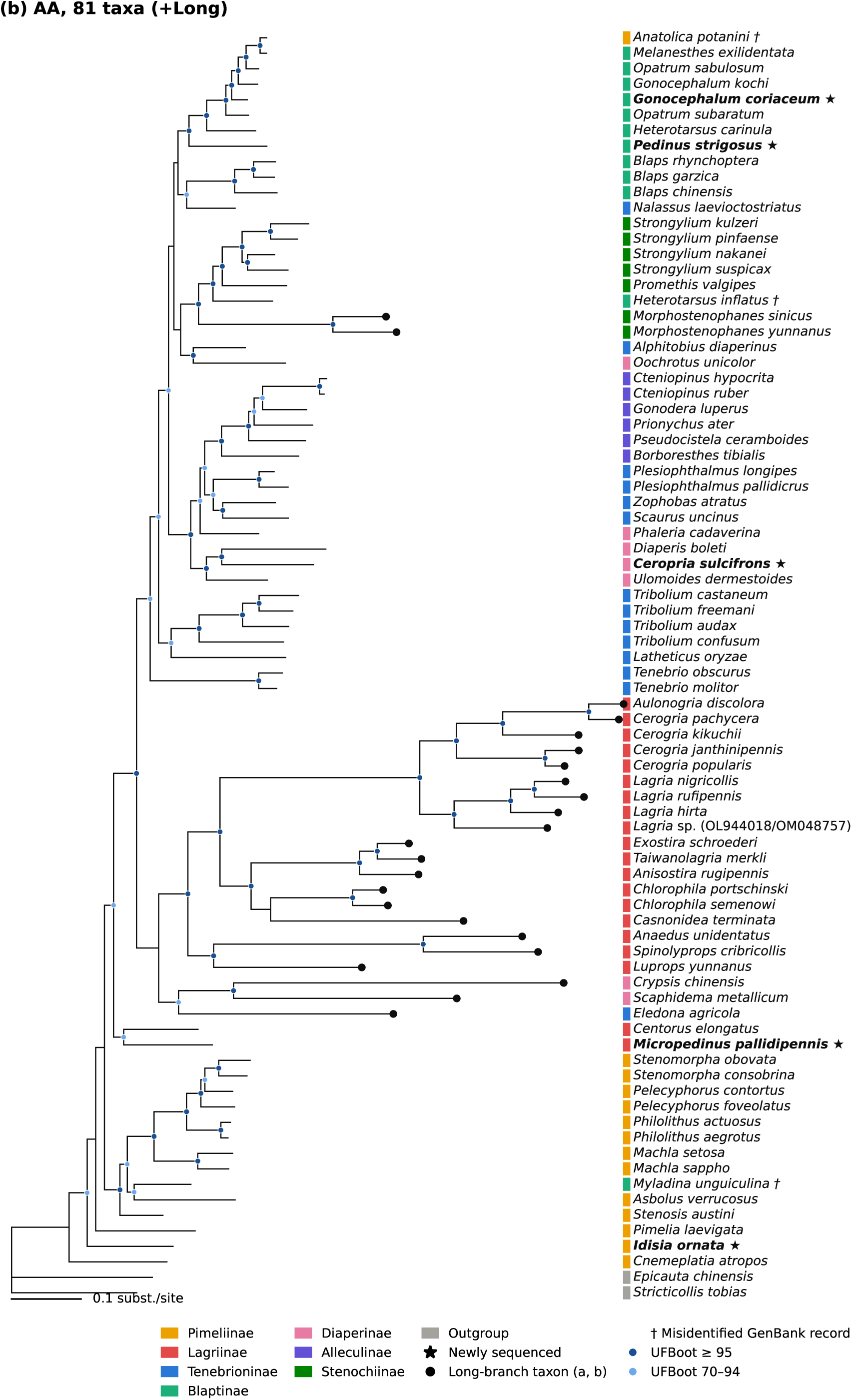
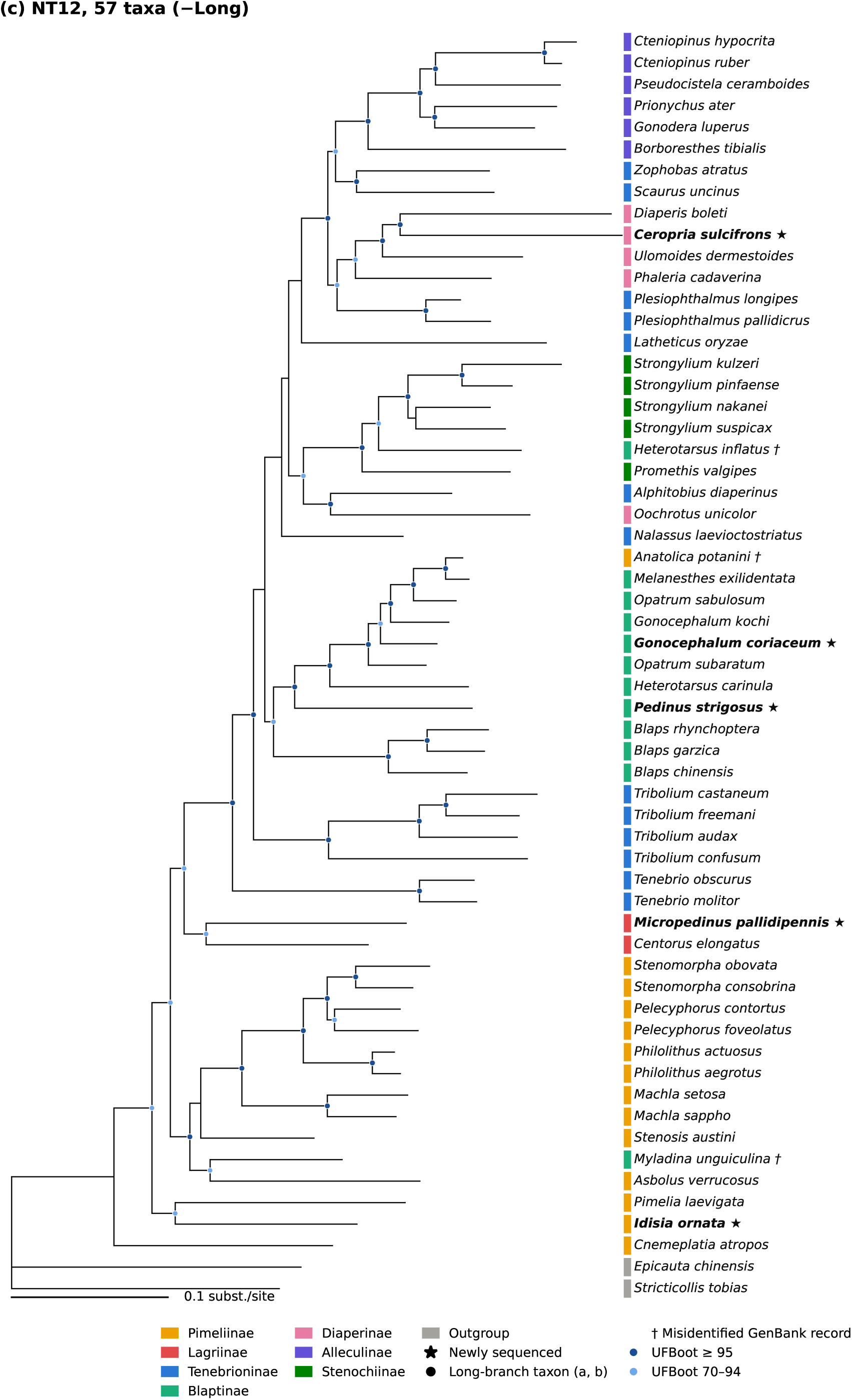
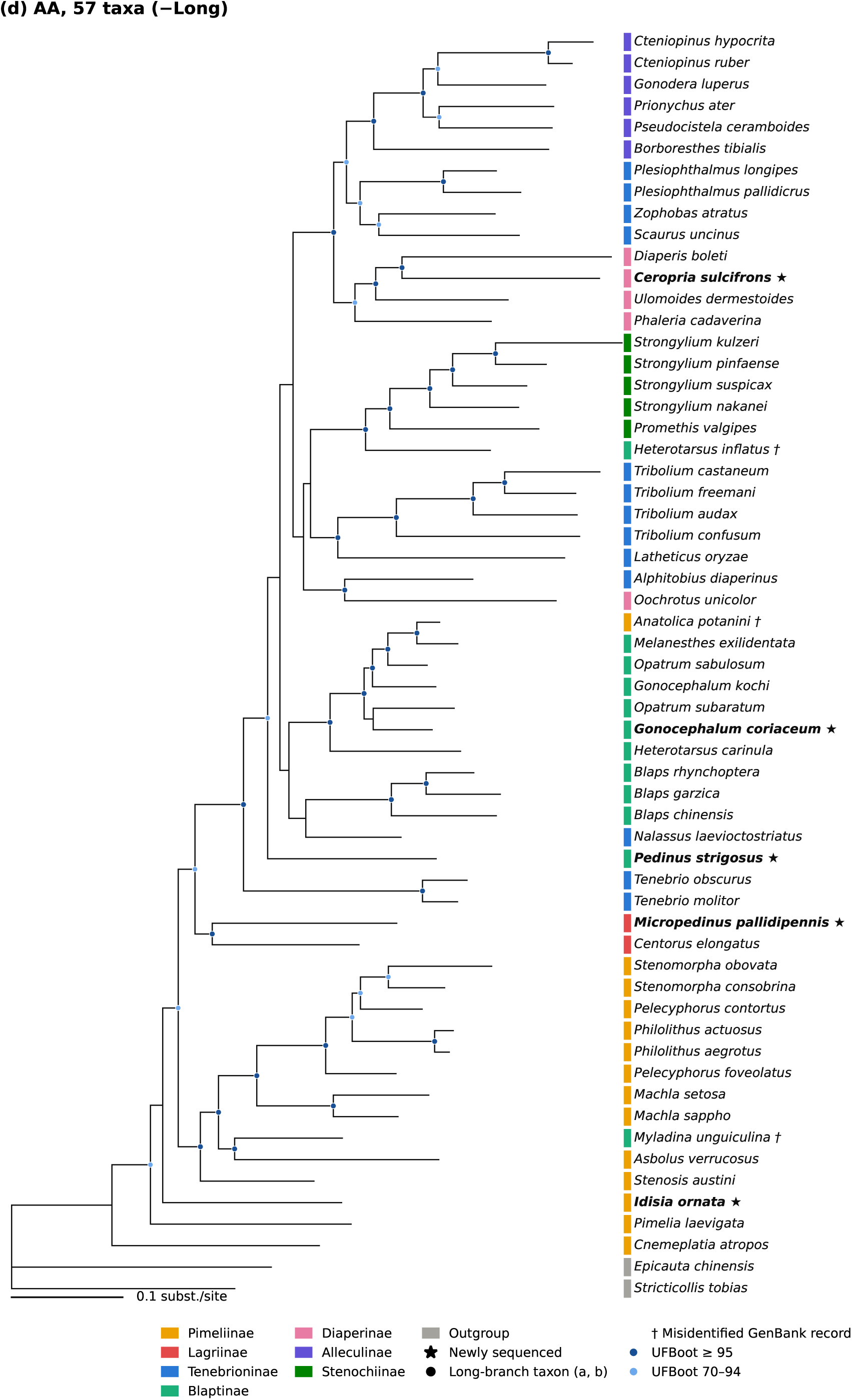
Maximum likelihood trees of the 81-taxon (+Long) and 57-taxon (−Long) datasets, inferred from (a, c) first and second codon positions (NT12) and (b, d) amino acid (AA) sequences of the 13 mitochondrial protein-coding genes: (a) NT12, +Long; (b) AA, +Long; (c) NT12, −Long; (d) AA, −Long. The four trees are supplied on successive pages of a single file so that the terminal labels remain legible. Dots at nodes show ultrafast bootstrap support (dark blue, ≥ 95; light blue, 70–94; no dot, < 70). Coloured bars indicate subfamily as recorded in GenBank; black dots at branch tips in (a) and (b) mark the 24 long-branch taxa, stars and bold type the five newly sequenced species, and daggers the three probably misidentified GenBank records. Scale bars indicate substitutions per site.

**Figure S9.**
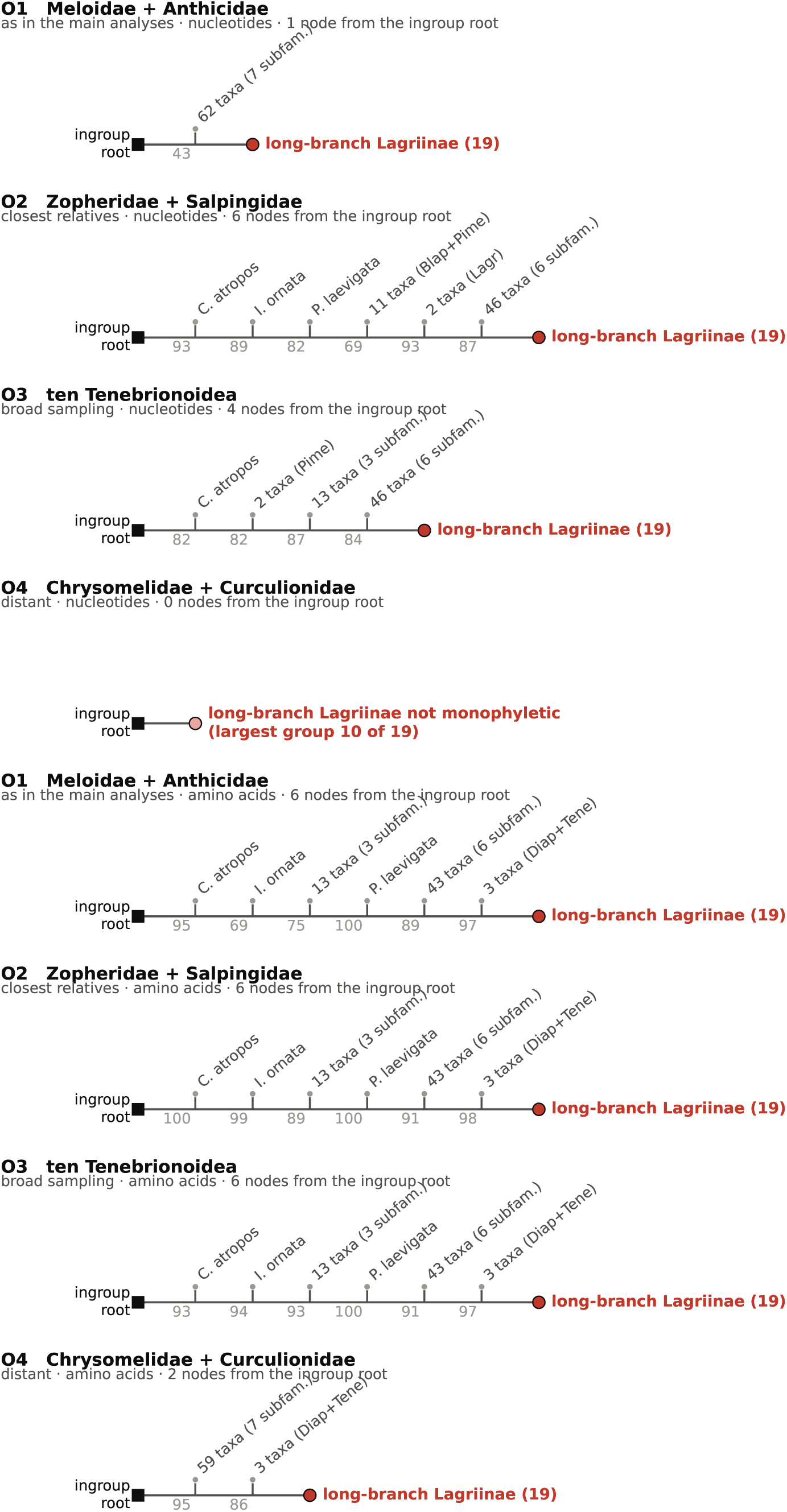
Placement of the long-branch Lagriinae under four outgroup sets. Each panel is one maximum-likelihood analysis of the same 81 ingroup taxa; only the outgroup differs, and the alignment, model and search were identical. The horizontal line is the path from the ingroup root (square) to the long-branch Lagriinae (red circle); each tick marks a lineage that branches off along that path, labelled with its composition and with its ultrafast bootstrap support below. The further right the red circle lies, the deeper within the ingroup the clade sits. The first four panels are first and second codon positions, the last four amino acids. Subfamily abbreviations: Alle, Alleculinae; Blap, Blaptinae; Diap, Diaperinae; Lagr, Lagriinae; Pime, Pimeliinae; Sten, Stenochiinae; Tene, Tenebrioninae.

**Figure S10.**
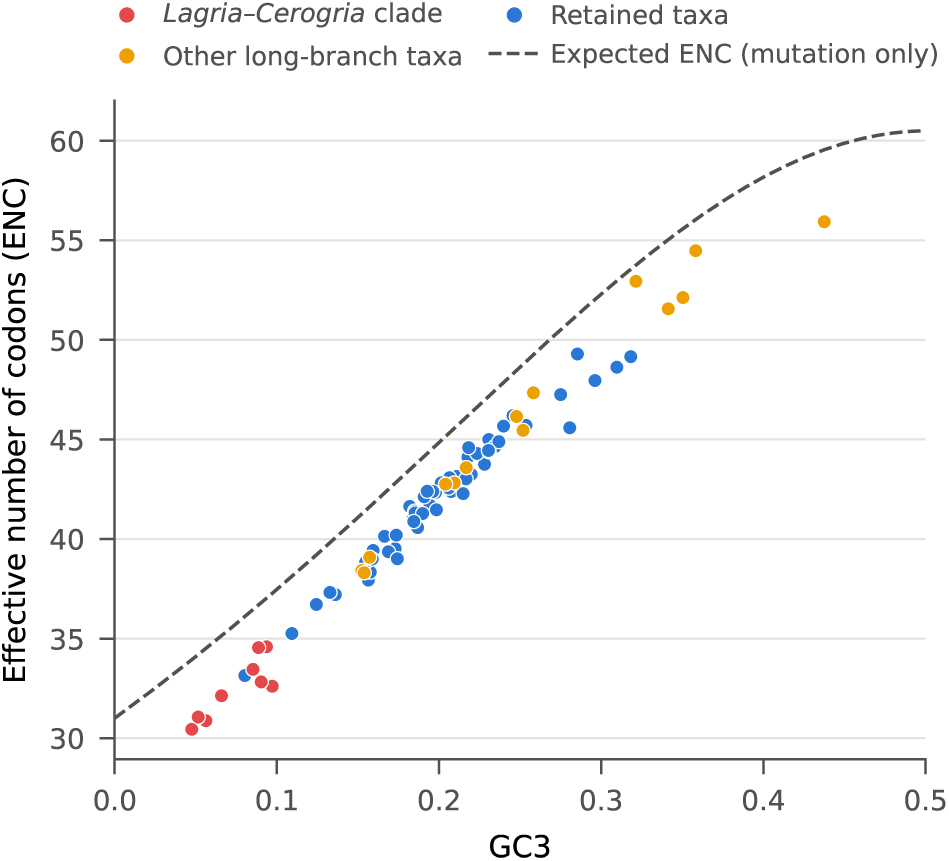
Effective number of codons (ENC) plotted against GC content at third codon positions (GC3) for the 81 ingroup mitogenomes; the dashed curve shows the ENC expected under mutational bias alone. Red, *Lagria*–*Cerogria* clade; amber, other long-branch taxa; blue, retained taxa.

**Figure S11.**
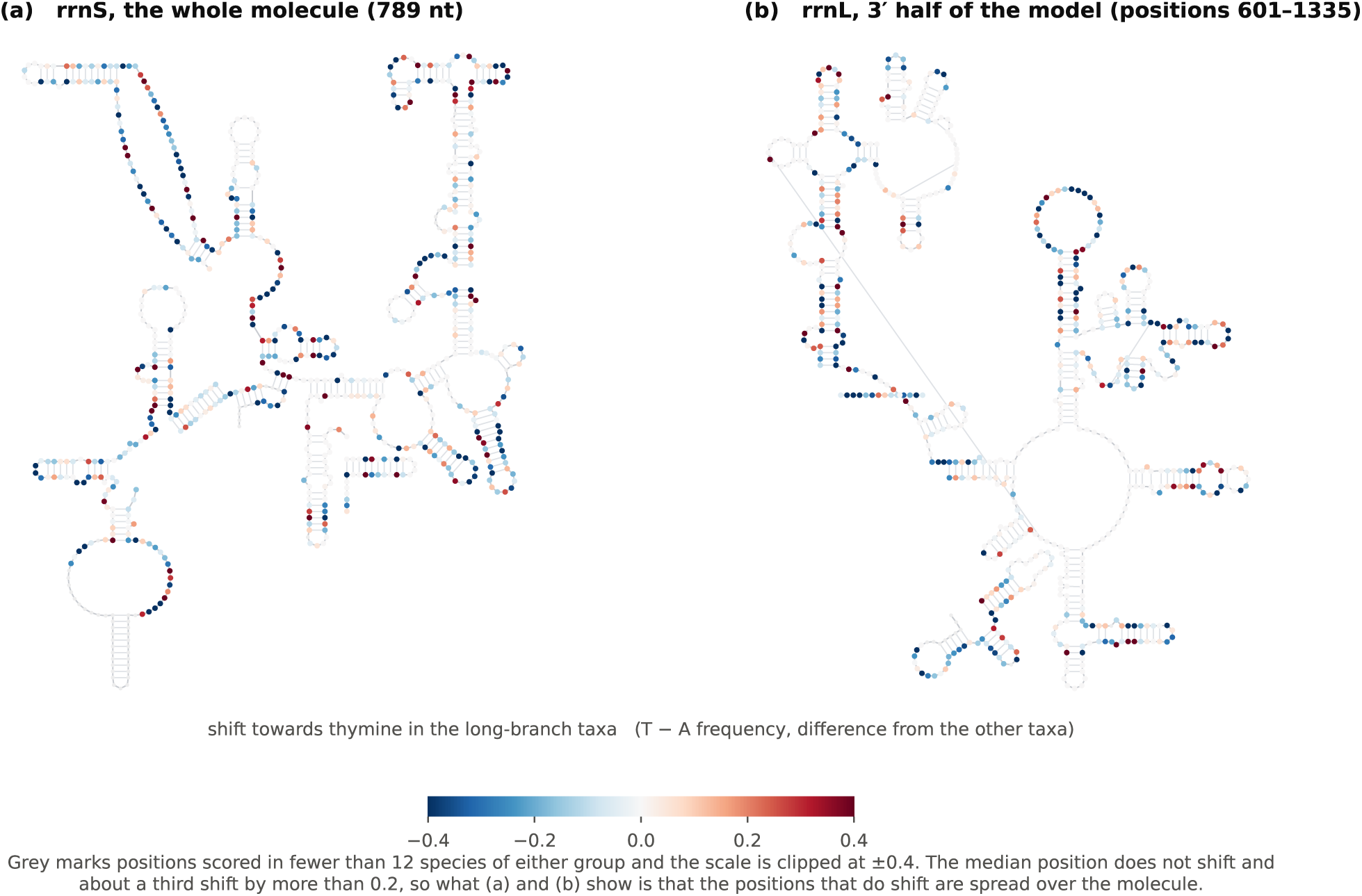
Where the shift falls on the molecule. **(a)** *rrnS*, the whole molecule; **(b)** *rrnL*, the 3′ half of the model (positions 601–1335). The shift in AT-skew at each position of the ribosomal RNA genes, drawn on the comparative secondary structures of *Drosophila yakuba* (*rrnS*) and *D. melanogaster* (*rrnL*) from the Comparative RNA Web site (Cannone et al., 2002). Each point is one nucleotide, coloured by the change in the frequency of thymine minus that of adenine; thin lines join consecutive positions and the pairs of the reference structure. Grey marks positions scored in fewer than 12 species of either group and the scale is clipped at ±0.4. The median position does not shift and about a third shift by more than 0.2, so what (a) and (b) show is that the positions that do shift are spread over the molecule rather than confined to one region. The 5′ half of the *rrnL* model is omitted because its published layout does not render cleanly from the coordinate file.

**Figure S12.**
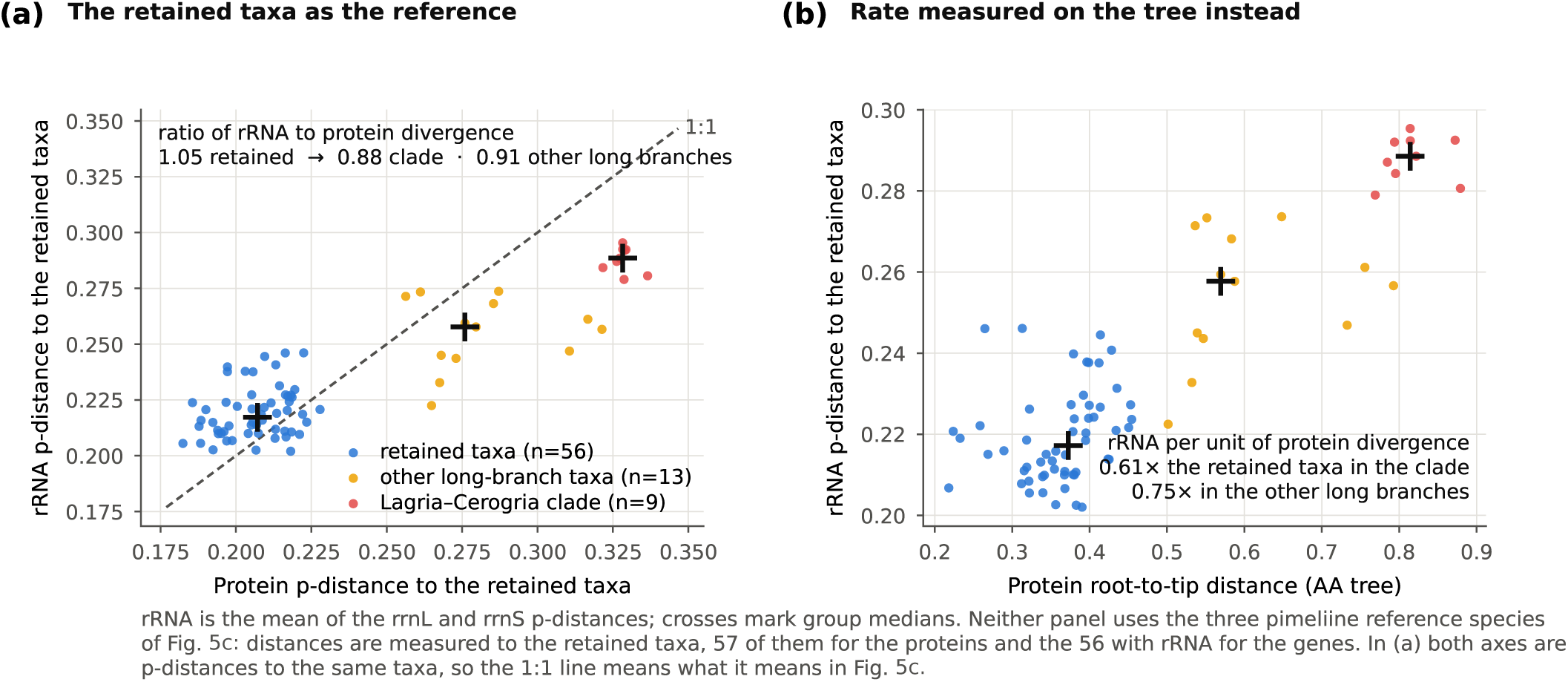
The rate contrast without the three reference species. (**a**) Uncorrected p-distance of the ribosomal RNA genes (the mean of *rrnL* and *rrnS*) to the retained taxa, plotted against the same distance for the amino acid sequences. Both axes are measured to the retained taxa — 57 of them for the proteins and the 56 with ribosomal sequence for the genes — rather than to the three pimeliine species of Fig. 5c, and the dashed line is 1:1. The ratio of ribosomal to protein divergence is 1.05 in the retained taxa, 0.88 in the *Lagria*–*Cerogria* clade and 0.91 in the other long-branch taxa (*P* = 1.8 × 10⁻⁶ and 3.2 × 10⁻⁶), close to the values Fig. 5c gives from three reference species (1.05, 0.88 and 0.92). (**b**) The same ribosomal distances plotted against root-to-tip distance on the 81-taxon amino acid tree, so that rate is measured on the tree rather than between taxa: ribosomal divergence per unit of protein divergence is 0.61 of the retained value in the clade and 0.75 in the other long-branch taxa (*P* = 1.8 × 10⁻⁶ and 4.5 × 10⁻⁸). Crosses mark group medians and *P* values are two-sided Mann–Whitney tests.

**Figure S13.**
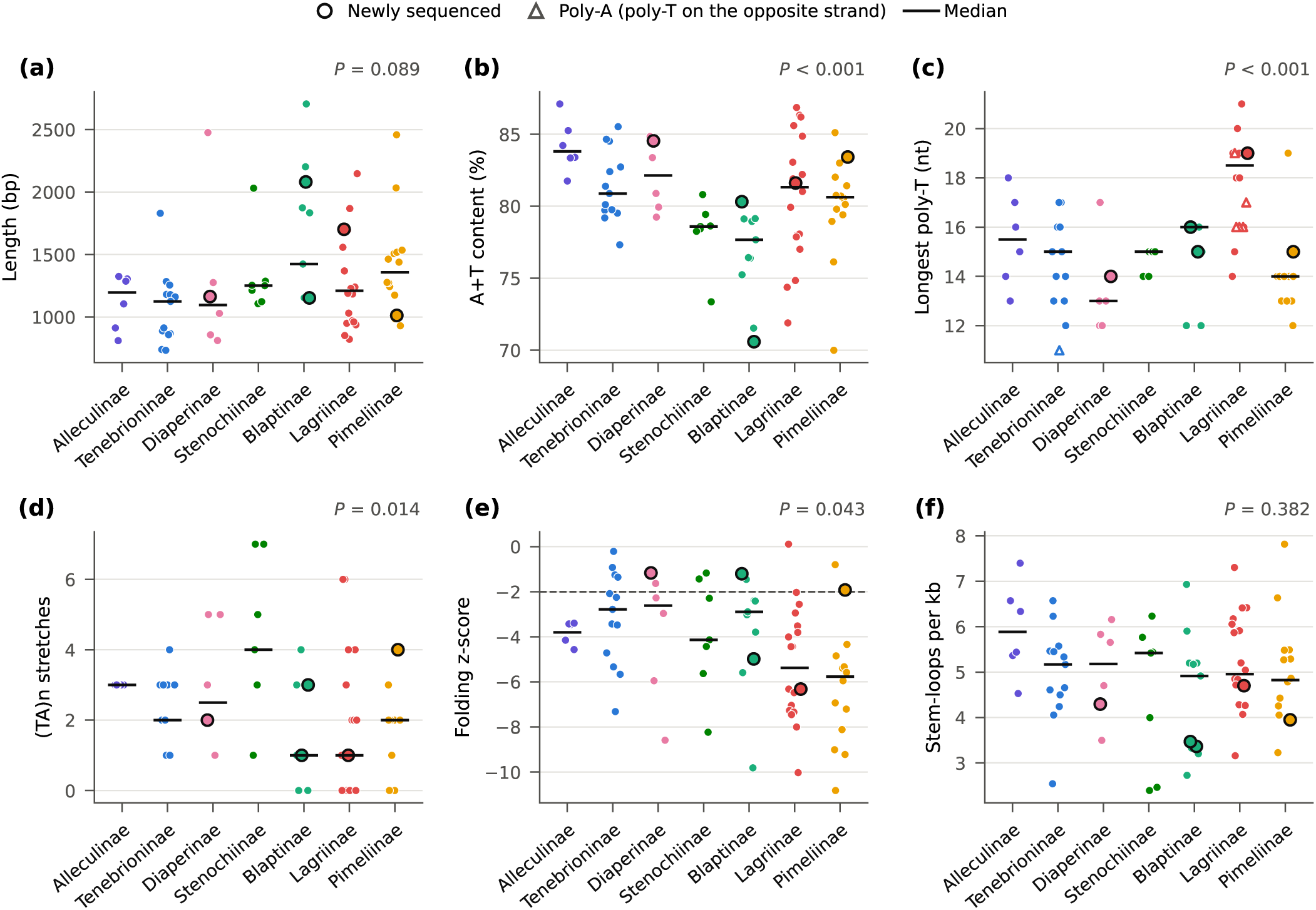
Control-region features of 75 tenebrionid species by subfamily: (a) length, (b) A+T content, (c) longest poly-T stretch, (d) number of (TA)n stretches, (e) folding *z*-score relative to shuffled sequences (dashed line, *z* = −2) and (f) density of stable stem-loops (ΔG ≤ −10 kcal/mol). In (c), open triangles mark species in which the poly-T lies on the minority strand (scored from a poly-A stretch on the majority strand). Points are coloured by subfamily as in Fig. 1d; black outlines, newly sequenced species; horizontal bars, medians. *P* values are from Kruskal–Wallis tests.

**Figure S14.**
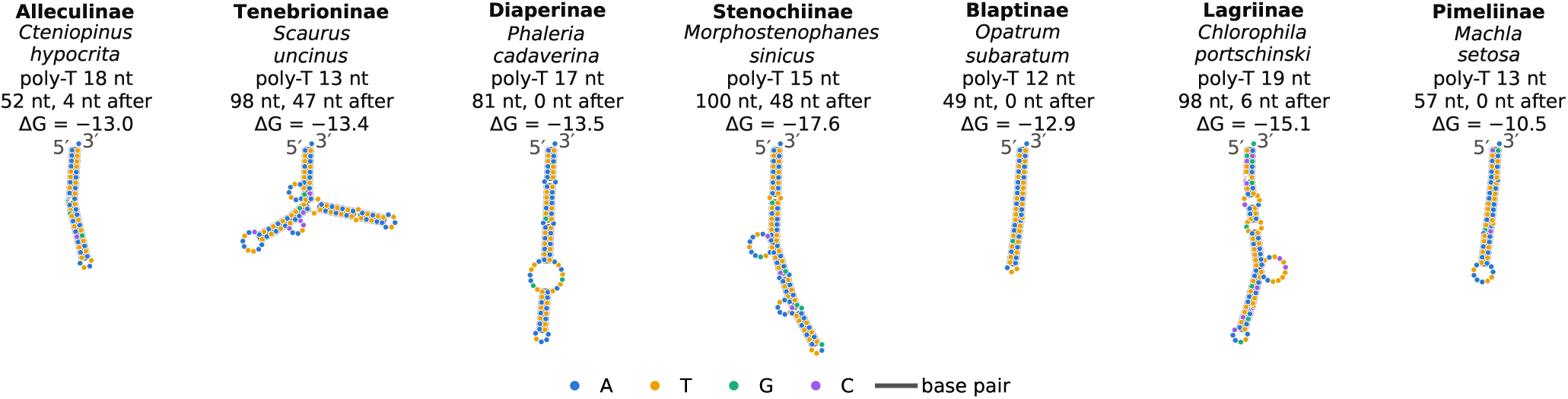
Stem-loop structures predicted downstream of the poly-T stretch in a representative species of each subfamily (the species with the folding *z*-score closest to the subfamily median), with the length of the poly-T, the length of the stem-loop, its distance from the poly-T and ΔG (kcal/mol). Nucleotides are coloured by base and grey lines join paired bases; all structures are drawn to the same scale.

**Figure S15.**
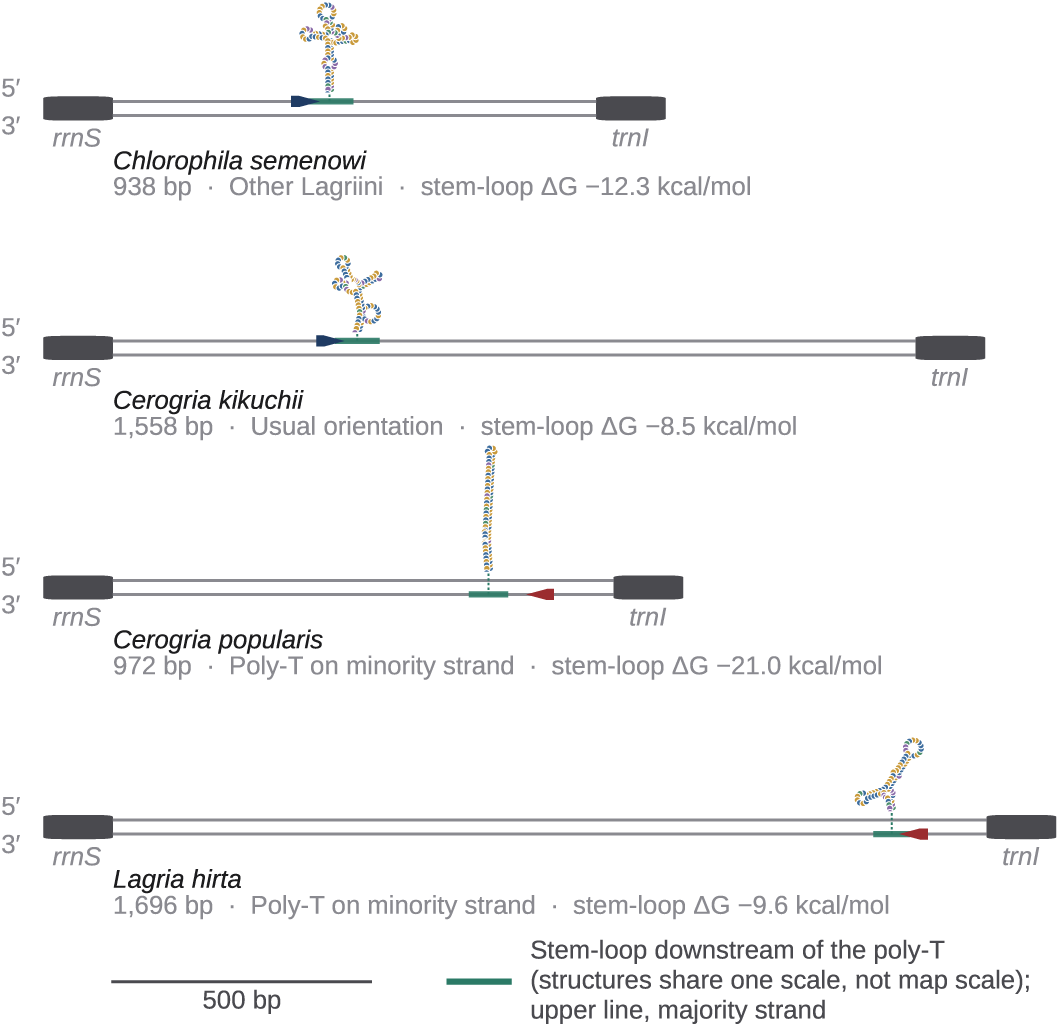
The control region and the stem-loop downstream of the poly-T element in Lagriini. Control-region maps of four species drawn to scale between *rrnS* and *trnI*, showing the poly-T on its strand, the position of the stem-loop predicted downstream of it (green bar) and, above each map, the predicted structure of that stem-loop (all four drawn to one scale, not to map scale).

**Figure S16.**
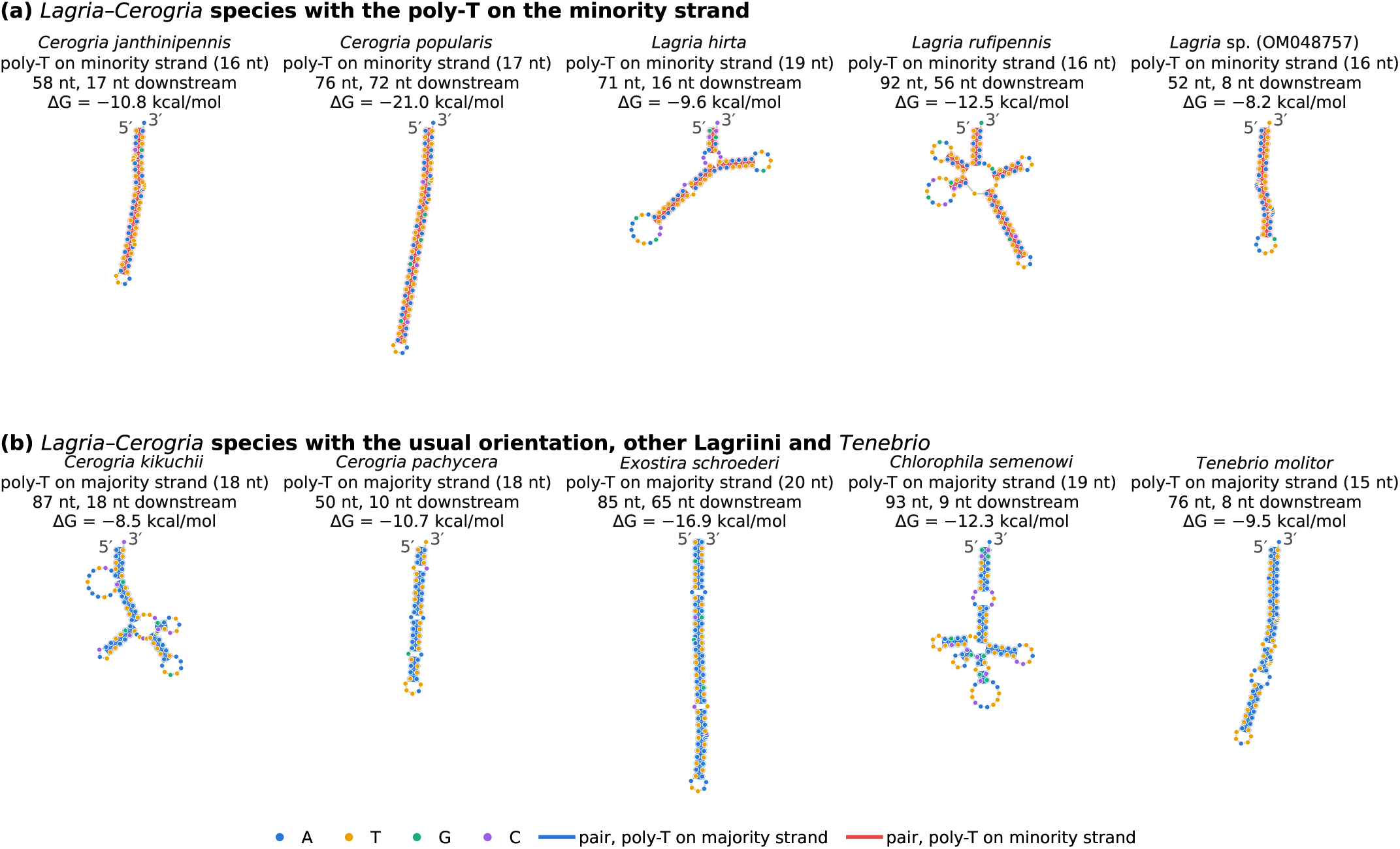
Predicted secondary structures downstream of the poly-T stretch, read on the strand that carries it. (a) Five *Lagria*–*Cerogria* species in which the poly-T lies on the minority strand (sequences reverse-complemented). (b) *Cerogria kikuchii* and *C. pachycera*, two other Lagriini and *Tenebrio molitor*, in which the poly-T lies on the majority strand. The most stable stem-loop within 150 nt downstream of the poly-T is shown (RNALfold, DNA parameters, 25 °C). Nucleotides are coloured by base, and lines join paired bases (blue, poly-T on the majority strand; red, on the minority strand); all structures are drawn to the same scale.

**Table S1.**
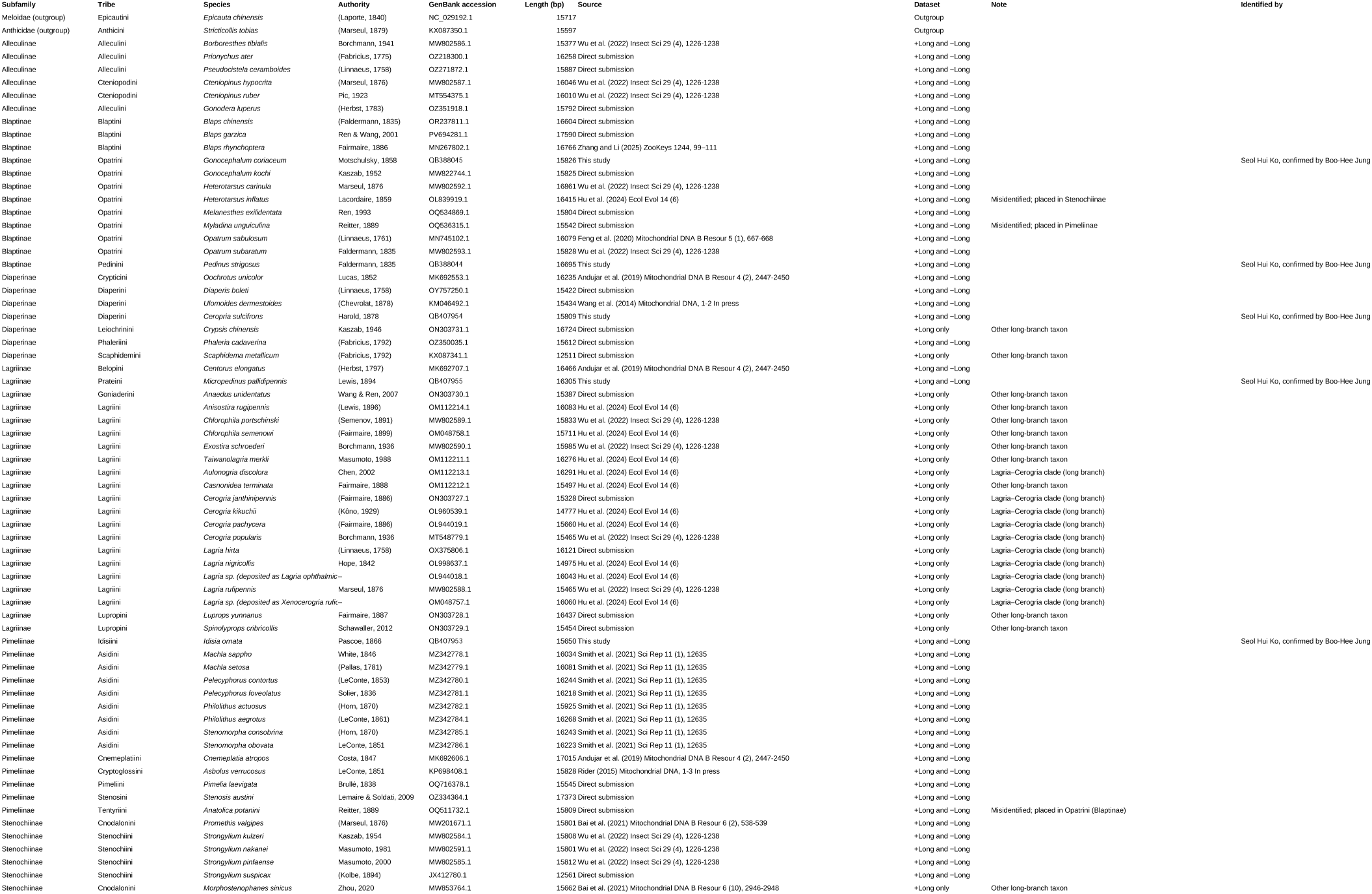
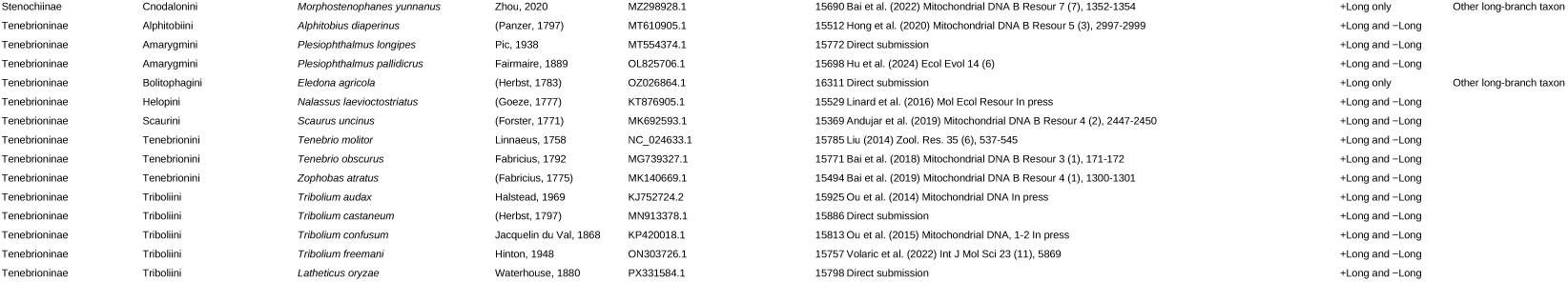
Taxa analysed, with authorities, subfamily and tribe, GenBank accession numbers and, for the new sequences, the voucher depository and the person who identified them.

| **Subfamily** | **Tribe** | **Species** | **Authority** | **GenBank accession** | **Length (bp)** | **Source** | **Dataset** | **Note** | **Identified by** |
|---|---|---|---|---|---|---|---|---|---|
| Meloidae (outgroup) | Epicautini | *Epicauta chinensis* | (Laporte, 1840) | NC_029192.1 | 15717 |  | Outgroup |  |  |
| Anthicidae (outgroup) | Anthicini | *Stricticollis tobias* | (Marseul, 1879) | KX087350.1 | 15597 |  | Outgroup |  |  |
| Alleculinae | Alleculini | *Borboresthes tibialis* | Borchmann, 1941 | MW802586.1 | 15377 | Wu et al. (2022) Insect Sci 29 (4), 1226-1238 | +Long and −Long |  |  |
| Alleculinae | Alleculini | *Prionychus ater* | (Fabricius, 1775) | OZ218300.1 | 16258 | Direct submission | +Long and −Long |  |  |
| Alleculinae | Alleculini | *Pseudocistela ceramboides* | (Linnaeus, 1758) | OZ271872.1 | 15887 | Direct submission | +Long and −Long |  |  |
| Alleculinae | Cteniopodini | *Cteniopinus hypocrita* | (Marseul, 1876) | MW802587.1 | 16046 | Wu et al. (2022) Insect Sci 29 (4), 1226-1238 | +Long and −Long |  |  |
| Alleculinae | Cteniopodini | *Cteniopinus ruber* | Pic, 1923 | MT554375.1 | 16010 | Wu et al. (2022) Insect Sci 29 (4), 1226-1238 | +Long and −Long |  |  |
| Alleculinae | Alleculini | *Gonodera luperus* | (Herbst, 1783) | OZ351918.1 | 15792 | Direct submission | +Long and −Long |  |  |
| Blaptinae | Blaptini | *Blaps chinensis* | (Faldermann, 1835) | OR237811.1 | 16604 | Direct submission | +Long and −Long |  |  |
| Blaptinae | Blaptini | *Blaps garzica* | Ren & Wang, 2001 | PV694281.1 | 17590 | Direct submission | +Long and −Long |  |  |
| Blaptinae | Blaptini | *Blaps rhynchoptera* | Fairmaire, 1886 | MN267802.1 | 16766 | Zhang and Li (2025) ZooKeys 1244, 99–111 | +Long and −Long |  |  |
| Blaptinae | Opatrini | *Gonocephalum coriaceum* | Motschulsky, 1858 | QB388045 | 15826 | This study | +Long and −Long |  | Seol Hui Ko, confirmed by Boo-Hee Jung |
| Blaptinae | Opatrini | *Gonocephalum kochi* | Kaszab, 1952 | MW822744.1 | 15825 | Direct submission | +Long and −Long |  |  |
| Blaptinae | Opatrini | *Heterotarsus carinula* | Marseul, 1876 | MW802592.1 | 16861 | Wu et al. (2022) Insect Sci 29 (4), 1226-1238 | +Long and −Long |  |  |
| Blaptinae | Opatrini | *Heterotarsus inflatus* | Lacordaire, 1859 | OL839919.1 | 16415 | Hu et al. (2024) Ecol Evol 14 (6) | +Long and −Long | Misidentified; placed in Stenochiinae |  |
| Blaptinae | Opatrini | *Melanesthes exilidentata* | Ren, 1993 | OQ534869.1 | 15804 | Direct submission | +Long and −Long |  |  |
| Blaptinae | Opatrini | *Myladina unguiculina* | Reitter, 1889 | OQ536315.1 | 15542 | Direct submission | +Long and −Long | Misidentified; placed in Pimeliinae |  |
| Blaptinae | Opatrini | *Opatrum sabulosum* | (Linnaeus, 1761) | MN745102.1 | 16079 | Feng et al. (2020) Mitochondrial DNA B Resour 5 (1), 667-668 | +Long and −Long |  |  |
| Blaptinae | Opatrini | *Opatrum subaratum* | Faldermann, 1835 | MW802593.1 | 15828 | Wu et al. (2022) Insect Sci 29 (4), 1226-1238 | +Long and −Long |  |  |
| Blaptinae | Pedinini | *Pedinus strigosus* | Faldermann, 1835 | QB388044 | 16695 | This study | +Long and −Long |  | Seol Hui Ko, confirmed by Boo-Hee Jung |
| Diaperinae | Crypticini | *Oochrotus unicolor* | Lucas, 1852 | MK692553.1 | 16235 | Andujar et al. (2019) Mitochondrial DNA B Resour 4 (2), 2447-2450 | +Long and −Long |  |  |
| Diaperinae | Diaperini | *Diaperis boleti* | (Linnaeus, 1758) | OY757250.1 | 15422 | Direct submission | +Long and −Long |  |  |
| Diaperinae | Diaperini | *Ulomoides dermestoides* | (Chevrolat, 1878) | KM046492.1 | 15434 | Wang et al. (2014) Mitochondrial DNA, 1-2 In press | +Long and −Long |  |  |
| Diaperinae | Diaperini | *Ceropria sulcifrons* | Harold, 1878 | QB407954 | 15809 | This study | +Long and −Long |  | Seol Hui Ko, confirmed by Boo-Hee Jung |
| Diaperinae | Leiochrinini | *Crypsis chinensis* | Kaszab, 1946 | ON303731.1 | 16724 | Direct submission | +Long only | Other long-branch taxon |  |
| Diaperinae | Phaleriini | *Phaleria cadaverina* | (Fabricius, 1792) | OZ350035.1 | 15612 | Direct submission | +Long and −Long |  |  |
| Diaperinae | Scaphidemini | *Scaphidema metallicum* | (Fabricius, 1792) | KX087341.1 | 12511 | Direct submission | +Long only | Other long-branch taxon |  |
| Lagriinae | Belopini | *Centorus elongatus* | (Herbst, 1797) | MK692707.1 | 16466 | Andujar et al. (2019) Mitochondrial DNA B Resour 4 (2), 2447-2450 | +Long and −Long |  |  |
| Lagriinae | Prateini | *Micropedinus pallidipennis* | Lewis, 1894 | QB407955 | 16305 | This study | +Long and −Long |  | Seol Hui Ko, confirmed by Boo-Hee Jung |
| Lagriinae | Goniaderini | *Anaedus unidentatus* | Wang & Ren, 2007 | ON303730.1 | 15387 | Direct submission | +Long only | Other long-branch taxon |  |
| Lagriinae | Lagriini | *Anisostira rugipennis* | (Lewis, 1896) | OM112214.1 | 16083 | Hu et al. (2024) Ecol Evol 14 (6) | +Long only | Other long-branch taxon |  |
| Lagriinae | Lagriini | *Chlorophila portschinski* | (Semenov, 1891) | MW802589.1 | 15833 | Wu et al. (2022) Insect Sci 29 (4), 1226-1238 | +Long only | Other long-branch taxon |  |
| Lagriinae | Lagriini | *Chlorophila semenowi* | (Fairmaire, 1899) | OM048758.1 | 15711 | Hu et al. (2024) Ecol Evol 14 (6) | +Long only | Other long-branch taxon |  |
| Lagriinae | Lagriini | *Exostira schroederi* | Borchmann, 1936 | MW802590.1 | 15985 | Wu et al. (2022) Insect Sci 29 (4), 1226-1238 | +Long only | Other long-branch taxon |  |
| Lagriinae | Lagriini | *Taiwanolagria merkli* | Masumoto, 1988 | OM112211.1 | 16276 | Hu et al. (2024) Ecol Evol 14 (6) | +Long only | Other long-branch taxon |  |
| Lagriinae | Lagriini | *Aulonogria discolora* | Chen, 2002 | OM112213.1 | 16291 | Hu et al. (2024) Ecol Evol 14 (6) | +Long only | Lagria–Cerogria clade (long branch) |  |
| Lagriinae | Lagriini | *Casnonidea terminata* | Fairmaire, 1888 | OM112212.1 | 15497 | Hu et al. (2024) Ecol Evol 14 (6) | +Long only | Other long-branch taxon |  |
| Lagriinae | Lagriini | *Cerogria janthinipennis* | (Fairmaire, 1886) | ON303727.1 | 15328 | Direct submission | +Long only | Lagria–Cerogria clade (long branch) |  |
| Lagriinae | Lagriini | *Cerogria kikuchii* | (Kôno, 1929) | OL960539.1 | 14777 | Hu et al. (2024) Ecol Evol 14 (6) | +Long only | Lagria–Cerogria clade (long branch) |  |
| Lagriinae | Lagriini | *Cerogria pachycera* | (Fairmaire, 1886) | OL944019.1 | 15660 | Hu et al. (2024) Ecol Evol 14 (6) | +Long only | Lagria–Cerogria clade (long branch) |  |
| Lagriinae | Lagriini | *Cerogria popularis* | Borchmann, 1936 | MT548779.1 | 15465 | Wu et al. (2022) Insect Sci 29 (4), 1226-1238 | +Long only | Lagria–Cerogria clade (long branch) |  |
| Lagriinae | Lagriini | *Lagria hirta* | (Linnaeus, 1758) | OX375806.1 | 16121 | Direct submission | +Long only | Lagria–Cerogria clade (long branch) |  |
| Lagriinae | Lagriini | *Lagria nigricollis* | Hope, 1842 | OL998637.1 | 14975 | Hu et al. (2024) Ecol Evol 14 (6) | +Long only | Lagria–Cerogria clade (long branch) |  |
| Lagriinae | Lagriini | *Lagria sp. (deposited as Lagria ophthalmic*[illegible] | – | OL944018.1 | 16043 | Hu et al. (2024) Ecol Evol 14 (6) | +Long only | Lagria–Cerogria clade (long branch) |  |
| Lagriinae | Lagriini | *Lagria rufipennis* | Marseul, 1876 | MW802588.1 | 15465 | Wu et al. (2022) Insect Sci 29 (4), 1226-1238 | +Long only | Lagria–Cerogria clade (long branch) |  |
| Lagriinae | Lagriini | *Lagria sp. (deposited as Xenocerogria rufi*[illegible] | – | OM048757.1 | 16060 | Hu et al. (2024) Ecol Evol 14 (6) | +Long only | Lagria–Cerogria clade (long branch) |  |
| Lagriinae | Lupropini | *Luprops yunnanus* | Fairmaire, 1887 | ON303728.1 | 16437 | Direct submission | +Long only | Other long-branch taxon |  |
| Lagriinae | Lupropini | *Spinolyprops cribricollis* | Schawaller, 2012 | ON303729.1 | 15454 | Direct submission | +Long only | Other long-branch taxon |  |
| Pimeliinae | Idisiini | *Idisia ornata* | Pascoe, 1866 | QB407953 | 15650 | This study | +Long and −Long |  | Seol Hui Ko, confirmed by Boo-Hee Jung |
| Pimeliinae | Asidini | *Machla sappho* | White, 1846 | MZ342778.1 | 16034 | Smith et al. (2021) Sci Rep 11 (1), 12635 | +Long and −Long |  |  |
| Pimeliinae | Asidini | *Machla setosa* | (Pallas, 1781) | MZ342779.1 | 16081 | Smith et al. (2021) Sci Rep 11 (1), 12635 | +Long and −Long |  |  |
| Pimeliinae | Asidini | *Pelecyphorus contortus* | (LeConte, 1853) | MZ342780.1 | 16244 | Smith et al. (2021) Sci Rep 11 (1), 12635 | +Long and −Long |  |  |
| Pimeliinae | Asidini | *Pelecyphorus foveolatus* | Solier, 1836 | MZ342781.1 | 16218 | Smith et al. (2021) Sci Rep 11 (1), 12635 | +Long and −Long |  |  |
| Pimeliinae | Asidini | *Philolithus actuosus* | (Horn, 1870) | MZ342782.1 | 15925 | Smith et al. (2021) Sci Rep 11 (1), 12635 | +Long and −Long |  |  |
| Pimeliinae | Asidini | *Philolithus aegrotus* | (LeConte, 1861) | MZ342784.1 | 16268 | Smith et al. (2021) Sci Rep 11 (1), 12635 | +Long and −Long |  |  |
| Pimeliinae | Asidini | *Stenomorpha consobrina* | (Horn, 1870) | MZ342785.1 | 16243 | Smith et al. (2021) Sci Rep 11 (1), 12635 | +Long and −Long |  |  |
| Pimeliinae | Asidini | *Stenomorpha obovata* | LeConte, 1851 | MZ342786.1 | 16223 | Smith et al. (2021) Sci Rep 11 (1), 12635 | +Long and −Long |  |  |
| Pimeliinae | Cnemeplatiini | *Cnemeplatia atropos* | Costa, 1847 | MK692606.1 | 17015 | Andujar et al. (2019) Mitochondrial DNA B Resour 4 (2), 2447-2450 | +Long and −Long |  |  |
| Pimeliinae | Cryptoglossini | *Asbolus verrucosus* | LeConte, 1851 | KP698408.1 | 15828 | Rider (2015) Mitochondrial DNA, 1-3 In press | +Long and −Long |  |  |
| Pimeliinae | Pimeliini | *Pimelia laevigata* | Brullé, 1838 | OQ716378.1 | 15545 | Direct submission | +Long and −Long |  |  |
| Pimeliinae | Stenosini | *Stenosis austini* | Lemaire & Soldati, 2009 | OZ334364.1 | 17373 | Direct submission | +Long and −Long |  |  |
| Pimeliinae | Tentyriini | *Anatolica potanini* | Reitter, 1889 | OQ511732.1 | 15809 | Direct submission | +Long and −Long | Misidentified; placed in Opatrini (Blaptinae) |  |
| Stenochiinae | Cnodalonini | *Promethis valgipes* | (Marseul, 1876) | MW201671.1 | 15801 | Bai et al. (2021) Mitochondrial DNA B Resour 6 (2), 538-539 | +Long and −Long |  |  |
| Stenochiinae | Stenochiini | *Strongylium kulzeri* | Kaszab, 1954 | MW802584.1 | 15808 | Wu et al. (2022) Insect Sci 29 (4), 1226-1238 | +Long and −Long |  |  |
| Stenochiinae | Stenochiini | *Strongylium nakanei* | Masumoto, 1981 | MW802591.1 | 15801 | Wu et al. (2022) Insect Sci 29 (4), 1226-1238 | +Long and −Long |  |  |
| Stenochiinae | Stenochiini | *Strongylium pinfaense* | Masumoto, 2000 | MW802585.1 | 15812 | Wu et al. (2022) Insect Sci 29 (4), 1226-1238 | +Long and −Long |  |  |
| Stenochiinae | Stenochiini | *Strongylium suspicax* | (Kolbe, 1894) | JX412780.1 | 12561 | Direct submission | +Long and −Long |  |  |
| Stenochiinae | Cnodalonini | *Morphostenophanes sinicus* | Zhou, 2020 | MW853764.1 | 15662 | Bai et al. (2021) Mitochondrial DNA B Resour 6 (10), 2946-2948 | +Long only | Other long-branch taxon |  |
| Stenochiinae | Cnodalonini | *Morphostenophanes yunnanus* | Zhou, 2020 | MZ298928.1 | 15690 | Bai et al. (2022) Mitochondrial DNA B Resour 7 (7), 1352-1354 | +Long only | Other long-branch taxon |  |
| Tenebrioninae | Alphitobiini | *Alphitobius diaperinus* | (Panzer, 1797) | MT610905.1 | 15512 | Hong et al. (2020) Mitochondrial DNA B Resour 5 (3), 2997-2999 | +Long and −Long |  |  |
| Tenebrioninae | Amarygmini | *Plesiophthalmus longipes* | Pic, 1938 | MT554374.1 | 15772 | Direct submission | +Long and −Long |  |  |
| Tenebrioninae | Amarygmini | *Plesiophthalmus pallidicrus* | Fairmaire, 1889 | OL825706.1 | 15698 | Hu et al. (2024) Ecol Evol 14 (6) | +Long and −Long |  |  |
| Tenebrioninae | Bolitophagini | *Eledona agricola* | (Herbst, 1783) | OZ026864.1 | 16311 | Direct submission | +Long only | Other long-branch taxon |  |
| Tenebrioninae | Helopini | *Nalassus laevioctostriatus* | (Goeze, 1777) | KT876905.1 | 15529 | Linard et al. (2016) Mol Ecol Resour In press | +Long and −Long |  |  |
| Tenebrioninae | Scaurini | *Scaurus uncinus* | (Forster, 1771) | MK692593.1 | 15369 | Andujar et al. (2019) Mitochondrial DNA B Resour 4 (2), 2447-2450 | +Long and −Long |  |  |
| Tenebrioninae | Tenebrionini | *Tenebrio molitor* | Linnaeus, 1758 | NC_024633.1 | 15785 | Liu (2014) Zool. Res. 35 (6), 537-545 | +Long and −Long |  |  |
| Tenebrioninae | Tenebrionini | *Tenebrio obscurus* | Fabricius, 1792 | MG739327.1 | 15771 | Bai et al. (2018) Mitochondrial DNA B Resour 3 (1), 171-172 | +Long and −Long |  |  |
| Tenebrioninae | Tenebrionini | *Zophobas atratus* | (Fabricius, 1775) | MK140669.1 | 15494 | Bai et al. (2019) Mitochondrial DNA B Resour 4 (1), 1300-1301 | +Long and −Long |  |  |
| Tenebrioninae | Triboliini | *Tribolium audax* | Halstead, 1969 | KJ752724.2 | 15925 | Ou et al. (2014) Mitochondrial DNA In press | +Long and −Long |  |  |
| Tenebrioninae | Triboliini | *Tribolium castaneum* | (Herbst, 1797) | MN913378.1 | 15886 | Direct submission | +Long and −Long |  |  |
| Tenebrioninae | Triboliini | *Tribolium confusum* | Jacquelin du Val, 1868 | KP420018.1 | 15813 | Ou et al. (2015) Mitochondrial DNA, 1-2 In press | +Long and −Long |  |  |
| Tenebrioninae | Triboliini | *Tribolium freemani* | Hinton, 1948 | ON303726.1 | 15757 | Volaric et al. (2022) Int J Mol Sci 23 (11), 5869 | +Long and −Long |  |  |
| Tenebrioninae | Triboliini | *Latheticus oryzae* | Waterhouse, 1880 | PX331584.1 | 15798 | Direct submission | +Long and −Long |  |  |

**Table S2.**
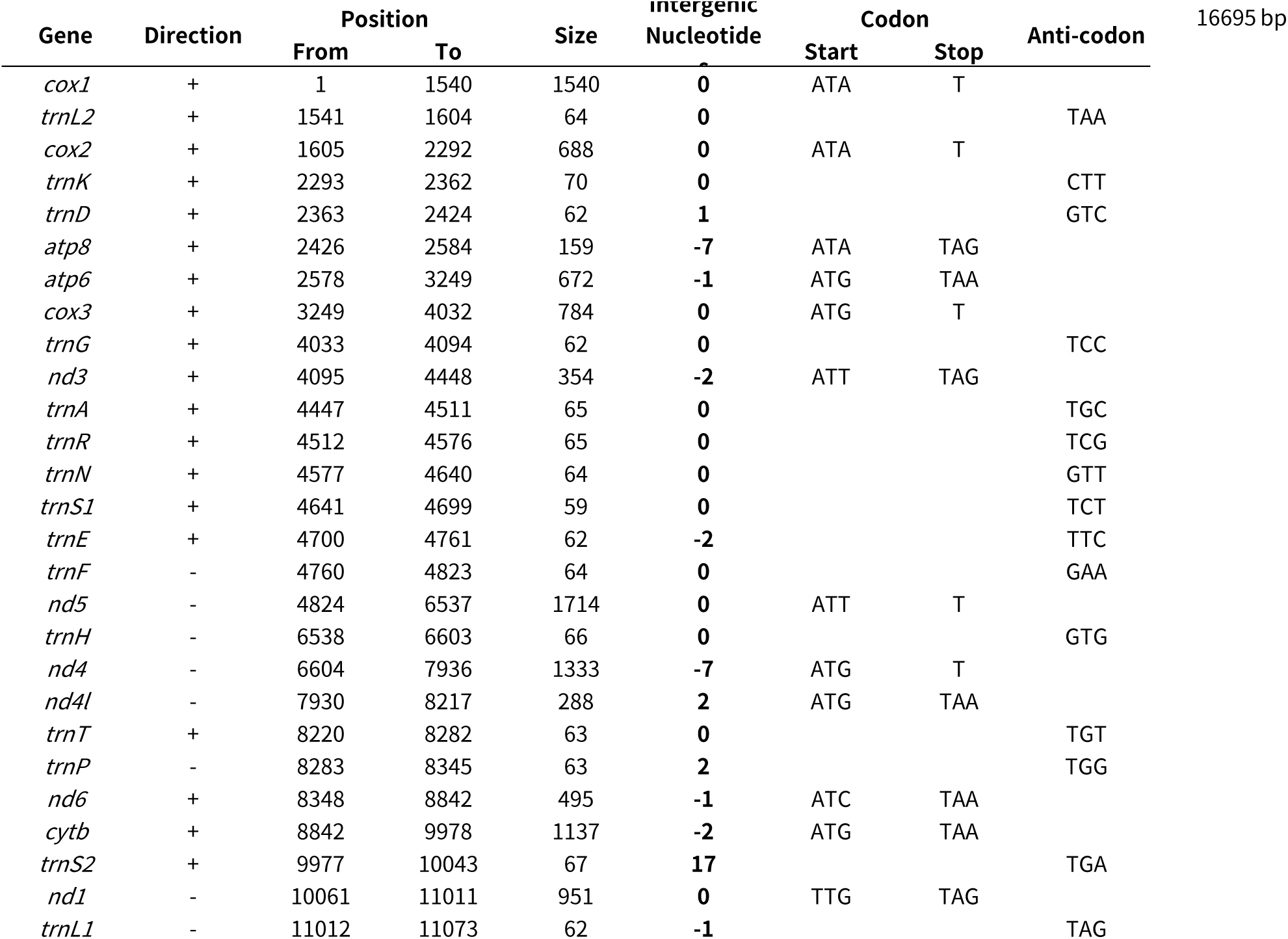
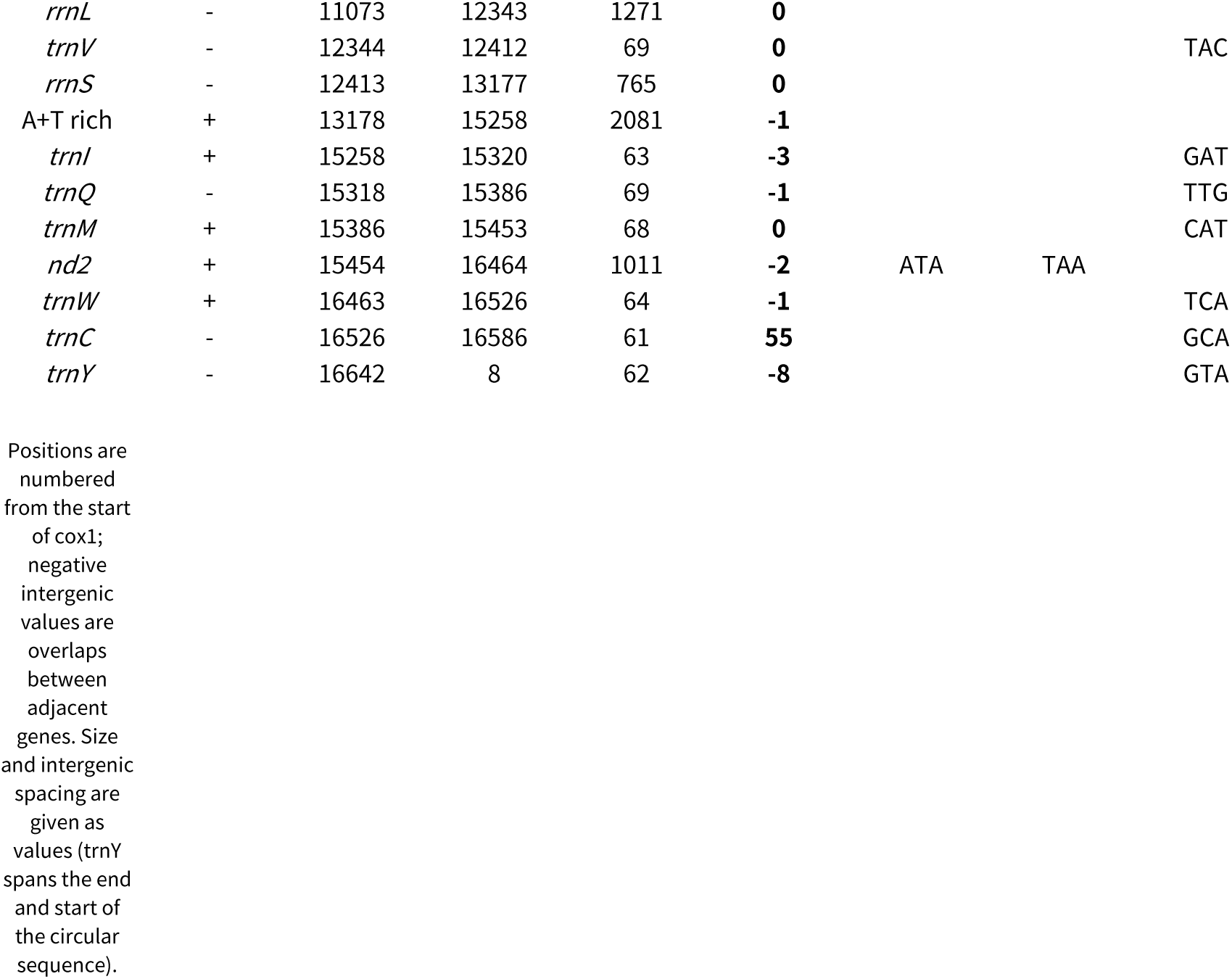
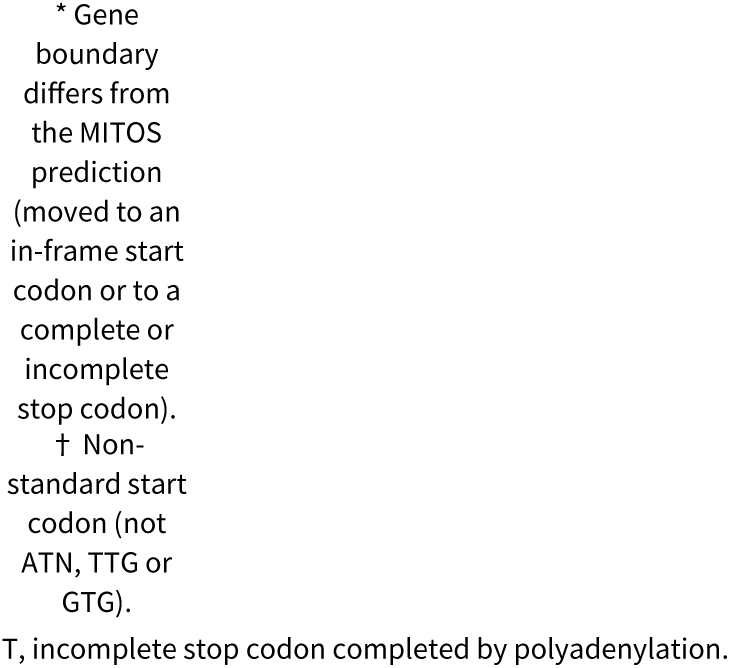
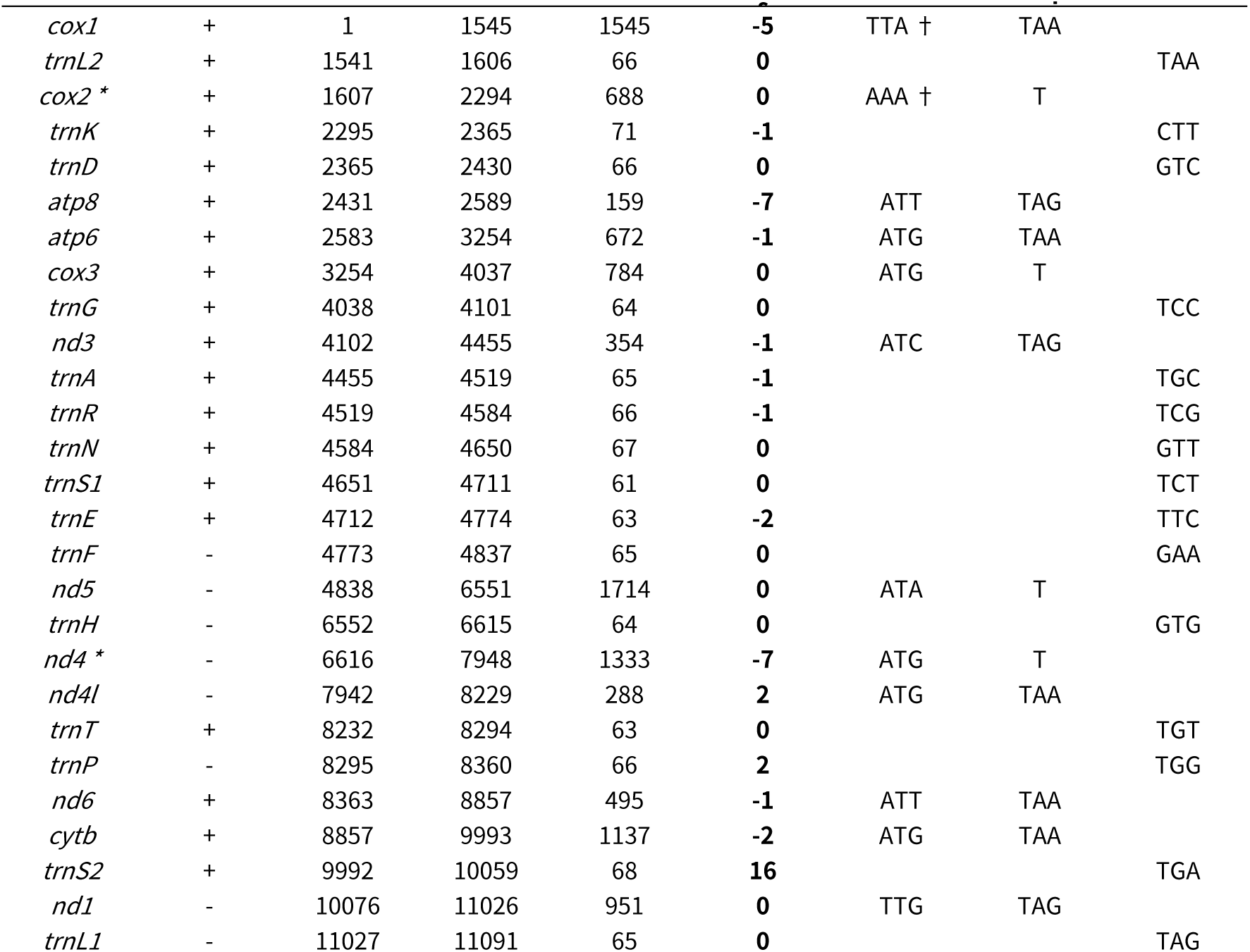
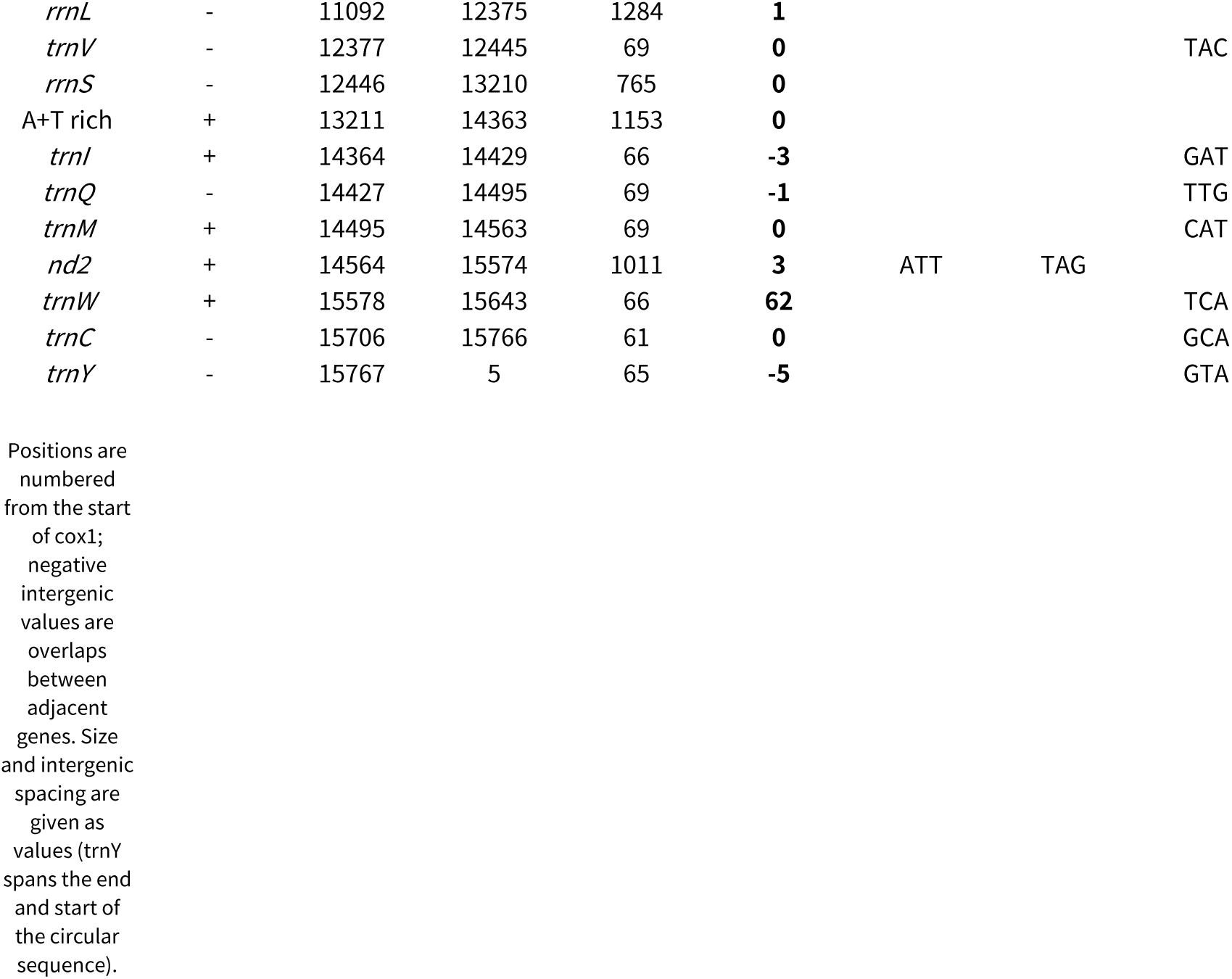
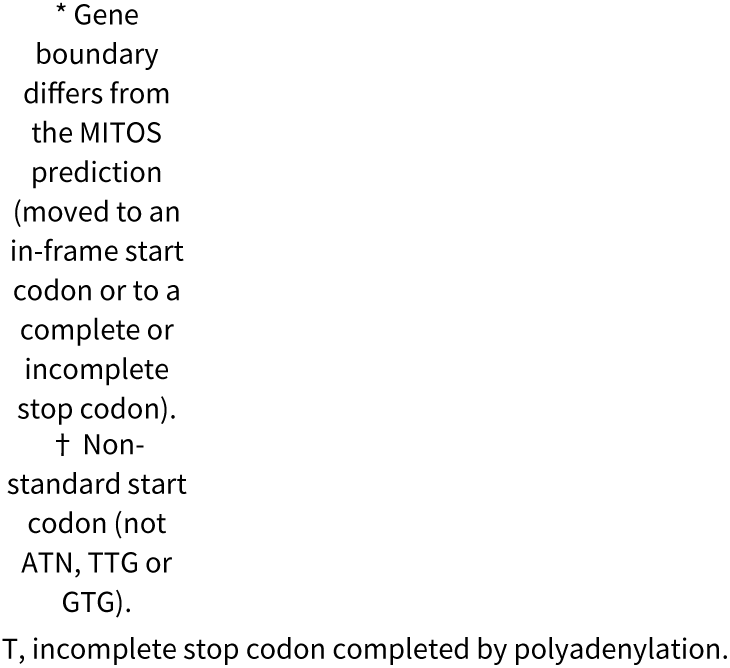
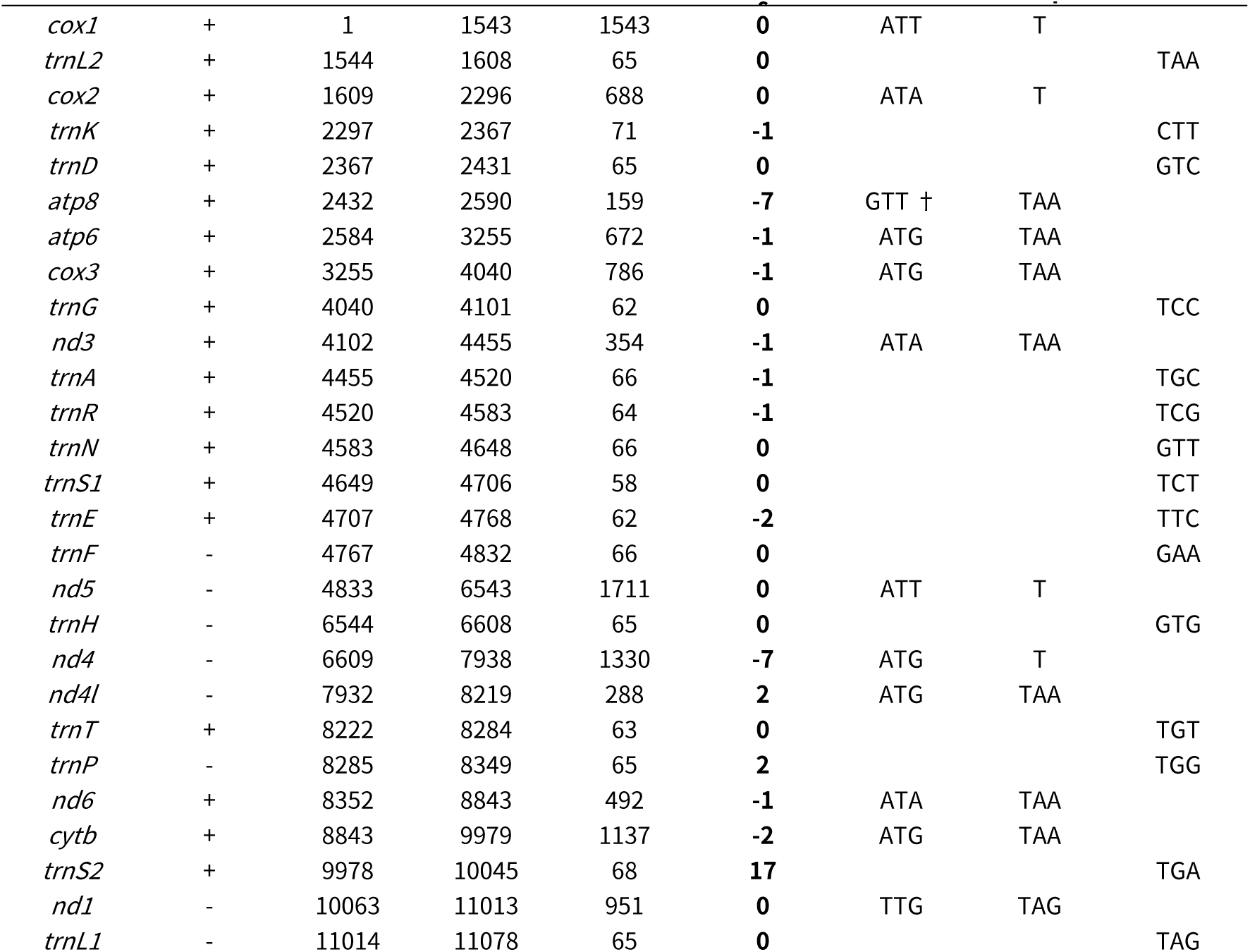
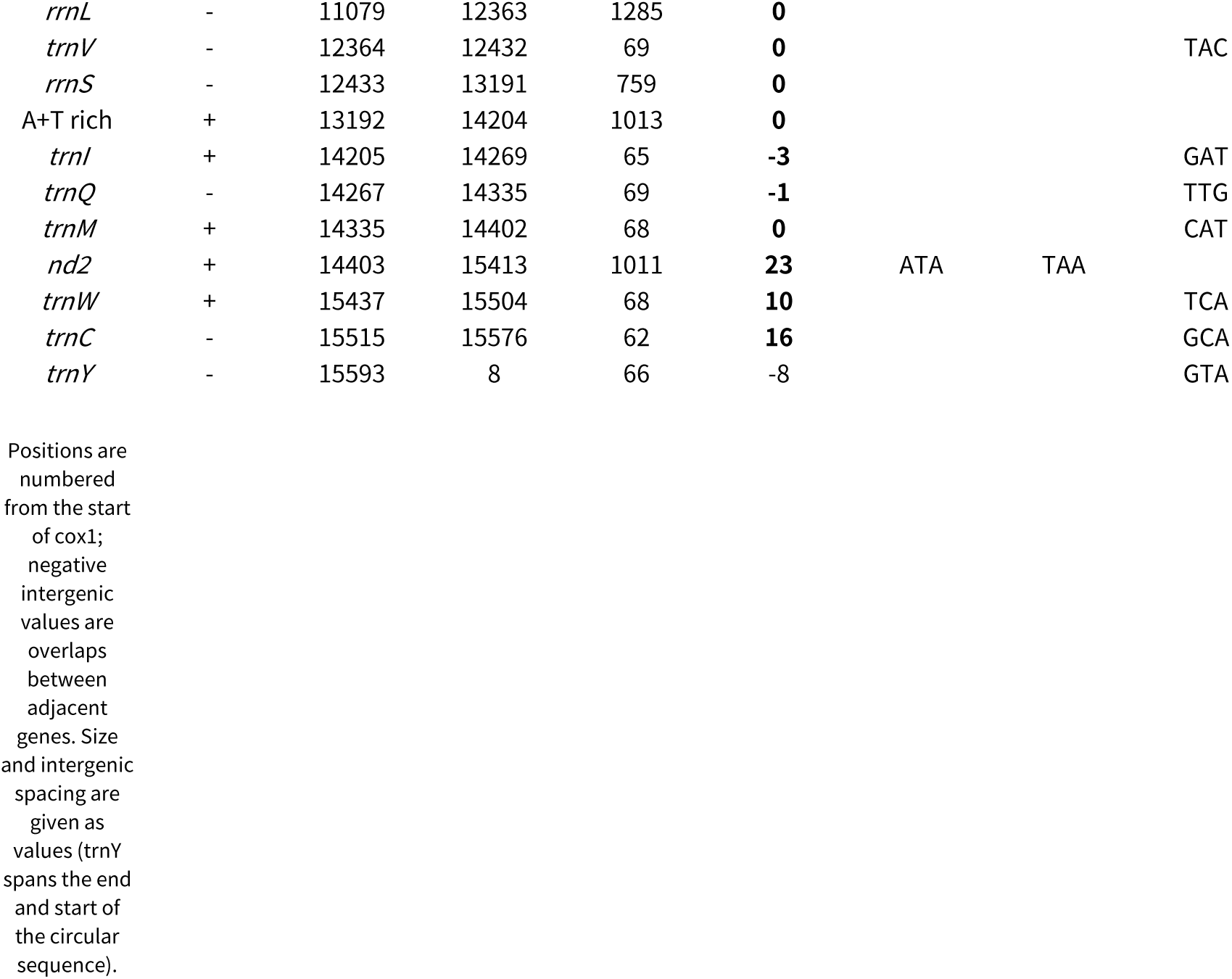
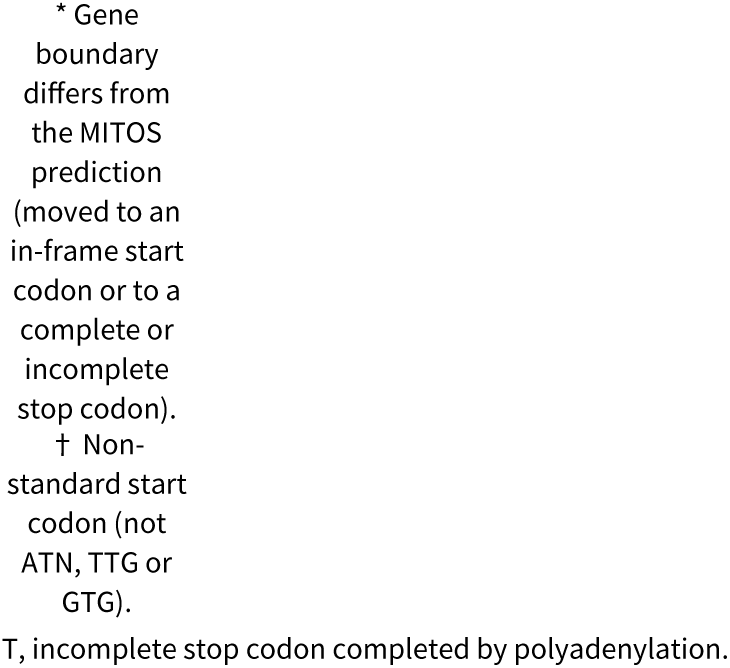
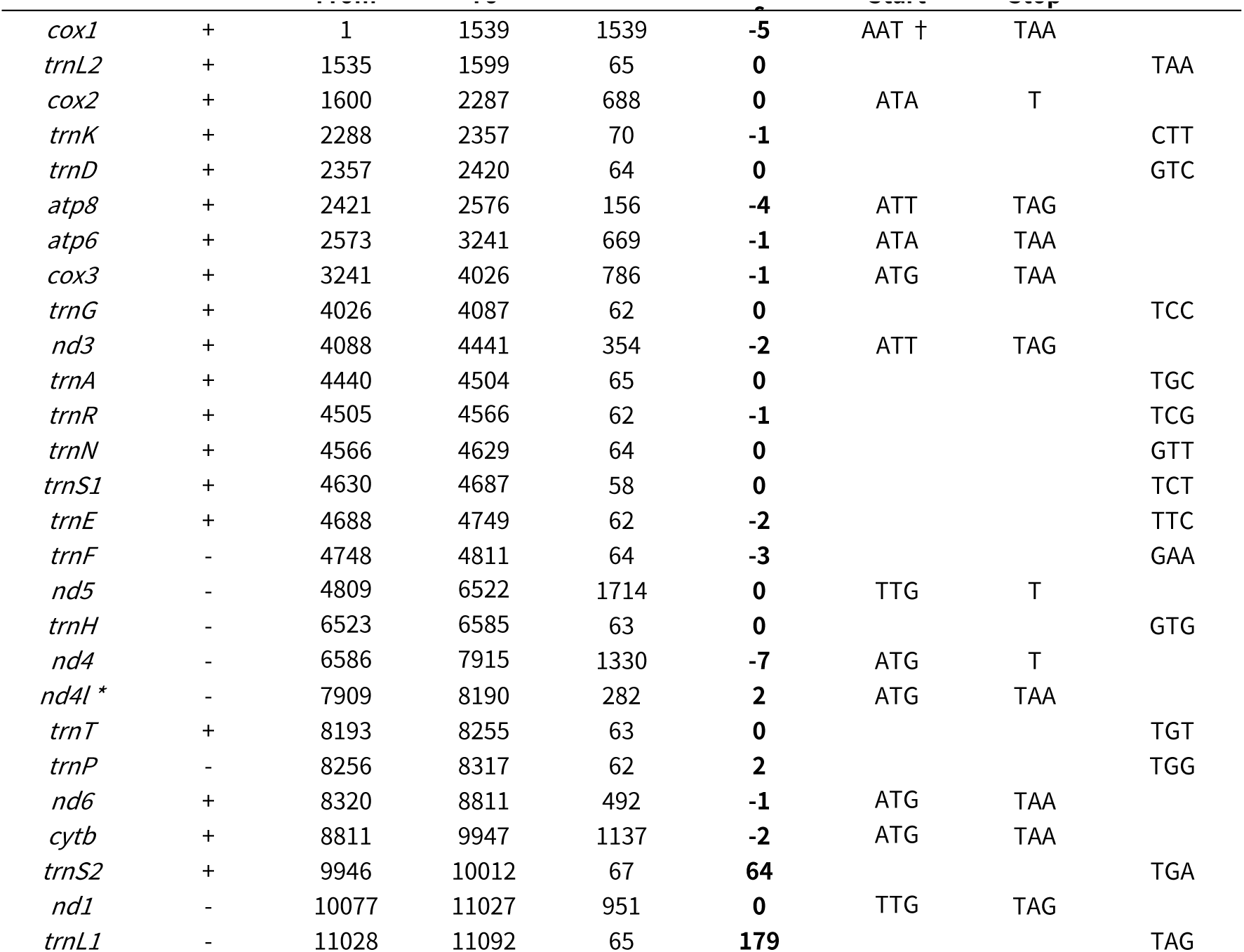
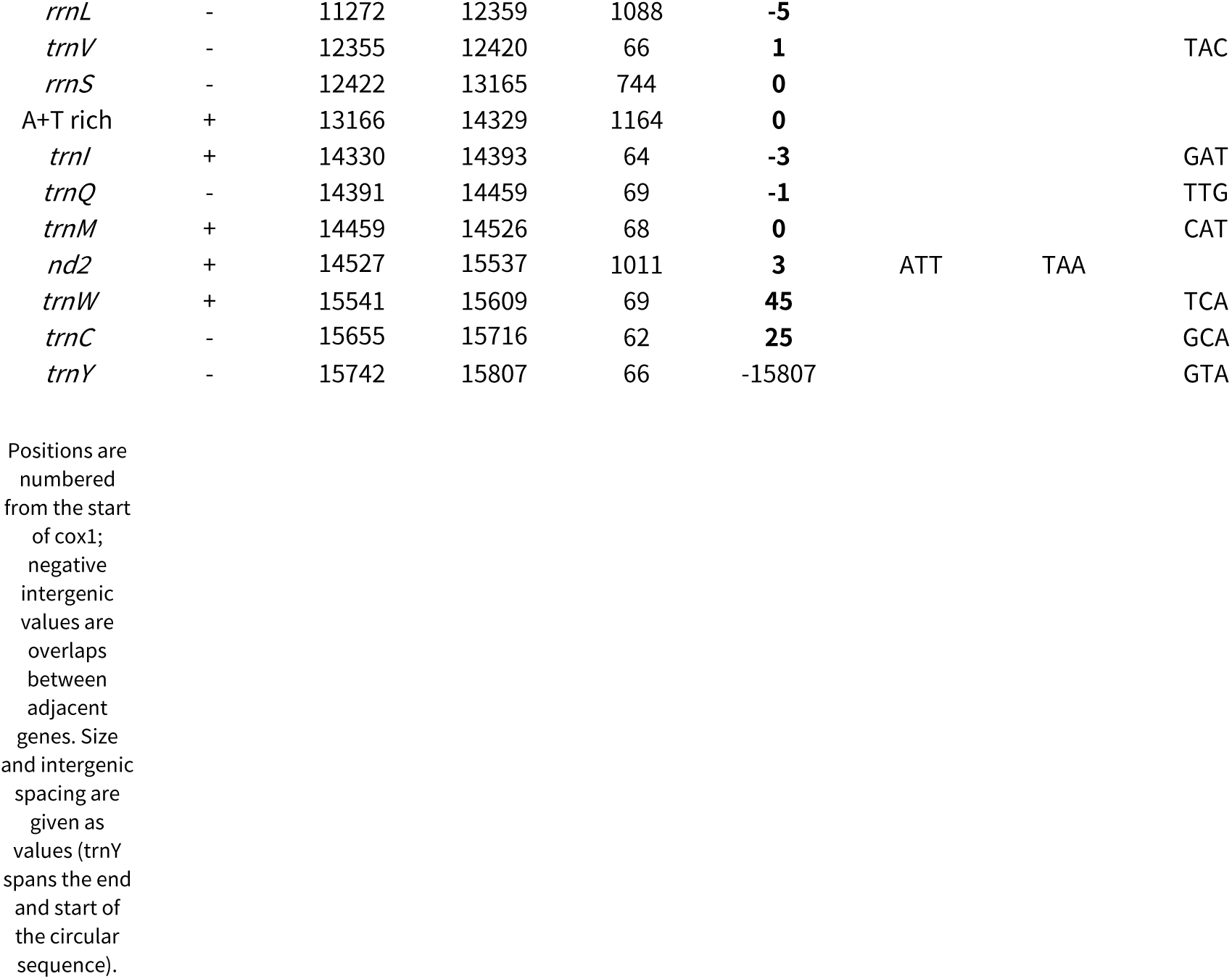
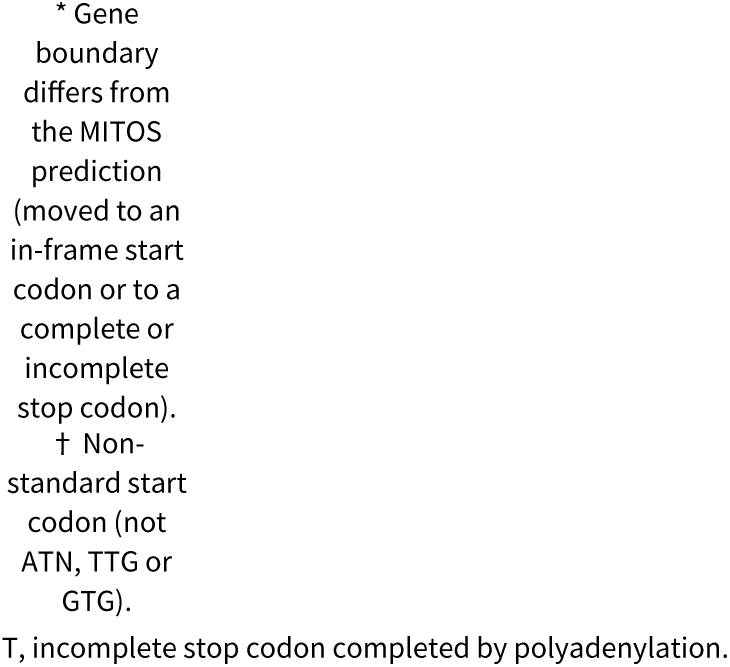
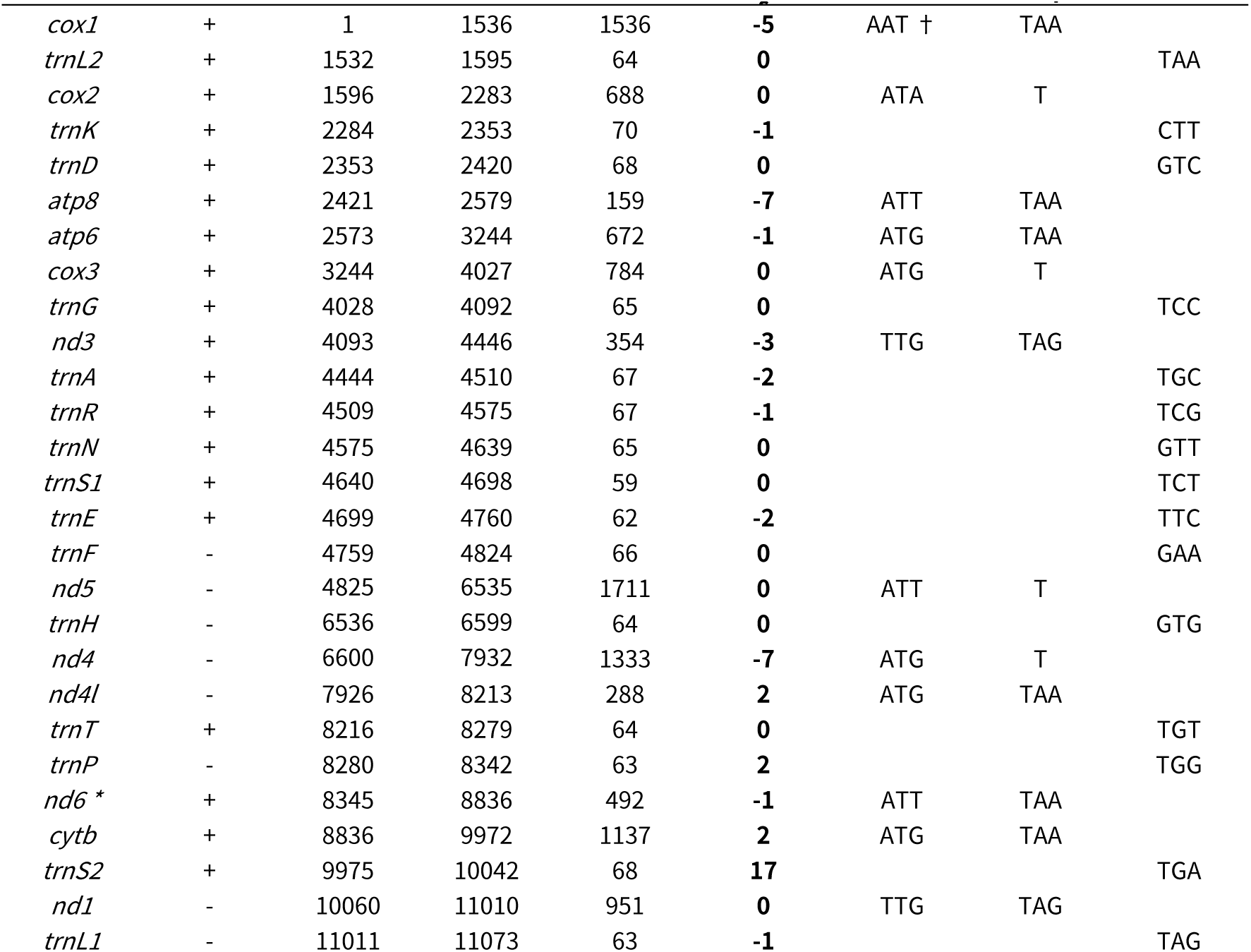
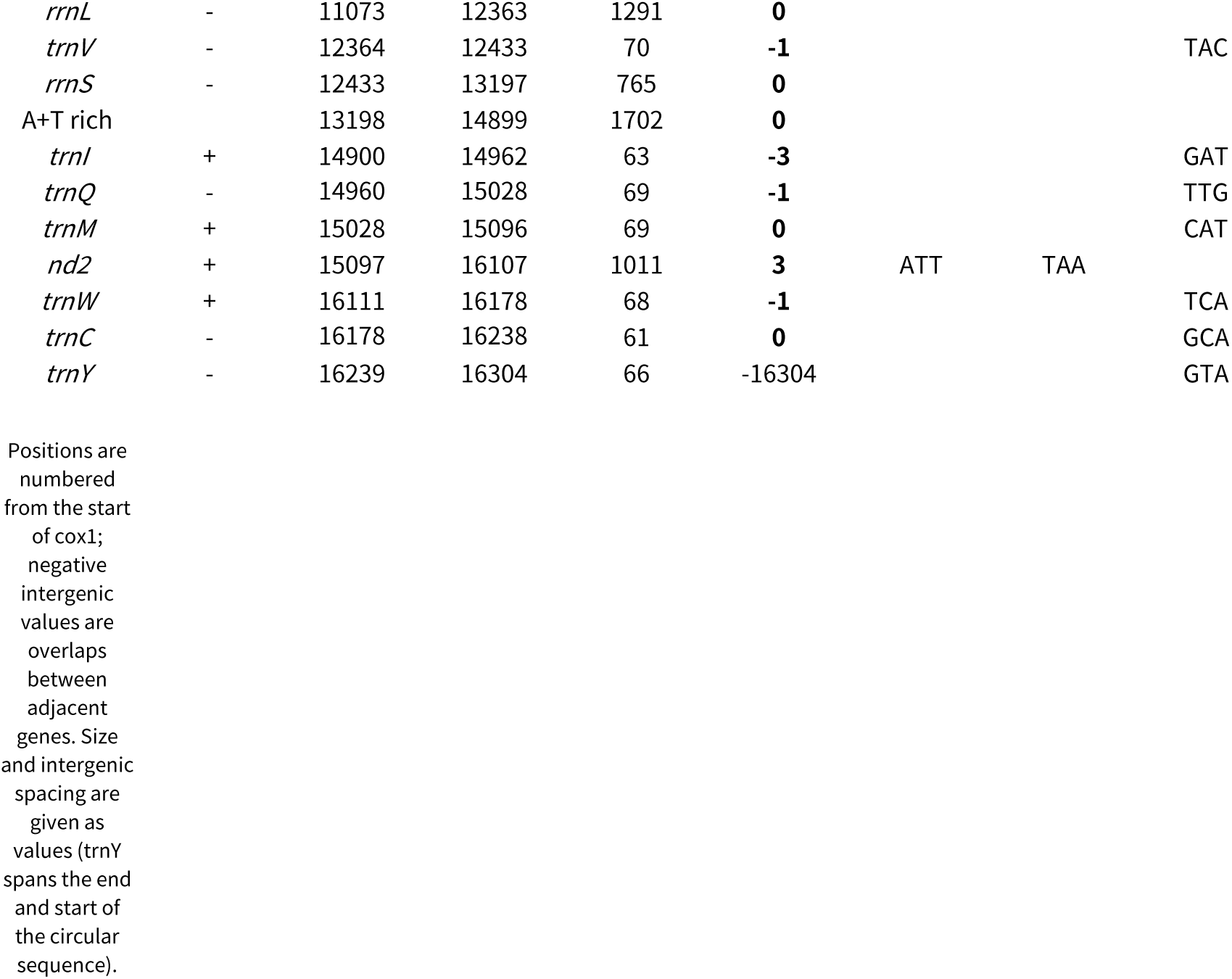
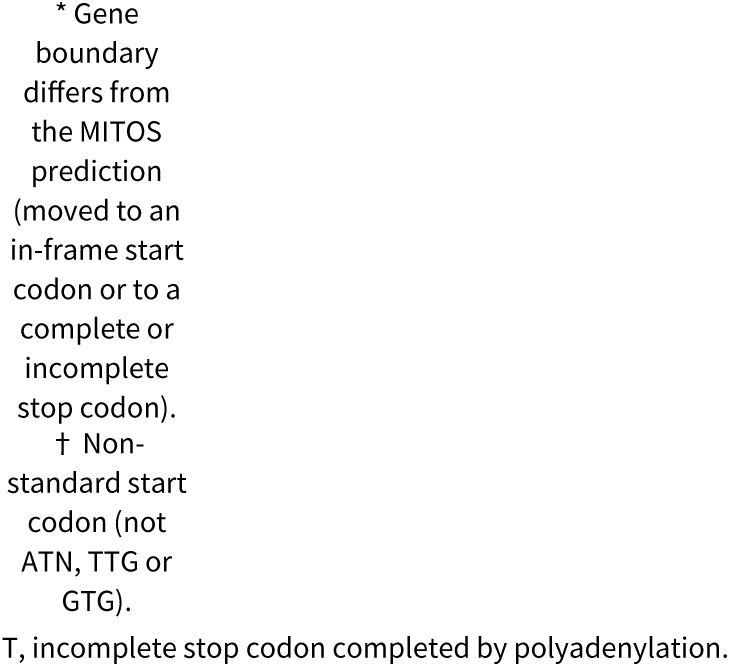
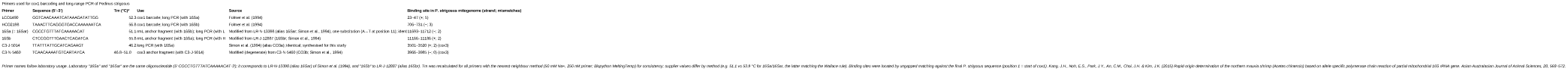
Annotation of the five new mitogenomes, with corrected gene boundaries indicated, and primers used for *cox1* barcoding and long-range PCR.

**Table S3.**
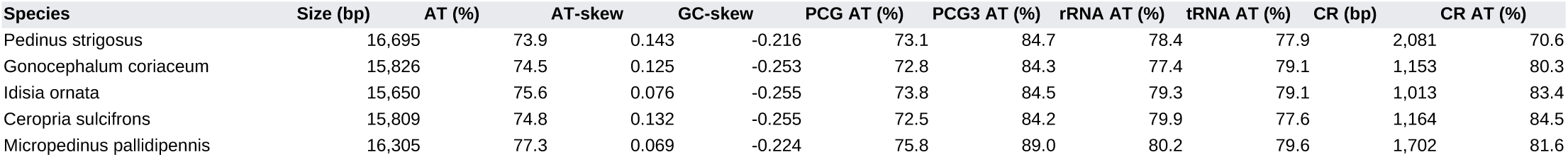
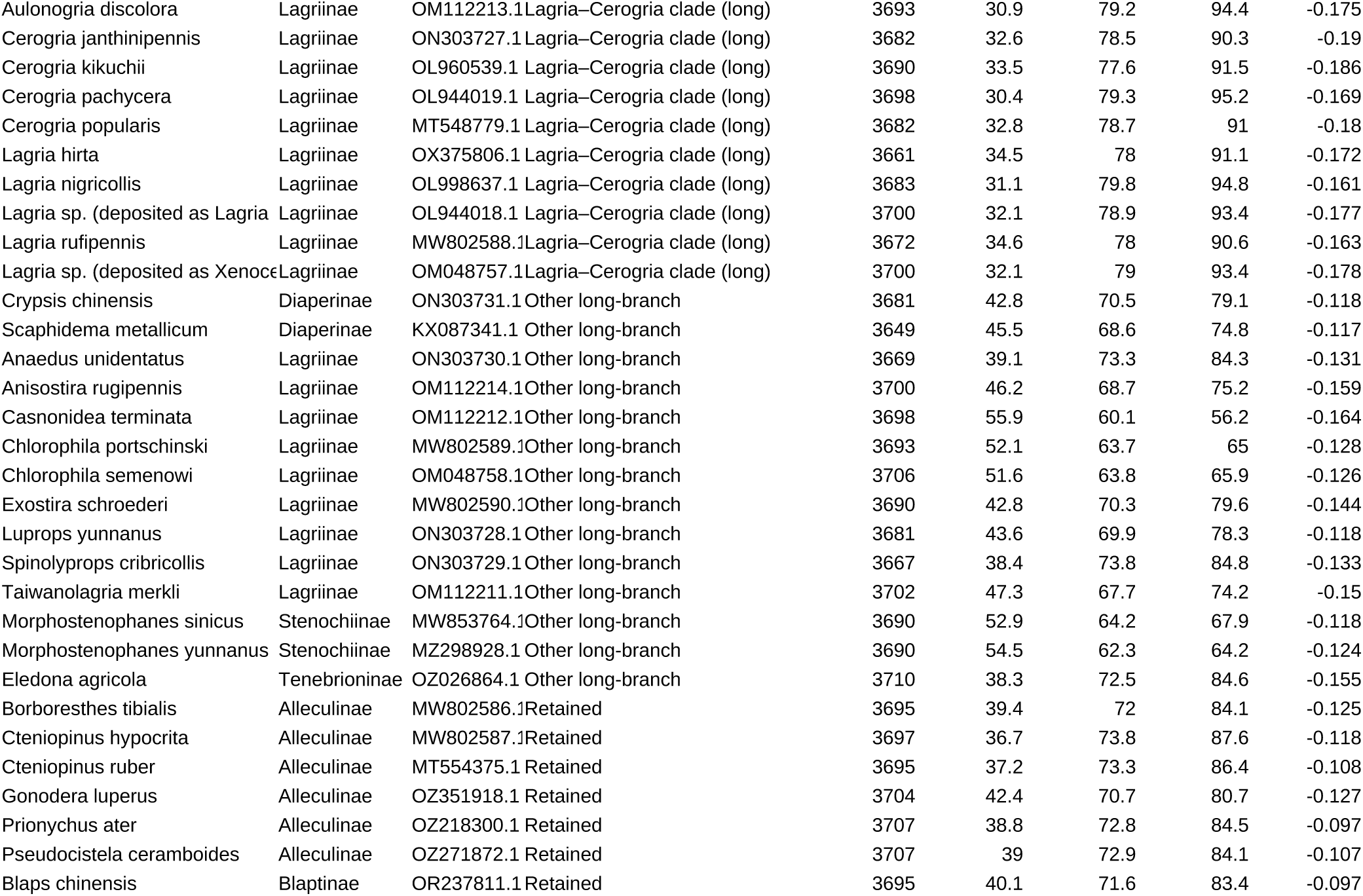
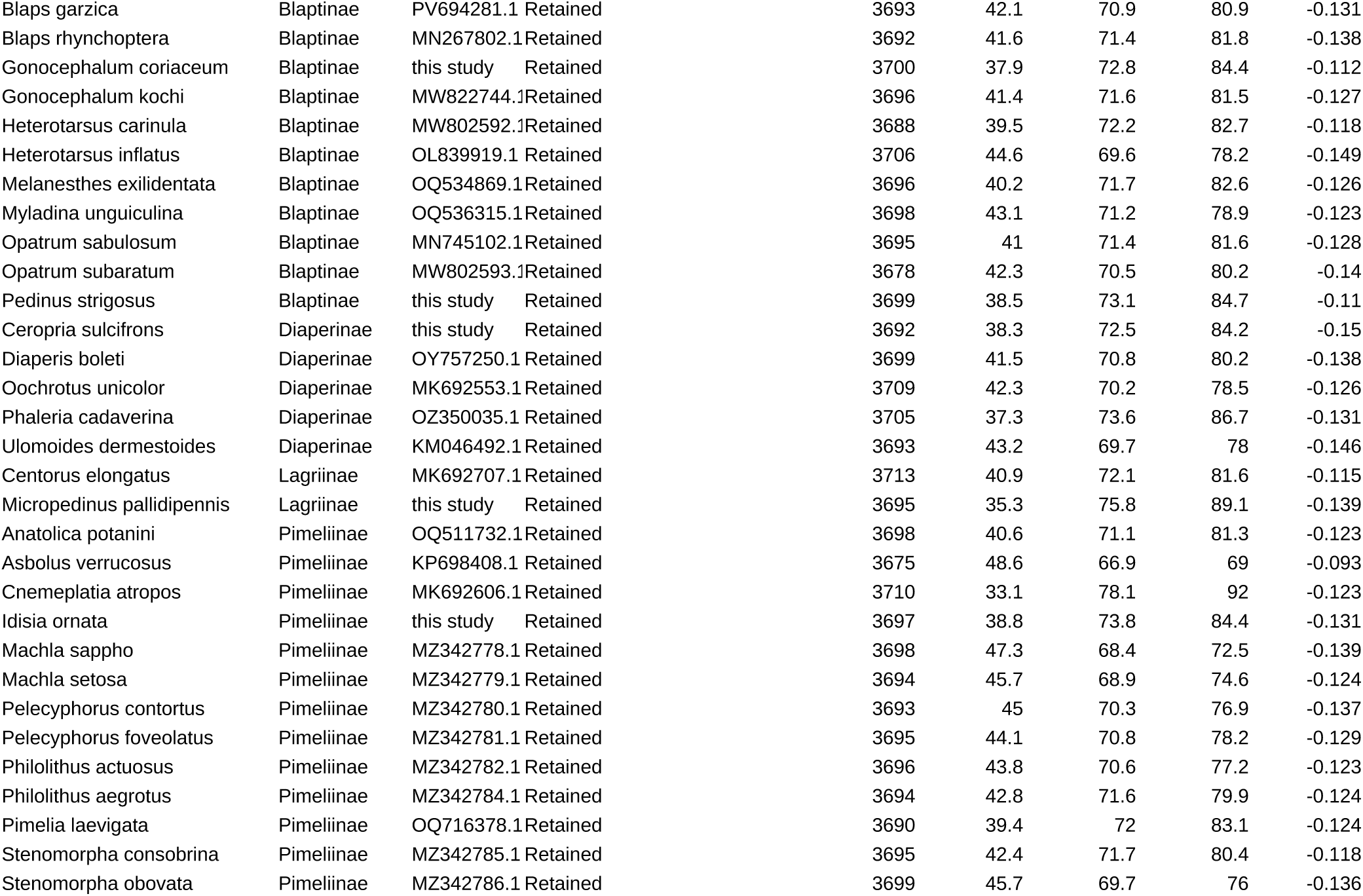
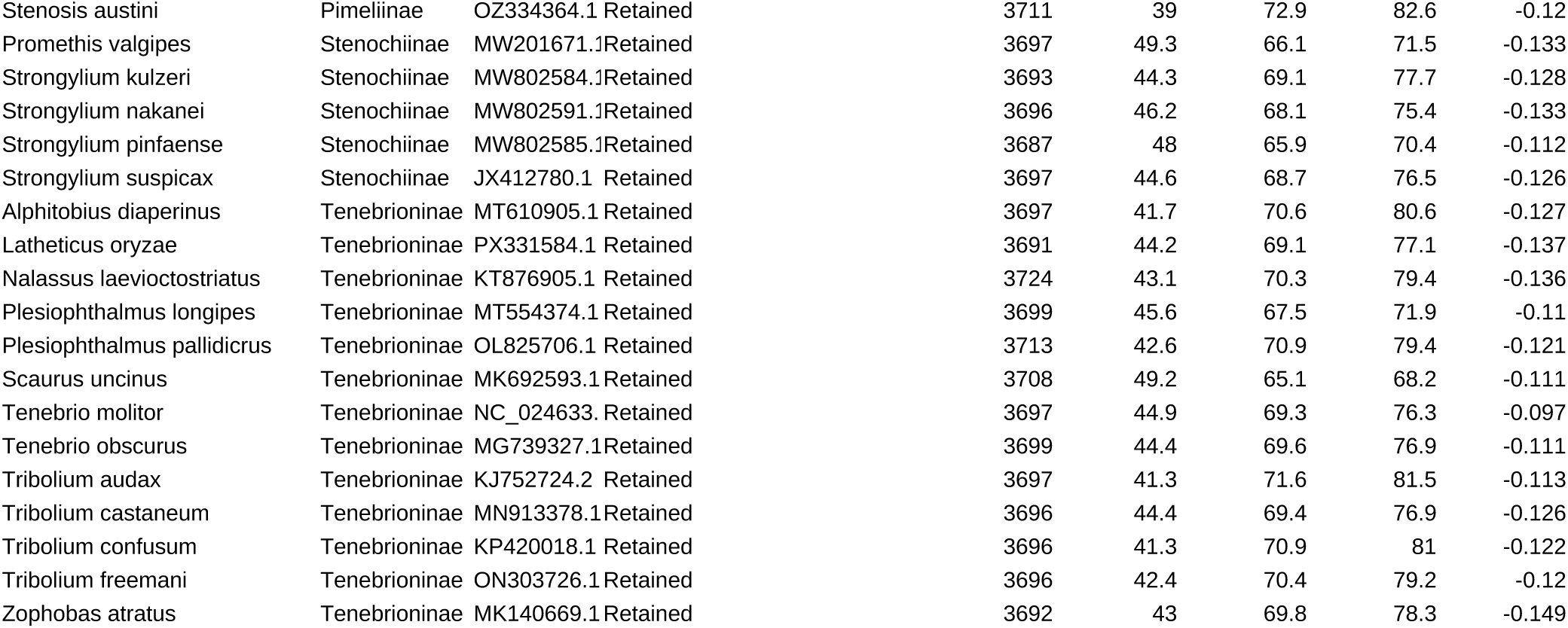
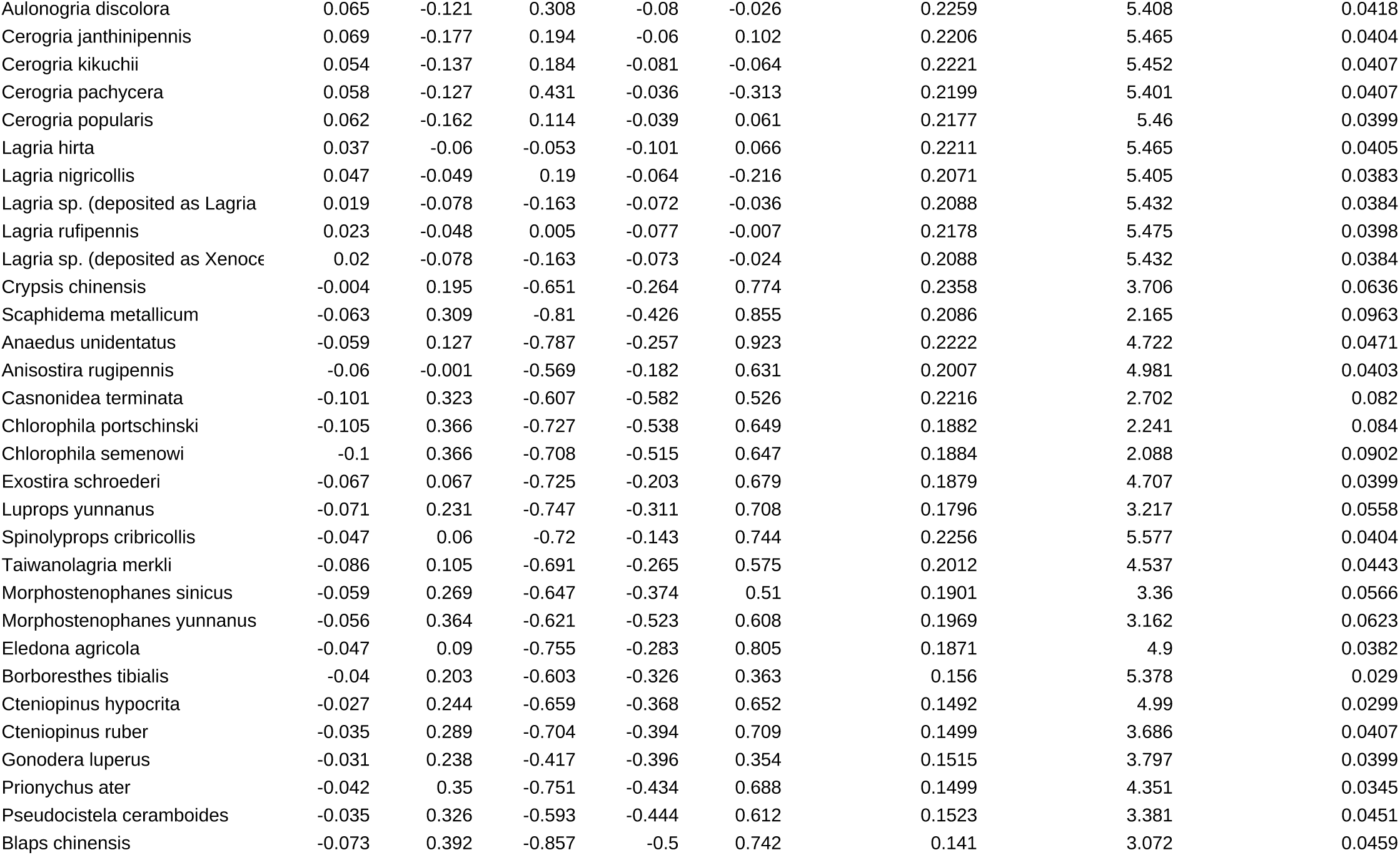
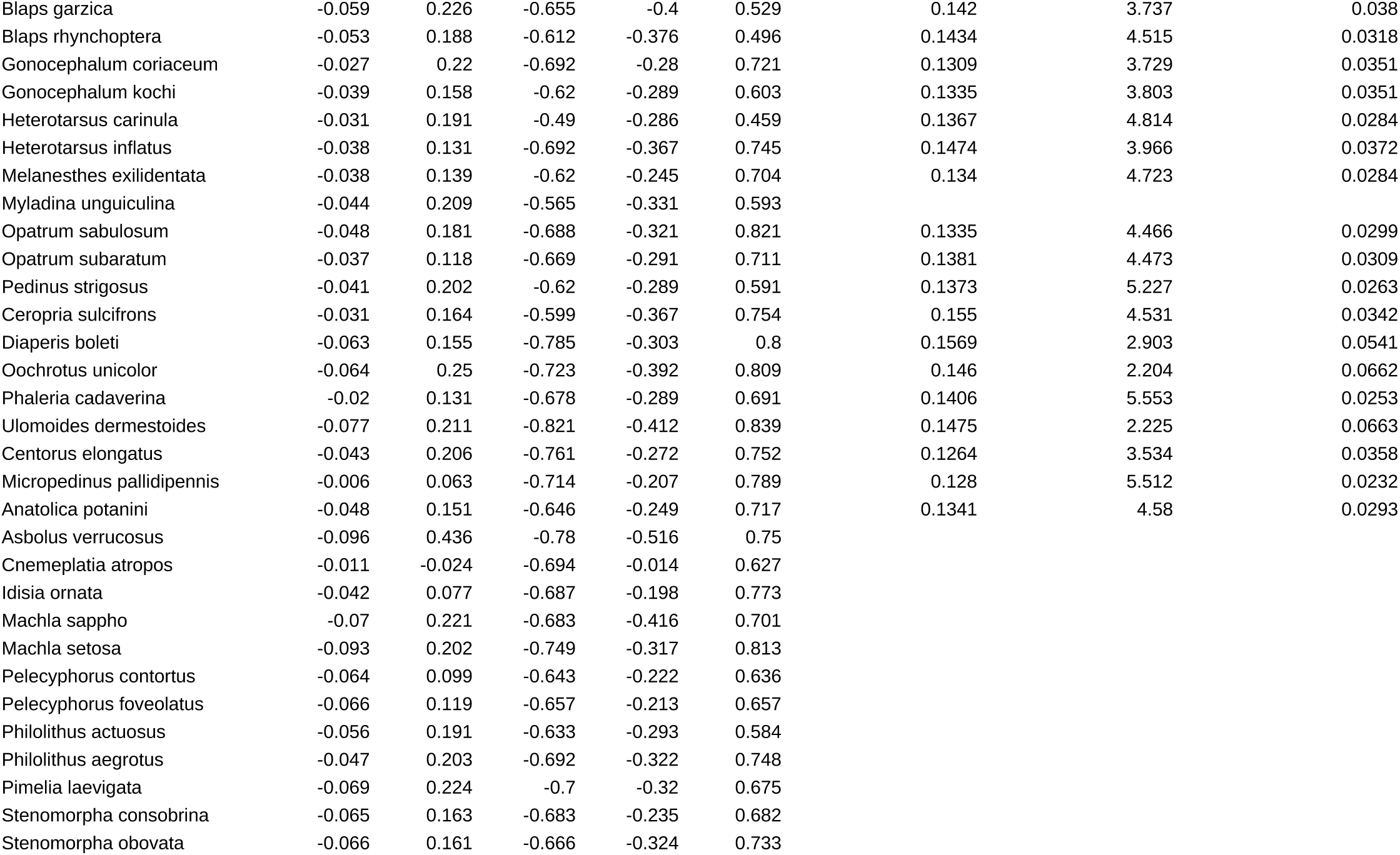
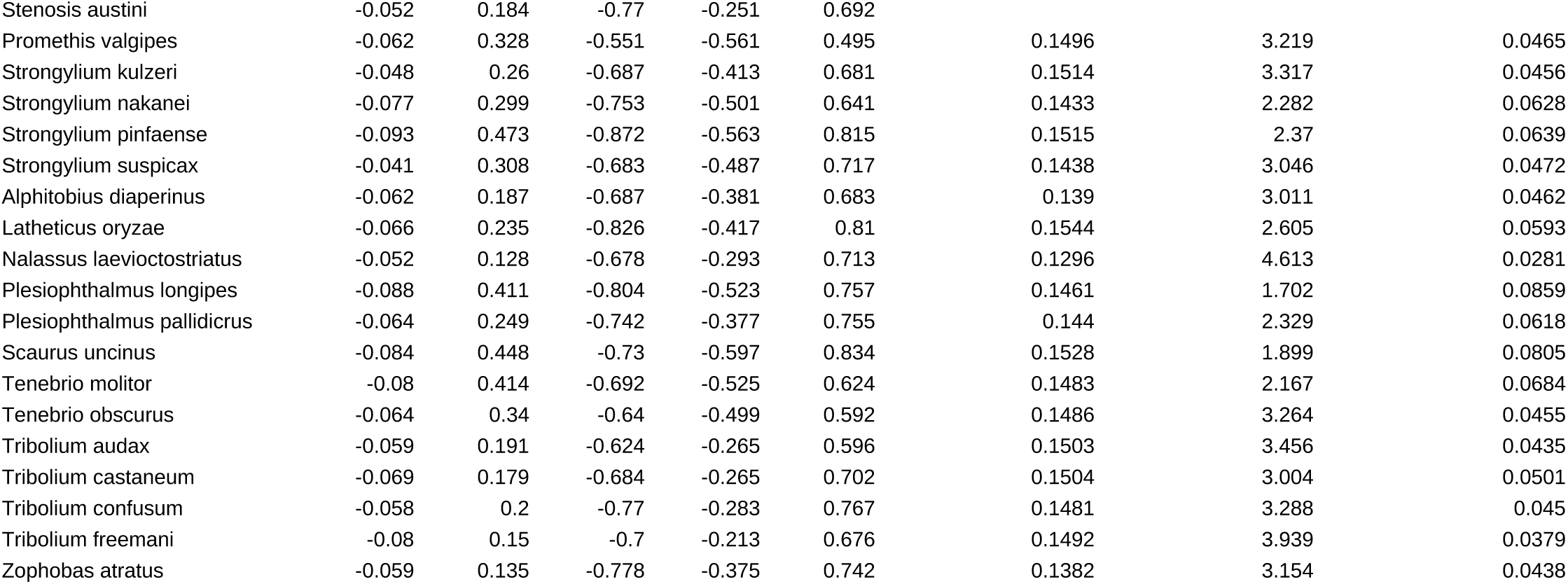
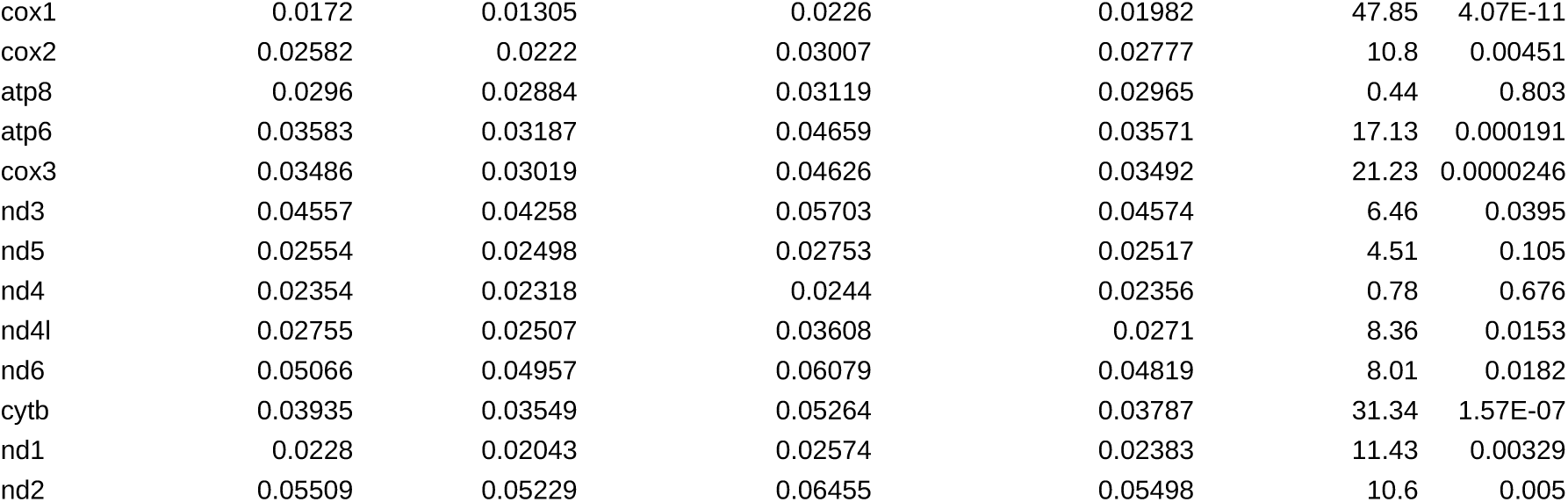
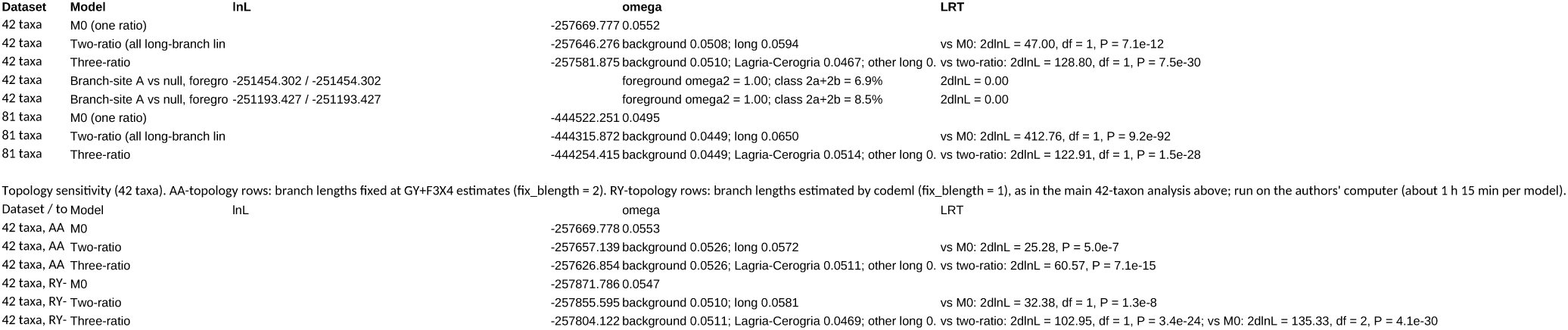
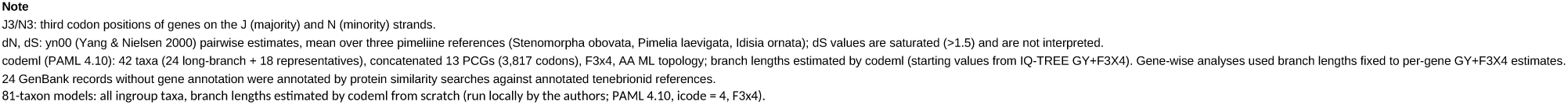
Characteristics of the five newly sequenced mitogenomes: size, A+T content, skews, and the A+T content of the protein-coding, rRNA and tRNA genes and of the control region.

| **Species** | **Size (bp)** | **AT (%)** | **AT-skew** | **GC-skew** | **PCG AT (%)** | **PCG3 AT (%)** | **rRNA AT (%)** | **tRNA AT (%)** | **CR (bp)** | **CR AT (%)** |
|---|---|---|---|---|---|---|---|---|---|---|
| Pedinus strigosus | 16,695 | 73.9 | 0.143 | -0.216 | 73.1 | 84.7 | 78.4 | 77.9 | 2,081 | 70.6 |
| Gonocephalum coriaceum | 15,826 | 74.5 | 0.125 | -0.253 | 72.8 | 84.3 | 77.4 | 79.1 | 1,153 | 80.3 |
| Idisia ornata | 15,650 | 75.6 | 0.076 | -0.255 | 73.8 | 84.5 | 79.3 | 79.1 | 1,013 | 83.4 |
| Ceropria sulcifrons | 15,809 | 74.8 | 0.132 | -0.255 | 72.5 | 84.2 | 79.9 | 77.6 | 1,164 | 84.5 |
| Micropedinus pallidipennis | 16,305 | 77.3 | 0.069 | -0.224 | 75.8 | 89.0 | 80.2 | 79.6 | 1,702 | 81.6 |
| Aulonogria discolora | Lagriinae | OM112213.1 | Lagria–Cerogria clade (long) | 3693 | 30.9 | 79.2 | 94.4 | -0.175 |  |  |
| Cerogria janthinipennis | Lagriinae | ON303727.1 | Lagria–Cerogria clade (long) | 3682 | 32.6 | 78.5 | 90.3 | -0.19 |  |  |
| Cerogria kikuchii | Lagriinae | OL960539.1 | Lagria–Cerogria clade (long) | 3690 | 33.5 | 77.6 | 91.5 | -0.186 |  |  |
| Cerogria pachycera | Lagriinae | OL944019.1 | Lagria–Cerogria clade (long) | 3698 | 30.4 | 79.3 | 95.2 | -0.169 |  |  |
| Cerogria popularis | Lagriinae | MT548779.1 | Lagria–Cerogria clade (long) | 3682 | 32.8 | 78.7 | 91 | -0.18 |  |  |
| Lagria hirta | Lagriinae | OX375806.1 | Lagria–Cerogria clade (long) | 3661 | 34.5 | 78 | 91.1 | -0.172 |  |  |
| Lagria nigricollis | Lagriinae | OL998637.1 | Lagria–Cerogria clade (long) | 3683 | 31.1 | 79.8 | 94.8 | -0.161 |  |  |
| Lagria sp. (deposited as Lagria | Lagriinae | OL944018.1 | Lagria–Cerogria clade (long) | 3700 | 32.1 | 78.9 | 93.4 | -0.177 |  |  |
| Lagria rufipennis | Lagriinae | MW802588.1 | Lagria–Cerogria clade (long) | 3672 | 34.6 | 78 | 90.6 | -0.163 |  |  |
| Lagria sp. (deposited as Xenoce | Lagriinae | OM048757.1 | Lagria–Cerogria clade (long) | 3700 | 32.1 | 79 | 93.4 | -0.178 |  |  |
| Crypsis chinensis | Diaperinae | ON303731.1 | Other long-branch | 3681 | 42.8 | 70.5 | 79.1 | -0.118 |  |  |
| Scaphidema metallicum | Diaperinae | KX087341.1 | Other long-branch | 3649 | 45.5 | 68.6 | 74.8 | -0.117 |  |  |
| Anaedus unidentatus | Lagriinae | ON303730.1 | Other long-branch | 3669 | 39.1 | 73.3 | 84.3 | -0.131 |  |  |
| Anisostira rugipennis | Lagriinae | OM112214.1 | Other long-branch | 3700 | 46.2 | 68.7 | 75.2 | -0.159 |  |  |
| Casnonidea terminata | Lagriinae | OM112212.1 | Other long-branch | 3698 | 55.9 | 60.1 | 56.2 | -0.164 |  |  |
| Chlorophila portschinski | Lagriinae | MW802589.1 | Other long-branch | 3693 | 52.1 | 63.7 | 65 | -0.128 |  |  |
| Chlorophila semenowi | Lagriinae | OM048758.1 | Other long-branch | 3706 | 51.6 | 63.8 | 65.9 | -0.126 |  |  |
| Exostira schroederi | Lagriinae | MW802590.1 | Other long-branch | 3690 | 42.8 | 70.3 | 79.6 | -0.144 |  |  |
| Luprops yunnanus | Lagriinae | ON303728.1 | Other long-branch | 3681 | 43.6 | 69.9 | 78.3 | -0.118 |  |  |
| Spinolyprops cribricollis | Lagriinae | ON303729.1 | Other long-branch | 3667 | 38.4 | 73.8 | 84.8 | -0.133 |  |  |
| Taiwanolagria merkli | Lagriinae | OM112211.1 | Other long-branch | 3702 | 47.3 | 67.7 | 74.2 | -0.15 |  |  |
| Morphostenophanes sinicus | Stenochiinae | MW853764.1 | Other long-branch | 3690 | 52.9 | 64.2 | 67.9 | -0.118 |  |  |
| Morphostenophanes yunnanus | Stenochiinae | MZ298928.1 | Other long-branch | 3690 | 54.5 | 62.3 | 64.2 | -0.124 |  |  |
| Eledona agricola | Tenebrioninae | OZ026864.1 | Other long-branch | 3710 | 38.3 | 72.5 | 84.6 | -0.155 |  |  |
| Borboresthes tibialis | Alleculinae | MW802586.1 | Retained | 3695 | 39.4 | 72 | 84.1 | -0.125 |  |  |
| Cteniopinus hypocrita | Alleculinae | MW802587.1 | Retained | 3697 | 36.7 | 73.8 | 87.6 | -0.118 |  |  |
| Cteniopinus ruber | Alleculinae | MT554375.1 | Retained | 3695 | 37.2 | 73.3 | 86.4 | -0.108 |  |  |
| Gonodera luperus | Alleculinae | OZ351918.1 | Retained | 3704 | 42.4 | 70.7 | 80.7 | -0.127 |  |  |
| Prionychus ater | Alleculinae | OZ218300.1 | Retained | 3707 | 38.8 | 72.8 | 84.5 | -0.097 |  |  |
| Pseudocistela ceramboides | Alleculinae | OZ271872.1 | Retained | 3707 | 39 | 72.9 | 84.1 | -0.107 |  |  |
| Blaps chinensis | Blaptinae | OR237811.1 | Retained | 3695 | 40.1 | 71.6 | 83.4 | -0.097 |  |  |
| Blaps garzica | Blaptinae | PV694281.1 | Retained | 3693 | 42.1 | 70.9 | 80.9 | -0.131 |  |  |
| Blaps rhynchoptera | Blaptinae | MN267802.1 | Retained | 3692 | 41.6 | 71.4 | 81.8 | -0.138 |  |  |
| Gonocephalum coriaceum | Blaptinae | this study | Retained | 3700 | 37.9 | 72.8 | 84.4 | -0.112 |  |  |
| Gonocephalum kochi | Blaptinae | MW822744.1 | Retained | 3696 | 41.4 | 71.6 | 81.5 | -0.127 |  |  |
| Heterotarsus carinula | Blaptinae | MW802592.1 | Retained | 3688 | 39.5 | 72.2 | 82.7 | -0.118 |  |  |
| Heterotarsus inflatus | Blaptinae | OL839919.1 | Retained | 3706 | 44.6 | 69.6 | 78.2 | -0.149 |  |  |
| Melanesthes exilidentata | Blaptinae | OQ534869.1 | Retained | 3696 | 40.2 | 71.7 | 82.6 | -0.126 |  |  |
| Myladina unguiculina | Blaptinae | OQ536315.1 | Retained | 3698 | 43.1 | 71.2 | 78.9 | -0.123 |  |  |
| Opatrum sabulosum | Blaptinae | MN745102.1 | Retained | 3695 | 41 | 71.4 | 81.6 | -0.128 |  |  |
| Opatrum subaratum | Blaptinae | MW802593.1 | Retained | 3678 | 42.3 | 70.5 | 80.2 | -0.14 |  |  |
| Pedinus strigosus | Blaptinae | this study | Retained | 3699 | 38.5 | 73.1 | 84.7 | -0.11 |  |  |
| Ceropria sulcifrons | Diaperinae | this study | Retained | 3692 | 38.3 | 72.5 | 84.2 | -0.15 |  |  |
| Diaperis boleti | Diaperinae | OY757250.1 | Retained | 3699 | 41.5 | 70.8 | 80.2 | -0.138 |  |  |
| Oochrotus unicolor | Diaperinae | MK692553.1 | Retained | 3709 | 42.3 | 70.2 | 78.5 | -0.126 |  |  |
| Phaleria cadaverina | Diaperinae | OZ350035.1 | Retained | 3705 | 37.3 | 73.6 | 86.7 | -0.131 |  |  |
| Ulomoides dermestoides | Diaperinae | KM046492.1 | Retained | 3693 | 43.2 | 69.7 | 78 | -0.146 |  |  |
| Centorus elongatus | Lagriinae | MK692707.1 | Retained | 3713 | 40.9 | 72.1 | 81.6 | -0.115 |  |  |
| Micropedinus pallidipennis | Lagriinae | this study | Retained | 3695 | 35.3 | 75.8 | 89.1 | -0.139 |  |  |
| Anatolica potanini | Pimeliinae | OQ511732.1 | Retained | 3698 | 40.6 | 71.1 | 81.3 | -0.123 |  |  |
| Asbolus verrucosus | Pimeliinae | KP698408.1 | Retained | 3675 | 48.6 | 66.9 | 69 | -0.093 |  |  |
| Cnemeplatia atropos | Pimeliinae | MK692606.1 | Retained | 3710 | 33.1 | 78.1 | 92 | -0.123 |  |  |
| Idisia ornata | Pimeliinae | this study | Retained | 3697 | 38.8 | 73.8 | 84.4 | -0.131 |  |  |
| Machla sappho | Pimeliinae | MZ342778.1 | Retained | 3698 | 47.3 | 68.4 | 72.5 | -0.139 |  |  |
| Machla setosa | Pimeliinae | MZ342779.1 | Retained | 3694 | 45.7 | 68.9 | 74.6 | -0.124 |  |  |
| Pelecyphorus contortus | Pimeliinae | MZ342780.1 | Retained | 3693 | 45 | 70.3 | 76.9 | -0.137 |  |  |
| Pelecyphorus foveolatus | Pimeliinae | MZ342781.1 | Retained | 3695 | 44.1 | 70.8 | 78.2 | -0.129 |  |  |
| Philolithus actuosus | Pimeliinae | MZ342782.1 | Retained | 3696 | 43.8 | 70.6 | 77.2 | -0.123 |  |  |
| Philolithus aegrotus | Pimeliinae | MZ342784.1 | Retained | 3694 | 42.8 | 71.6 | 79.9 | -0.124 |  |  |
| Pimelia laevigata | Pimeliinae | OQ716378.1 | Retained | 3690 | 39.4 | 72 | 83.1 | -0.124 |  |  |
| Stenomorpha consobrina | Pimeliinae | MZ342785.1 | Retained | 3695 | 42.4 | 71.7 | 80.4 | -0.118 |  |  |
| Stenomorpha obovata | Pimeliinae | MZ342786.1 | Retained | 3699 | 45.7 | 69.7 | 76 | -0.136 |  |  |
| Stenosis austini | Pimeliinae | OZ334364.1 | Retained | 3711 | 39 | 72.9 | 82.6 | -0.12 |  |  |
| Promethis valgipes | Stenochiinae | MW201671.1 | Retained | 3697 | 49.3 | 66.1 | 71.5 | -0.133 |  |  |
| Strongylium kulzeri | Stenochiinae | MW802584.1 | Retained | 3693 | 44.3 | 69.1 | 77.7 | -0.128 |  |  |
| Strongylium nakanei | Stenochiinae | MW802591.1 | Retained | 3696 | 46.2 | 68.1 | 75.4 | -0.133 |  |  |
| Strongylium pinfaense | Stenochiinae | MW802585.1 | Retained | 3687 | 48 | 65.9 | 70.4 | -0.112 |  |  |
| Strongylium suspicax | Stenochiinae | JX412780.1 | Retained | 3697 | 44.6 | 68.7 | 76.5 | -0.126 |  |  |
| Alphitobius diaperinus | Tenebrioninae | MT610905.1 | Retained | 3697 | 41.7 | 70.6 | 80.6 | -0.127 |  |  |
| Latheticus oryzae | Tenebrioninae | PX331584.1 | Retained | 3691 | 44.2 | 69.1 | 77.1 | -0.137 |  |  |
| Nalassus laevioctostriatus | Tenebrioninae | KT876905.1 | Retained | 3724 | 43.1 | 70.3 | 79.4 | -0.136 |  |  |
| Plesiophthalmus longipes | Tenebrioninae | MT554374.1 | Retained | 3699 | 45.6 | 67.5 | 71.9 | -0.11 |  |  |
| Plesiophthalmus pallidicrus | Tenebrioninae | OL825706.1 | Retained | 3713 | 42.6 | 70.9 | 79.4 | -0.121 |  |  |
| Scaurus uncinus | Tenebrioninae | MK692593.1 | Retained | 3708 | 49.2 | 65.1 | 68.2 | -0.111 |  |  |
| Tenebrio molitor | Tenebrioninae | NC_024633. | Retained | 3697 | 44.9 | 69.3 | 76.3 | -0.097 |  |  |
| Tenebrio obscurus | Tenebrioninae | MG739327.1 | Retained | 3699 | 44.4 | 69.6 | 76.9 | -0.111 |  |  |
| Tribolium audax | Tenebrioninae | KJ752724.2 | Retained | 3697 | 41.3 | 71.6 | 81.5 | -0.113 |  |  |
| Tribolium castaneum | Tenebrioninae | MN913378.1 | Retained | 3696 | 44.4 | 69.4 | 76.9 | -0.126 |  |  |
| Tribolium confusum | Tenebrioninae | KP420018.1 | Retained | 3696 | 41.3 | 70.9 | 81 | -0.122 |  |  |
| Tribolium freemani | Tenebrioninae | ON303726.1 | Retained | 3696 | 42.4 | 70.4 | 79.2 | -0.12 |  |  |
| Zophobas atratus | Tenebrioninae | MK140669.1 | Retained | 3692 | 43 | 69.8 | 78.3 | -0.149 |  |  |
| Aulonogria discolora | 0.065 | -0.121 | 0.308 | -0.08 | -0.026 | 0.2259 | 5.408 | 0.0418 |  |  |
| Cerogria janthinipennis | 0.069 | -0.177 | 0.194 | -0.06 | 0.102 | 0.2206 | 5.465 | 0.0404 |  |  |
| Cerogria kikuchii | 0.054 | -0.137 | 0.184 | -0.081 | -0.064 | 0.2221 | 5.452 | 0.0407 |  |  |
| Cerogria pachycera | 0.058 | -0.127 | 0.431 | -0.036 | -0.313 | 0.2199 | 5.401 | 0.0407 |  |  |
| Cerogria popularis | 0.062 | -0.162 | 0.114 | -0.039 | 0.061 | 0.2177 | 5.46 | 0.0399 |  |  |
| Lagria hirta | 0.037 | -0.06 | -0.053 | -0.101 | 0.066 | 0.2211 | 5.465 | 0.0405 |  |  |
| Lagria nigricollis | 0.047 | -0.049 | 0.19 | -0.064 | -0.216 | 0.2071 | 5.405 | 0.0383 |  |  |
| Lagria sp. (deposited as Lagria | 0.019 | -0.078 | -0.163 | -0.072 | -0.036 | 0.2088 | 5.432 | 0.0384 |  |  |
| Lagria rufipennis | 0.023 | -0.048 | 0.005 | -0.077 | -0.007 | 0.2178 | 5.475 | 0.0398 |  |  |
| Lagria sp. (deposited as Xenoce | 0.02 | -0.078 | -0.163 | -0.073 | -0.024 | 0.2088 | 5.432 | 0.0384 |  |  |
| Crypsis chinensis | -0.004 | 0.195 | -0.651 | -0.264 | 0.774 | 0.2358 | 3.706 | 0.0636 |  |  |
| Scaphidema metallicum | -0.063 | 0.309 | -0.81 | -0.426 | 0.855 | 0.2086 | 2.165 | 0.0963 |  |  |
| Anaedus unidentatus | -0.059 | 0.127 | -0.787 | -0.257 | 0.923 | 0.2222 | 4.722 | 0.0471 |  |  |
| Anisostira rugipennis | -0.06 | -0.001 | -0.569 | -0.182 | 0.631 | 0.2007 | 4.981 | 0.0403 |  |  |
| Casnonidea terminata | -0.101 | 0.323 | -0.607 | -0.582 | 0.526 | 0.2216 | 2.702 | 0.082 |  |  |
| Chlorophila portschinski | -0.105 | 0.366 | -0.727 | -0.538 | 0.649 | 0.1882 | 2.241 | 0.084 |  |  |
| Chlorophila semenowi | -0.1 | 0.366 | -0.708 | -0.515 | 0.647 | 0.1884 | 2.088 | 0.0902 |  |  |
| Exostira schroederi | -0.067 | 0.067 | -0.725 | -0.203 | 0.679 | 0.1879 | 4.707 | 0.0399 |  |  |
| Luprops yunnanus | -0.071 | 0.231 | -0.747 | -0.311 | 0.708 | 0.1796 | 3.217 | 0.0558 |  |  |
| Spinolyprops cribricollis | -0.047 | 0.06 | -0.72 | -0.143 | 0.744 | 0.2256 | 5.577 | 0.0404 |  |  |
| Taiwanolagria merkli | -0.086 | 0.105 | -0.691 | -0.265 | 0.575 | 0.2012 | 4.537 | 0.0443 |  |  |
| Morphostenophanes sinicus | -0.059 | 0.269 | -0.647 | -0.374 | 0.51 | 0.1901 | 3.36 | 0.0566 |  |  |
| Morphostenophanes yunnanus | -0.056 | 0.364 | -0.621 | -0.523 | 0.608 | 0.1969 | 3.162 | 0.0623 |  |  |
| Eledona agricola | -0.047 | 0.09 | -0.755 | -0.283 | 0.805 | 0.1871 | 4.9 | 0.0382 |  |  |
| Borboresthes tibialis | -0.04 | 0.203 | -0.603 | -0.326 | 0.363 | 0.156 | 5.378 | 0.029 |  |  |
| Cteniopinus hypocrita | -0.027 | 0.244 | -0.659 | -0.368 | 0.652 | 0.1492 | 4.99 | 0.0299 |  |  |
| Cteniopinus ruber | -0.035 | 0.289 | -0.704 | -0.394 | 0.709 | 0.1499 | 3.686 | 0.0407 |  |  |
| Gonodera luperus | -0.031 | 0.238 | -0.417 | -0.396 | 0.354 | 0.1515 | 3.797 | 0.0399 |  |  |
| Prionychus ater | -0.042 | 0.35 | -0.751 | -0.434 | 0.688 | 0.1499 | 4.351 | 0.0345 |  |  |
| Pseudocistela ceramboides | -0.035 | 0.326 | -0.593 | -0.444 | 0.612 | 0.1523 | 3.381 | 0.0451 |  |  |
| Blaps chinensis | -0.073 | 0.392 | -0.857 | -0.5 | 0.742 | 0.141 | 3.072 | 0.0459 |  |  |
| Blaps garzica | -0.059 | 0.226 | -0.655 | -0.4 | 0.529 | 0.142 | 3.737 | 0.038 |  |  |
| Blaps rhynchoptera | -0.053 | 0.188 | -0.612 | -0.376 | 0.496 | 0.1434 | 4.515 | 0.0318 |  |  |
| Gonocephalum coriaceum | -0.027 | 0.22 | -0.692 | -0.28 | 0.721 | 0.1309 | 3.729 | 0.0351 |  |  |
| Gonocephalum kochi | -0.039 | 0.158 | -0.62 | -0.289 | 0.603 | 0.1335 | 3.803 | 0.0351 |  |  |
| Heterotarsus carinula | -0.031 | 0.191 | -0.49 | -0.286 | 0.459 | 0.1367 | 4.814 | 0.0284 |  |  |
| Heterotarsus inflatus | -0.038 | 0.131 | -0.692 | -0.367 | 0.745 | 0.1474 | 3.966 | 0.0372 |  |  |
| Melanesthes exilidentata | -0.038 | 0.139 | -0.62 | -0.245 | 0.704 | 0.134 | 4.723 | 0.0284 |  |  |
| Myladina unguiculina | -0.044 | 0.209 | -0.565 | -0.331 | 0.593 |  |  |  |  |  |
| Opatrum sabulosum | -0.048 | 0.181 | -0.688 | -0.321 | 0.821 | 0.1335 | 4.466 | 0.0299 |  |  |
| Opatrum subaratum | -0.037 | 0.118 | -0.669 | -0.291 | 0.711 | 0.1381 | 4.473 | 0.0309 |  |  |
| Pedinus strigosus | -0.041 | 0.202 | -0.62 | -0.289 | 0.591 | 0.1373 | 5.227 | 0.0263 |  |  |
| Ceropria sulcifrons | -0.031 | 0.164 | -0.599 | -0.367 | 0.754 | 0.155 | 4.531 | 0.0342 |  |  |
| Diaperis boleti | -0.063 | 0.155 | -0.785 | -0.303 | 0.8 | 0.1569 | 2.903 | 0.0541 |  |  |
| Oochrotus unicolor | -0.064 | 0.25 | -0.723 | -0.392 | 0.809 | 0.146 | 2.204 | 0.0662 |  |  |
| Phaleria cadaverina | -0.02 | 0.131 | -0.678 | -0.289 | 0.691 | 0.1406 | 5.553 | 0.0253 |  |  |
| Ulomoides dermestoides | -0.077 | 0.211 | -0.821 | -0.412 | 0.839 | 0.1475 | 2.225 | 0.0663 |  |  |
| Centorus elongatus | -0.043 | 0.206 | -0.761 | -0.272 | 0.752 | 0.1264 | 3.534 | 0.0358 |  |  |
| Micropedinus pallidipennis | -0.006 | 0.063 | -0.714 | -0.207 | 0.789 | 0.128 | 5.512 | 0.0232 |  |  |
| Anatolica potanini | -0.048 | 0.151 | -0.646 | -0.249 | 0.717 | 0.1341 | 4.58 | 0.0293 |  |  |
| Asbolus verrucosus | -0.096 | 0.436 | -0.78 | -0.516 | 0.75 |  |  |  |  |  |
| Cnemeplatia atropos | -0.011 | -0.024 | -0.694 | -0.014 | 0.627 |  |  |  |  |  |
| Idisia ornata | -0.042 | 0.077 | -0.687 | -0.198 | 0.773 |  |  |  |  |  |
| Machla sappho | -0.07 | 0.221 | -0.683 | -0.416 | 0.701 |  |  |  |  |  |
| Machla setosa | -0.093 | 0.202 | -0.749 | -0.317 | 0.813 |  |  |  |  |  |
| Pelecyphorus contortus | -0.064 | 0.099 | -0.643 | -0.222 | 0.636 |  |  |  |  |  |
| Pelecyphorus foveolatus | -0.066 | 0.119 | -0.657 | -0.213 | 0.657 |  |  |  |  |  |
| Philolithus actuosus | -0.056 | 0.191 | -0.633 | -0.293 | 0.584 |  |  |  |  |  |
| Philolithus aegrotus | -0.047 | 0.203 | -0.692 | -0.322 | 0.748 |  |  |  |  |  |
| Pimelia laevigata | -0.069 | 0.224 | -0.7 | -0.32 | 0.675 |  |  |  |  |  |
| Stenomorpha consobrina | -0.065 | 0.163 | -0.683 | -0.235 | 0.682 |  |  |  |  |  |
| Stenomorpha obovata | -0.066 | 0.161 | -0.666 | -0.324 | 0.733 |  |  |  |  |  |
| Stenosis austini | -0.052 | 0.184 | -0.77 | -0.251 | 0.692 |  |  |  |  |  |
| Promethis valgipes | -0.062 | 0.328 | -0.551 | -0.561 | 0.495 | 0.1496 | 3.219 | 0.0465 |  |  |
| Strongylium kulzeri | -0.048 | 0.26 | -0.687 | -0.413 | 0.681 | 0.1514 | 3.317 | 0.0456 |  |  |
| Strongylium nakanei | -0.077 | 0.299 | -0.753 | -0.501 | 0.641 | 0.1433 | 2.282 | 0.0628 |  |  |
| Strongylium pinfaense | -0.093 | 0.473 | -0.872 | -0.563 | 0.815 | 0.1515 | 2.37 | 0.0639 |  |  |
| Strongylium suspicax | -0.041 | 0.308 | -0.683 | -0.487 | 0.717 | 0.1438 | 3.046 | 0.0472 |  |  |
| Alphitobius diaperinus | -0.062 | 0.187 | -0.687 | -0.381 | 0.683 | 0.139 | 3.011 | 0.0462 |  |  |
| Latheticus oryzae | -0.066 | 0.235 | -0.826 | -0.417 | 0.81 | 0.1544 | 2.605 | 0.0593 |  |  |
| Nalassus laevioctostriatus | -0.052 | 0.128 | -0.678 | -0.293 | 0.713 | 0.1296 | 4.613 | 0.0281 |  |  |
| Plesiophthalmus longipes | -0.088 | 0.411 | -0.804 | -0.523 | 0.757 | 0.1461 | 1.702 | 0.0859 |  |  |
| Plesiophthalmus pallidicrus | -0.064 | 0.249 | -0.742 | -0.377 | 0.755 | 0.144 | 2.329 | 0.0618 |  |  |
| Scaurus uncinus | -0.084 | 0.448 | -0.73 | -0.597 | 0.834 | 0.1528 | 1.899 | 0.0805 |  |  |
| Tenebrio molitor | -0.08 | 0.414 | -0.692 | -0.525 | 0.624 | 0.1483 | 2.167 | 0.0684 |  |  |
| Tenebrio obscurus | -0.064 | 0.34 | -0.64 | -0.499 | 0.592 | 0.1486 | 3.264 | 0.0455 |  |  |
| Tribolium audax | -0.059 | 0.191 | -0.624 | -0.265 | 0.596 | 0.1503 | 3.456 | 0.0435 |  |  |
| Tribolium castaneum | -0.069 | 0.179 | -0.684 | -0.265 | 0.702 | 0.1504 | 3.004 | 0.0501 |  |  |
| Tribolium confusum | -0.058 | 0.2 | -0.77 | -0.283 | 0.767 | 0.1481 | 3.288 | 0.045 |  |  |
| Tribolium freemani | -0.08 | 0.15 | -0.7 | -0.213 | 0.676 | 0.1492 | 3.939 | 0.0379 |  |  |
| Zophobas atratus | -0.059 | 0.135 | -0.778 | -0.375 | 0.742 | 0.1382 | 3.154 | 0.0438 |  |  |
| cox1 | 0.0172 | 0.01305 | 0.0226 | 0.01982 | 47.85 | 4.07E-11 |  |  |  |  |
| cox2 | 0.02582 | 0.0222 | 0.03007 | 0.02777 | 10.8 | 0.00451 |  |  |  |  |
| atp8 | 0.0296 | 0.02884 | 0.03119 | 0.02965 | 0.44 | 0.803 |  |  |  |  |
| atp6 | 0.03583 | 0.03187 | 0.04659 | 0.03571 | 17.13 | 0.000191 |  |  |  |  |
| cox3 | 0.03486 | 0.03019 | 0.04626 | 0.03492 | 21.23 | 0.0000246 |  |  |  |  |
| nd3 | 0.04557 | 0.04258 | 0.05703 | 0.04574 | 6.46 | 0.0395 |  |  |  |  |
| nd5 | 0.02554 | 0.02498 | 0.02753 | 0.02517 | 4.51 | 0.105 |  |  |  |  |
| nd4 | 0.02354 | 0.02318 | 0.0244 | 0.02356 | 0.78 | 0.676 |  |  |  |  |
| nd4l | 0.02755 | 0.02507 | 0.03608 | 0.0271 | 8.36 | 0.0153 |  |  |  |  |
| nd6 | 0.05066 | 0.04957 | 0.06079 | 0.04819 | 8.01 | 0.0182 |  |  |  |  |
| cytb | 0.03935 | 0.03549 | 0.05264 | 0.03787 | 31.34 | 1.57E-07 |  |  |  |  |
| nd1 | 0.0228 | 0.02043 | 0.02574 | 0.02383 | 11.43 | 0.00329 |  |  |  |  |
| nd2 | 0.05509 | 0.05229 | 0.06455 | 0.05498 | 10.6 | 0.005 |  |  |  |  |
| **Dataset** | **Model** | **lnL** | **omega** | **LRT** |  |  |  |  |  |  |
| 42 taxa | M0 (one ratio) | -257669.777 | 0.0552 |  |  |  |  |  |  |  |
| 42 taxa | Two-ratio (all long-branch lin | -257646.276 | background 0.0508; long 0.0594 | vs M0: 2dlnL = 47.00, df = 1, P = 7.1e-12 |  |  |  |  |  |  |
| 42 taxa | Three-ratio | -257581.875 | background 0.0510; Lagria-Cerogria 0.0467; other long 0. | vs two-ratio: 2dlnL = 128.80, df = 1, P = 7.5e-30 |  |  |  |  |  |  |
| 42 taxa | Branch-site A vs null, foregro | -251454.302 / -251454.302 | foreground omega2 = 1.00; class 2a+2b = 6.9% | 2dlnL = 0.00 |  |  |  |  |  |  |
| 42 taxa | Branch-site A vs null, foregro | -251193.427 / -251193.427 | foreground omega2 = 1.00; class 2a+2b = 8.5% | 2dlnL = 0.00 |  |  |  |  |  |  |
| 81 taxa | M0 (one ratio) | -444522.251 | 0.0495 |  |  |  |  |  |  |  |
| 81 taxa | Two-ratio (all long-branch lin | -444315.872 | background 0.0449; long 0.0650 | vs M0: 2dlnL = 412.76, df = 1, P = 9.2e-92 |  |  |  |  |  |  |
| 81 taxa | Three-ratio | -444254.415 | background 0.0449; Lagria-Cerogria 0.0514; other long 0. | vs two-ratio: 2dlnL = 122.91, df = 1, P = 1.5e-28 |  |  |  |  |  |  |
| Topology sensitivity (42 taxa). AA-topology rows: branch lengths fixed at GY+F3X4 estimates (fix_blength = 2). RY-topology rows: branch lengths estimated by codeml (fix_blength = 1), as in the main 42-taxon analysis above; run on the authors' computer (about 1 h 15 min per model). |  |  |  |  |  |  |  |  |  |  |
| Dataset / to | Model | lnL | omega | LRT |  |  |  |  |  |  |
| 42 taxa, AA | M0 | -257669.778 | 0.0553 |  |  |  |  |  |  |  |
| 42 taxa, AA | Two-ratio | -257657.139 | background 0.0526; long 0.0572 | vs M0: 2dlnL = 25.28, P = 5.0e-7 |  |  |  |  |  |  |
| 42 taxa, AA | Three-ratio | -257626.854 | background 0.0526; Lagria-Cerogria 0.0511; other long 0. | vs two-ratio: 2dlnL = 60.57, P = 7.1e-15 |  |  |  |  |  |  |
| 42 taxa, RY- | M0 | -257871.786 | 0.0547 |  |  |  |  |  |  |  |
| 42 taxa, RY- | Two-ratio | -257855.595 | background 0.0510; long 0.0581 | vs M0: 2dlnL = 32.38, df = 1, P = 1.3e-8 |  |  |  |  |  |  |
| 42 taxa, RY- | Three-ratio | -257804.122 | background 0.0511; Lagria-Cerogria 0.0469; other long 0. | vs two-ratio: 2dlnL = 102.95, df = 1, P = 3.4e-24; vs M0: 2dlnL = 135.33, df = 2, P = 4.1e-30 |  |  |  |  |  |  |

**Note**
J3/N3: third codon positions of genes on the J (majority) and N (minority) strands.
dN, dS: yn00 (Yang & Nielsen 2000) pairwise estimates, mean over three pimeliine references (Stenomorpha obovata, Pimelia laevigata, Idisia ornata); dS values are saturated (>1.5) and are not interpreted.
codeml (PAML 4.10): 42 taxa (24 long-branch + 18 representatives), concatenated 13 PCGs (3,817 codons), F3x4, AA ML topology; branch lengths estimated by codeml (starting values from IQ-TREE GY+F3X4). Gene-wise analyses used branch lengths fixed to per-gene GY+F3X4 estimates.
24 GenBank records without gene annotation were annotated by protein similarity searches against annotated tenebrionid references.
81-taxon models: all ingroup taxa, branch lengths estimated by codeml from scratch (run locally by the authors; PAML 4.10, icode = 4, F3x4).

**Table S4.**
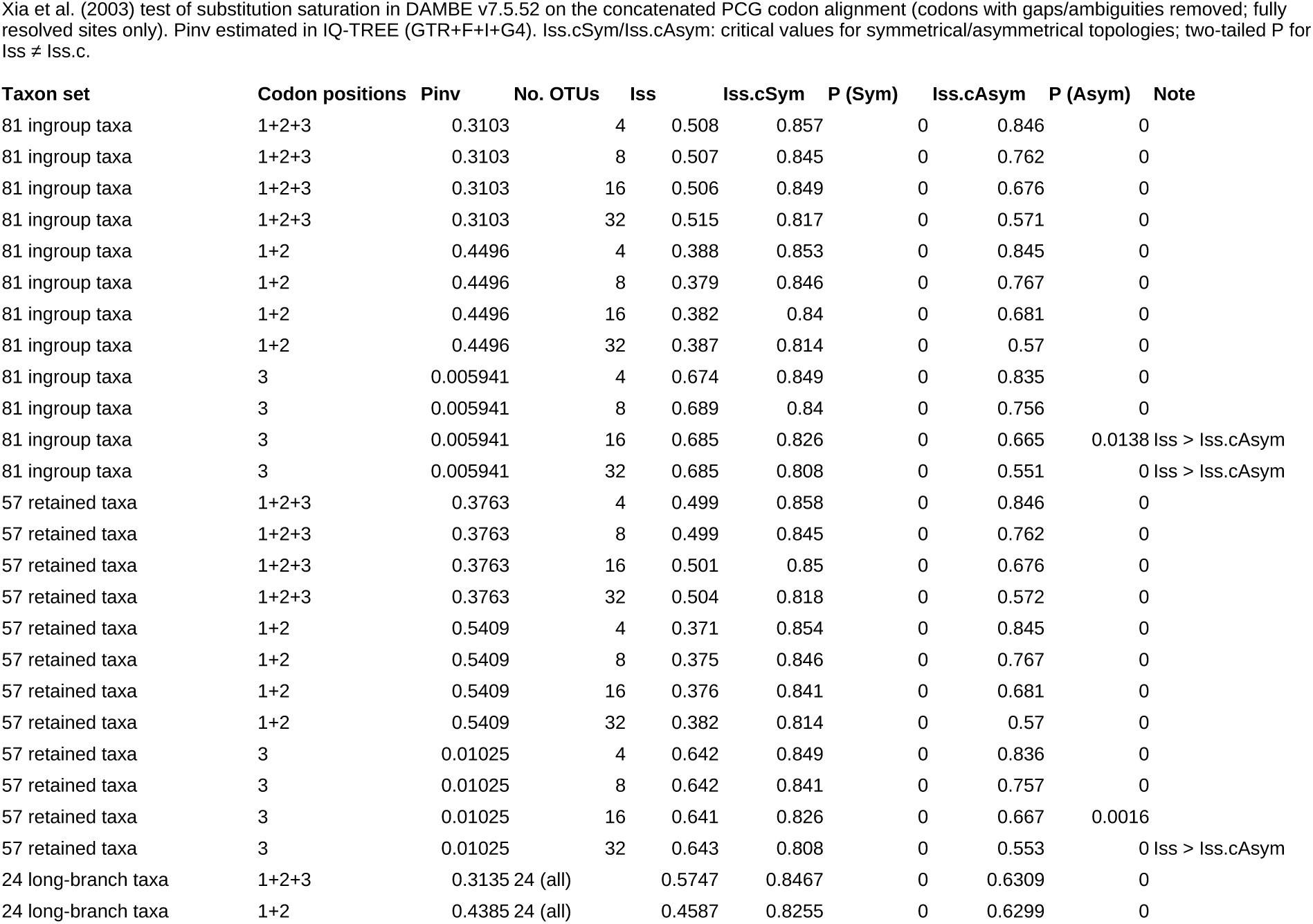
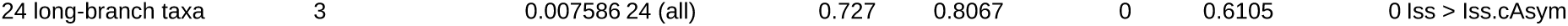
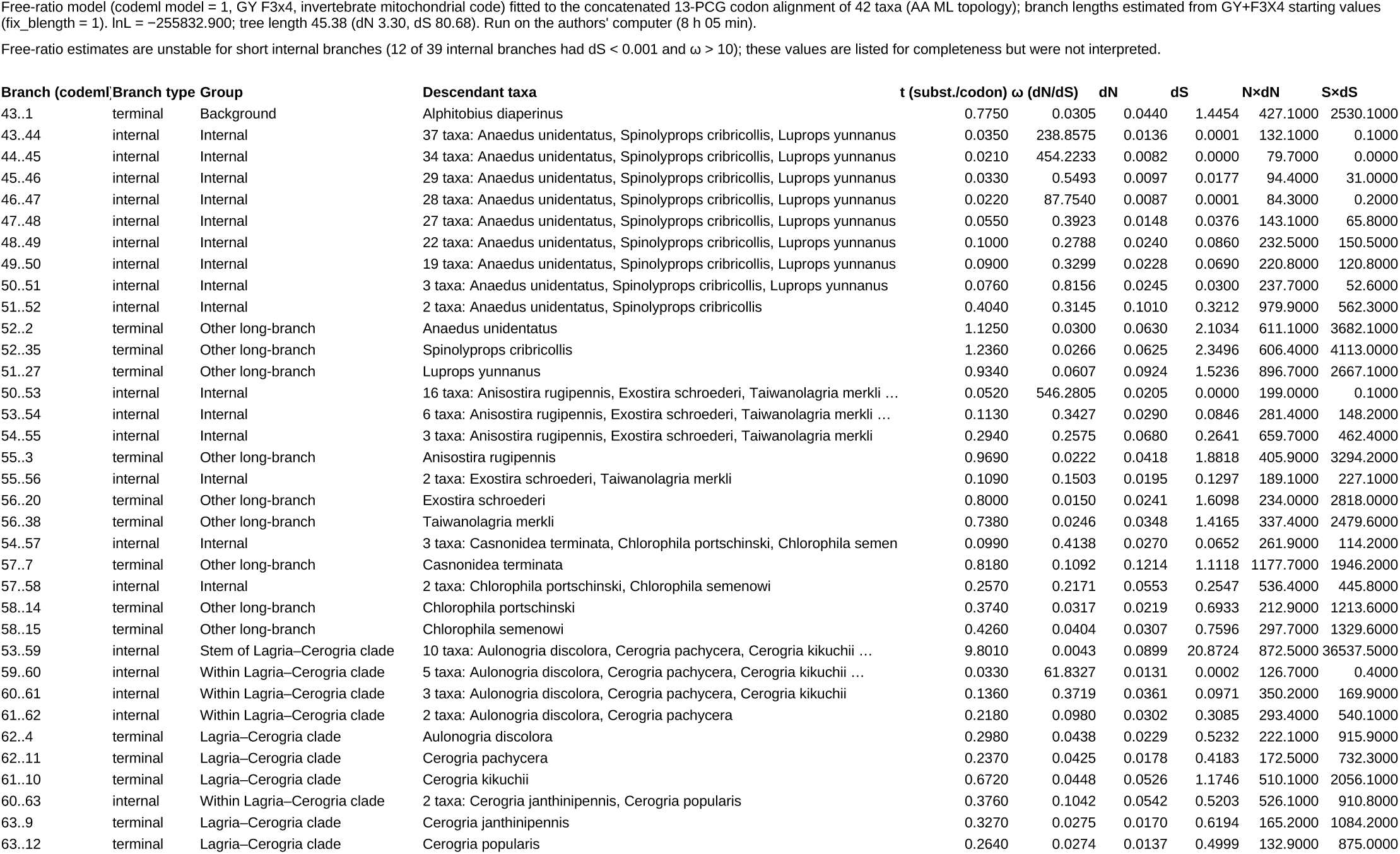
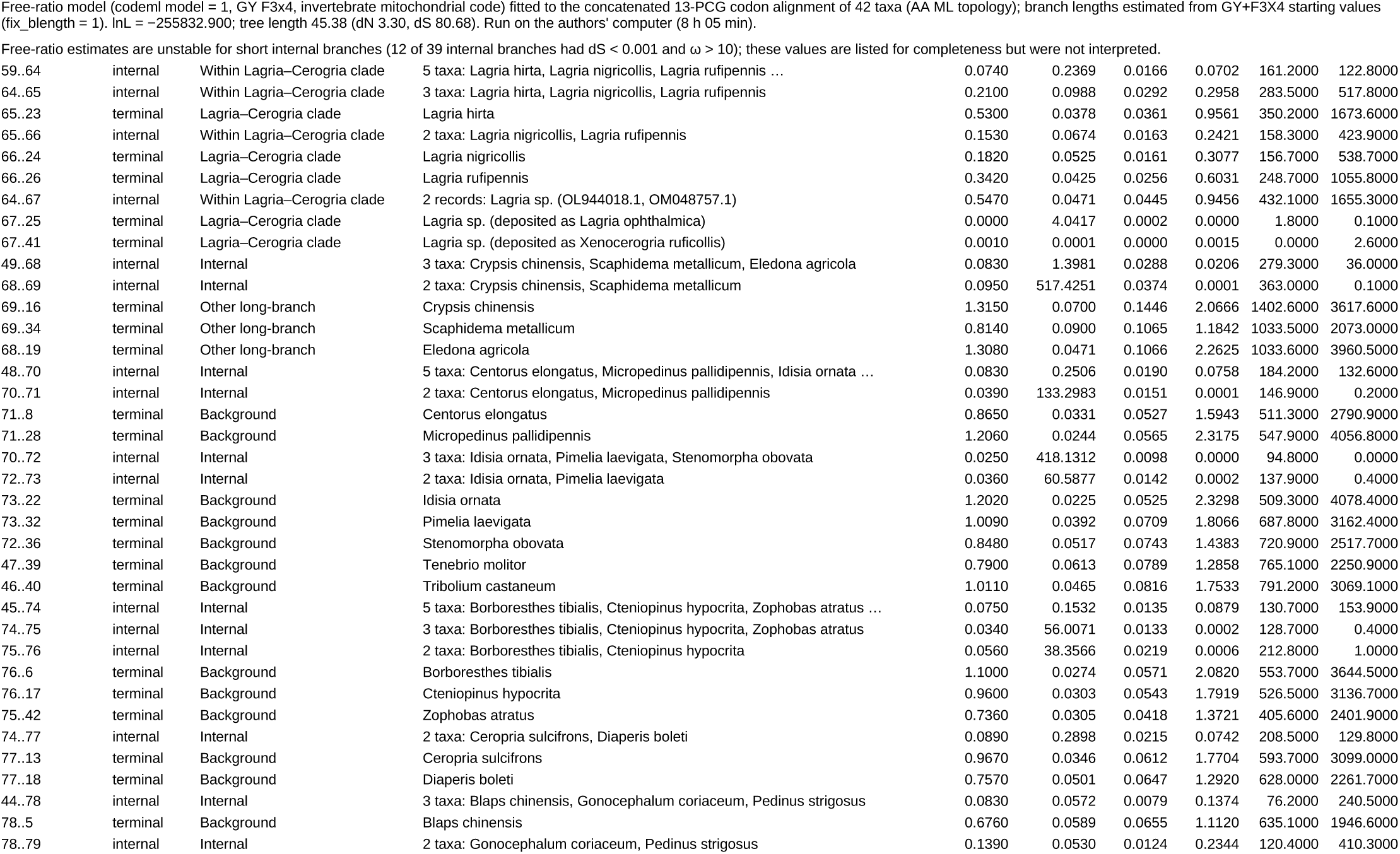
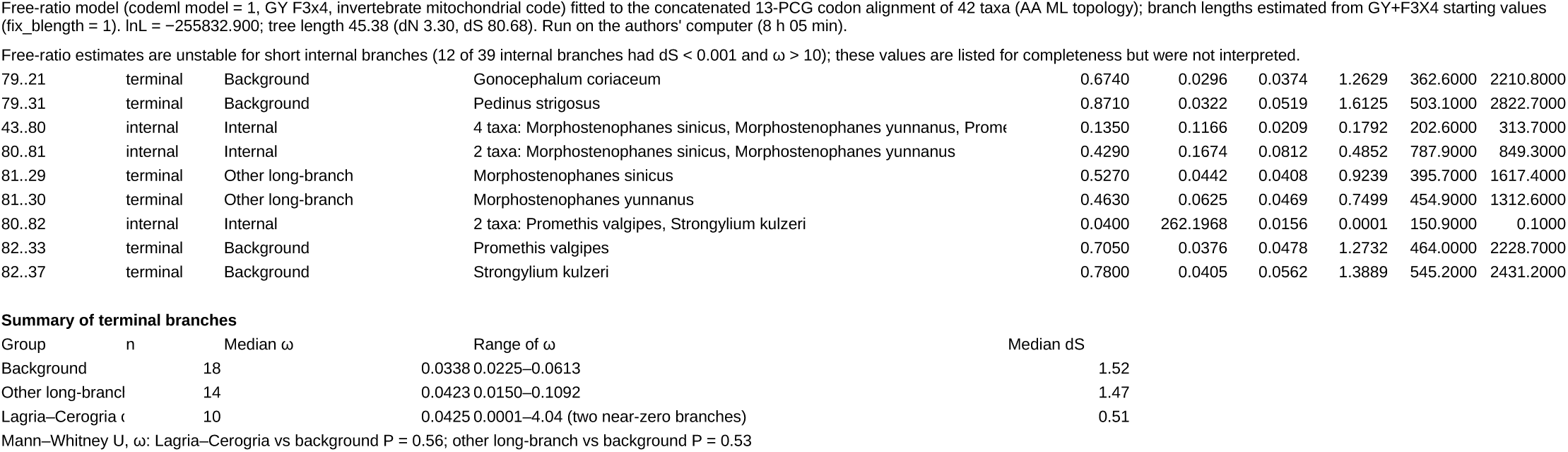
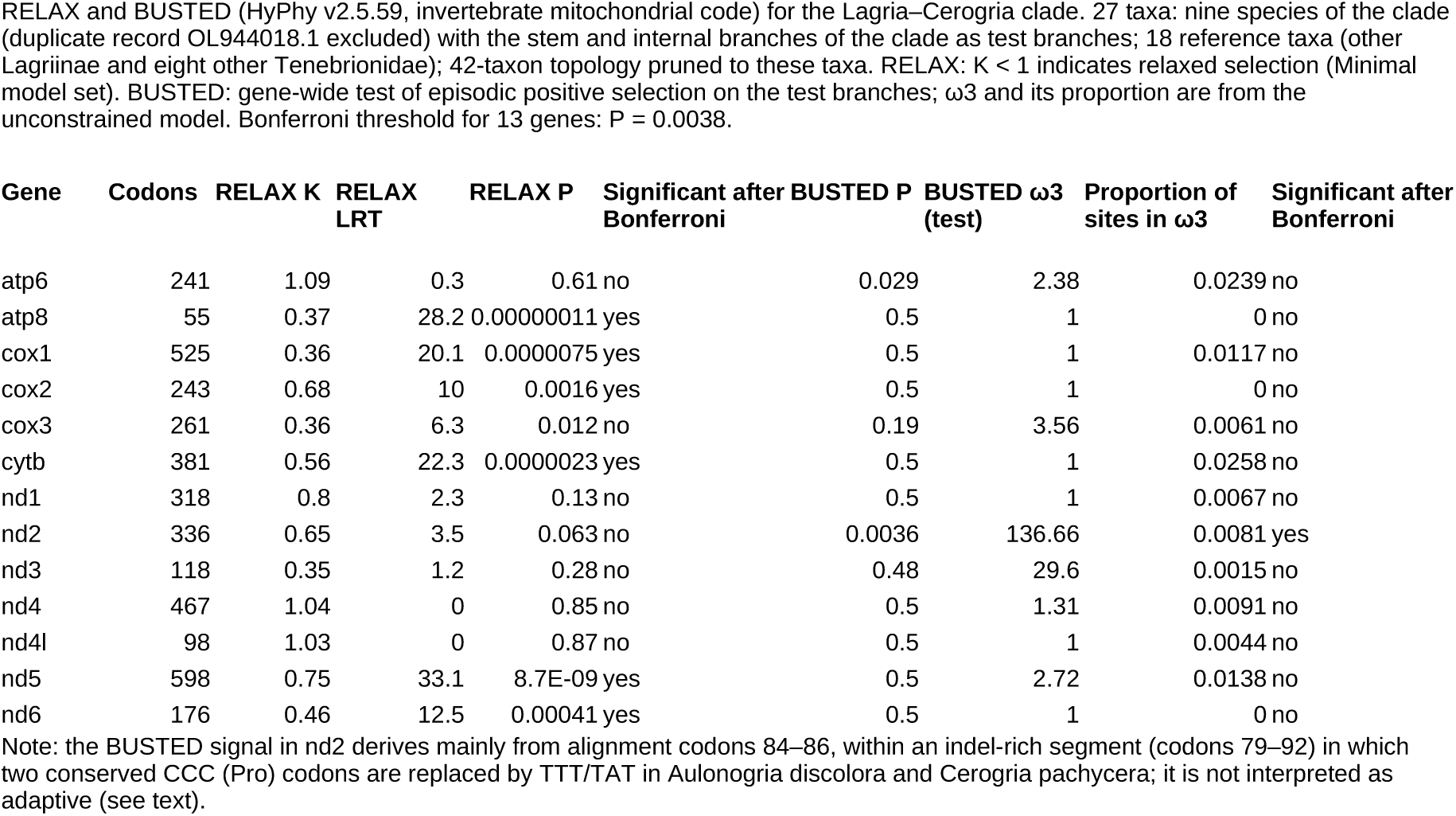
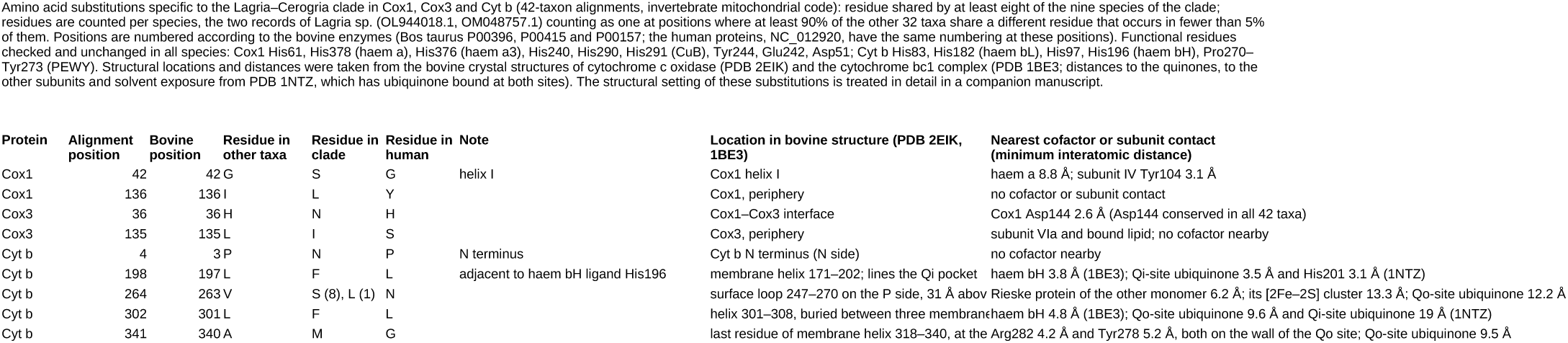
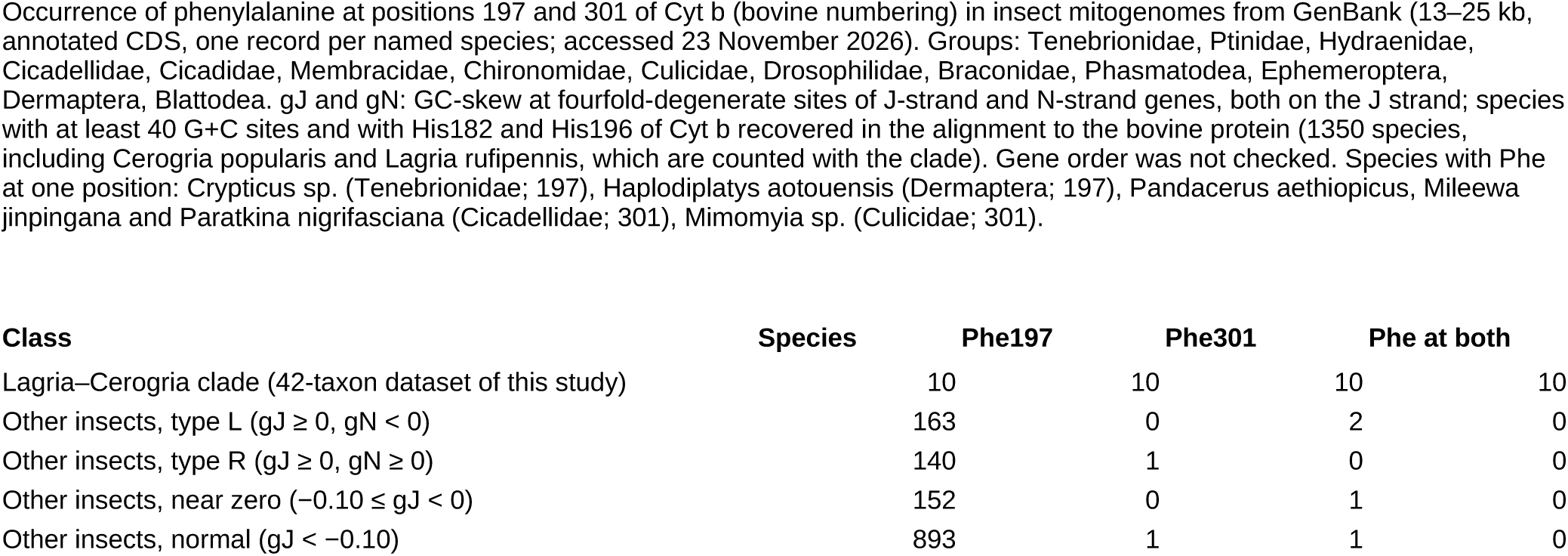
Codon usage, strand skews and evolutionary rates of the 81 ingroup mitogenomes, with gene-wise and concatenated codeml results for the 42- and 81-taxon datasets, branch-specific *ω*, *d*_N_ and *d*_S_ from the free-ratio model (42 taxa), RELAX and BUSTED results for the *Lagria*–*Cerogria* clade (27 taxa), clade-specific amino acid substitutions in Cox1, Cox3 and Cyt b with their positions in the bovine structures, a survey of Cyt b positions 197 and 301 in other insects, and results of Xia’s test of substitution saturation.

**Table S5.**
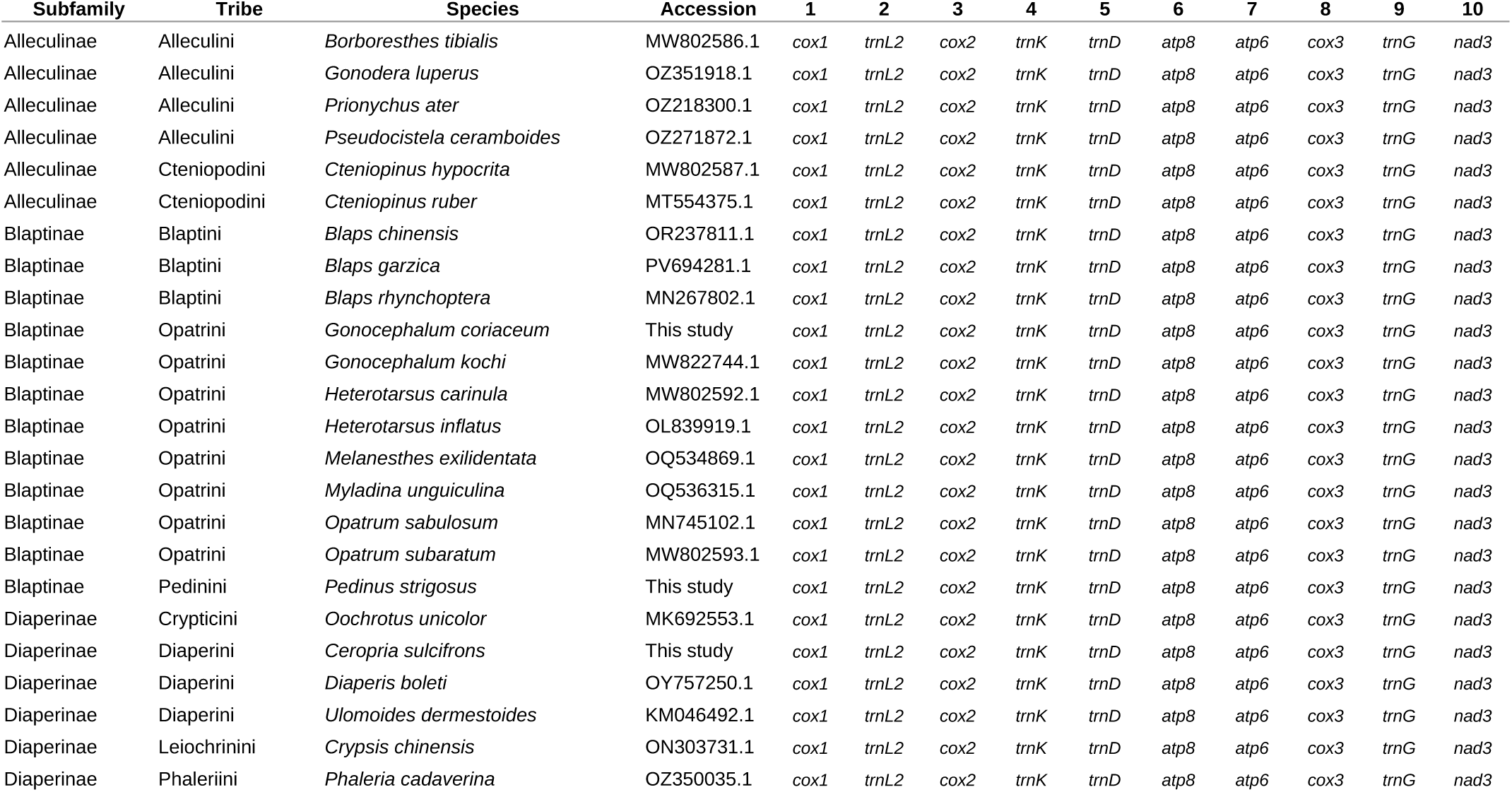
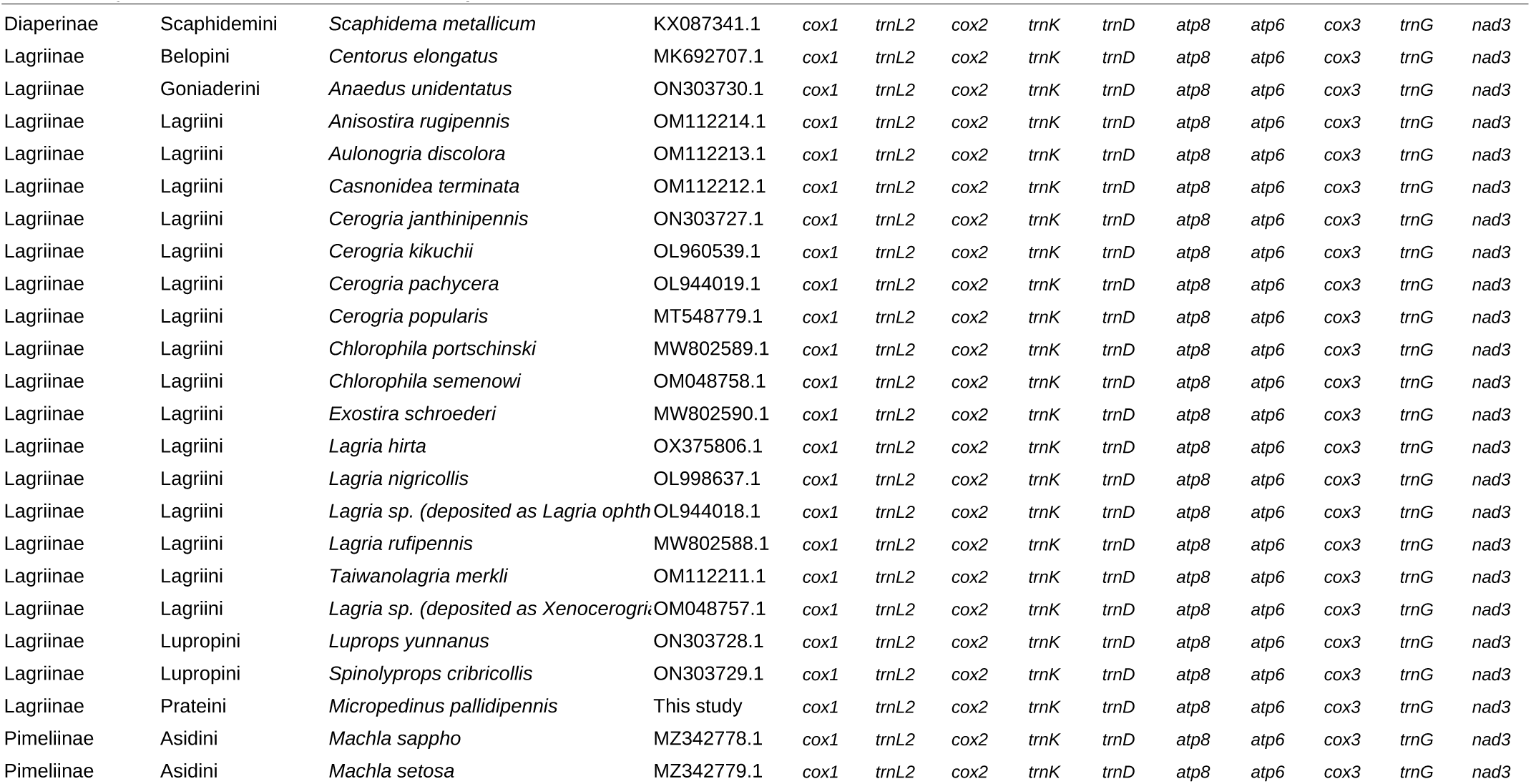
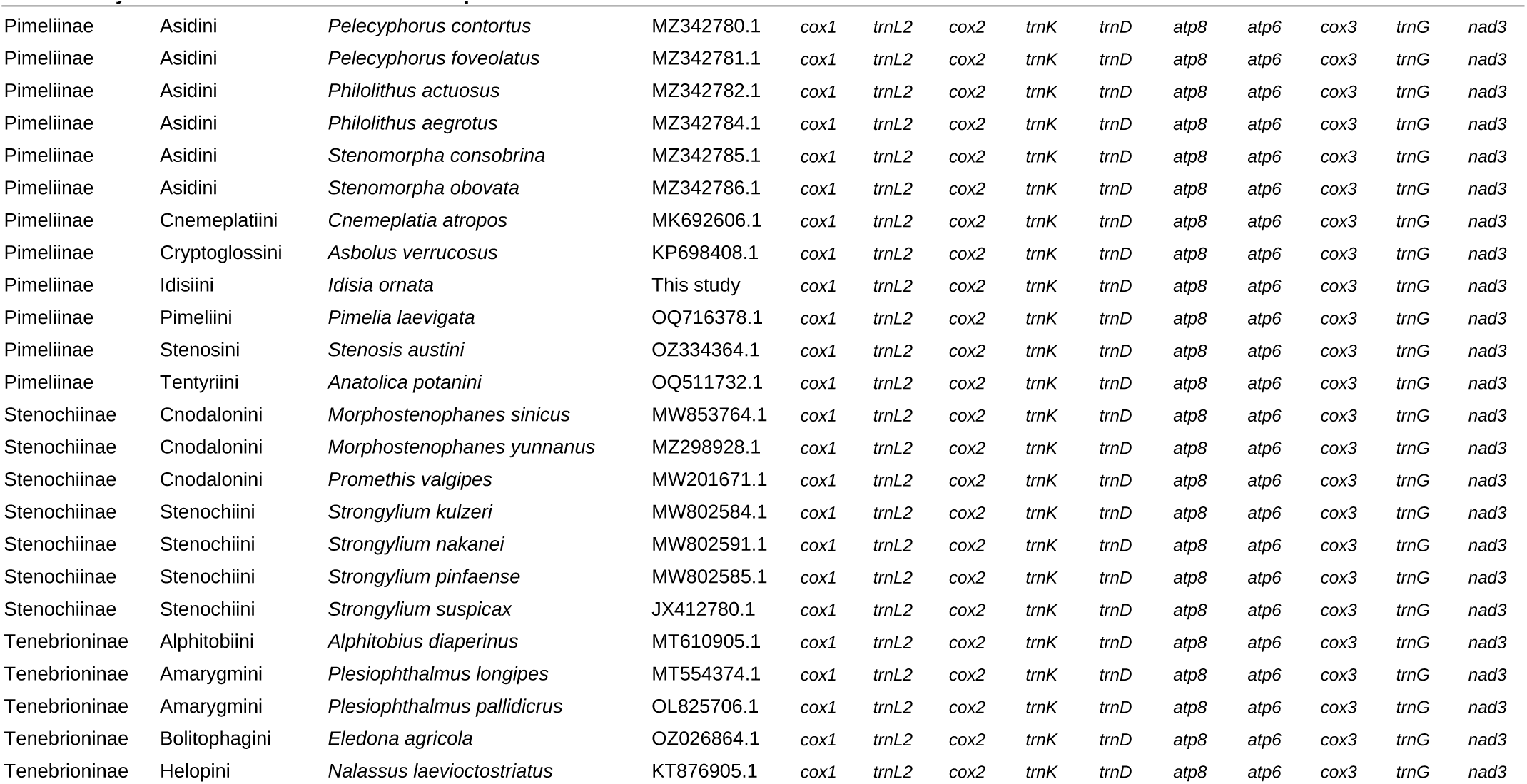
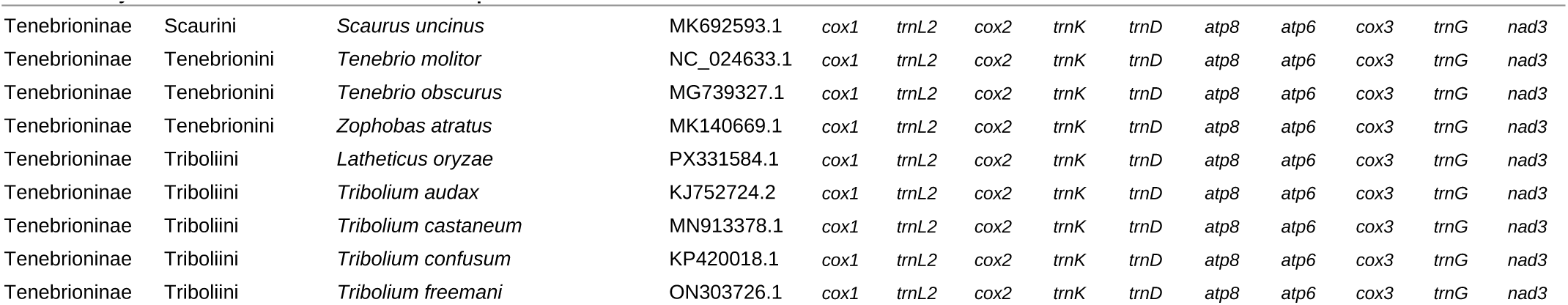
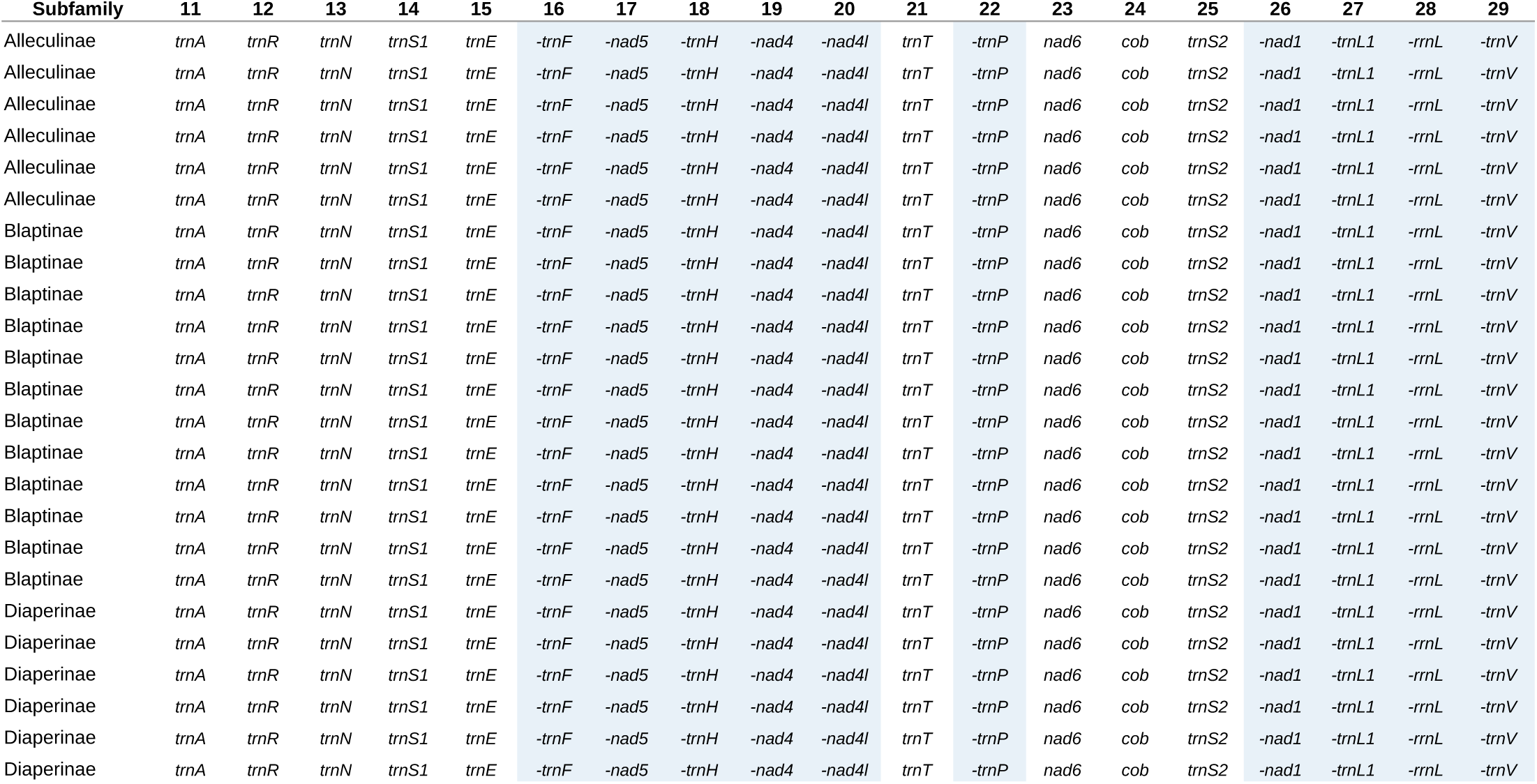
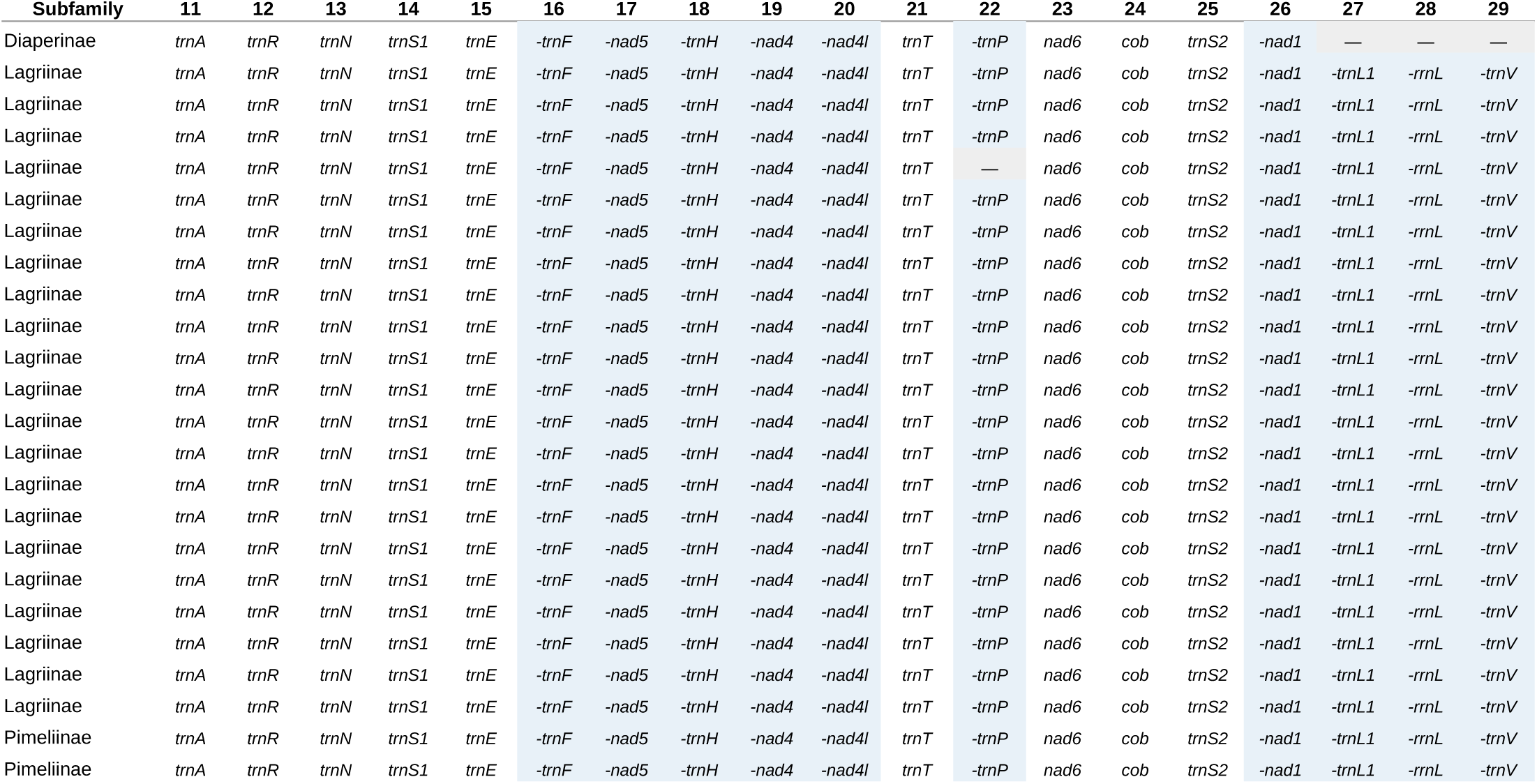
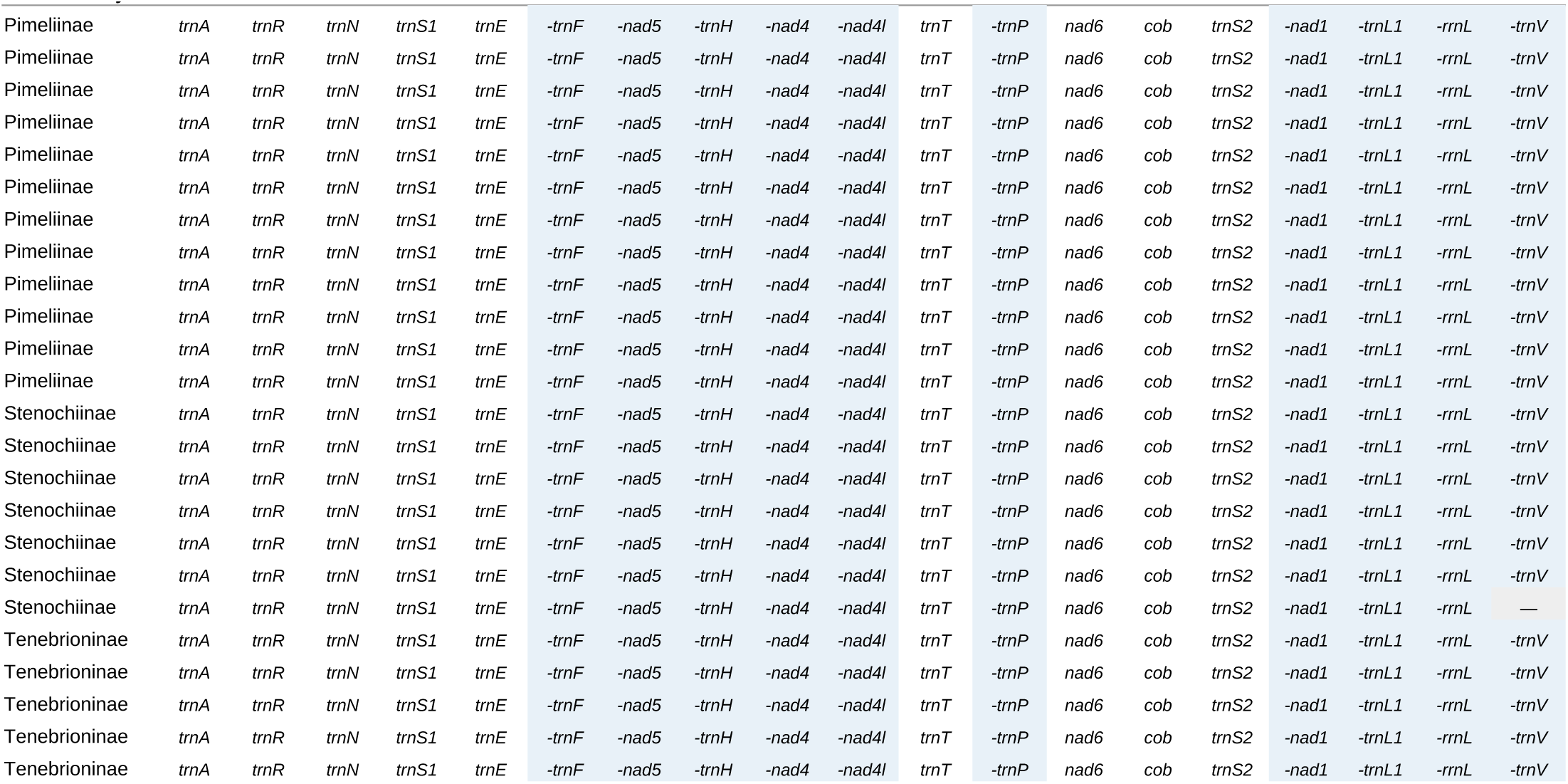
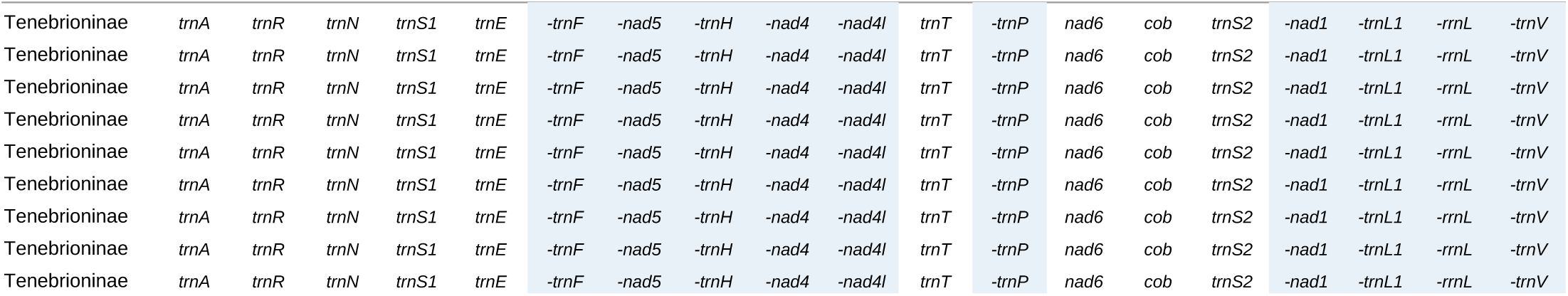
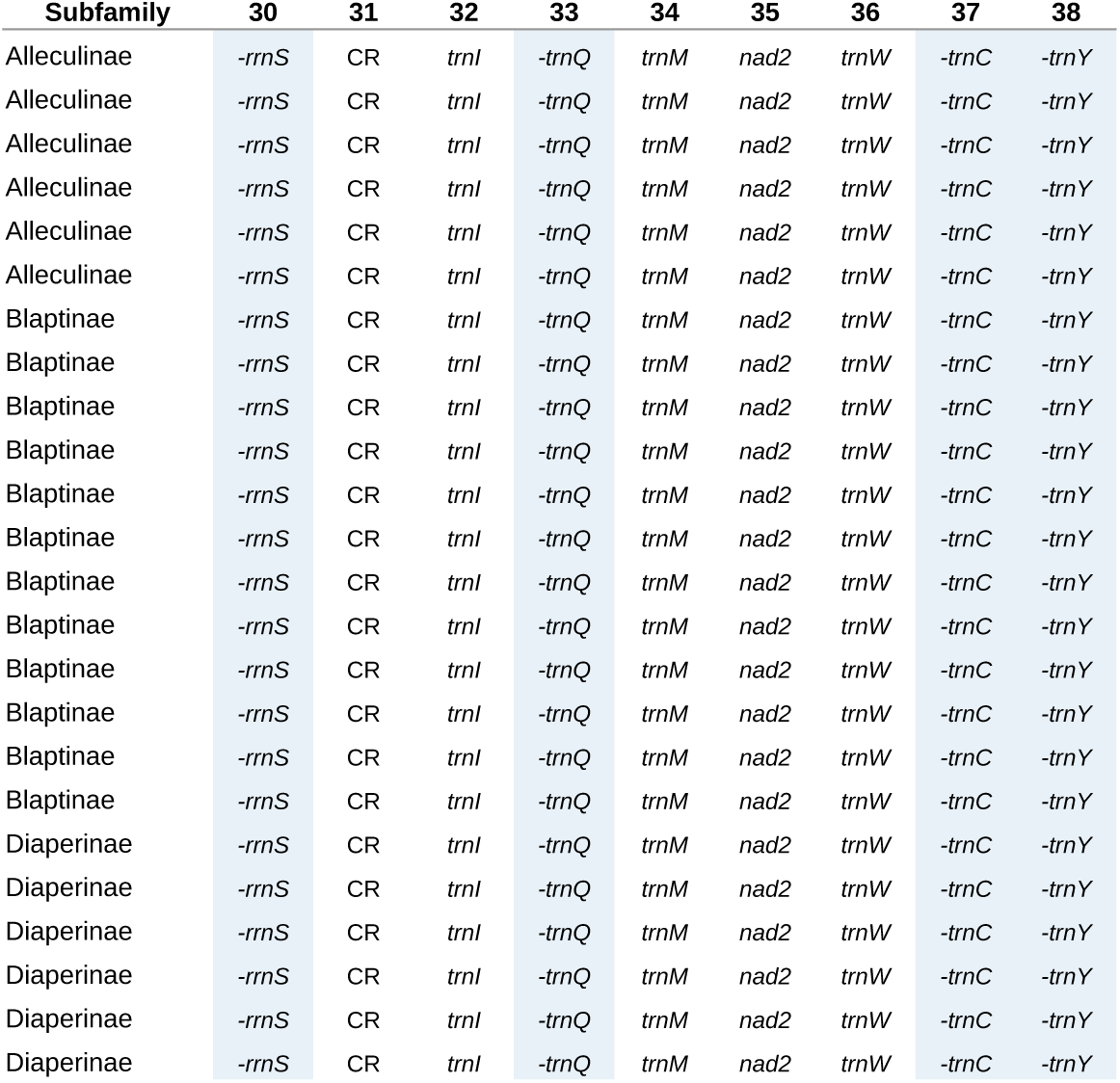
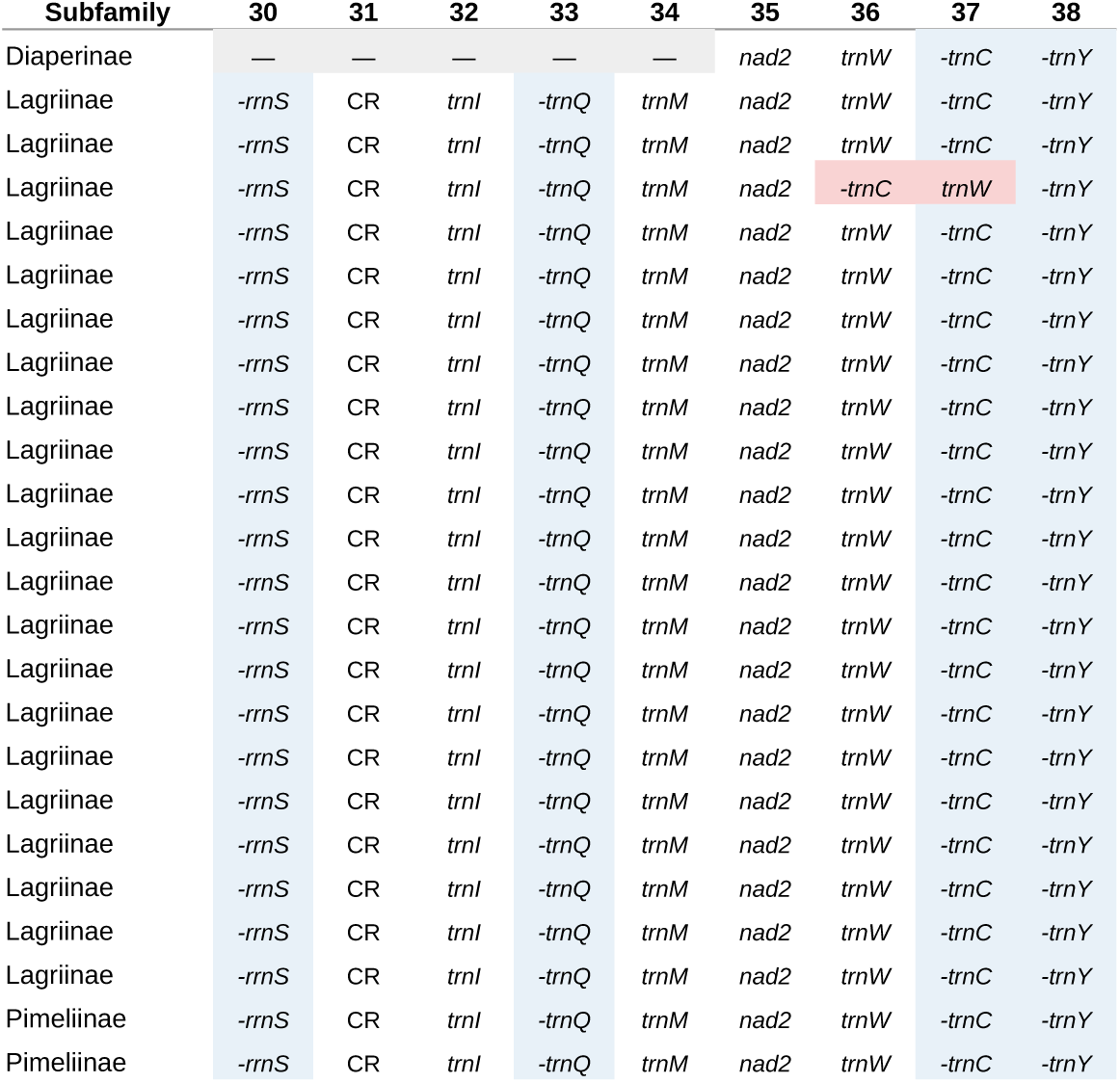
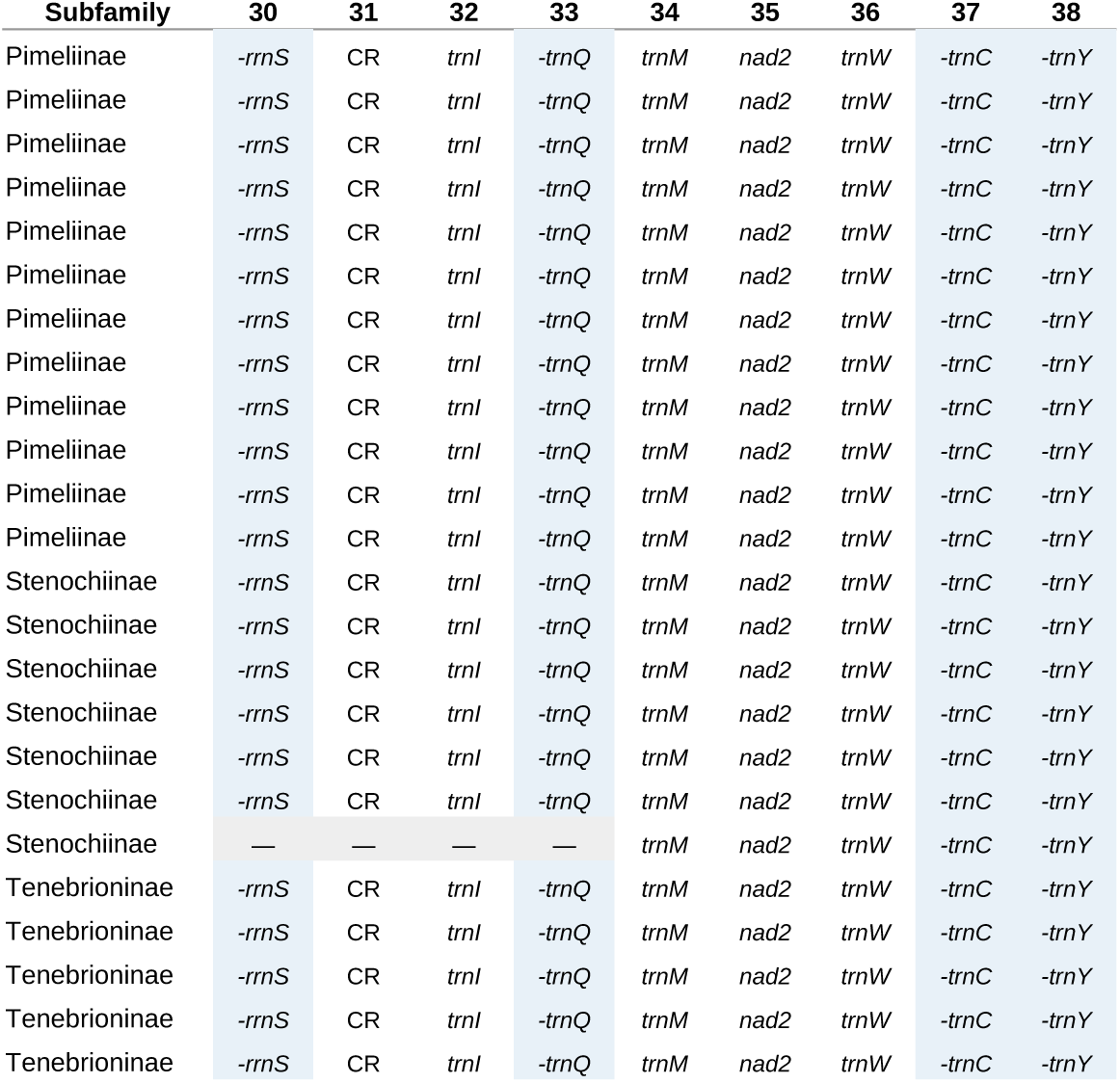
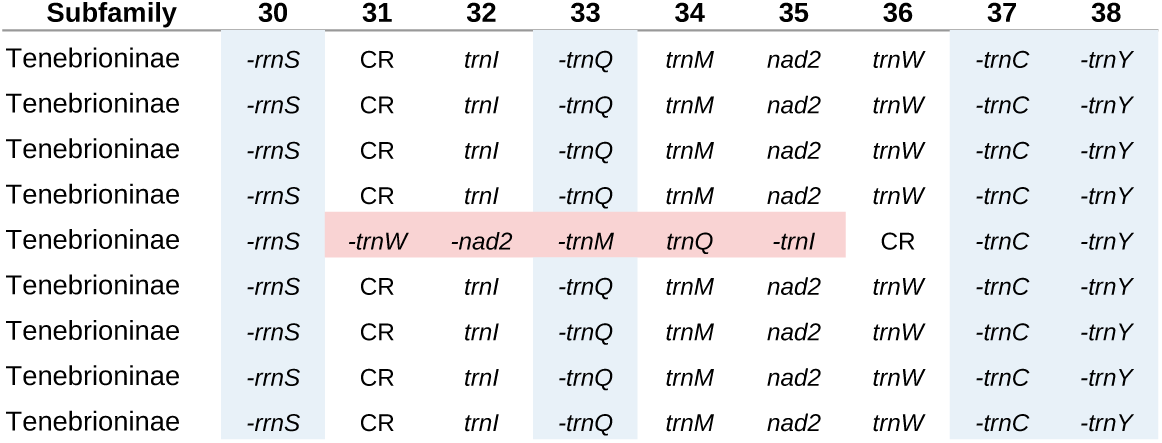
Gene order of the 81 ingroup mitogenomes, read from *cox1* on the majority strand. Genes on the minority (N) strand are prefixed with a minus sign; departures from the ancestral insect arrangement and genes absent from a record are marked. Control-region lengths are given in Table S6.

**Table S6.**
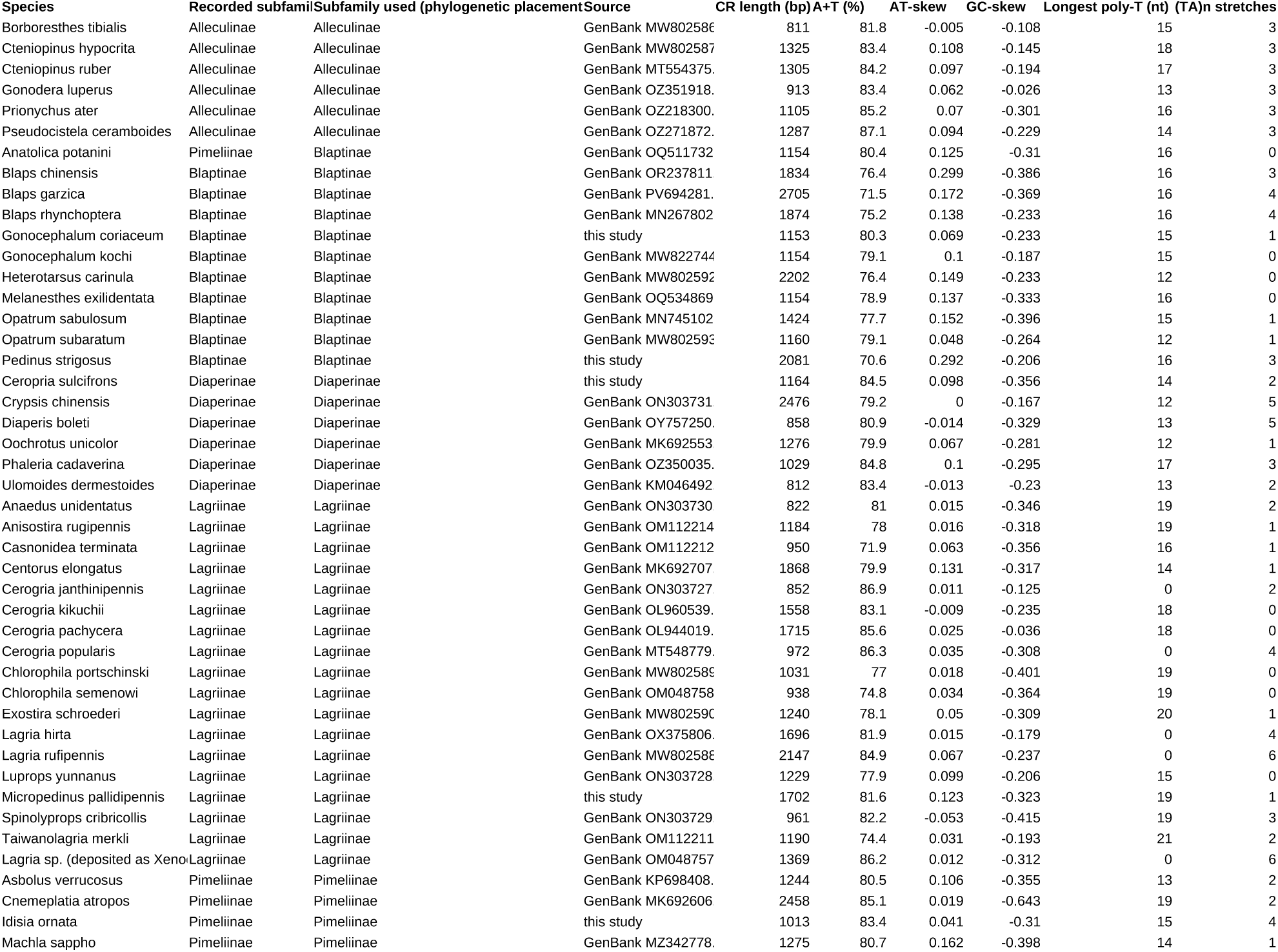
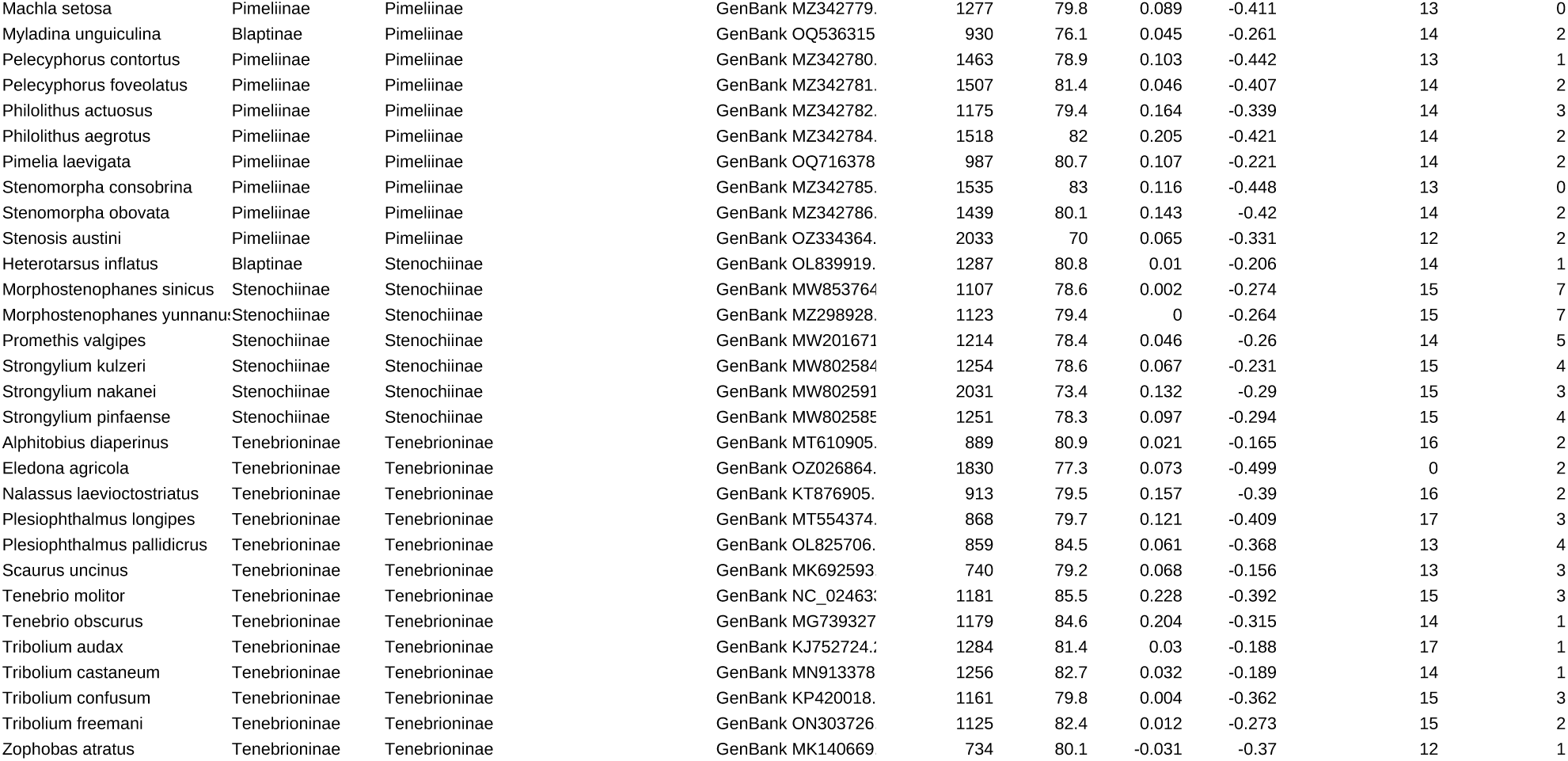
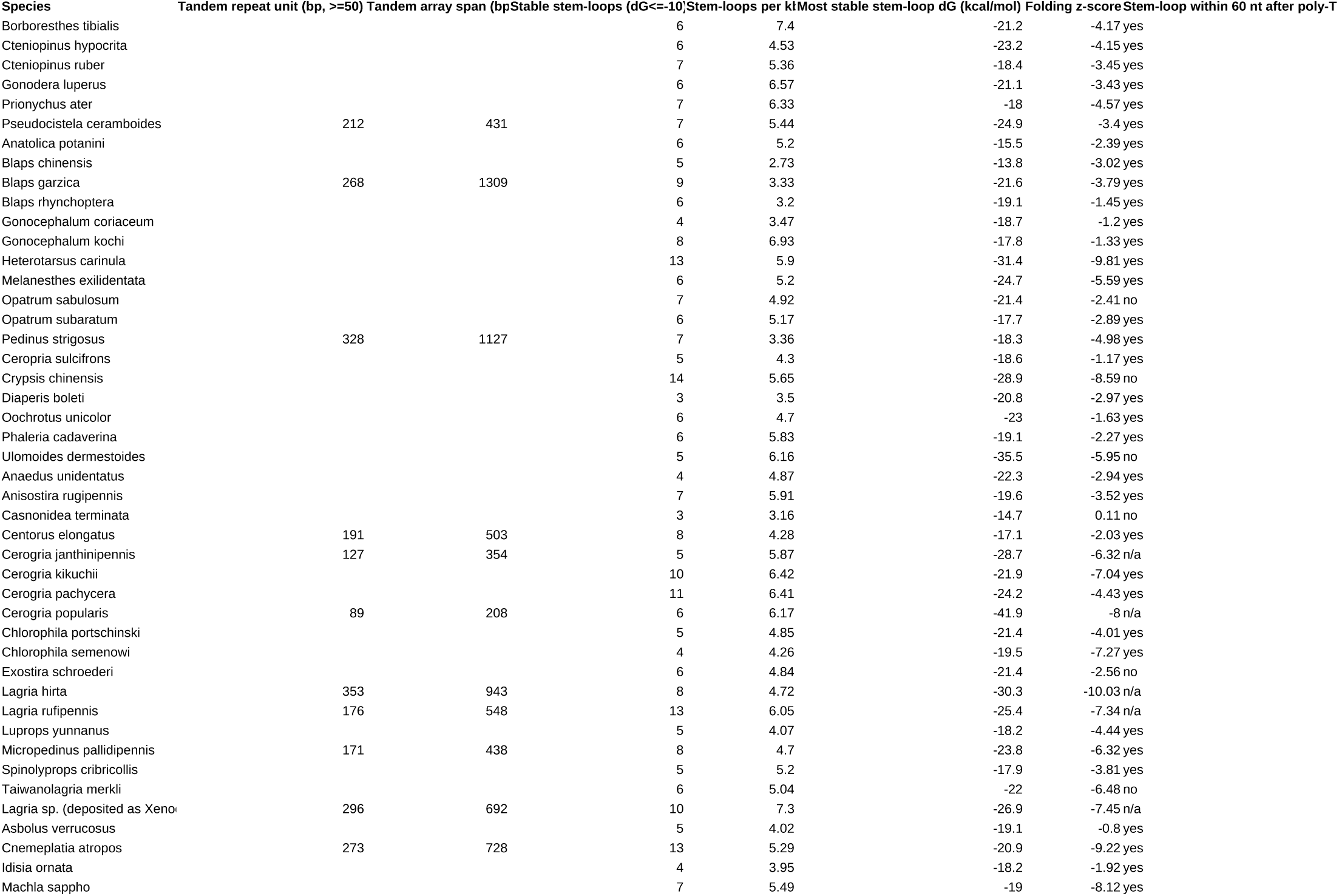
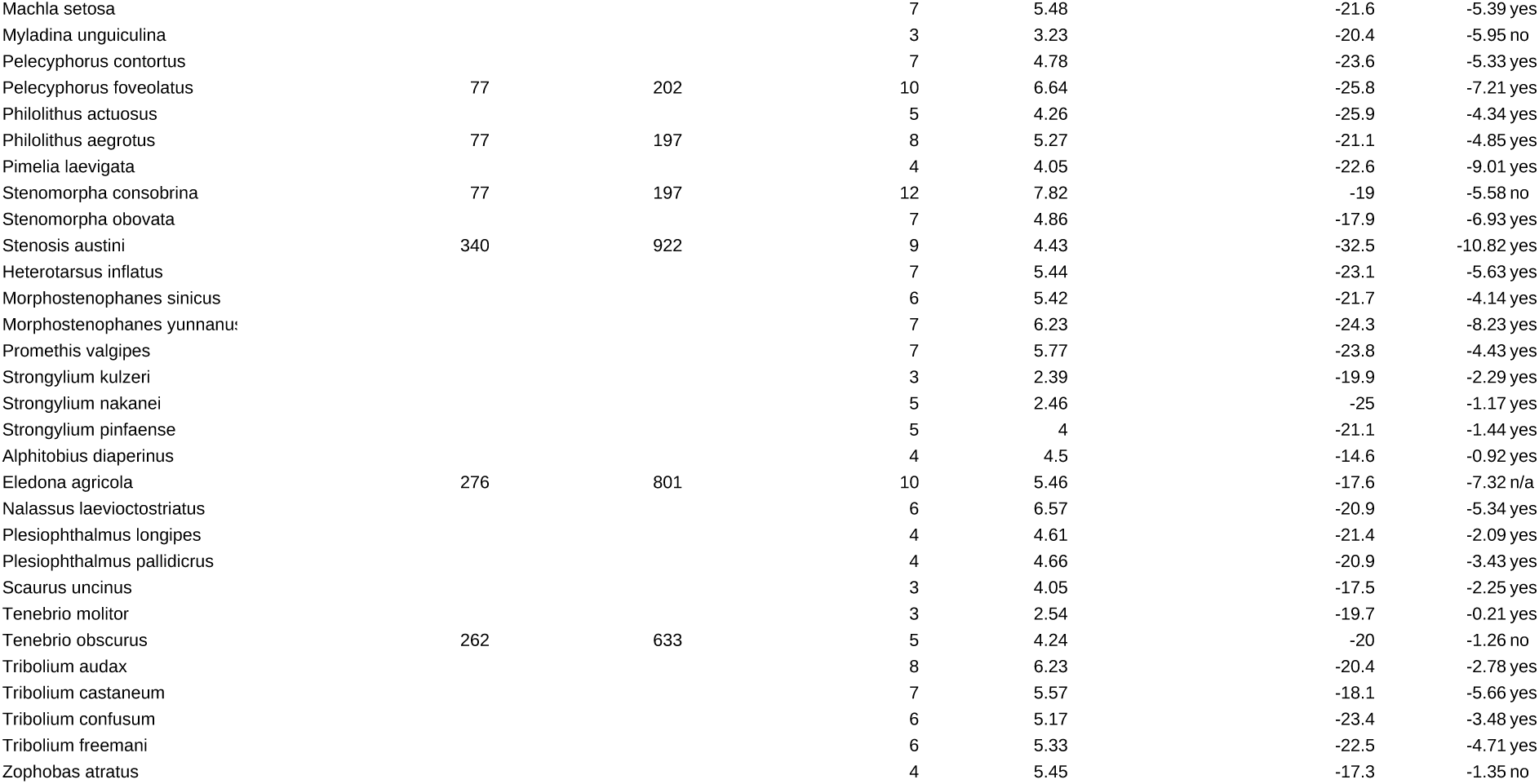
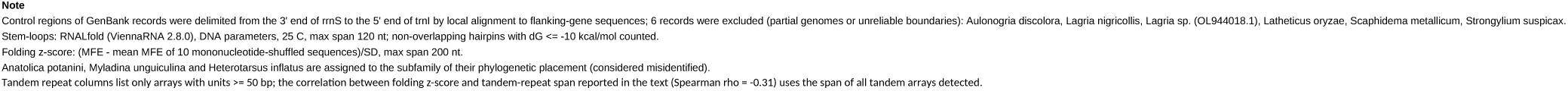
Control-region features of the 75 tenebrionid species compared.

**Table S7.** Higher-level relationships of Tenebrionidae recovered from mitogenomes in this study compared with those recovered from nuclear and phylogenomic data.

| **Relationship** | **Nuclear and phylogenomic evidence** | **This study (mitogenomes)** | **Assessment** |
|---|---|---|---|
| Pimeliinae sister to all other Tenebrionidae | Paraphyletic Pimeliinae among the earliest lineages (Kergoat et al., 2014); Pimeliinae sister to all other tenebrionids, maximal support (Ragionieri et al., 2023)Paraphyletic Pimeliinae among the earliest lineages (Kergoat Paraphyletic Pimeliinae among the earliest lineages (Kergoat et al.et al., 2014); Pimeliinae sister to all other tenebrionids, maximal support (Ragionieri , 2014); Pimeliinae sister to all other tenebrionids, maximal support (Ragionieri et al.et al., 2023), 2023) | Earliest-diverging lineage in both −Long trees; basal grade under RY coding and PMSF | Congruent |
| Lagriinae monophyletic, including Lagriini | Monophyletic (Kergoat et al., 2014); monophyletic with Lagria, Cossyphus and Valdivium, maximal support (Ragionieri et al., 2023)Monophyletic (Kergoat Monophyletic (Kergoat et al.et al., 2014); monophyletic with , 2014); monophyletic with LagriaLagria, , CossyphusCossyphus and and ValdiviumValdivium, maximal support (Ragionieri , maximal support (Ragionieri et al.et al., 2023), 2023) | Micropedinus + Centorus monophyletic (BS 78–99; not recovered under RY coding), but the long-branch Lagriini separate from them in every +Long analysis; monophyly rejected by AA +Long (AU P = 0.012), not by NT12 +Long (P = 0.100)MicropedinusMicropedinus + + CentorusCentorus monophyletic (BS 78–99; not recovered under RY coding), but the long-branch Lagriini separate from them in every +Long analysis; monophyly rejected by AA +Long (AU monophyletic (BS 78–99; not recovered under RY coding), but the long-branch Lagriini separate from them in every +Long analysis; monophyly rejected by AA +Long (AU PP = 0.012), not by NT12 +Long ( = 0.012), not by NT12 +Long (PP = 0.100) = 0.100) | Conflict; attributed to long-branch attraction and compositional bias |
| Lagriinae sister to the remaining non-pimeliine subfamilies | Lagriinae the first lineage to diverge within the sister group of Pimeliinae (Ragionieri et al., 2023)Lagriinae the first lineage to diverge within the sister group of Pimeliinae (Ragionieri Lagriinae the first lineage to diverge within the sister group of Pimeliinae (Ragionieri et al.et al., 2023), 2023) | Sister to the tenebrionoid clade in −Long trees (AA 90, NT12 80) and under PMSF (67); long-branch Lagriini sister to all other ingroup taxa in the NT12 +Long tree, with weak support (BS 41) | Congruent once long branches are removed or modelled |
| Tenebrio an early-diverging lineage of the tenebrionoid cladeTenebrioTenebrio an early-diverging lineage of the tenebrionoid clade an early-diverging lineage of the tenebrionoid clade | Tenebrio + Bolitophagini diverge first; a myosuppressin insertion unites Alleculinae, Blaptinae, Diaperinae, Stenochiinae and most Tenebrioninae, excluding Tenebrio and Tribolium (Ragionieri et al., 2023)TenebrioTenebrio + Bolitophagini diverge first; a myosuppressin insertion unites Alleculinae, Blaptinae, Diaperinae, Stenochiinae and most Tenebrioninae, excluding + Bolitophagini diverge first; a myosuppressin insertion unites Alleculinae, Blaptinae, Diaperinae, Stenochiinae and most Tenebrioninae, excluding TenebrioTenebrio and and TriboliumTribolium (Ragionieri (Ragionieri et al.et al., 2023), 2023) | Tenebrio first-diverging within the tenebrionoid clade (BS 91–98, −Long); Eledona (Bolitophagini) near Tenebrio under RY codingTenebrioTenebrio first-diverging within the tenebrionoid clade (BS 91–98, −Long); first-diverging within the tenebrionoid clade (BS 91–98, −Long); EledonaEledona (Bolitophagini) near (Bolitophagini) near TenebrioTenebrio under RY coding under RY coding | Congruent |
| Blaptinae monophyletic | Monophyletic (Kamiński et al., 2021; Ragionieri et al., 2023)Monophyletic (Kamiński Monophyletic (Kamiński et al.et al., 2021; Ragionieri , 2021; Ragionieri et al.et al., 2023), 2023) | Recovered by NT12 (92, 87) and RY coding (96, 83); not recovered by AA but rejected only marginally (AA +Long, AU P = 0.039)Recovered by NT12 (92, 87) and RY coding (96, 83); not recovered by AA but rejected only marginally (AA +Long, AU Recovered by NT12 (92, 87) and RY coding (96, 83); not recovered by AA but rejected only marginally (AA +Long, AU PP = 0.039) = 0.039) | Largely congruent |
| Pedinini closer to Opatrini than to Blaptini | Opatrinoid clade (Dendarini, Pedinini, Platynotini, Opatrini) separate from blaptoid clade (Kamiński et al., 2021)Opatrinoid clade (Dendarini, Pedinini, Platynotini, Opatrini) separate from blaptoid clade (Kamiński Opatrinoid clade (Dendarini, Pedinini, Platynotini, Opatrini) separate from blaptoid clade (Kamiński et al.et al., 2021), 2021) | P. strigosus sister to the core Opatrini in six of seven analyses (BS 82–100)P. strigosusP. strigosus sister to the core Opatrini in six of seven analyses (BS 82–100) sister to the core Opatrini in six of seven analyses (BS 82–100) | Congruent |
| Alleculinae monophyletic | Monophyletic (Kergoat et al., 2014; Ragionieri et al., 2023)Monophyletic (Kergoat Monophyletic (Kergoat et al.et al., 2014; Ragionieri , 2014; Ragionieri et al.et al., 2023), 2023) | Monophyletic in all analyses (BS 97–100) | Congruent |
| Stenochiinae monophyletic | Monophyletic (Kergoat et al., 2014; Ragionieri et al., 2023)Monophyletic (Kergoat Monophyletic (Kergoat et al.et al., 2014; Ragionieri , 2014; Ragionieri et al.et al., 2023), 2023) | Monophyletic in all seven analyses (BS 96–100) | Congruent |
| Diaperinae and Tenebrioninae not monophyletic | Polyphyletic (Kergoat et al., 2014; Kamiński et al., 2021; Ragionieri et al., 2023)Polyphyletic (Kergoat Polyphyletic (Kergoat et al.et al., 2014; Kamiński , 2014; Kamiński et al.et al., 2021; Ragionieri , 2021; Ragionieri et al.et al., 2023), 2023) | Polyphyletic; monophyly rejected by all datasets (AU) | Congruent |
| Position of Helopini (Nalassus)Position of Helopini (Position of Helopini (NalassusNalassus)) | Outside Blaptinae, first branch of a clade with Stenochiinae, Alleculinae and Diaperinae (Ragionieri et al., 2023)Outside Blaptinae, first branch of a clade with Stenochiinae, Alleculinae and Diaperinae (Ragionieri Outside Blaptinae, first branch of a clade with Stenochiinae, Alleculinae and Diaperinae (Ragionieri et al.et al., 2023), 2023) | NT12: with Alleculinae and Diaperinae (BS 59–76); AA: sister to Blaps (BS 61–86)NT12: with Alleculinae and Diaperinae (BS 59–76); AA: sister to NT12: with Alleculinae and Diaperinae (BS 59–76); AA: sister to BlapsBlaps (BS 61–86) (BS 61–86) | NT12 congruent; AA in conflict |

**Table S8.** Ultrafast bootstrap support for each of the nodes evaluated in Fig. 1d, in the NT12, RY-coded NT12, AA and PMSF analyses of the +Long and −Long datasets. ×, node not recovered; –, taxa absent from the dataset.

| **Node** | **Clade** | **NT12 +Long** | **NT12 −Long** | **RY +Long** | **RY −Long** | **AA +Long** | **AA −Long** | **PMSF +Long** |
|---|---|---|---|---|---|---|---|---|
| 1 | Core Pimeliinae (incl. Myladina †) | 100 | 99 | 100 | 100 | 100 | 97 | 100 |
| 2 | Non-pimeliine Tenebrionidae | x | 80 | 83 | 96 | 75 | 90 | 67 |
| 3 | Tenebrionoid clade | 76 | 100 | 98 | 100 | x | 100 | 84 |
| 4 | Lagriinae (Micropedinus + Centorus) | 99 | 92 | x | x | 78 | 98 | 98 |
| 5 | Lagriinae incl. long-branch Lagriini | x | na | x | na | x | na | x |
| 6 | Long-branch Lagriini | 100 | na | 99 | na | 100 | na | 100 |
| 7 | Lagria–Cerogria clade | 100 | na | 100 | na | 100 | na | 100 |
| 8 | Tenebrionoid clade excl. Tenebrio | x | 98 | x | 97 | x | 91 | x |
| 9 | Blaptinae | 92 | 87 | 96 | 83 | x | x | x |
| 10 | Pedinus + core Opatrini | 100 | 96 | 93 | 82 | 98 | x | 99 |
| 11 | Core Opatrini | 100 | 100 | 100 | 100 | 100 | 100 | 100 |
| 12 | Stenochiinae | 100 | 100 | 96 | 100 | 96 | 100 | 97 |
| 13 | Alleculinae | 100 | 100 | 99 | 97 | 100 | 97 | 99 |
| 14 | Diaperis–Ceropria–Ulomoides–Phaleria | 95 | 76 | 85 | x | x | 73 | x |

**File S1.** Supplied in the submission package as a plain FASTA file.

**File S1**

Mitochondrial cox1 sequences of the three records whose placement conflicts with their published identification, in FASTA format.

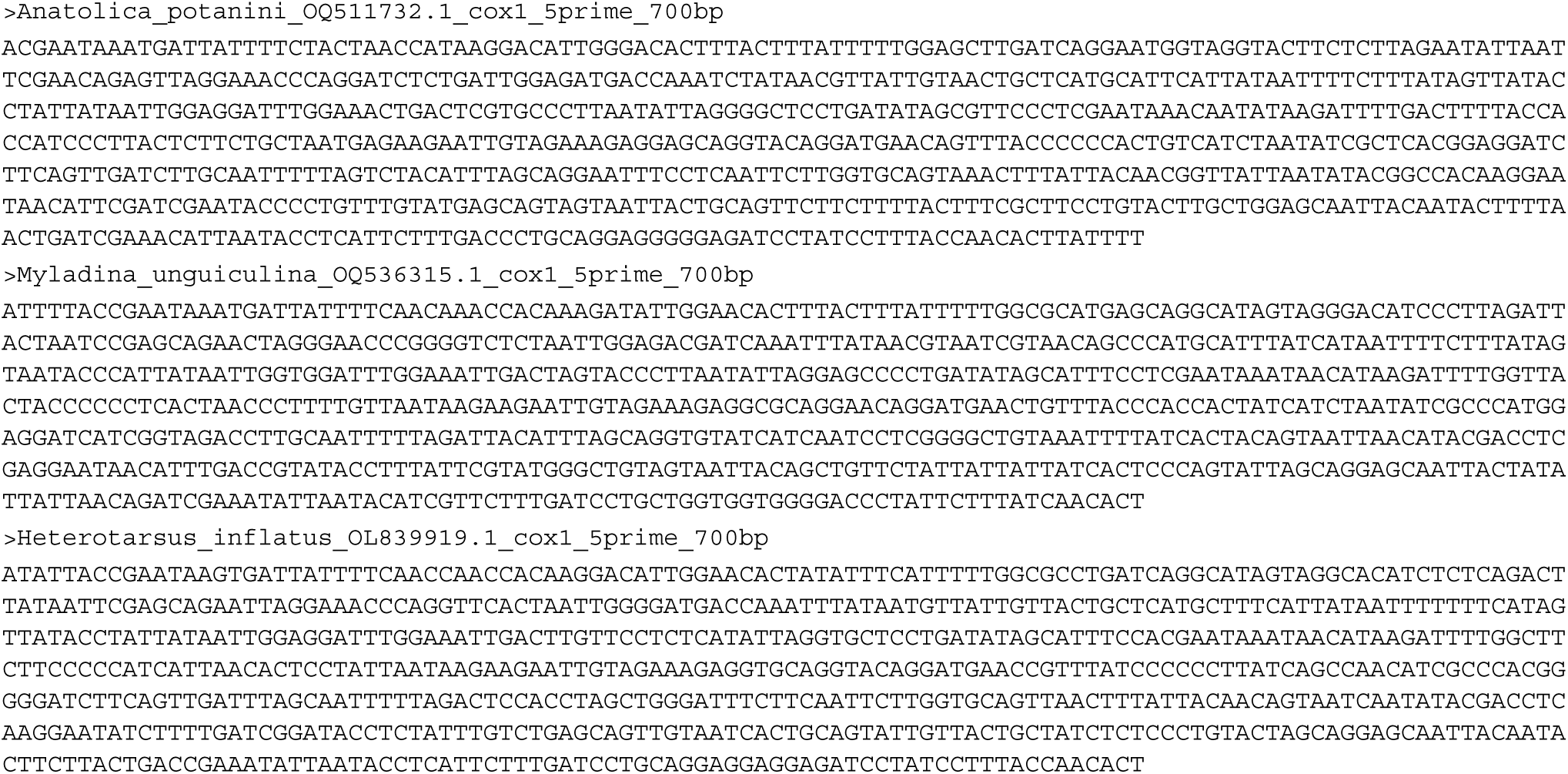

## Notes

### Competing Interest Statement

The authors have declared no competing interest.

