## Supplementary Figs and Tables for "Long-branch attraction explains the conflicting placement of Lagriinae: loss and reversal of strand asymmetry in darkling beetle mitogenomes (Coleoptera: Tenebrionidae)": Tenebrioid_mitogenome_Ko_Hwang_FigureS3.pdf

### Predicted secondary structures of the 22 mitochondrial tRNAs of the five newly sequenced species

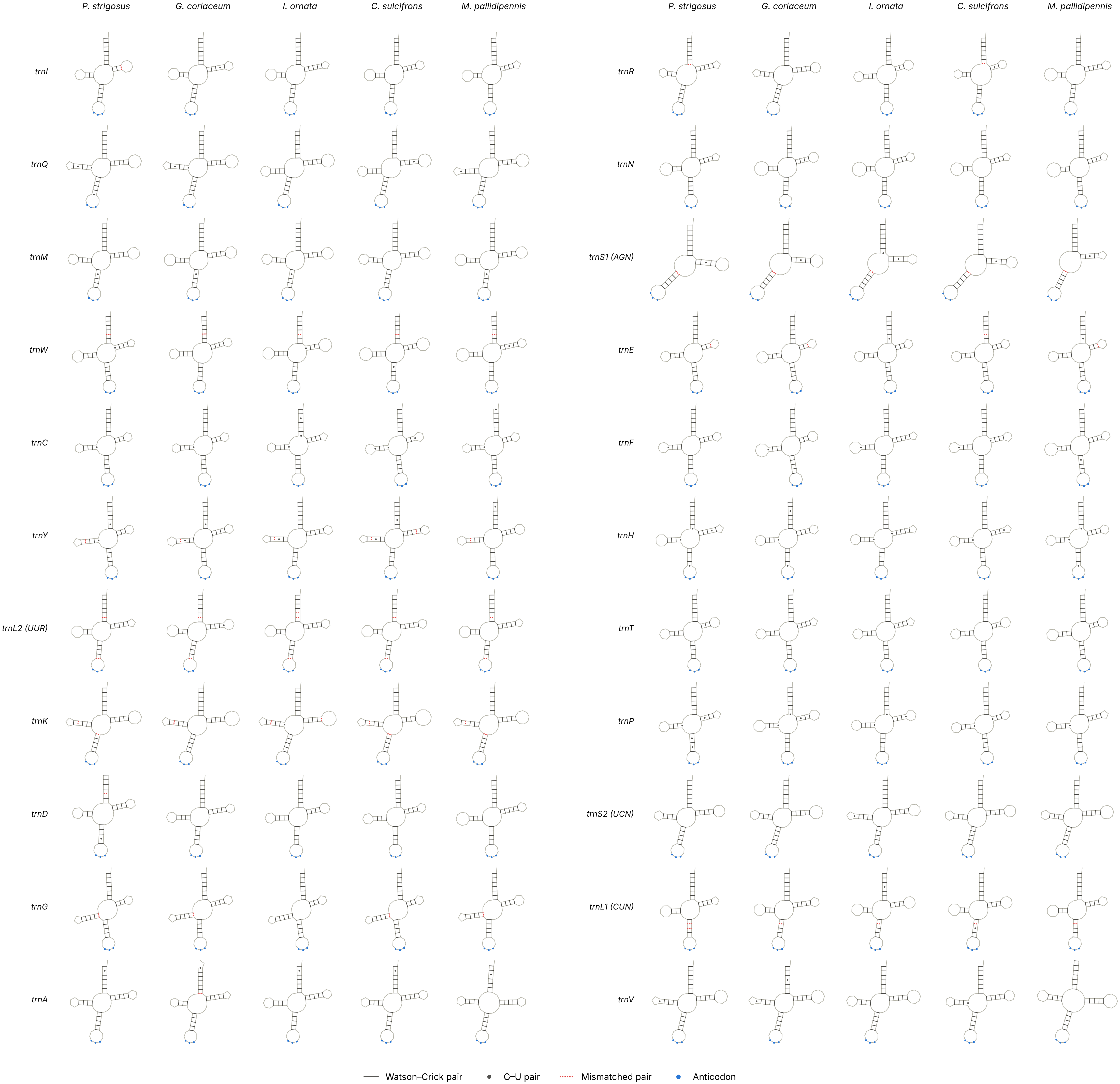
