## Supplementary Figs and Tables for "Long-branch attraction explains the conflicting placement of Lagriinae: loss and reversal of strand asymmetry in darkling beetle mitogenomes (Coleoptera: Tenebrionidae)": Tenebrioid_mitogenome_Ko_Hwang_FigureS11.pdf

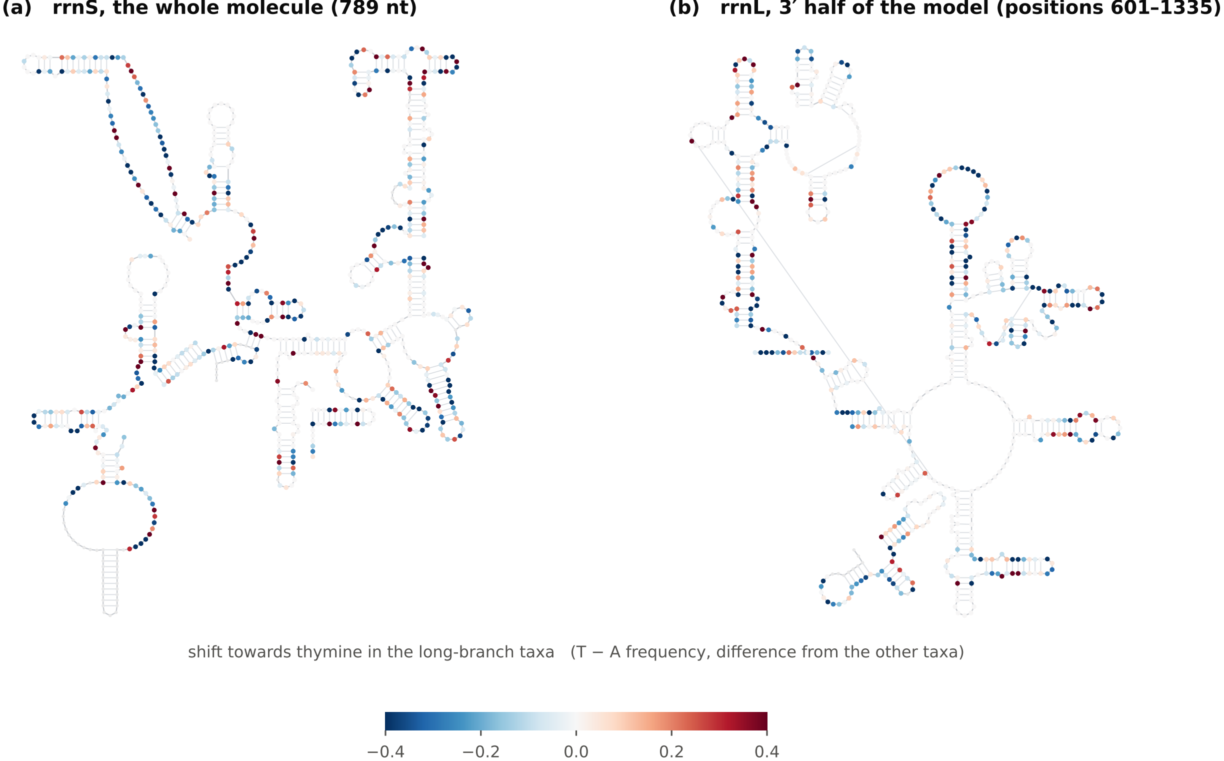


Grey marks positions scored in fewer than 12 species of either group and the scale is clipped at ±0.4. The median position does not shift and about a third shift by more than 0.2, so what (a) and (b) show is that the positions that do shift are spread over the molecule.
