## Supplementary Figs and Tables for "Long-branch attraction explains the conflicting placement of Lagriinae: loss and reversal of strand asymmetry in darkling beetle mitogenomes (Coleoptera: Tenebrionidae)": Tenebrioid_mitogenome_Ko_Hwang_FigureS12.pdf

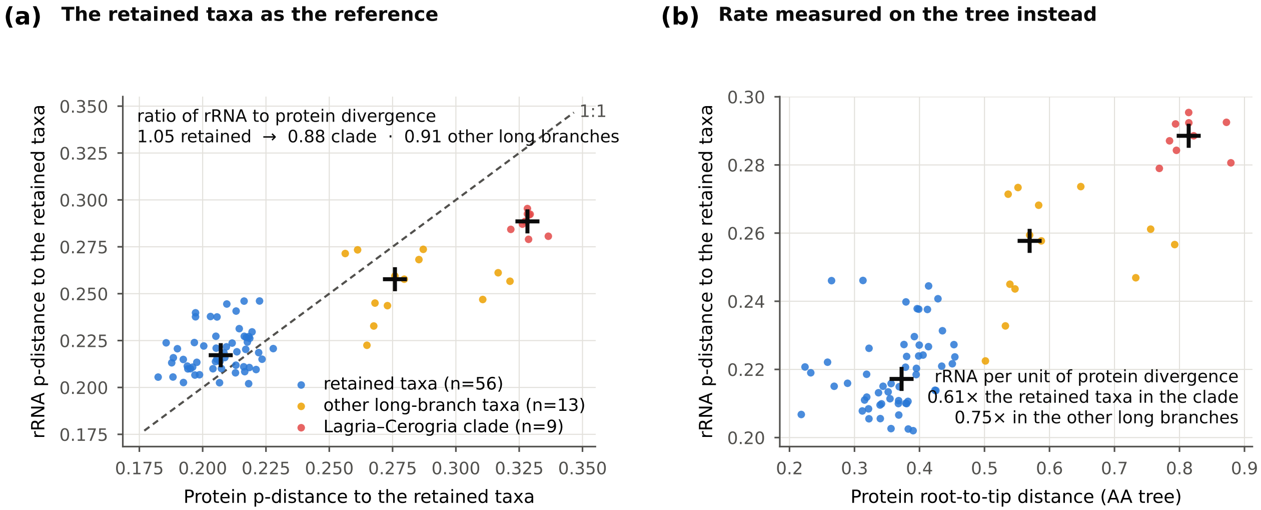


rRNA is the mean of the rrnL and rrnS p-distances; crosses mark group medians. Neither panel uses the three pimeliine reference species of Fig. 5c: distances are measured to the retained taxa, 57 of them for the proteins and the 56 with rRNA for the genes. In (a) both axes are p-distances to the same taxa, so the 1:1 line means what it means in Fig. 5c.
