## Supplementary figures and images for "Long-branch attraction explains the conflicting placement of Lagriinae: loss and reversal of strand asymmetry in darkling beetle mitogenomes (Coleoptera: Tenebrionidae)"

### Tenebrioid_mitogenome_Ko_Hwang_FigureS1.pdf

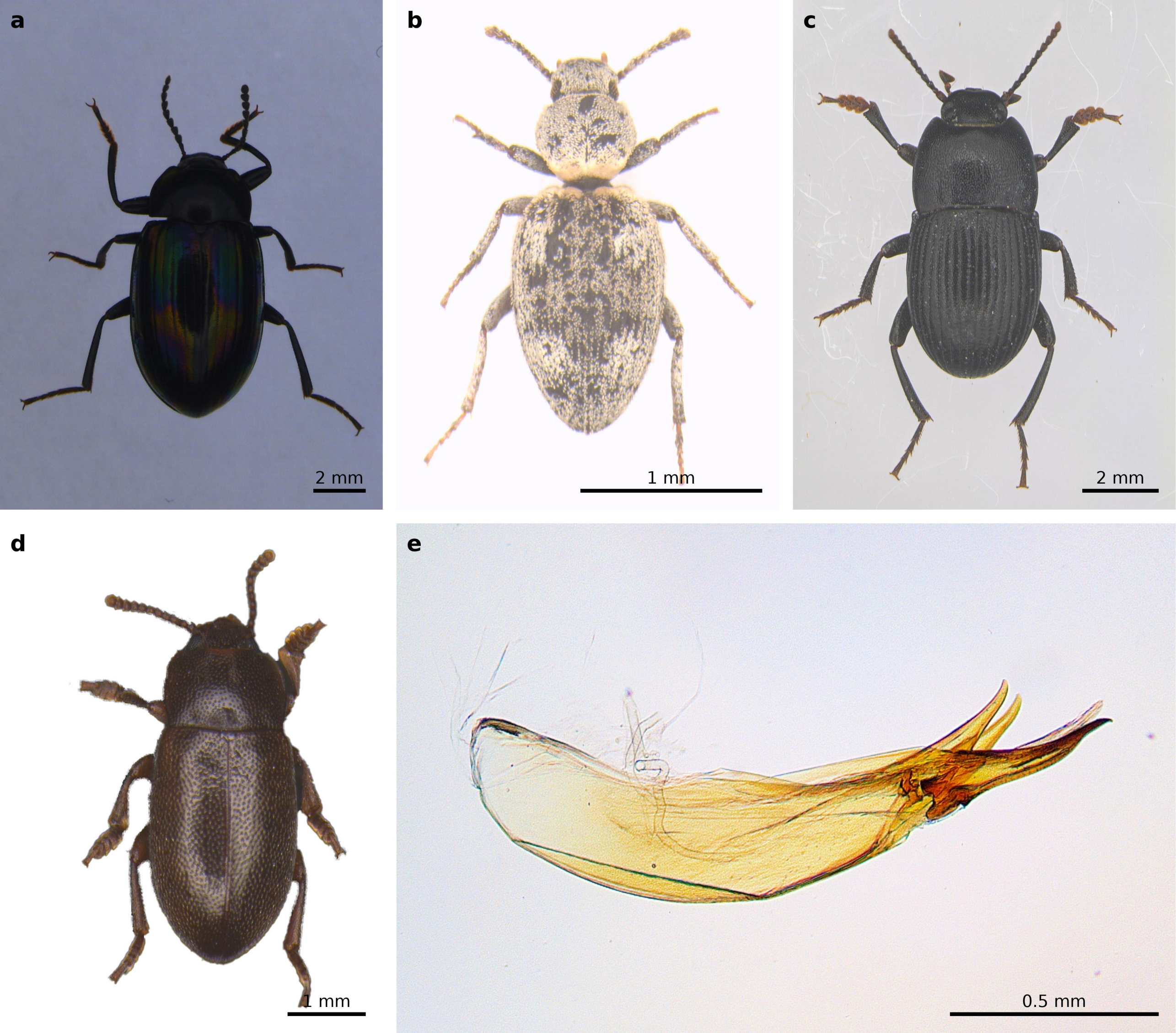

a
2 mm
b
1 mm
c
2 mm
d
1 mm
e
0.5 mm

### Tenebrioid_mitogenome_Ko_Hwang_FigureS1.tif

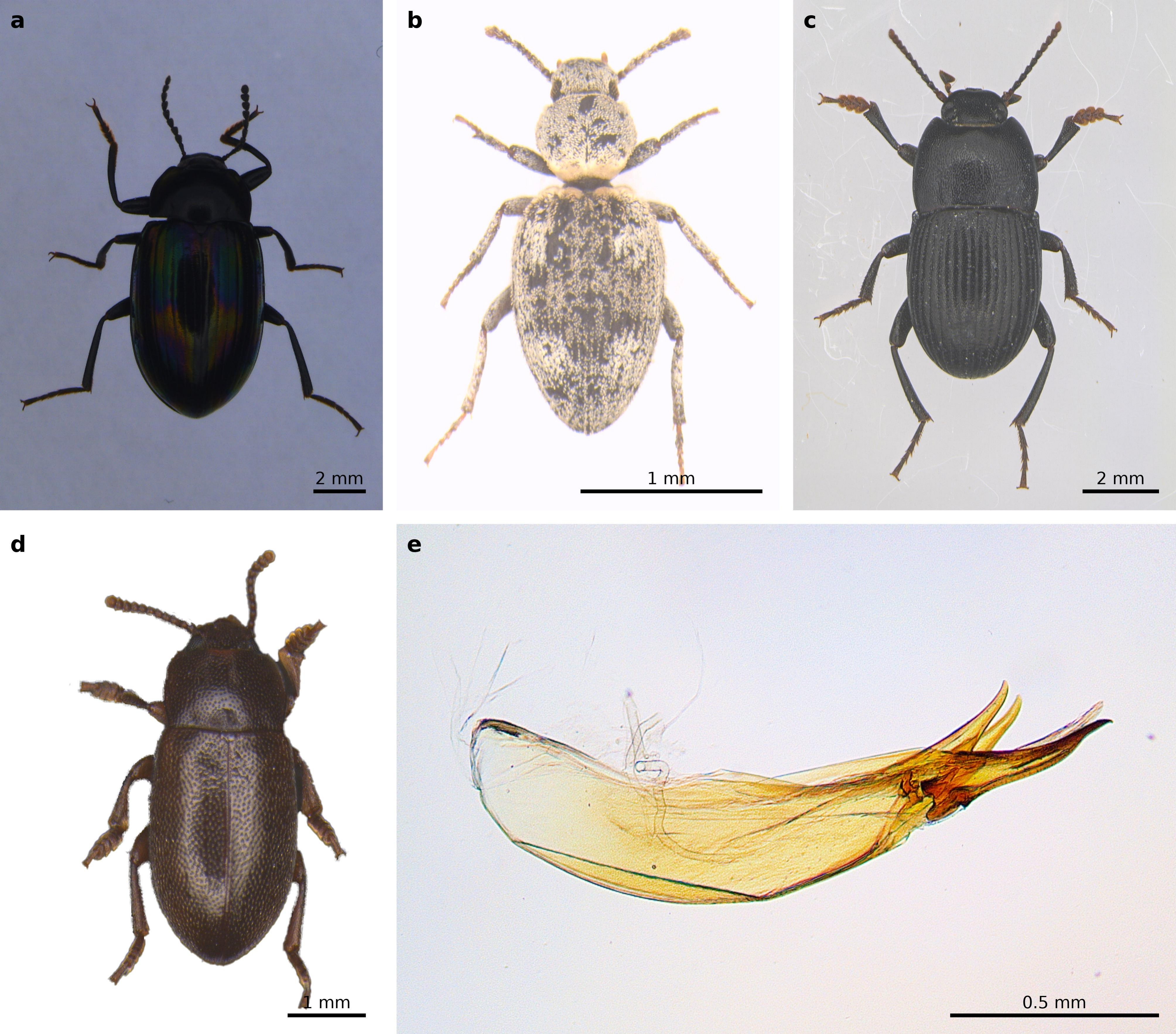

### Tenebrioid_mitogenome_Ko_Hwang_FigureS2.pdf

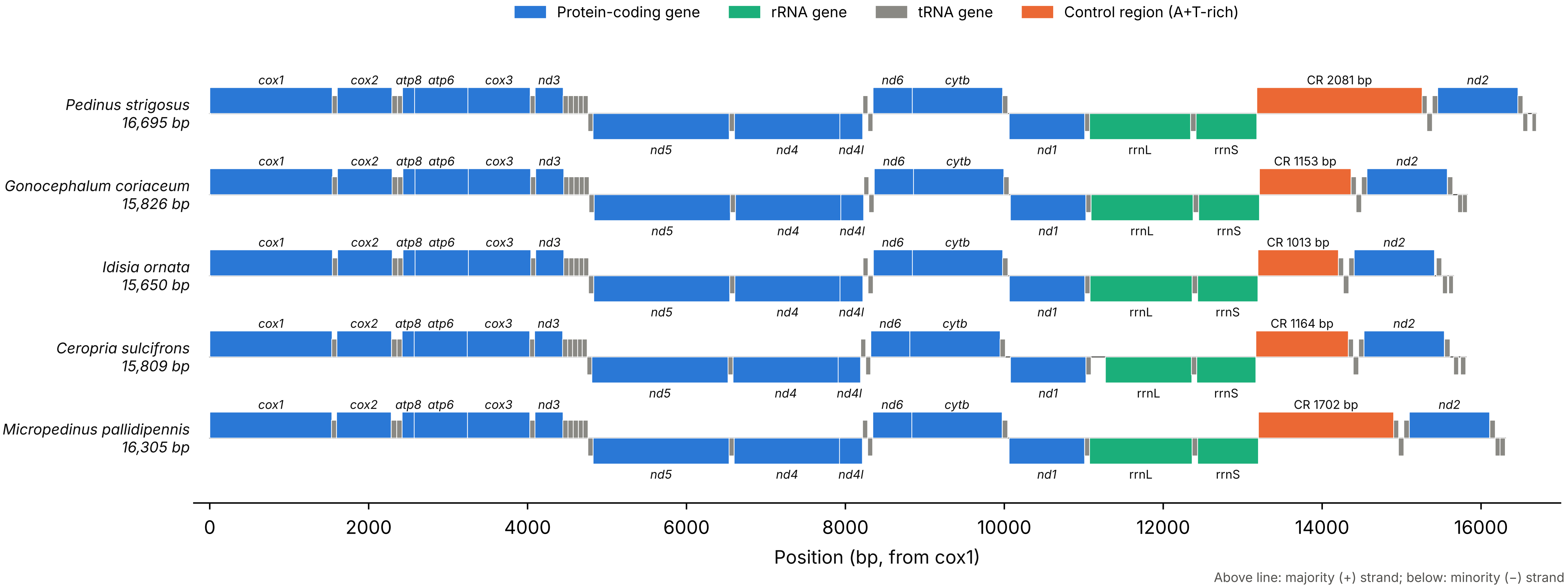

Protein-coding gene
rRNA gene
tRNA gene
Control region (A+T-rich)
Pedinus strigosus
16,695 bp
cox1
cox2
atp8
atp6
cox3
nd3
nd5
nd4
nd4l
nd6
cytb
nd1
rrnL
rrnS
CR 2081 bp
nd2
Gonocephalum coriaceum
15,826 bp
cox1
cox2
atp8
atp6
cox3
nd3
nd5
nd4
nd4l
nd6
cytb
nd1
rrnL
rrnS
CR 1153 bp
nd2
Idisia ornata
15,650 bp
cox1
cox2
atp8
atp6
cox3
nd3
nd5
nd4
nd4l
nd6
cytb
nd1
rrnL
rrnS
CR 1013 bp
nd2
Ceropria sulcifrons
15,809 bp
cox1
cox2
atp8
atp6
cox3
nd3
nd5
nd4
nd4l
nd6
cytb
nd1
rrnL
rrnS
CR 1164 bp
nd2
Micropedinus pallidipennis
16,305 bp
cox1
cox2
atp8
atp6
cox3
nd3
nd5
nd4
nd4l
nd6
cytb
nd1
rrnL
rrnS
CR 1702 bp
nd2
0
2000
4000
6000
8000
10000
12000
14000
16000
Position (bp, from cox1)
Above line: majority (+) strand; below: minority (−) strand

### Tenebrioid_mitogenome_Ko_Hwang_FigureS2.tif

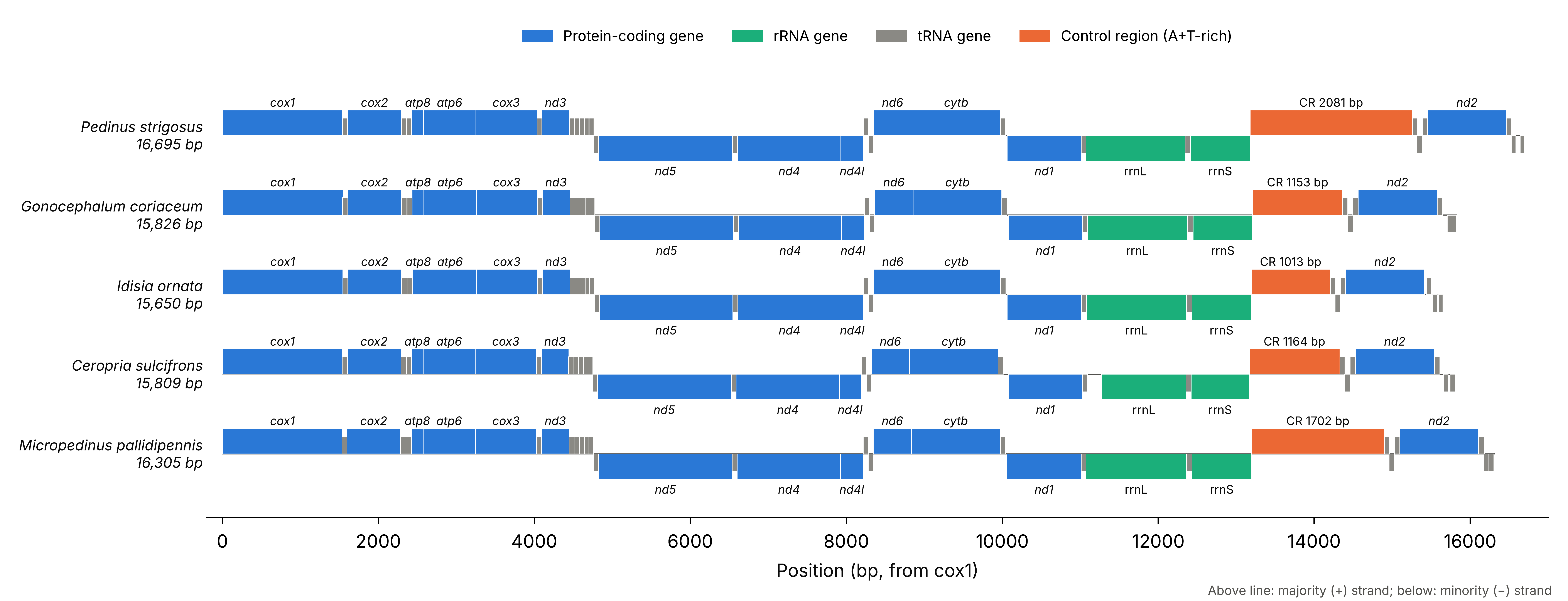

### Tenebrioid_mitogenome_Ko_Hwang_FigureS3.tif

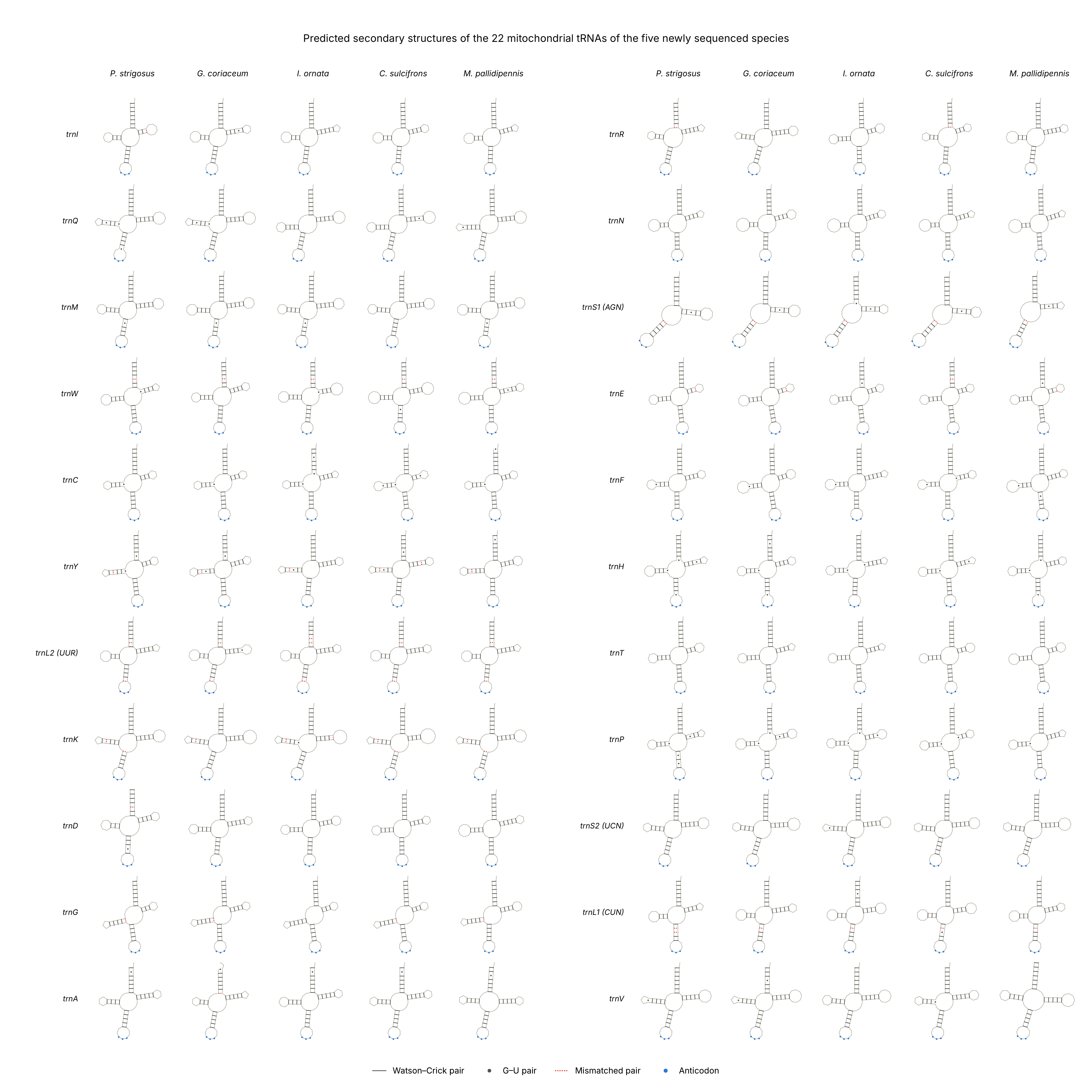

### Tenebrioid_mitogenome_Ko_Hwang_FigureS4.pdf

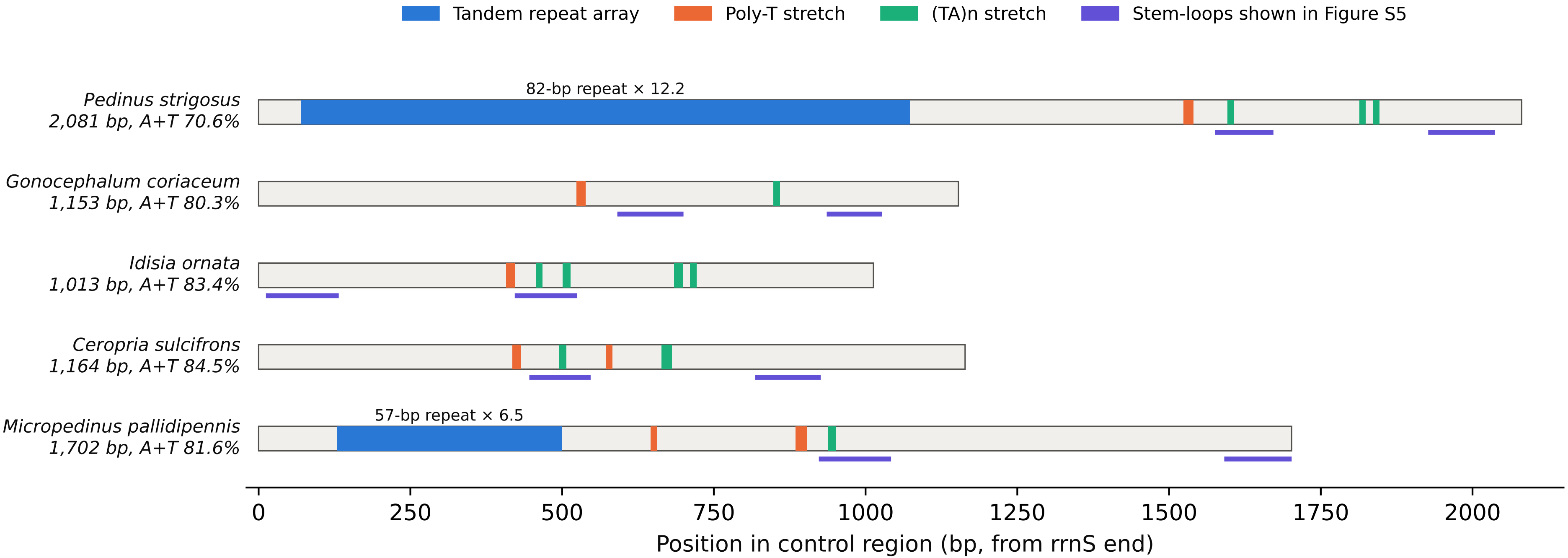

Tandem repeat array
Poly-T stretch
(TA)n stretch
Stem-loops shown in Figure S5
Pedinus strigosus
2,081 bp, A+T 70.6%
82-bp repeat × 12.2
Gonocephalum coriaceum
1,153 bp, A+T 80.3%
Idisia ornata
1,013 bp, A+T 83.4%
Ceropria sulcifrons
1,164 bp, A+T 84.5%
Micropedinus pallidipennis
1,702 bp, A+T 81.6%
57-bp repeat × 6.5
0
250
500
750
1000
1250
1500
1750
2000
Position in control region (bp, from rrnS end)

### Tenebrioid_mitogenome_Ko_Hwang_FigureS4.tif

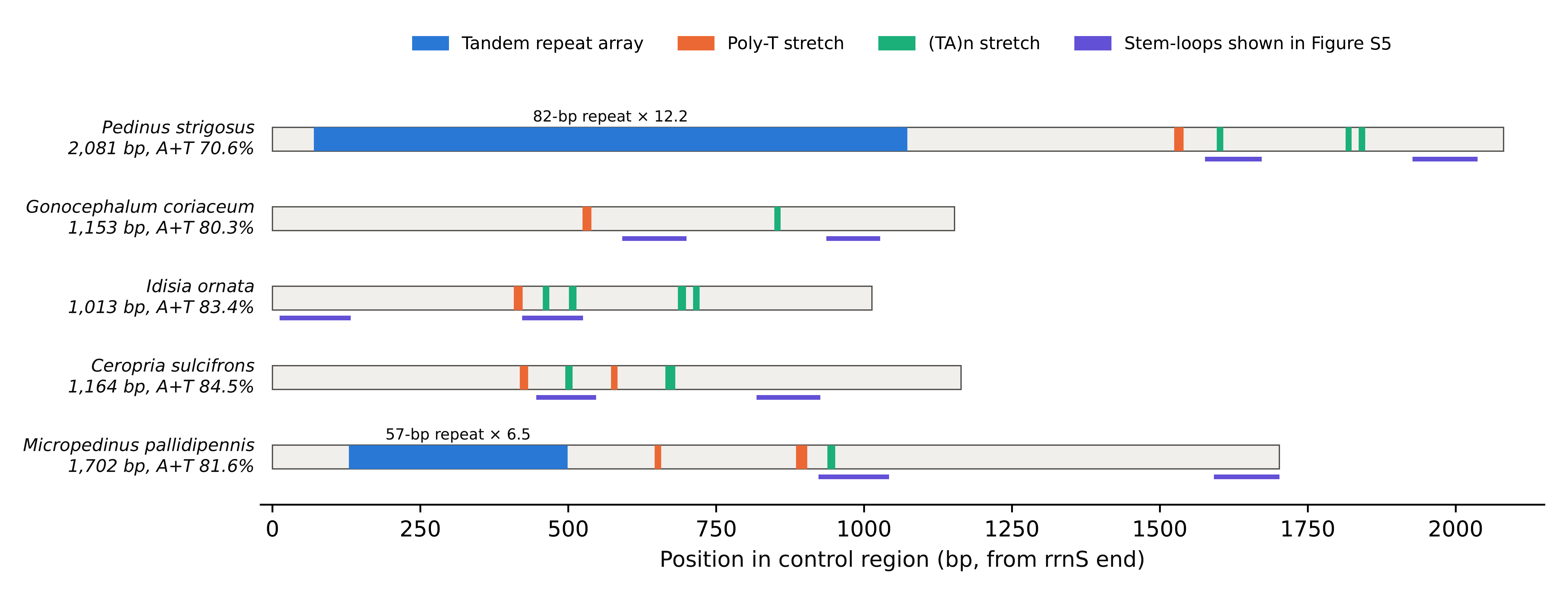

### Tenebrioid_mitogenome_Ko_Hwang_FigureS5.pdf

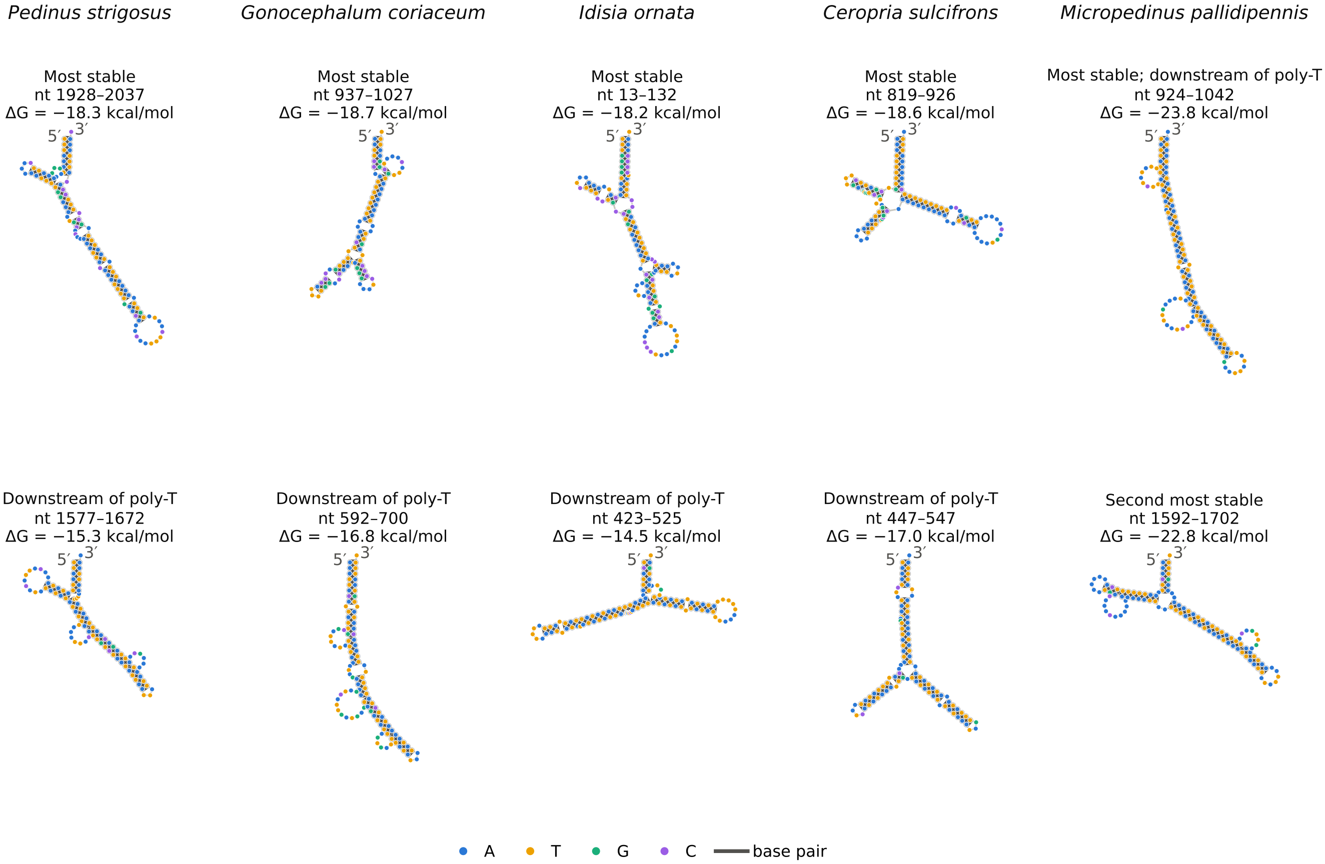

Pedinus strigosus
Most stable
nt 1928–2037
ΔG = −18.3 kcal/mol
5′ 3′
Downstream of poly-T
nt 1577–1672
ΔG = −15.3 kcal/mol
5′ 3′
Gonocephalum coriaceum
Most stable
nt 937–1027
ΔG = −18.7 kcal/mol
5′ 3′
Downstream of poly-T
nt 592–700
ΔG = −16.8 kcal/mol
5′ 3′
Idisia ornata
Most stable
nt 13–132
ΔG = −18.2 kcal/mol
5′ 3′
Downstream of poly-T
nt 423–525
ΔG = −14.5 kcal/mol
5′ 3′
Ceropria sulcifrons
Most stable
nt 819–926
ΔG = −18.6 kcal/mol
5′ 3′
Downstream of poly-T
nt 447–547
ΔG = −17.0 kcal/mol
5′ 3′
Micropedinus pallidipennis
Most stable; downstream of poly-T
nt 924–1042
ΔG = −23.8 kcal/mol
5′ 3′
Second most stable
nt 1592–1702
ΔG = −22.8 kcal/mol
5′ 3′
A
T
G
C
base pair

### Tenebrioid_mitogenome_Ko_Hwang_FigureS5.tif

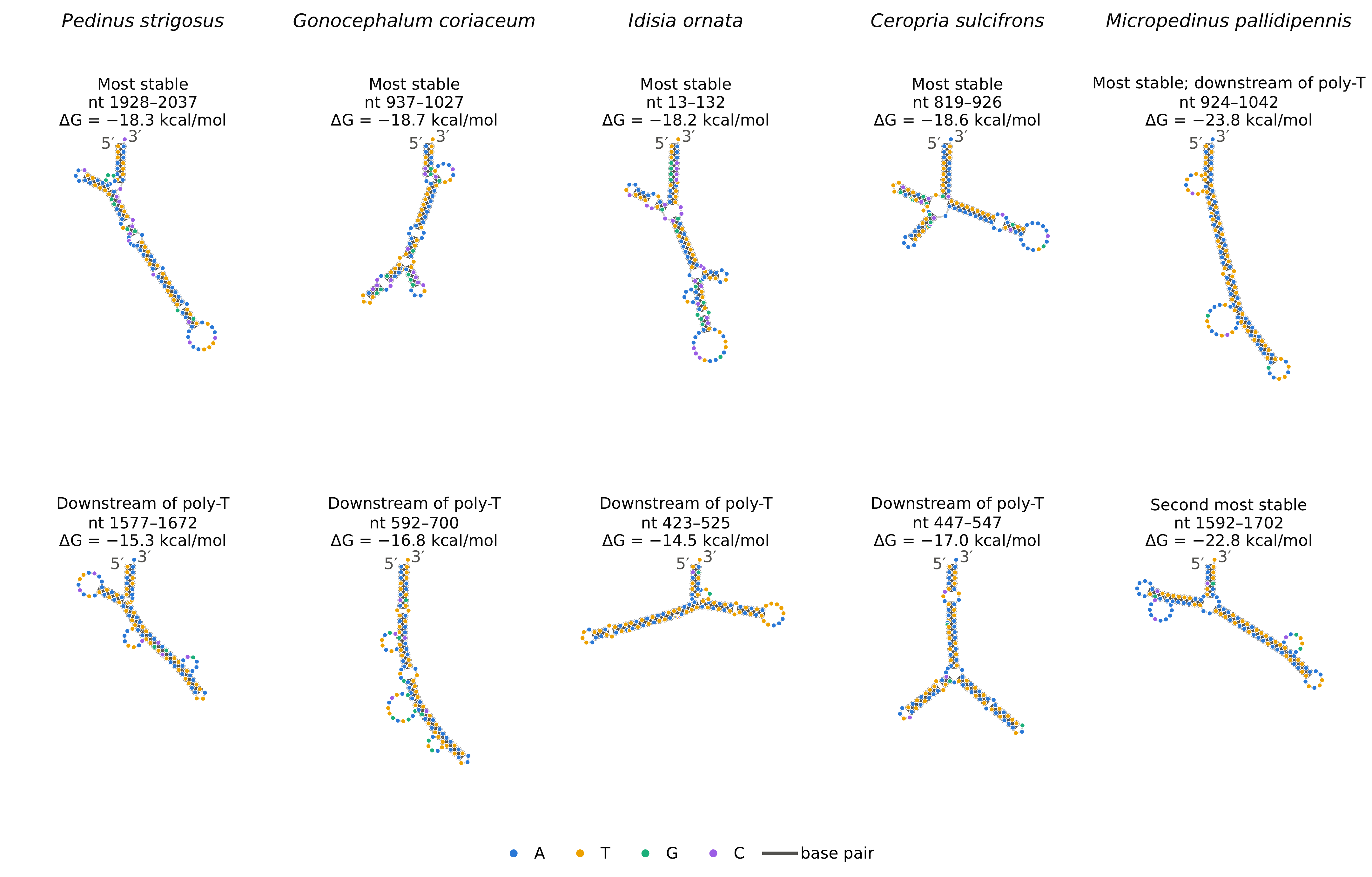

### Tenebrioid_mitogenome_Ko_Hwang_FigureS6.pdf

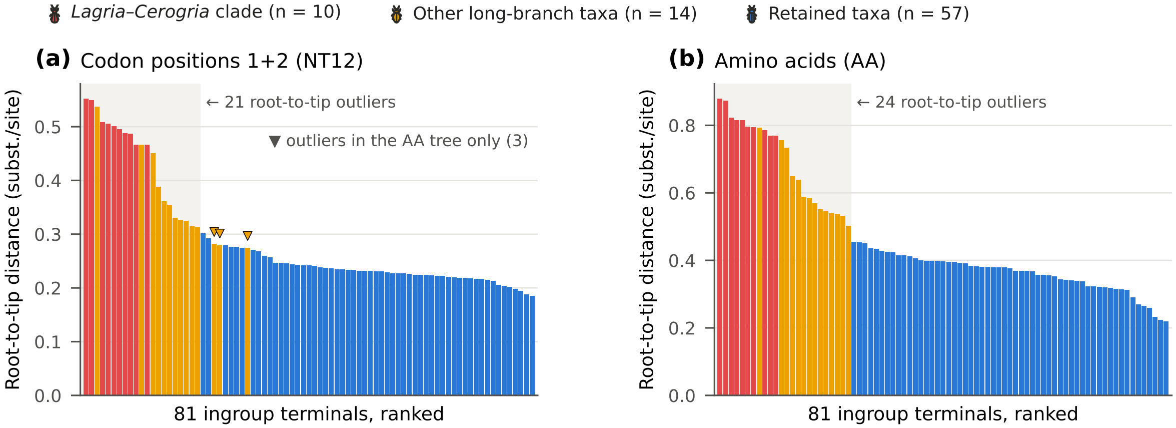

*Lagria–Cerogria* clade (n = 10)
Other long-branch taxa (n = 14)
Retained taxa (n = 57)
(a) Codon positions 1+2 (NT12)
← 21 root-to-tip outliers
▼ outliers in the AA tree only (3)
Root-to-tip distance (subst./site)
0.5
0.4
0.3
0.2
0.1
0.0
81 ingroup terminals, ranked
(b) Amino acids (AA)
← 24 root-to-tip outliers
Root-to-tip distance (subst./site)
0.8
0.6
0.4
0.2
0.0
81 ingroup terminals, ranked

### Tenebrioid_mitogenome_Ko_Hwang_FigureS6.tif

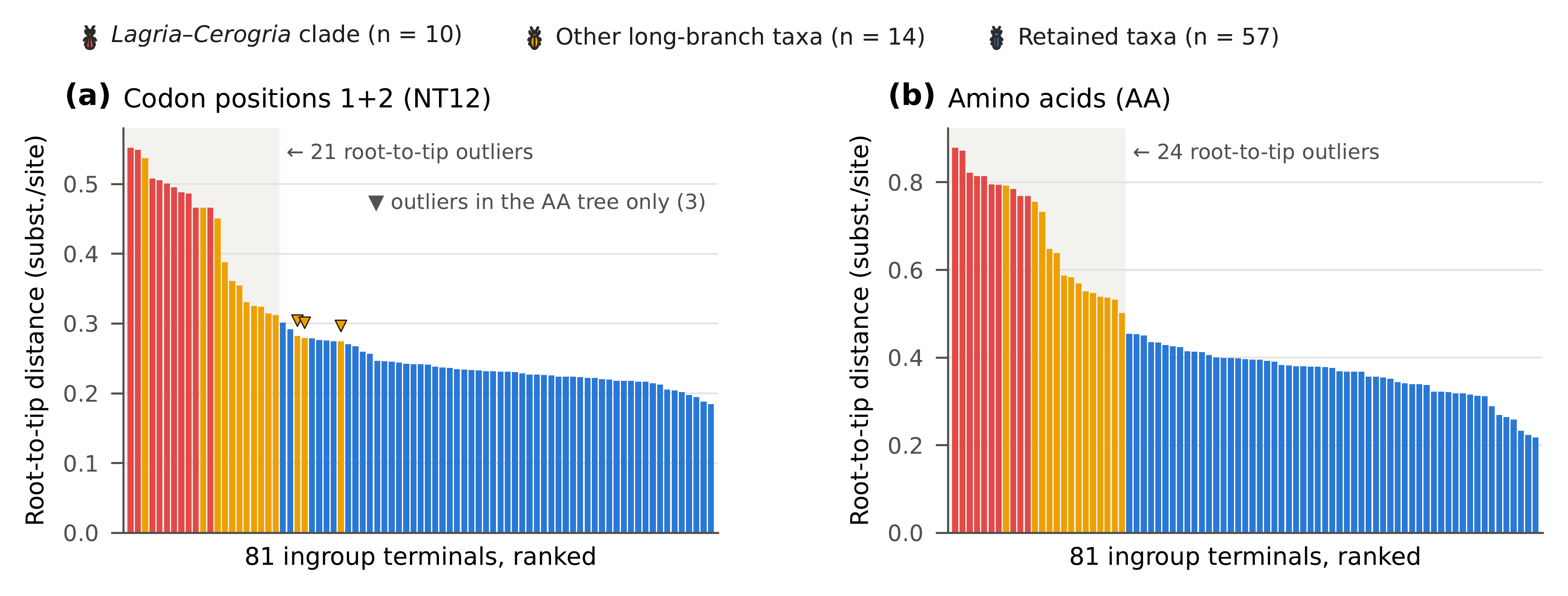

### Tenebrioid_mitogenome_Ko_Hwang_FigureS7.pdf

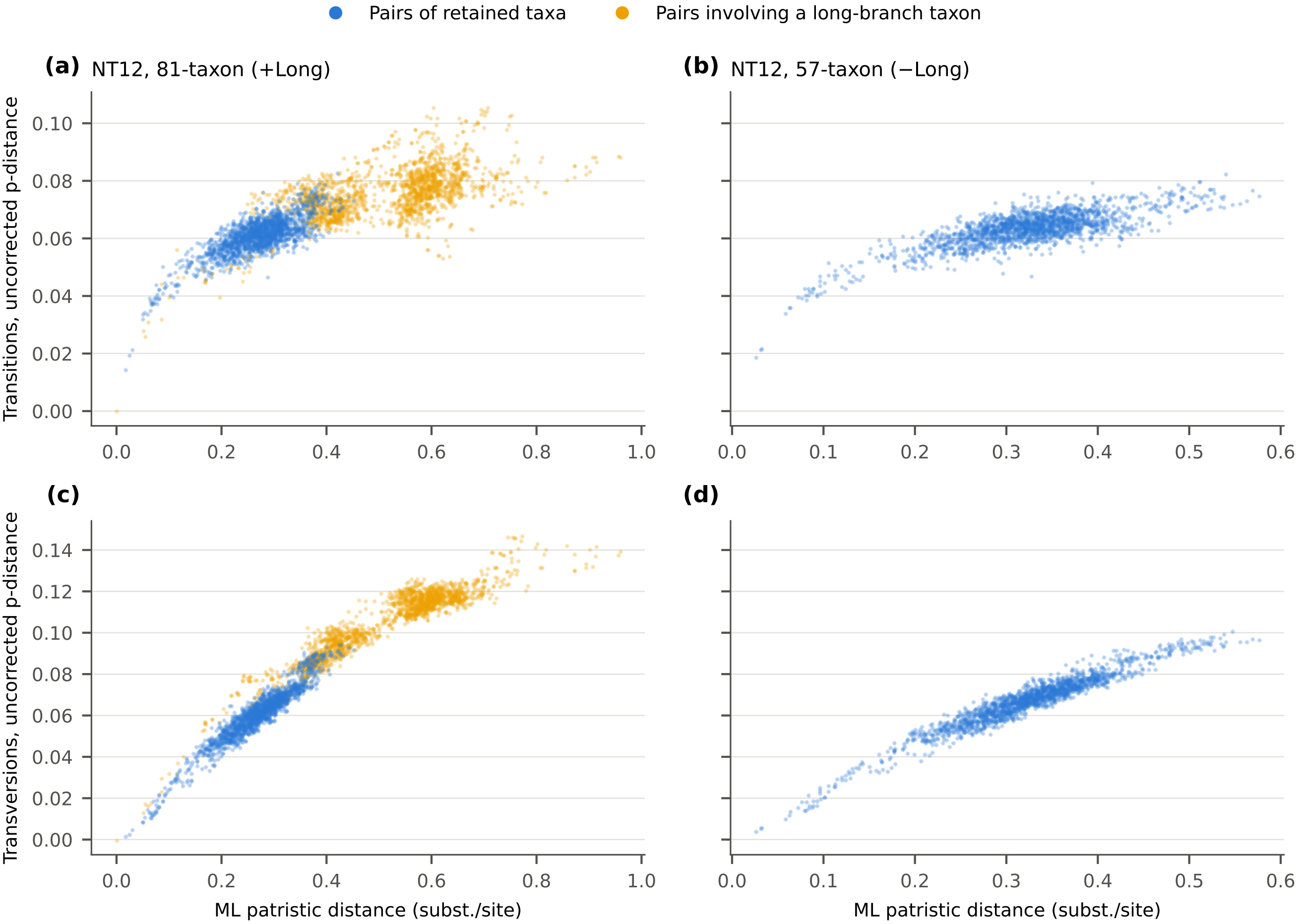

Pairs of retained taxa
Pairs involving a long-branch taxon
(a) NT12, 81-taxon (+Long)
Transitions, uncorrected p-distance
0.10
0.08
0.06
0.04
0.02
0.00
0.0 0.2 0.4 0.6 0.8 1.0
(b) NT12, 57-taxon (−Long)
0.0 0.1 0.2 0.3 0.4 0.5 0.6
(c)
Transversions, uncorrected p-distance
0.14
0.12
0.10
0.08
0.06
0.04
0.02
0.00
0.0 0.2 0.4 0.6 0.8 1.0
ML patristic distance (subst./site)
(d)
0.0 0.1 0.2 0.3 0.4 0.5 0.6
ML patristic distance (subst./site)

### Tenebrioid_mitogenome_Ko_Hwang_FigureS7.tif

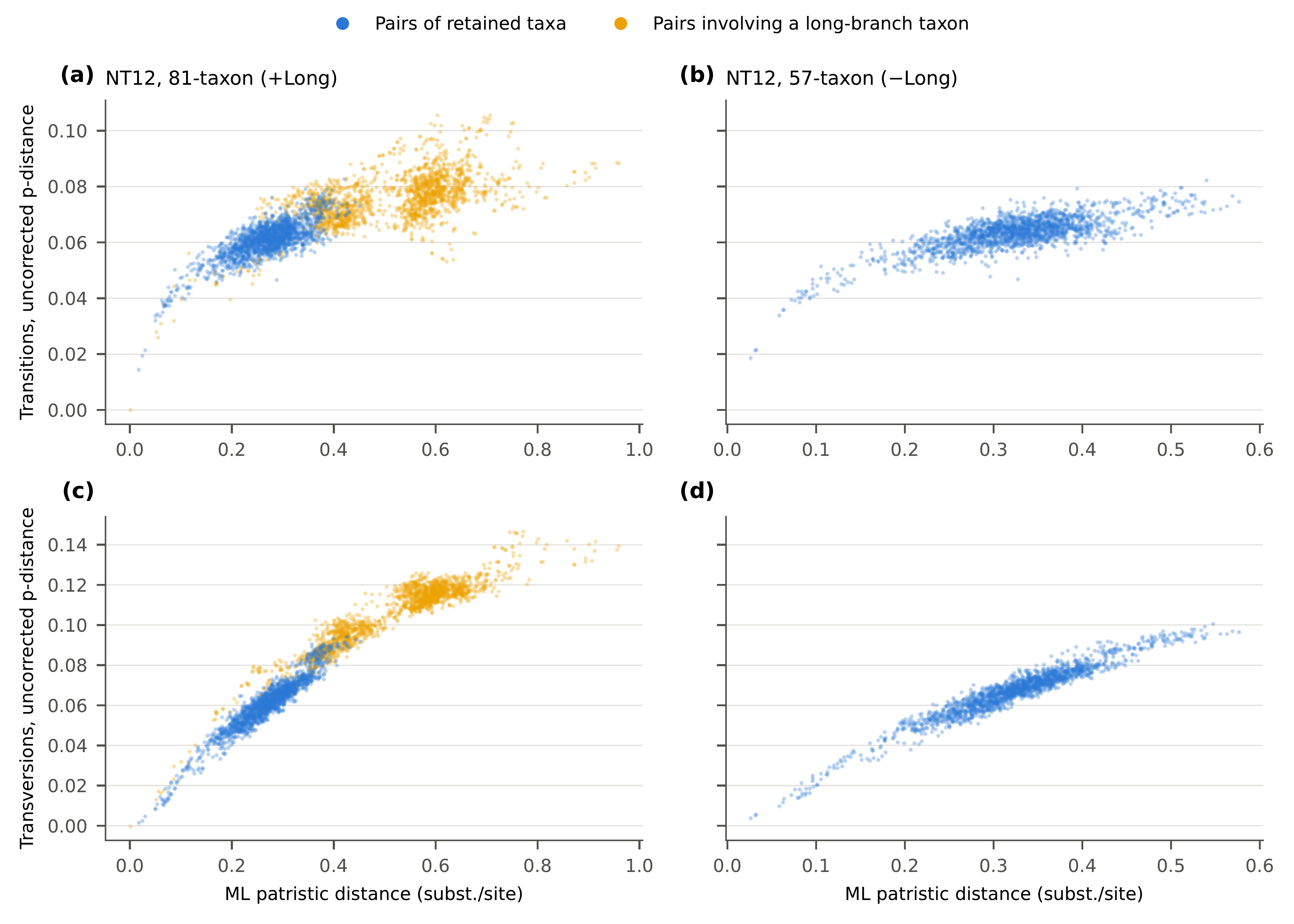

### Tenebrioid_mitogenome_Ko_Hwang_FigureS8.pdf

#### (a) NT12, 81 taxa (+Long)

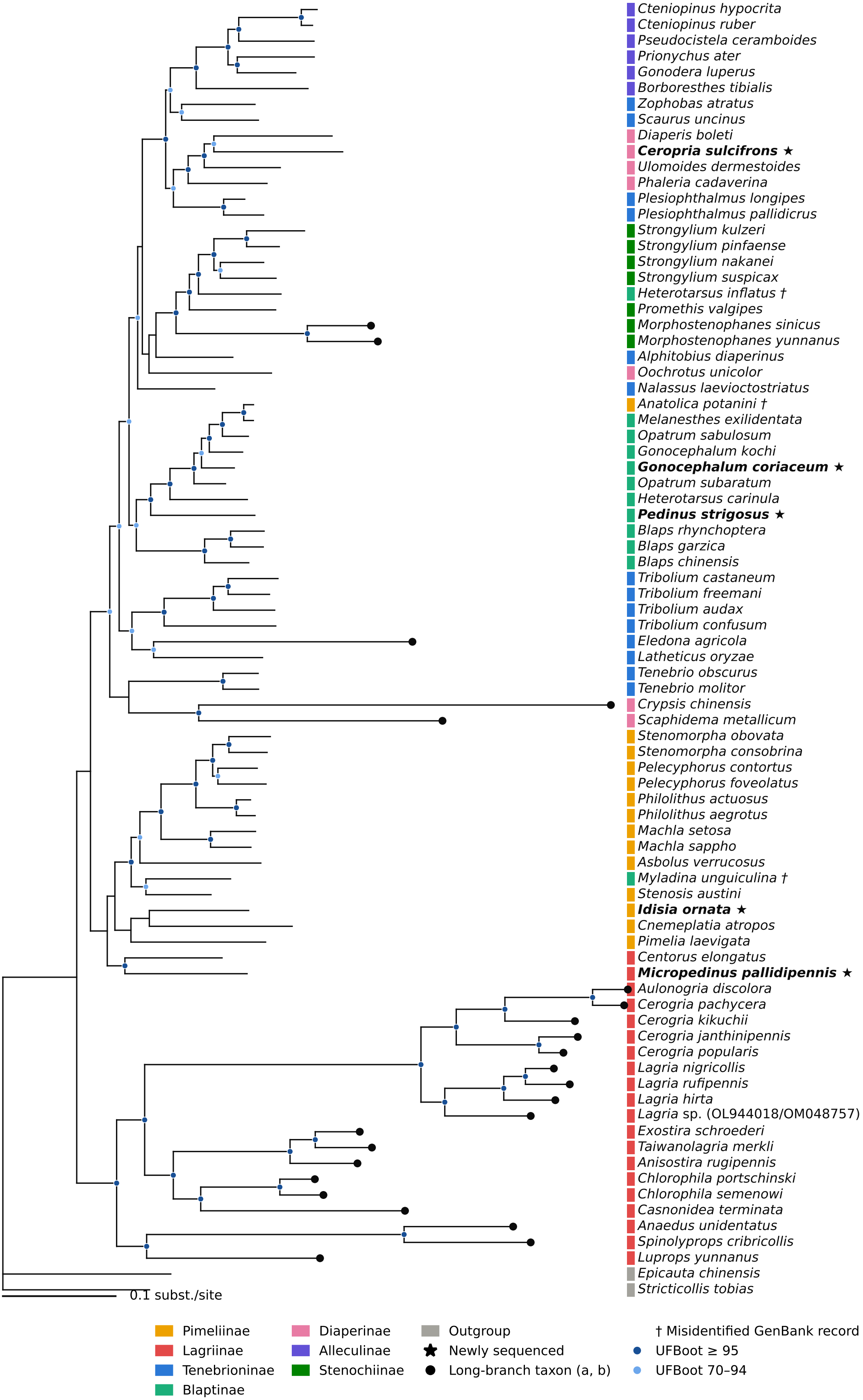

**(b) AA, 81 taxa (+Long)**

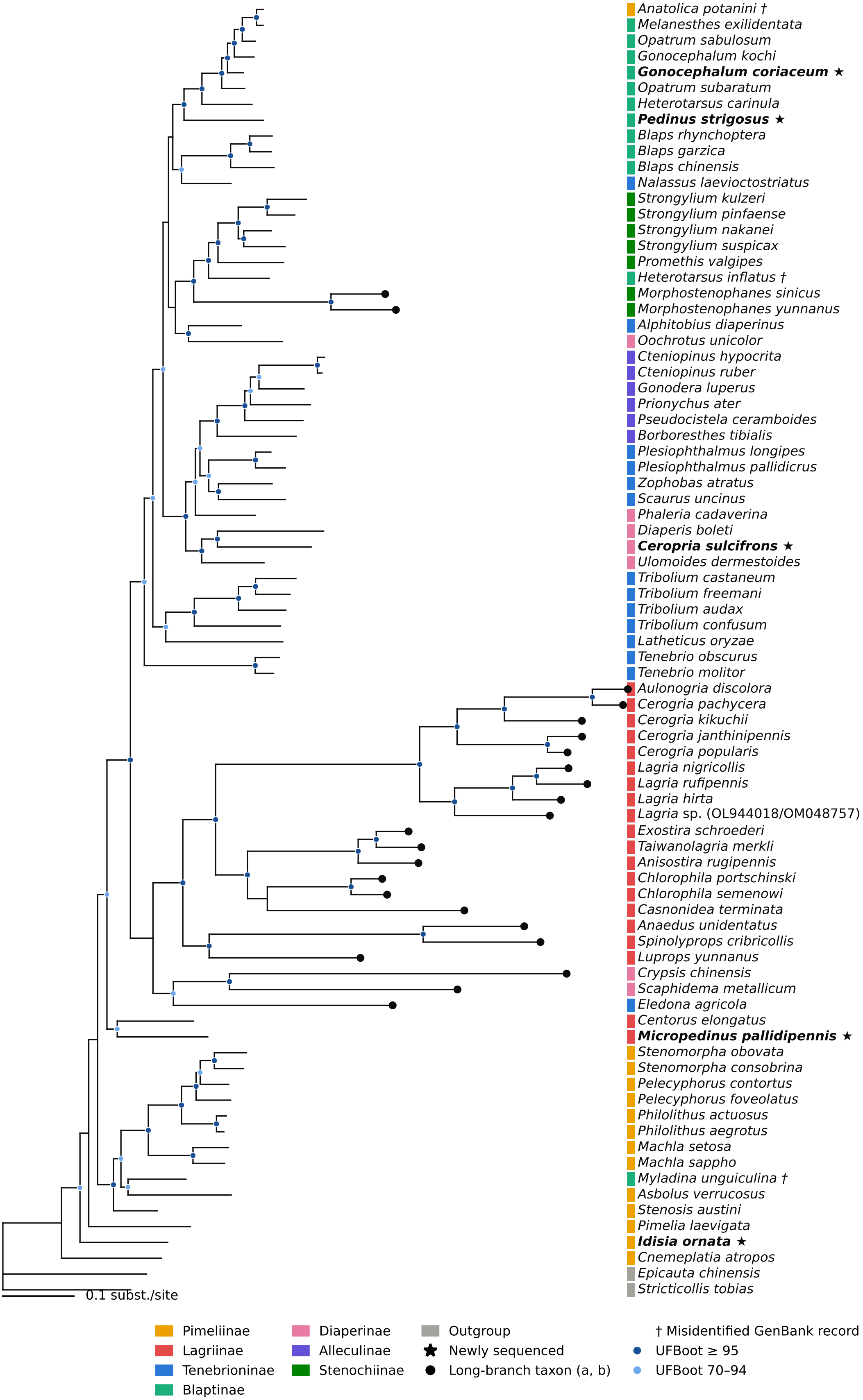

**(c) NT12, 57 taxa (−Long)**

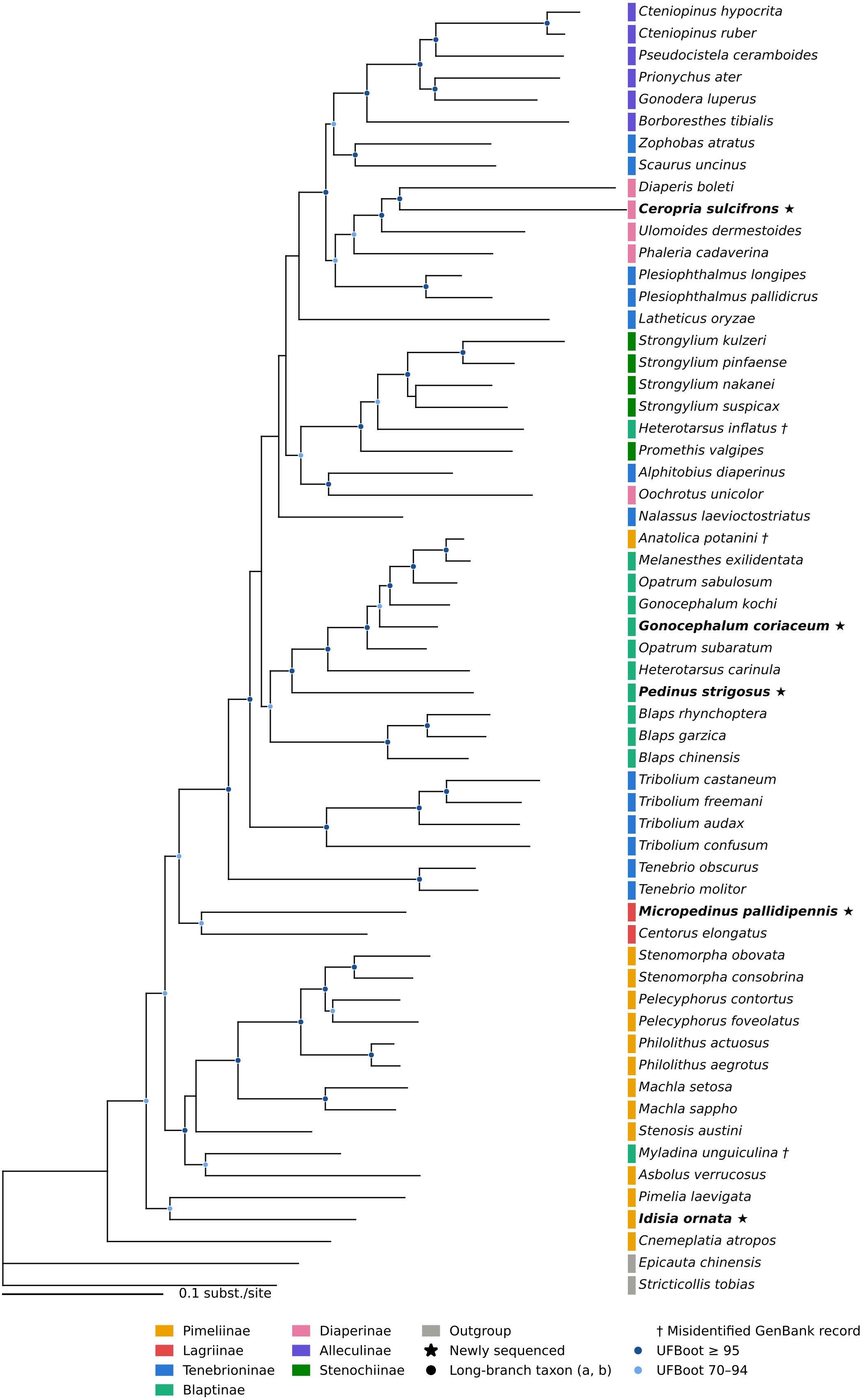

**(d) AA, 57 taxa (−Long)**

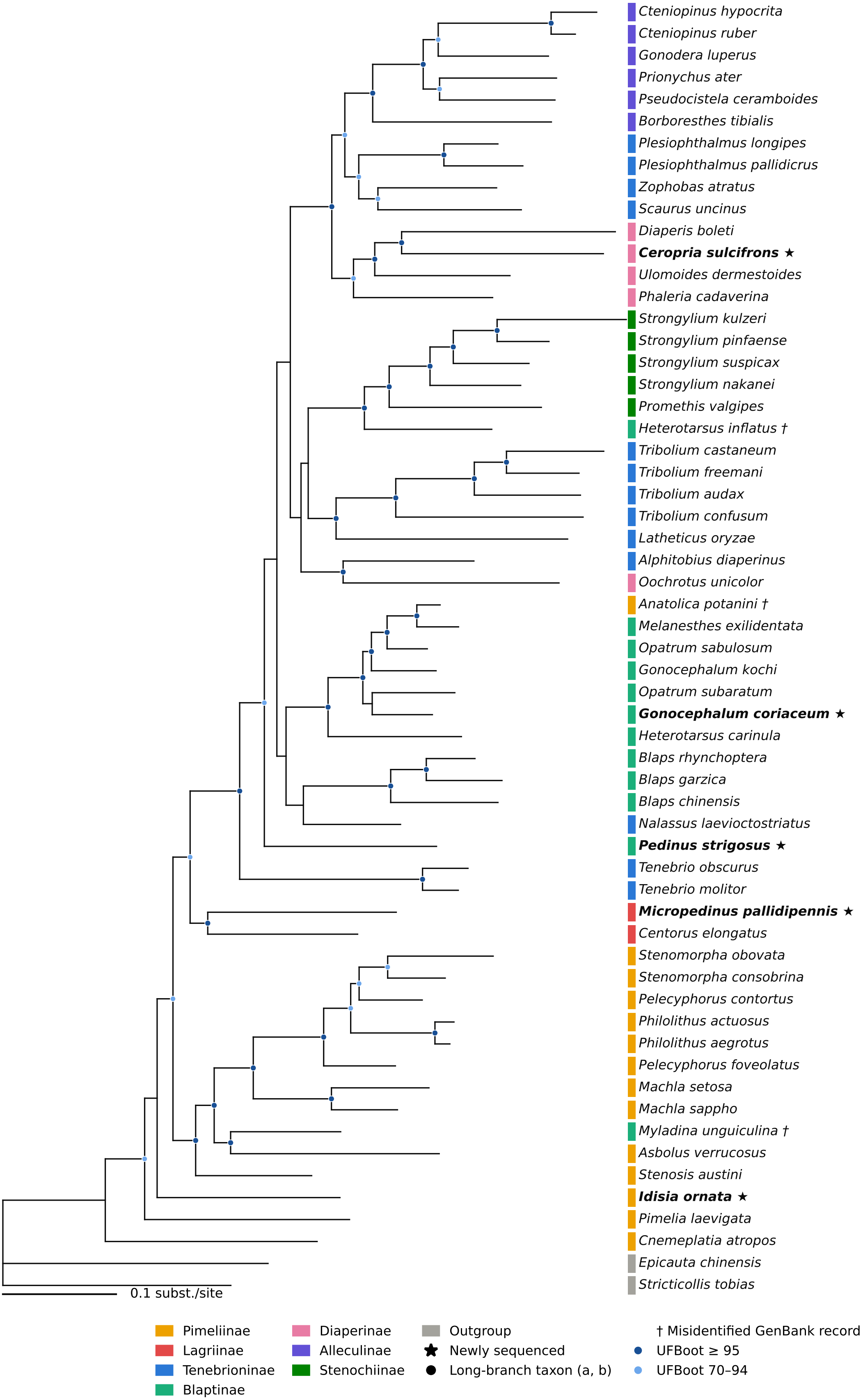

### Tenebrioid_mitogenome_Ko_Hwang_FigureS8_p1.tif

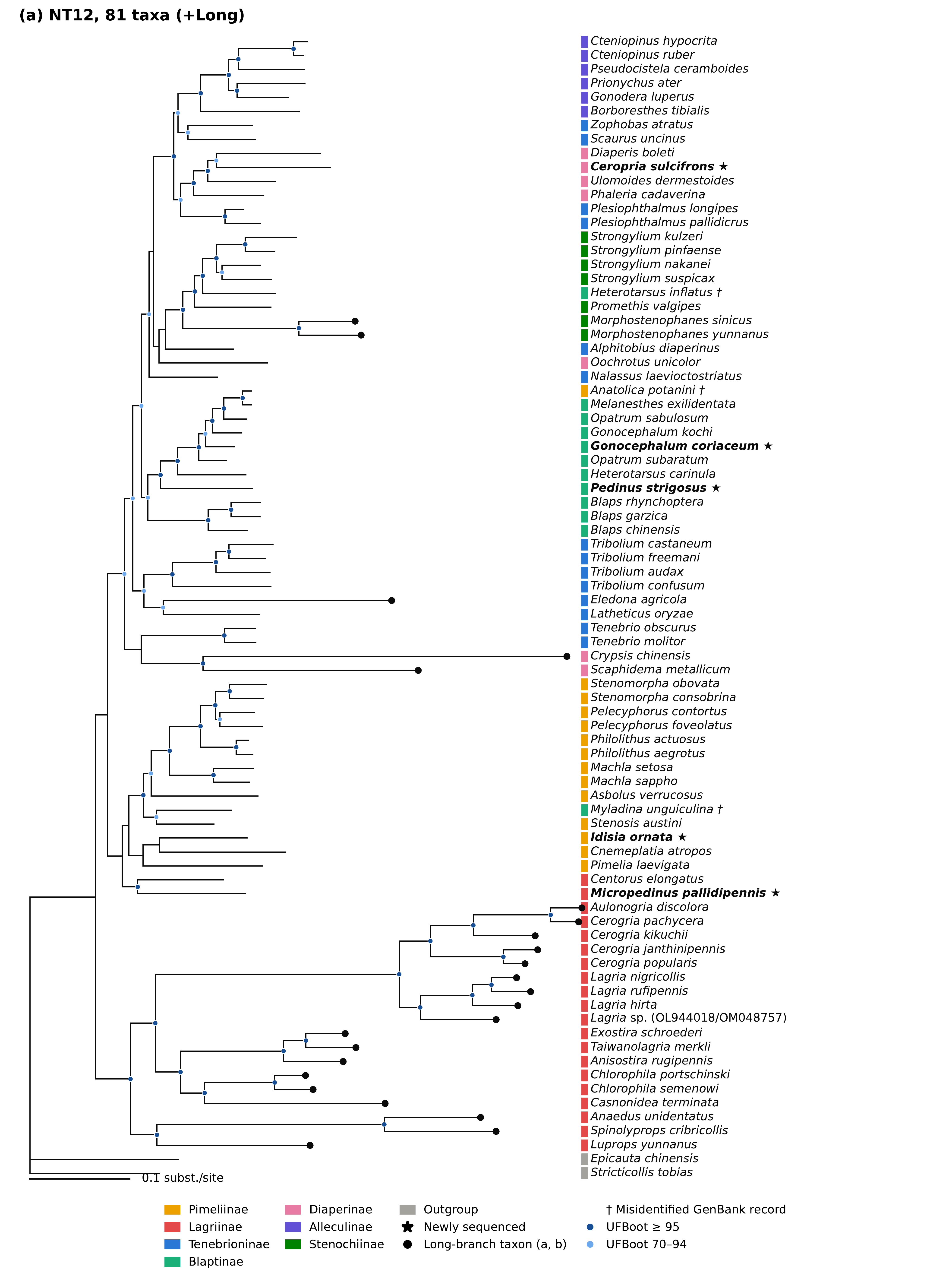

### Tenebrioid_mitogenome_Ko_Hwang_FigureS8_p2.tif

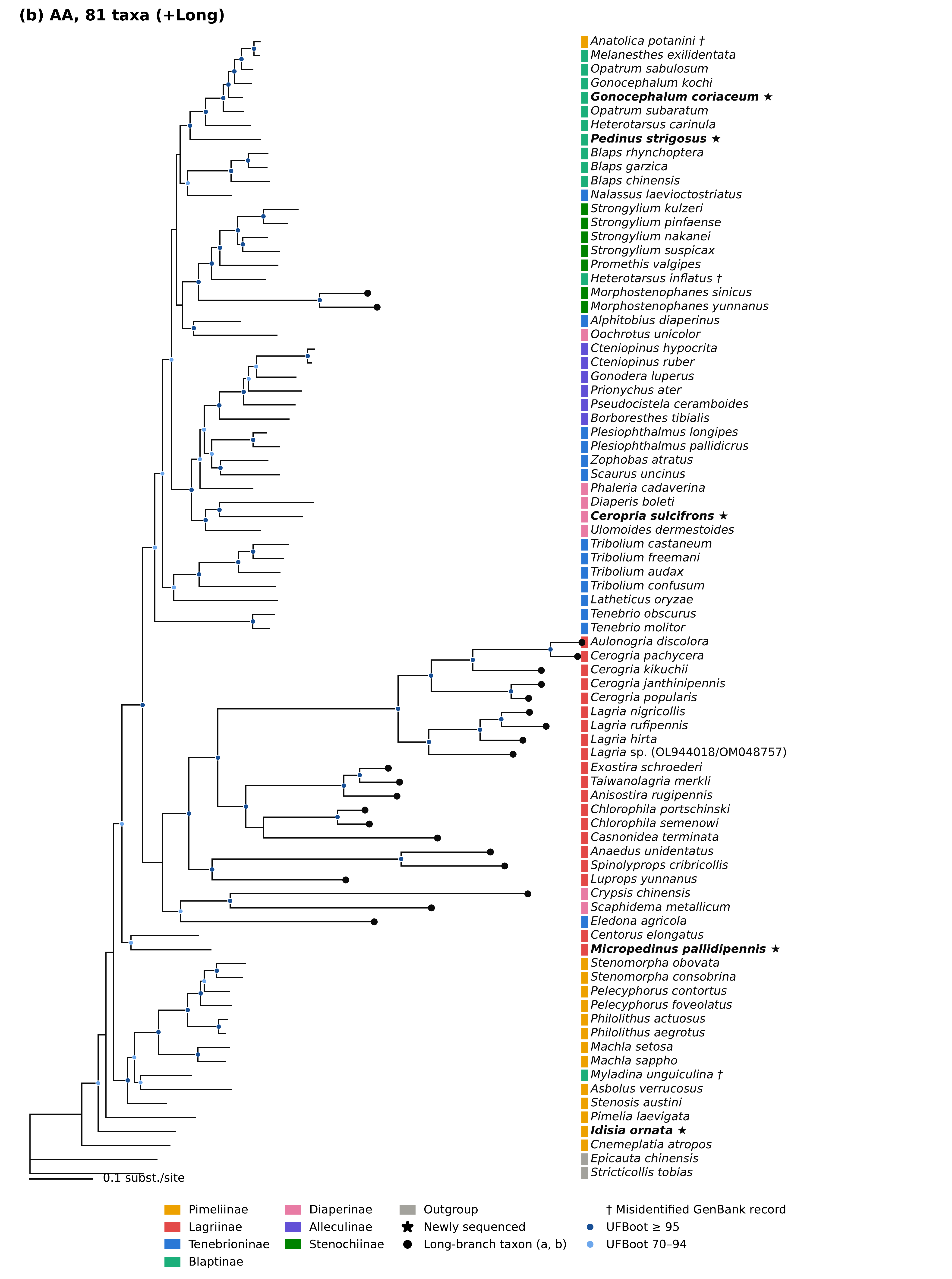

### Tenebrioid_mitogenome_Ko_Hwang_FigureS8_p3.tif

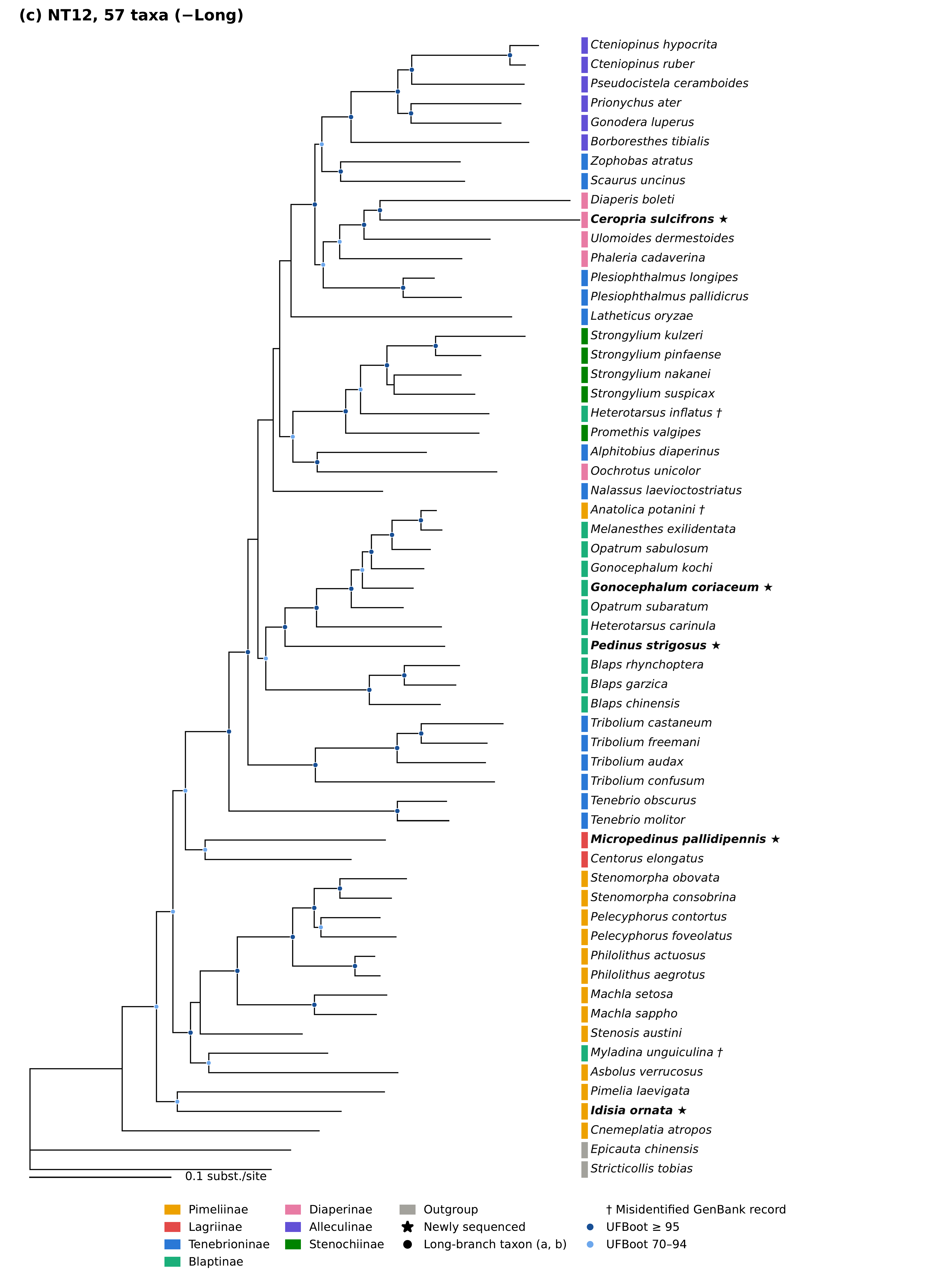

### Tenebrioid_mitogenome_Ko_Hwang_FigureS8_p4.tif

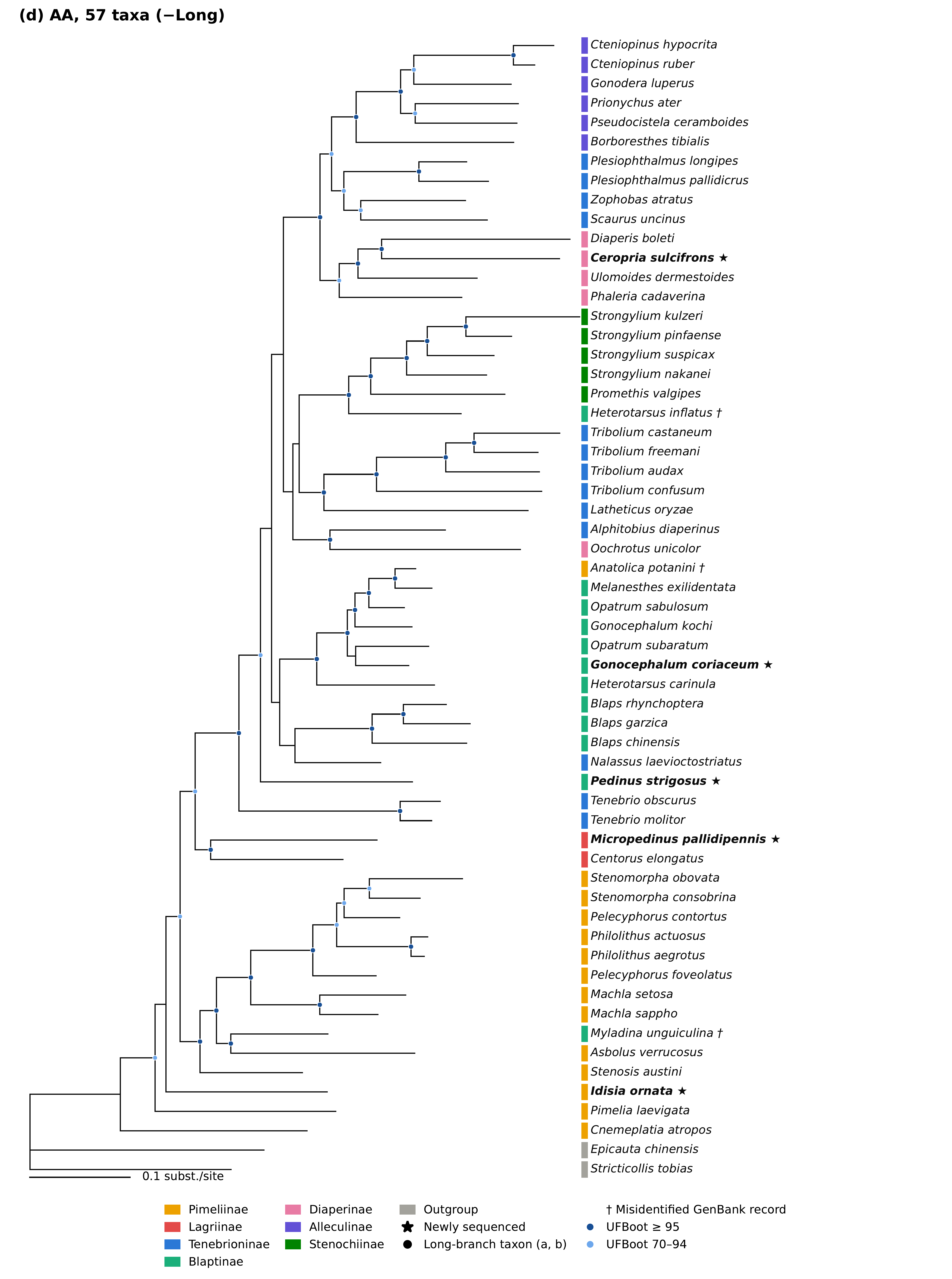

### Tenebrioid_mitogenome_Ko_Hwang_FigureS9.pdf

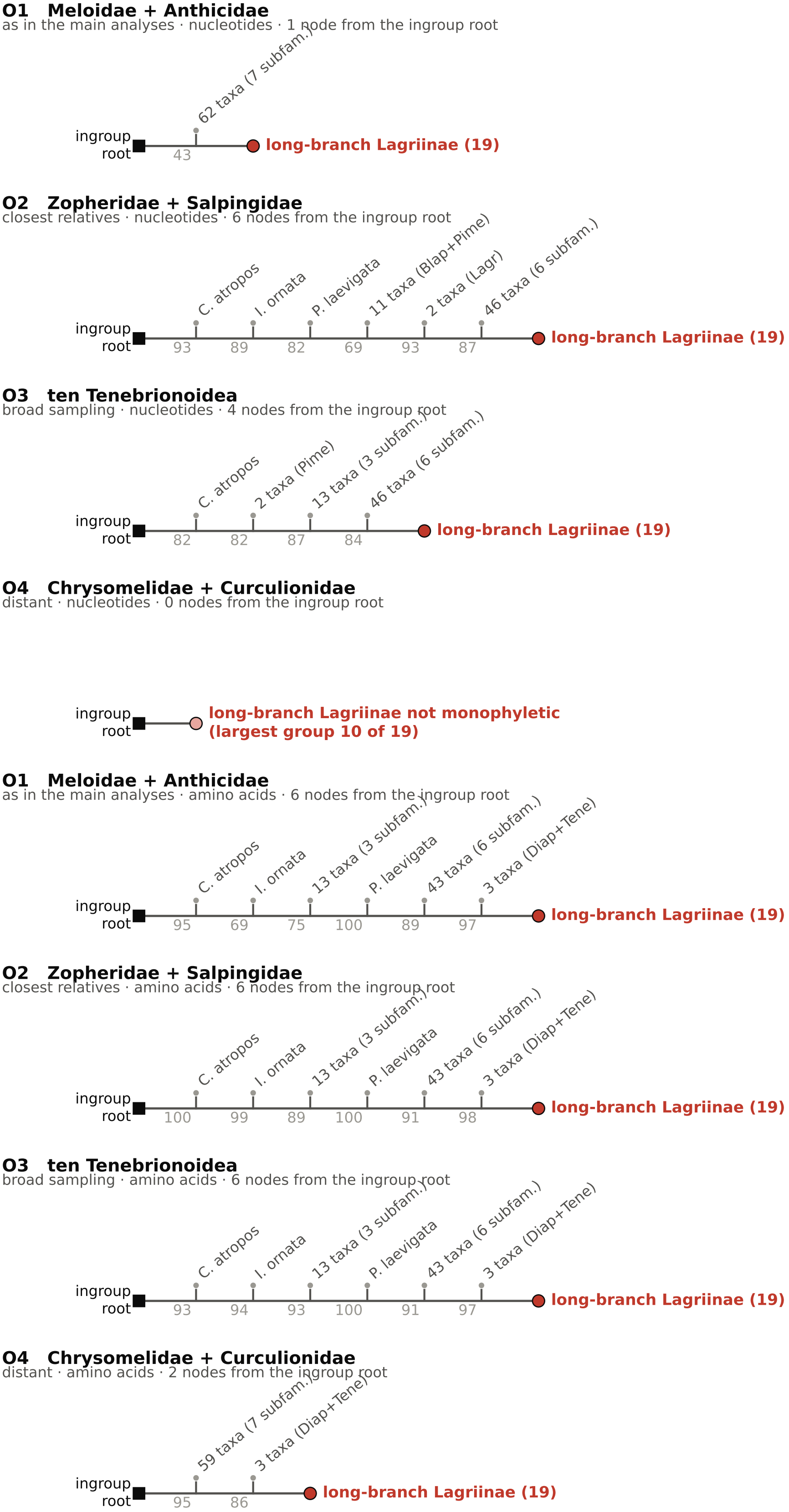

O1 Meloidae + Anthicidae
as in the main analyses · nucleotides · 1 node from the ingroup root
62 taxa (7 subfam.)
ingroup root
43
long-branch Lagriinae (19)

O2 Zopheridae + Salpingidae
closest relatives · nucleotides · 6 nodes from the ingroup root
C. atropos
I. ornata
P. laevigata
11 taxa (Blap+Pime)
2 taxa (Lagr)
46 taxa (6 subfam.)
ingroup root
93
89
82
69
93
87
long-branch Lagriinae (19)

O3 ten Tenebrionoidea
broad sampling · nucleotides · 4 nodes from the ingroup root
C. atropos
2 taxa (Pime)
13 taxa (3 subfam.)
46 taxa (6 subfam.)
ingroup root
82
82
87
84
long-branch Lagriinae (19)

O4 Chrysomelidae + Curculionidae
distant · nucleotides · 0 nodes from the ingroup root
ingroup root
long-branch Lagriinae not monophyletic (largest group 10 of 19)

O1 Meloidae + Anthicidae
as in the main analyses · amino acids · 6 nodes from the ingroup root
C. atropos
I. ornata
13 taxa (3 subfam.)
P. laevigata
43 taxa (6 subfam.)
3 taxa (Diap+Tene)
ingroup root
95
69
75
100
89
97
long-branch Lagriinae (19)

O2 Zopheridae + Salpingidae
closest relatives · amino acids · 6 nodes from the ingroup root
C. atropos
I. ornata
13 taxa (3 subfam.)
P. laevigata
43 taxa (6 subfam.)
3 taxa (Diap+Tene)
ingroup root
100
99
89
100
91
98
long-branch Lagriinae (19)

O3 ten Tenebrionoidea
broad sampling · amino acids · 6 nodes from the ingroup root
C. atropos
I. ornata
13 taxa (3 subfam.)
P. laevigata
43 taxa (6 subfam.)
3 taxa (Diap+Tene)
ingroup root
93
94
93
100
91
97
long-branch Lagriinae (19)

O4 Chrysomelidae + Curculionidae
distant · amino acids · 2 nodes from the ingroup root
59 taxa (7 subfam.)
3 taxa (Diap+Tene)
ingroup root
95
86
long-branch Lagriinae (19)

### Tenebrioid_mitogenome_Ko_Hwang_FigureS9.tif

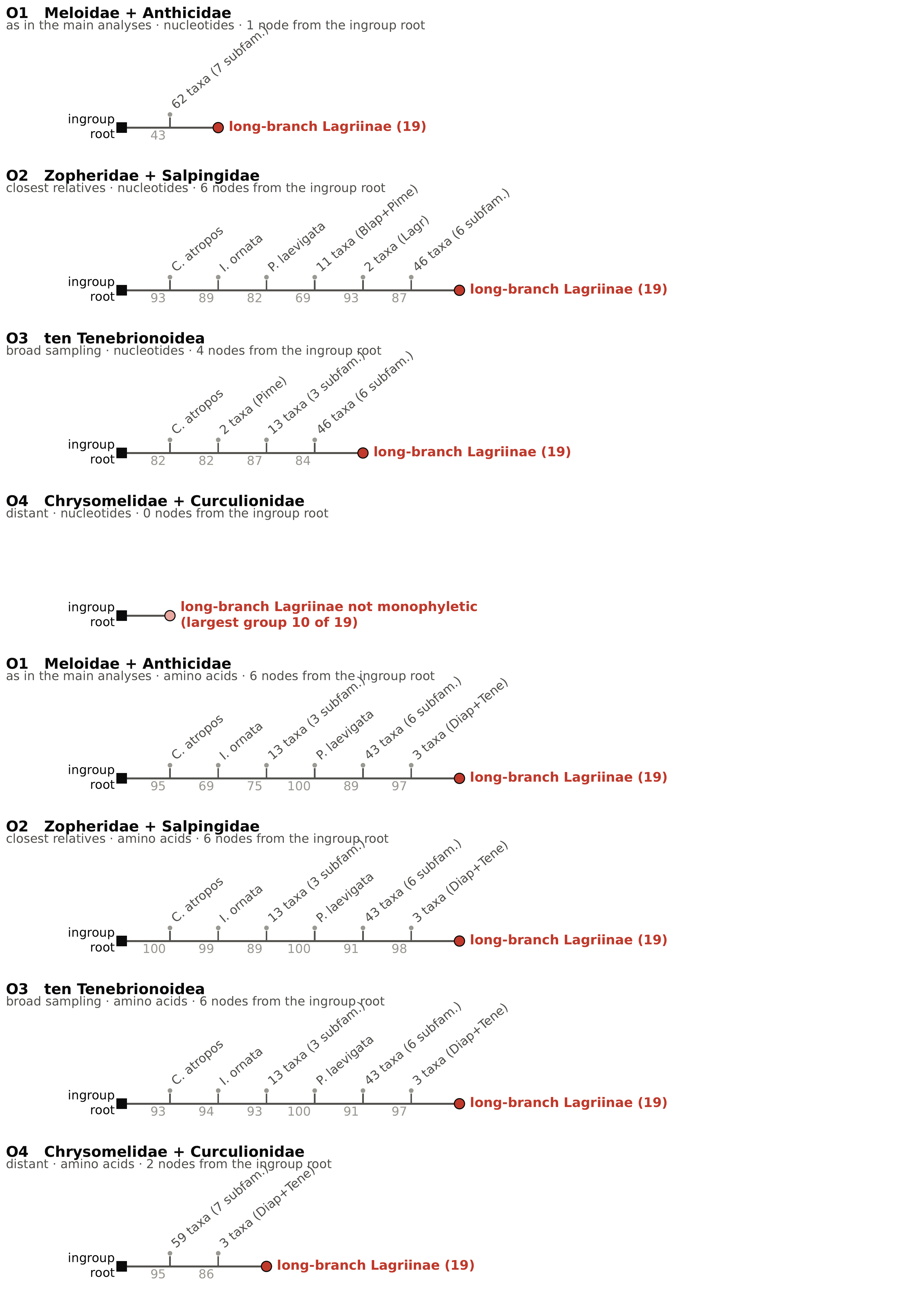

### Tenebrioid_mitogenome_Ko_Hwang_FigureS10.pdf

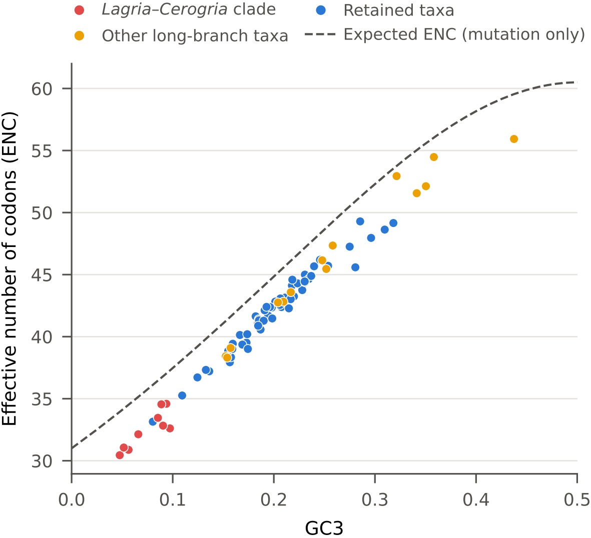

*Lagria–Cerogria* clade
Other long-branch taxa
Retained taxa
Expected ENC (mutation only)
Effective number of codons (ENC)
60
55
50
45
40
35
30
0.0
0.1
0.2
0.3
0.4
0.5
GC3

### Tenebrioid_mitogenome_Ko_Hwang_FigureS10.tif

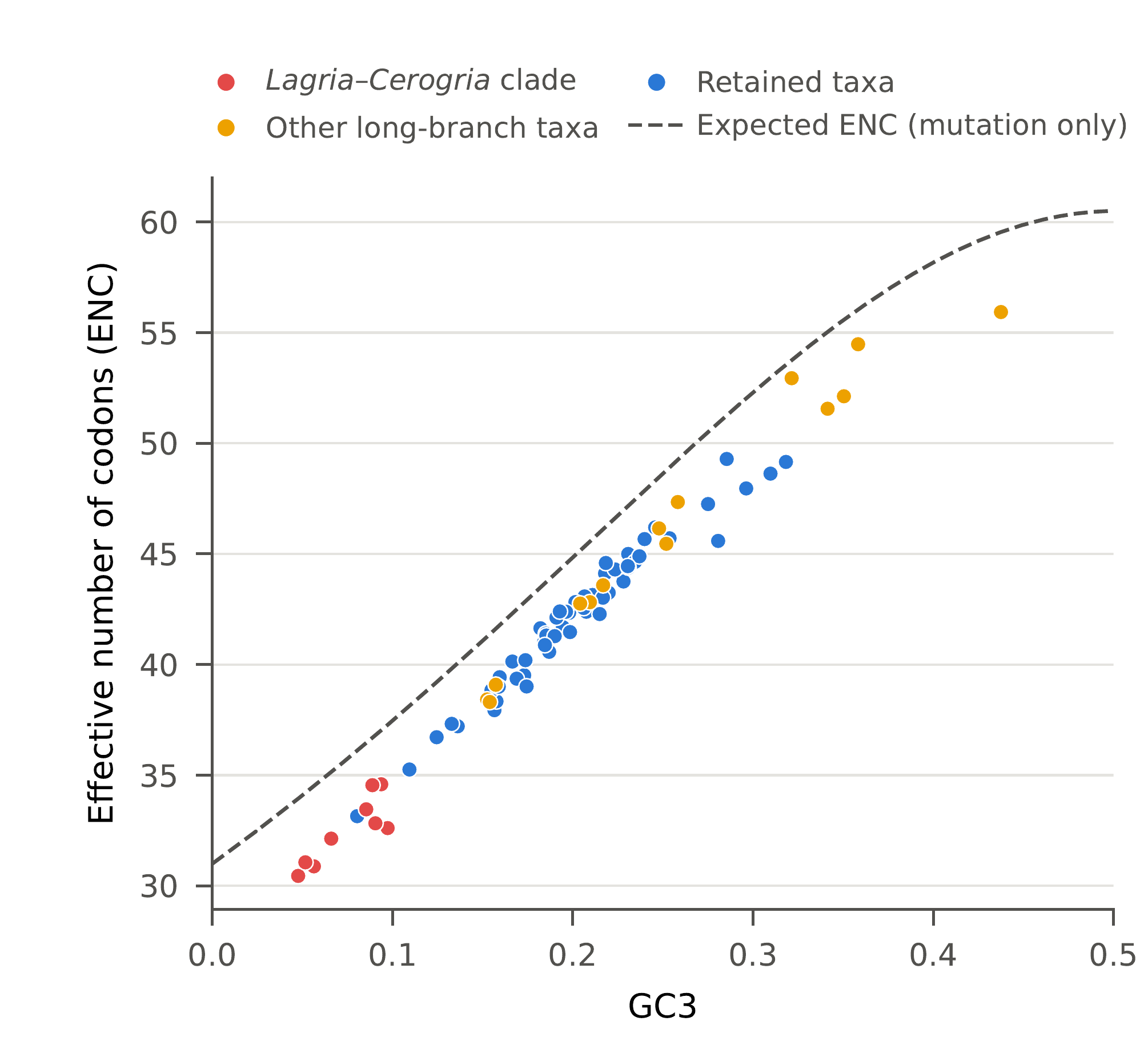

### Tenebrioid_mitogenome_Ko_Hwang_FigureS11.tif

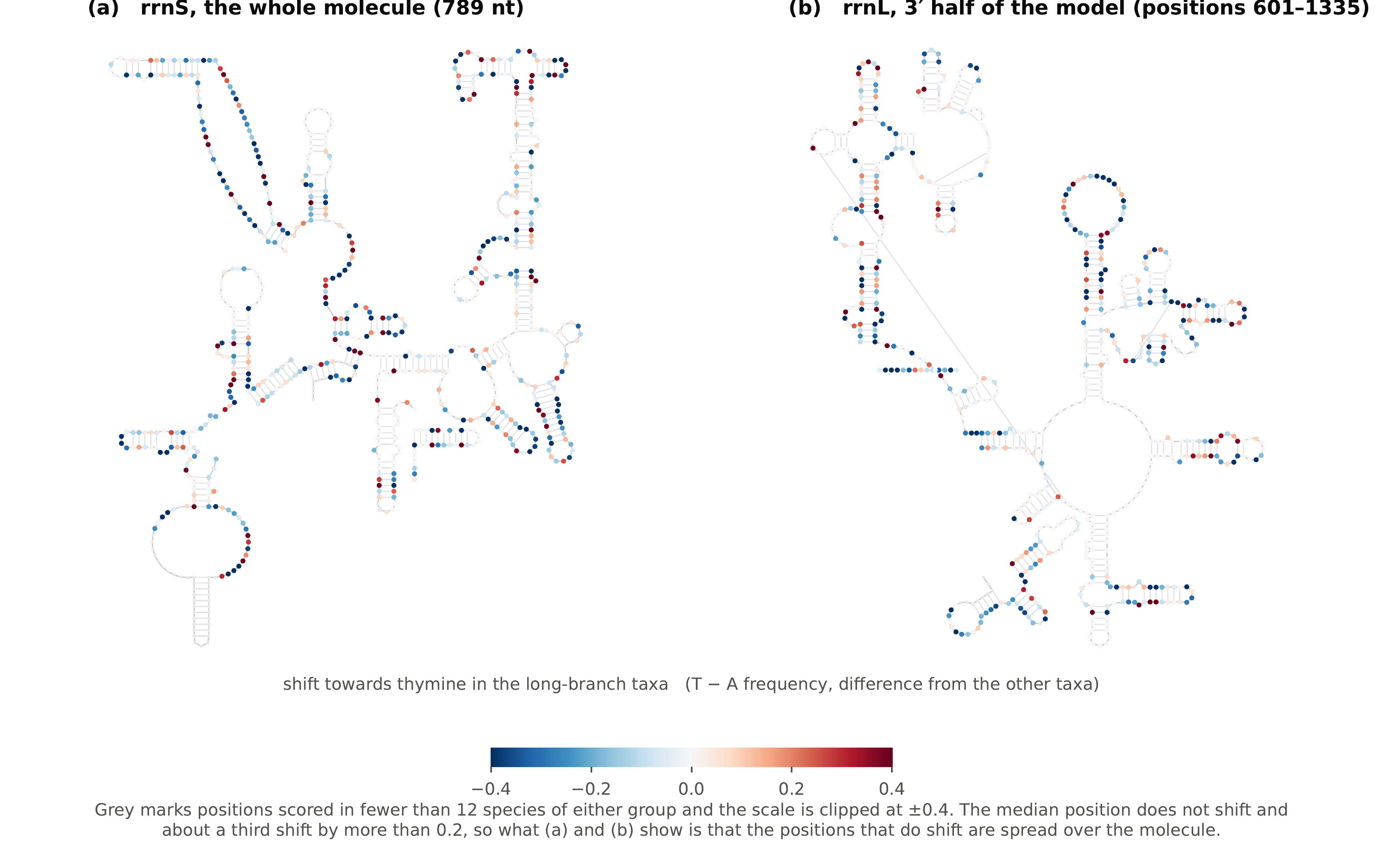

### Tenebrioid_mitogenome_Ko_Hwang_FigureS12.tif

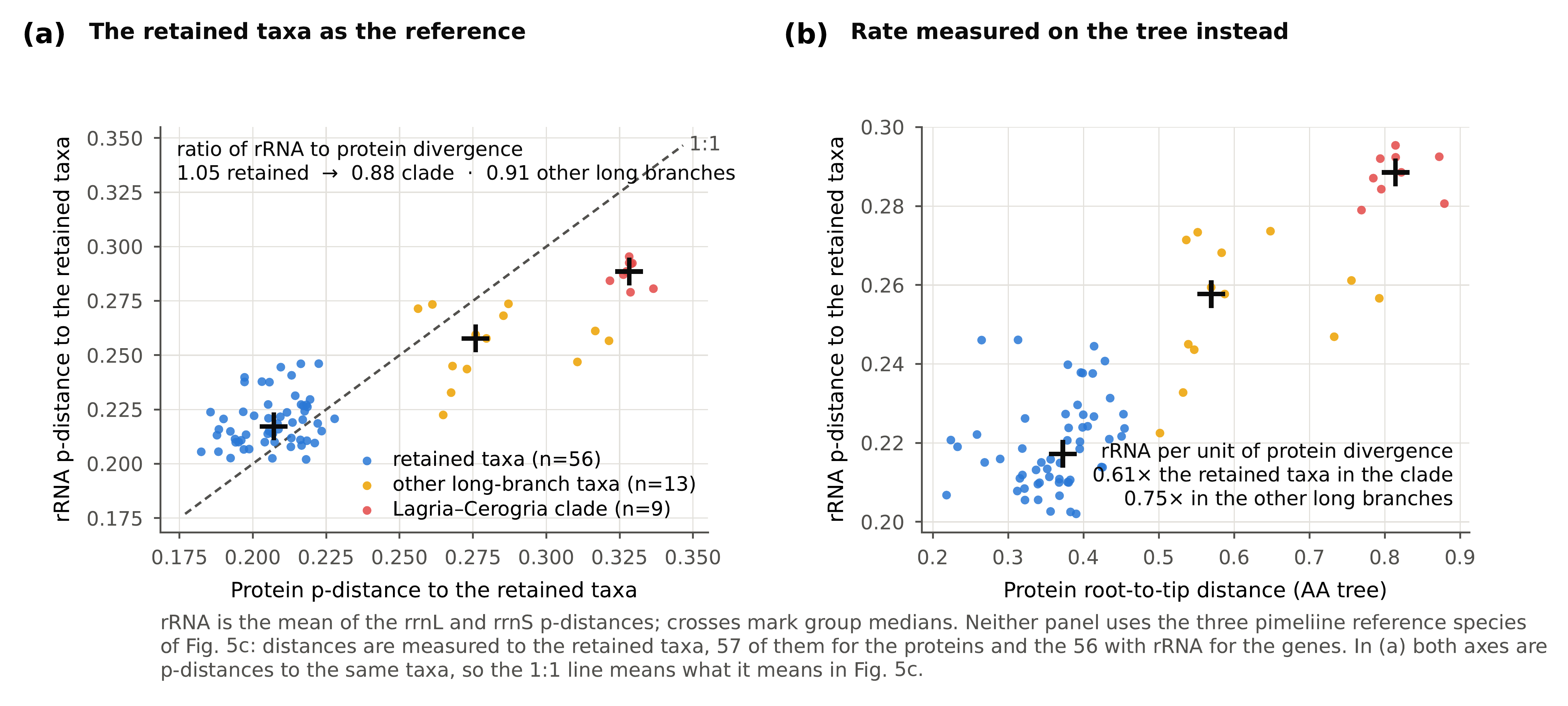

### Tenebrioid_mitogenome_Ko_Hwang_FigureS13.pdf

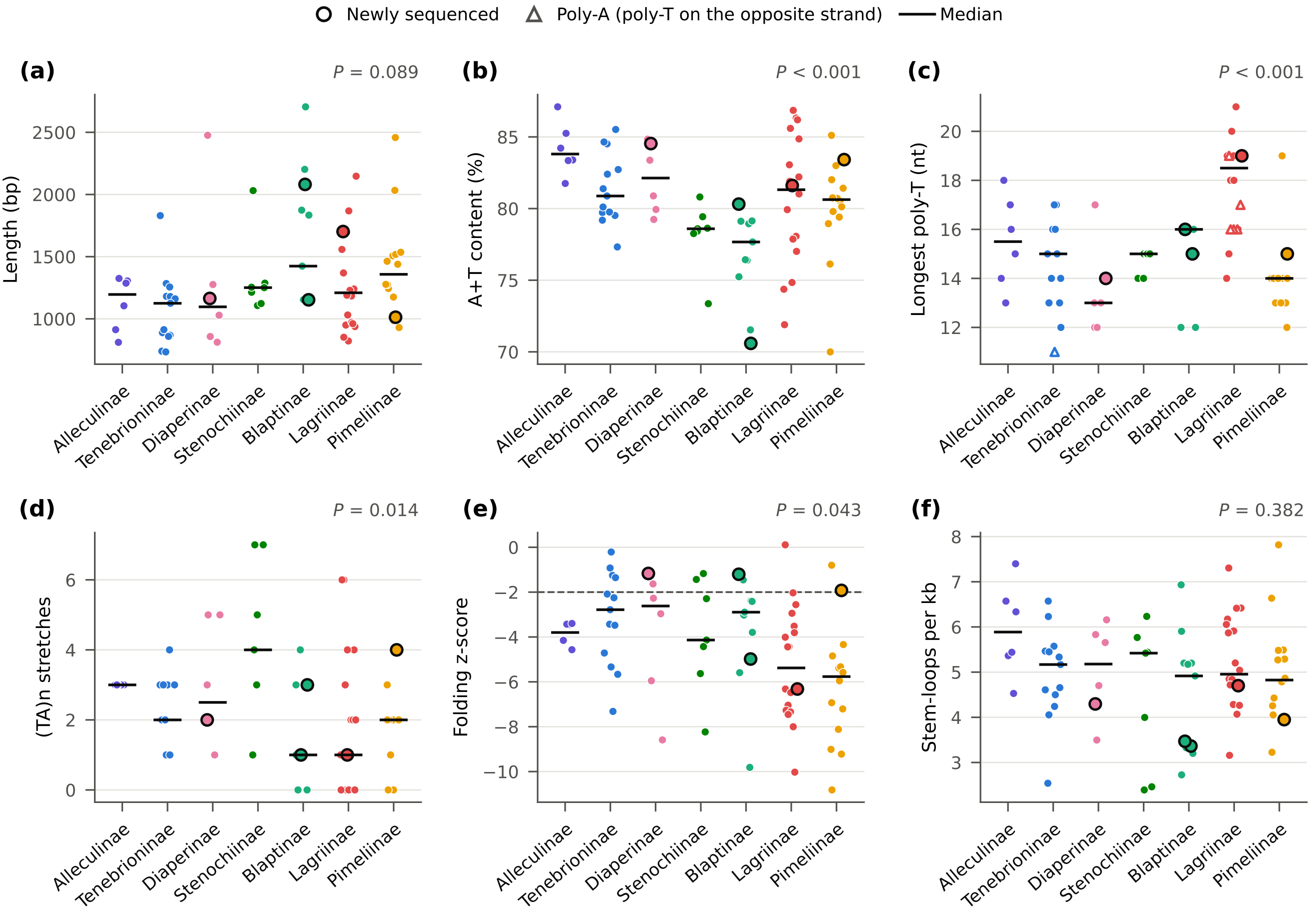

Newly sequenced
Poly-A (poly-T on the opposite strand)
Median

(a)
P = 0.089
Length (bp)
2500
2000
1500
1000
Alleculinae
Tenebrioninae
Diaperinae
Stenochiinae
Blaptinae
Lagriinae
Pimeliinae

(b)
P < 0.001
A+T content (%)
85
80
75
70
Alleculinae
Tenebrioninae
Diaperinae
Stenochiinae
Blaptinae
Lagriinae
Pimeliinae

(c)
P < 0.001
Longest poly-T (nt)
20
18
16
14
12
Alleculinae
Tenebrioninae
Diaperinae
Stenochiinae
Blaptinae
Lagriinae
Pimeliinae

(d)
P = 0.014
(TA)n stretches
6
4
2
0
Alleculinae
Tenebrioninae
Diaperinae
Stenochiinae
Blaptinae
Lagriinae
Pimeliinae

(e)
P = 0.043
Folding z-score
0
−2
−4
−6
−8
−10
Alleculinae
Tenebrioninae
Diaperinae
Stenochiinae
Blaptinae
Lagriinae
Pimeliinae

(f)
P = 0.382
Stem-loops per kb
8
7
6
5
4
3
Alleculinae
Tenebrioninae
Diaperinae
Stenochiinae
Blaptinae
Lagriinae
Pimeliinae

### Tenebrioid_mitogenome_Ko_Hwang_FigureS13.tif

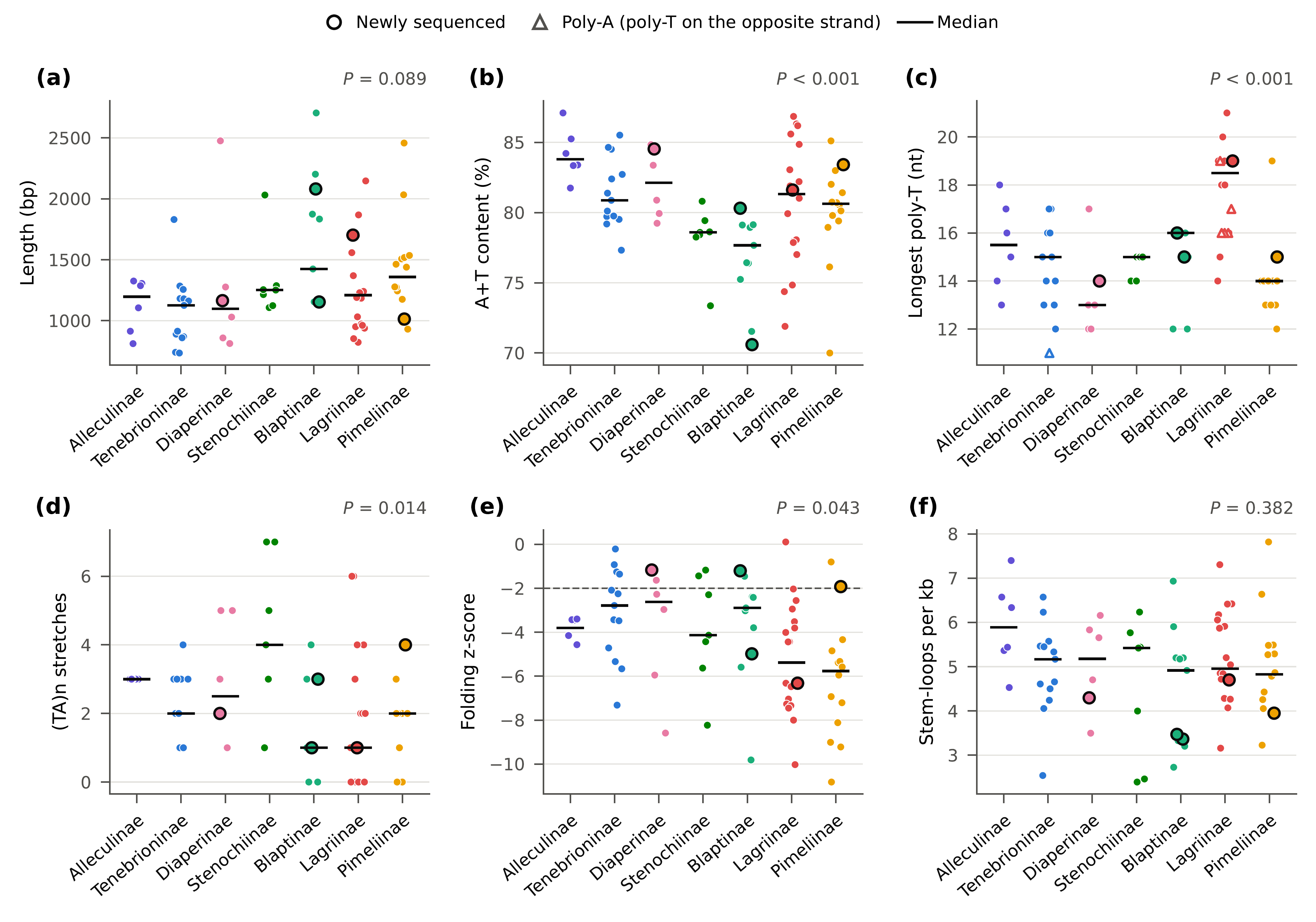

### Tenebrioid_mitogenome_Ko_Hwang_FigureS14.pdf

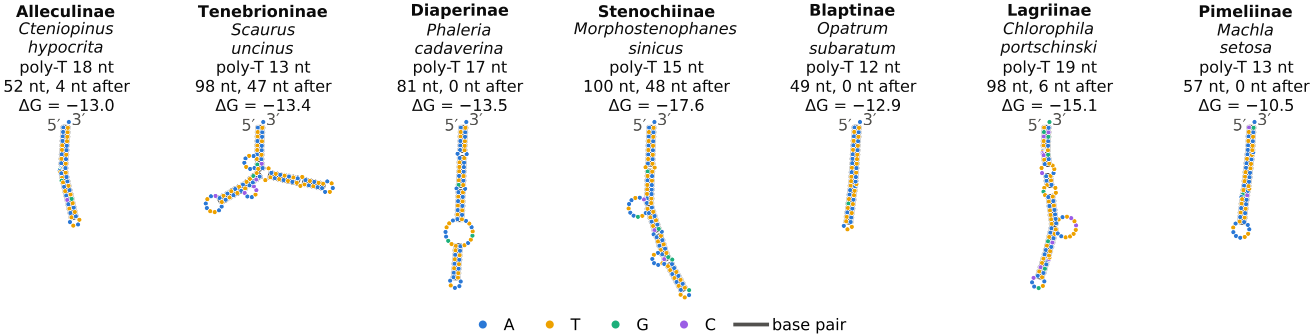

**Alleculinae**
*Cteniopinus hypocrita*
poly-T 18 nt
52 nt, 4 nt after
ΔG = −13.0
5′ 3′

**Tenebrioninae**
*Scaurus uncinus*
poly-T 13 nt
98 nt, 47 nt after
ΔG = −13.4
5′ 3′

**Diaperinae**
*Phaleria cadaverina*
poly-T 17 nt
81 nt, 0 nt after
ΔG = −13.5
5′ 3′

**Stenochiinae**
*Morphostenophanes sinicus*
poly-T 15 nt
100 nt, 48 nt after
ΔG = −17.6
5′ 3′

**Blaptinae**
*Opatrum subaratum*
poly-T 12 nt
49 nt, 0 nt after
ΔG = −12.9
5′ 3′

**Lagriinae**
*Chlorophila portschinski*
poly-T 19 nt
98 nt, 6 nt after
ΔG = −15.1
5′ 3′

**Pimeliinae**
*Machla setosa*
poly-T 13 nt
57 nt, 0 nt after
ΔG = −10.5
5′ 3′

A
T
G
C
base pair

### Tenebrioid_mitogenome_Ko_Hwang_FigureS14.tif

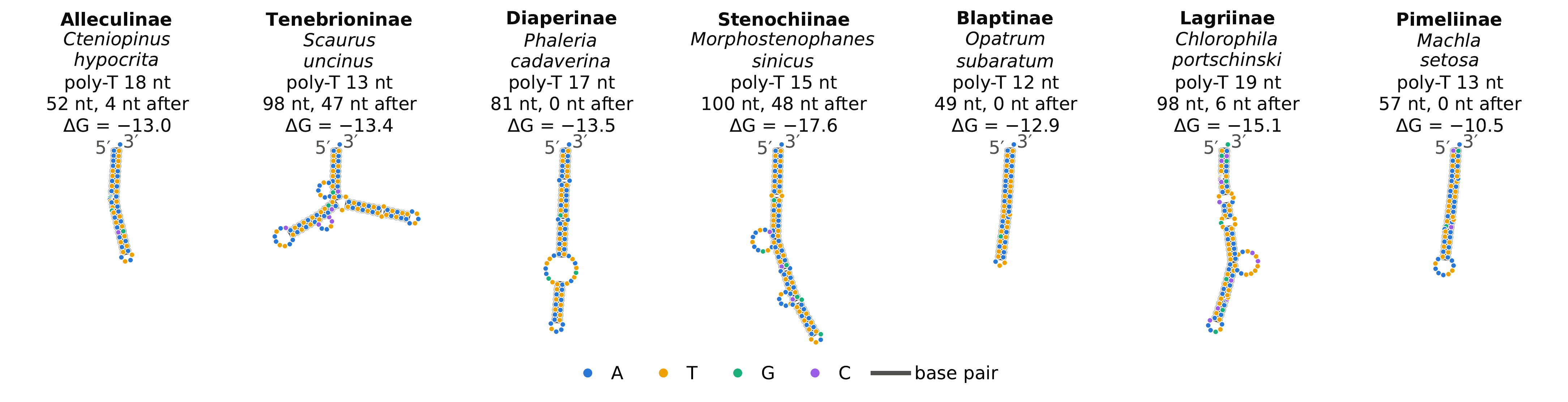

### Tenebrioid_mitogenome_Ko_Hwang_FigureS15.pdf

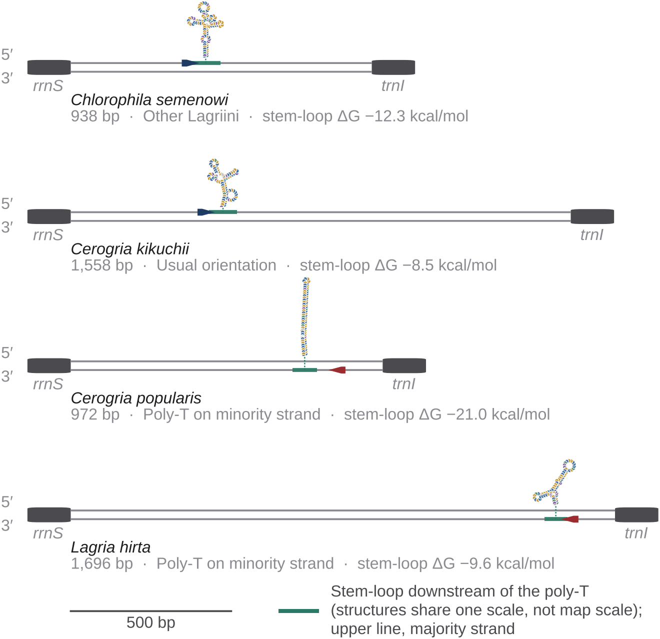

5′
3′
rrnS
trnI
Chlorophila semenowi
938 bp · Other Lagriini · stem-loop ΔG −12.3 kcal/mol
5′
3′
rrnS
trnI
Cerogria kikuchii
1,558 bp · Usual orientation · stem-loop ΔG −8.5 kcal/mol
5′
3′
rrnS
trnI
Cerogria popularis
972 bp · Poly-T on minority strand · stem-loop ΔG −21.0 kcal/mol
5′
3′
rrnS
trnI
Lagria hirta
1,696 bp · Poly-T on minority strand · stem-loop ΔG −9.6 kcal/mol
500 bp
Stem-loop downstream of the poly-T
(structures share one scale, not map scale);
upper line, majority strand

### Tenebrioid_mitogenome_Ko_Hwang_FigureS15.tif

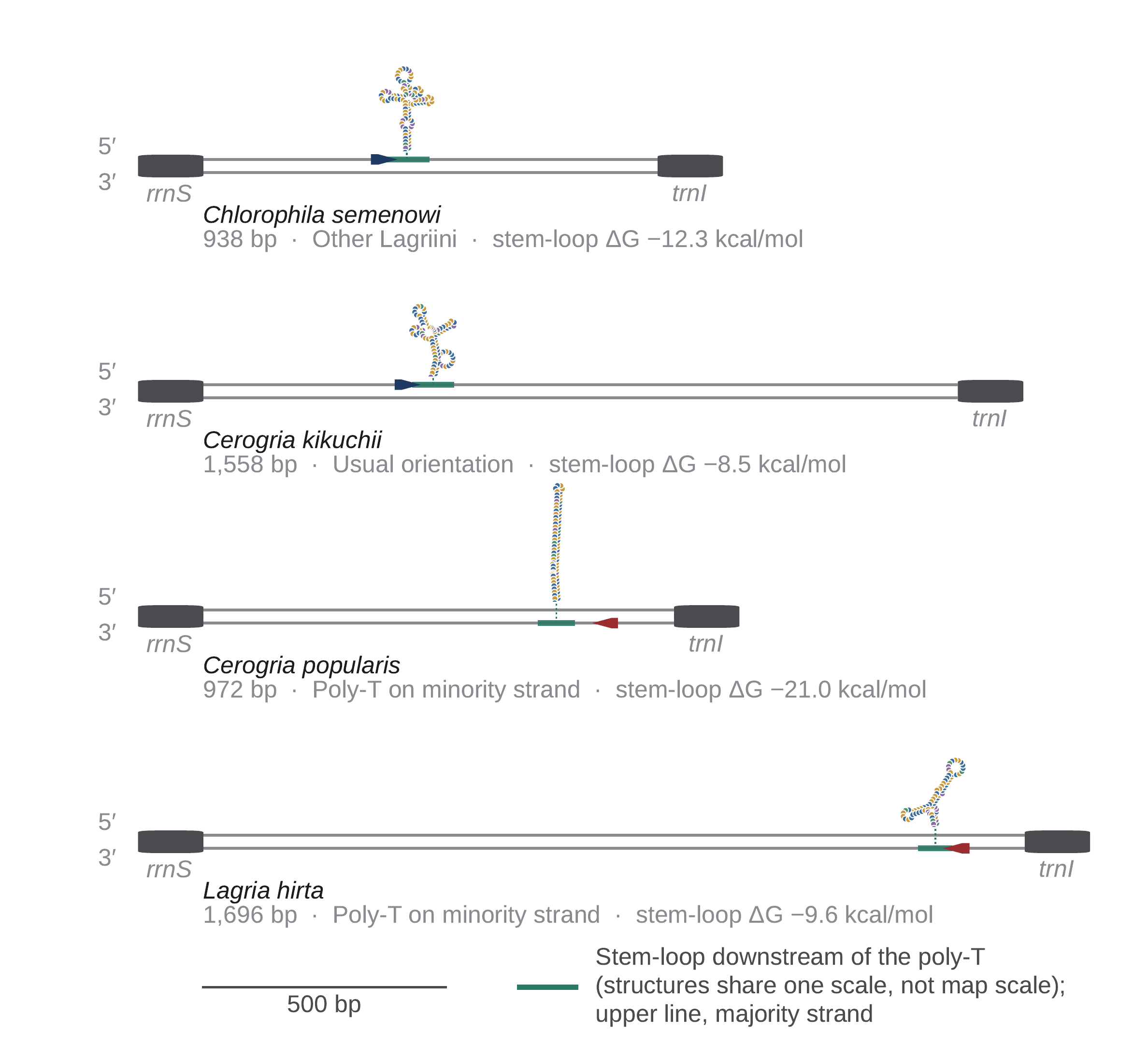

### Tenebrioid_mitogenome_Ko_Hwang_FigureS16.pdf

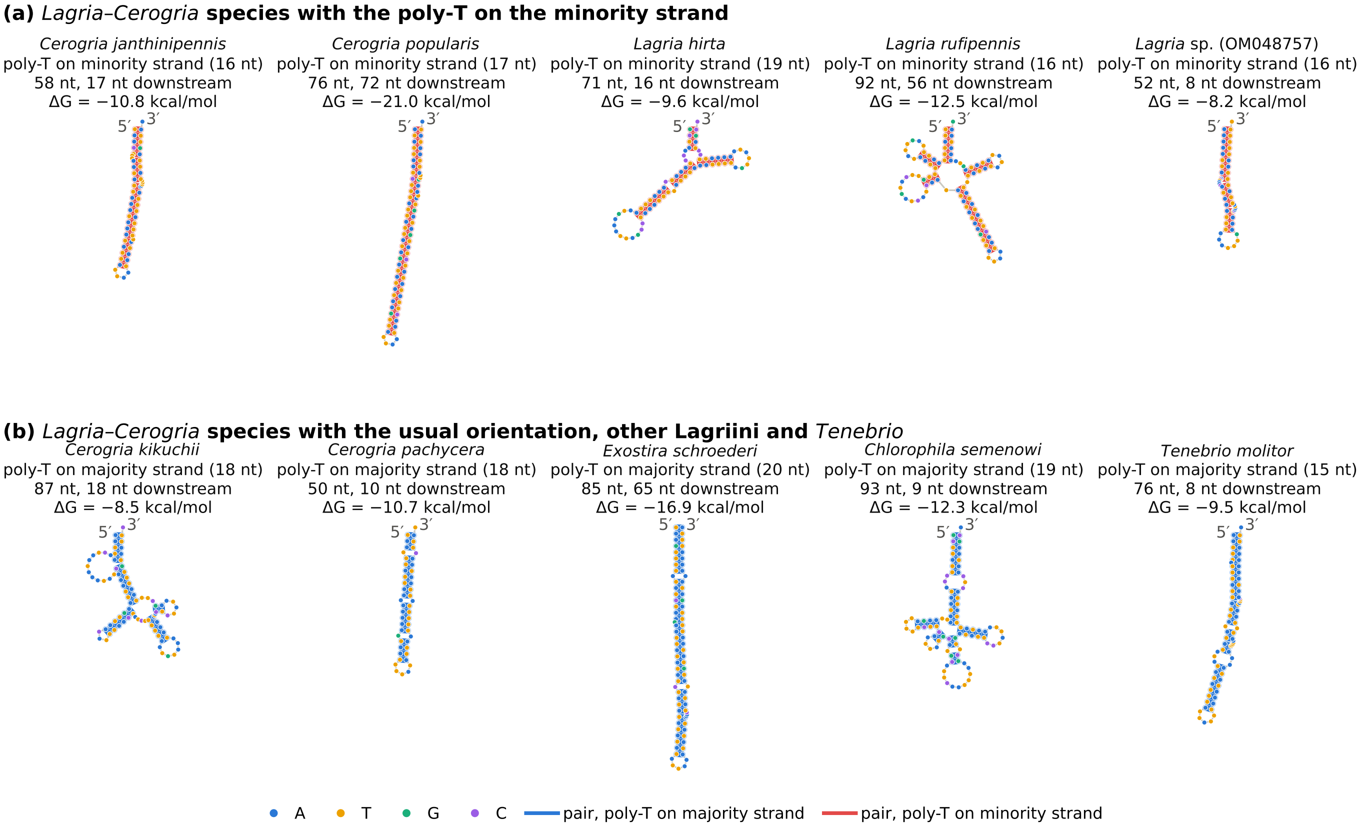

(a) Lagria–Cerogria species with the poly-T on the minority strand

Cerogria janthinipennis
poly-T on minority strand (16 nt)
58 nt, 17 nt downstream
ΔG = −10.8 kcal/mol
5′ 3′

Cerogria popularis
poly-T on minority strand (17 nt)
76 nt, 72 nt downstream
ΔG = −21.0 kcal/mol
5′ 3′

Lagria hirta
poly-T on minority strand (19 nt)
71 nt, 16 nt downstream
ΔG = −9.6 kcal/mol
5′ 3′

Lagria rufipennis
poly-T on minority strand (16 nt)
92 nt, 56 nt downstream
ΔG = −12.5 kcal/mol
5′ 3′

Lagria sp. (OM048757)
poly-T on minority strand (16 nt)
52 nt, 8 nt downstream
ΔG = −8.2 kcal/mol
5′ 3′

(b) Lagria–Cerogria species with the usual orientation, other Lagriini and Tenebrio

Cerogria kikuchii
poly-T on majority strand (18 nt)
87 nt, 18 nt downstream
ΔG = −8.5 kcal/mol
5′ 3′

Cerogria pachycera
poly-T on majority strand (18 nt)
50 nt, 10 nt downstream
ΔG = −10.7 kcal/mol
5′ 3′

Exostira schroederi
poly-T on majority strand (20 nt)
85 nt, 65 nt downstream
ΔG = −16.9 kcal/mol
5′ 3′

Chlorophila semenowi
poly-T on majority strand (19 nt)
93 nt, 9 nt downstream
ΔG = −12.3 kcal/mol
5′ 3′

Tenebrio molitor
poly-T on majority strand (15 nt)
76 nt, 8 nt downstream
ΔG = −9.5 kcal/mol
5′ 3′

A
T
G
C
pair, poly-T on majority strand
pair, poly-T on minority strand

### Tenebrioid_mitogenome_Ko_Hwang_FigureS16.tif

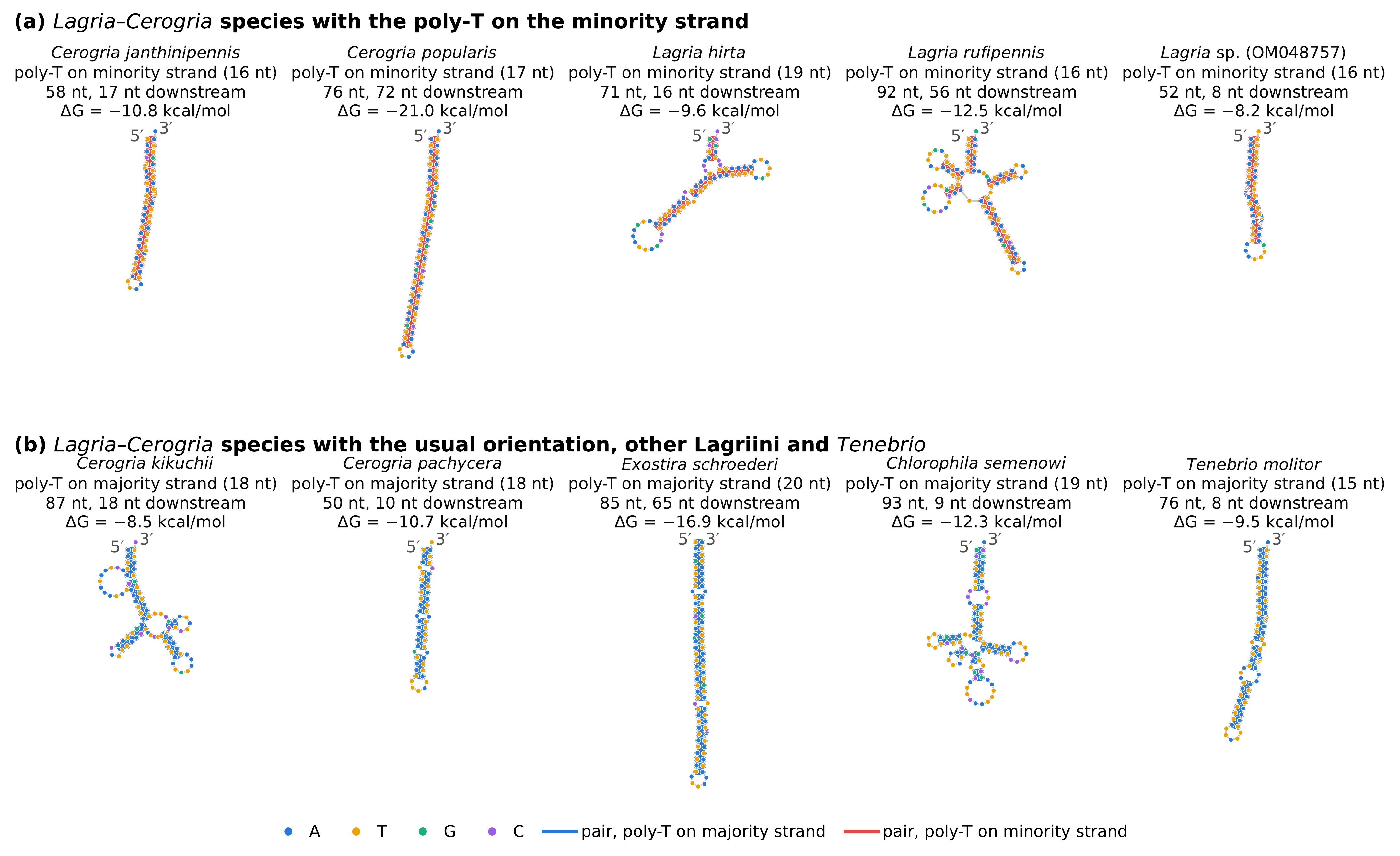
